# Shin-RamDA-seq: High-sensitivity stranded total RNA sequencing for identifying genomic structural variations through breakpoint detection at single-base and single-cell resolution

**DOI:** 10.64898/2026.12.22.775993

**Authors:** Tetsutaro Hayashi, Haruka Ozaki, Mariko Kuse, Mika Yoshimura, Tempei Sato, Takumi Ichikawa, Mana Umeda, Yohei Sasagawa, Kenzui Taniue, Nobuyoshi Akimitsu, Itoshi Nikaido

## Abstract

Shin-RamDA-seq enables highly sensitive single-cell full-length stranded total RNA sequencing. This streamlined, cost-effective protocol combines modified RT-RamDA cDNA amplification with Tn5 tagmentation to reduce rRNA-derived reads and preserve transcriptional directionality. Its coverage of non-polyadenylated transcripts enables detection of intronic and intergenic fusion junctions. Genomic DNA sequencing confirmed single-base concordance between RNA junctions and genomic breakpoints for three known fusions in K562 cells. We also detected a junction at a reported enhancer-hijacking region. In etoposide-treated K562 cells, we identified *de novo* fusion junction candidates and characterized their microhomology and associated transcription at single-cell resolution. Shin-RamDA-seq links fusion-junction detection with gene expression in individual cells, providing a platform for studying transcriptionally active structural variants and candidate rearrangements.

---

Single-cell RNA sequencing (scRNA-seq) is a valuable method for assessing transcriptional dynamics in individual cells. We previously developed RamDA-seq, a method for single-cell full-length total RNA-seq^1^. This approach utilizes reverse transcription with random displacement amplification (RT-RamDA) and Tn5 tagmentation. Notably, RT-RamDA provides full-length coverage and amplifies cDNAs from diverse RNA species while suppressing rRNA amplification through random priming with not-so-random (NSR) primers^2^, allowing sensitive detection of non-polyadenylated (non-poly-A) RNAs and intronic sequences. However, approximately 25% of reads from mouse embryonic stem cells were mapped to rRNAs^1^. Because total RNA sequencing requires substantial sequencing depth, reducing uninformative rRNA-derived reads is critical for improving detection sensitivity and quantitative accuracy. Moreover, RamDA-seq lacks transcriptional strand information.

Detecting genomic structural variation (SV) at single-cell or cell-type resolution is essential for understanding disease and cancer mechanisms. Among SVs, translocations are the most common events in cancer^3^. While whole-genome sequencing accurately detects SVs, it remains costly and technically challenging at single-cell resolution. Conversely, RNA-seq can identify translocations as fusion transcripts in cancer or precancerous cells and is more cost-effective, as transcript sequencing benefits from the multicopy nature of RNA. Several tools have been developed for fusion-transcript detection in RNA-seq data^4,5^. Key requirements for this include full-length transcript coverage, strand information^6^, paired-end (PE) sequencing^7^, and non-poly-A RNA detection for genomic breakpoint identification^5^. To meet these requirements and enable single-cell sequencing, we modified the RamDA-seq method. The effectiveness of RT-RamDA in detecting gene fusions has been demonstrated with the amplicon-based method^8^. To achieve greater transcript detection sensitivity, we improved RT-RamDA by combining NSR primers and enzymatic rRNA depletion with an optimized buffer to suppress rRNA-derived cDNA synthesis (RT-RamDA II). For strand specificity, we incorporated the dUTP method^9^ and the replacement method with in-house Tn5 tagmentation to construct the Y-shaped library (Tn5-Replacement)^10^. By combining these two technologies, we developed the <u>s</u>tranded <u>hi</u>gh-se<u>n</u>sitivity <u>ra</u>ndo<u>m</u> <u>d</u>isplacement <u>a</u>mplification <u>seq</u>uencing (Shin-RamDA-seq) method. Furthermore, unlike conventional 3′-end scRNA-seq methods, full-length total RNA-seq requires more extensive evaluation of sequencing data, making dedicated quality control (QC) essential. Yet, such a pipeline has been lacking; to fill this gap, we developed ramdaq, a Nextflow-based workflow for reproducible and comprehensive QC analysis.

The occurrence of SVs, including translocations, has been linked to DNA double-strand breaks (DSBs) and repair mechanisms^11^. Canonical nonhomologous end joining (c-NHEJ) is a dominant DSB repair pathway that is often implicated in tumor translocations. This pathway directly ligates DSB ends in a nonspecific fashion and is known to cause short insertion and microhomology (MH) mutations at breakpoint junctions^3,11^. Reports suggest that DSBs and translocations can be experimentally induced via the use of etoposide, a TOP2A inhibitor and a classic anticancer drug^12^. In this study, we applied Shin-RamDA-seq to etoposide-treated K562 cells to identify *de novo* fusion junction candidates and characterize their MH and associated transcription at single-cell resolution. We also detected a junction at a reported enhancer-hijacking region, illustrating the use of Shin-RamDA-seq to study transcriptionally active SV loci.

## Results

### Shin-RamDA-seq obtains strand-specific transcriptional information with low rRNA contamination

To minimize rRNA-derived read contamination, we first modified the RT-RamDA reaction (Fig. 1a, left). Specifically, we incorporated XRN-1, a 5′ to 3′ exoribonuclease for 5′ monophosphate RNA^13^, during genomic DNA digestion and added both ammonium sulfate and cell lysis buffer (Roche) as additives to the RT-RamDA reaction (RT-RamDA II). Second, to enable strand-specific sequencing, after testing various Tn5-tagmentation strategies, we adopted the Tn5-Replacement approach, in which the bottom linker strand was replaced posttagmentation to generate a Y-shaped library^10,14,15^ (Fig. 1a, right). To optimize Tn5-Replacement, we carefully considered the following parameters: reaction volume; buffer composition for second-strand synthesis; post-second-strand synthesis dilution rate of the product with dUTP incorporated; and SDS concentration for Tn5 neutralization. By combining RT-RamDA II with Tn5-Replacement, we successfully established Shin-RamDA-seq, which reduced the proportion of rRNA-derived reads to less than 5% and enabled strand-specific transcriptome profiling (Supplementary Figs. 1–3 and Note 1). Comparable suppression of rRNA-derived reads to RamDA-seq using N6 random hexamers instead of NSR primers highlights the effectiveness of enzymatic rRNA digestion and the added reagents (Supplementary Fig. 2). To increase throughput and reduce reagent consumption, we used a micro-liquid dispenser and 384-well plates to minimize reaction volumes. The RT-RamDA II reaction can be performed in as little as 0.3 μl, and we successfully established a completely DNA purification-free workflow from cell sorting to library enrichment (see Methods for details). This approach reduces reagent costs while improving sample throughput and scalability. To enable reproducible and comprehensive QC across full-length scRNA-seq methods, we developed ramdaq, a Nextflow-based pipeline that provides unified analysis (Fig. 1b) and was used to directly compare Shin-RamDA-seq with alternative approaches (see Methods for details). Among the methods and datasets evaluated^16–23^, Shin-RamDA-seq showed favourable performance across the assessed metrics in HEK293T single cells (Supplementary Figs. 4–8 and Note 2).

**Fig. 1.**
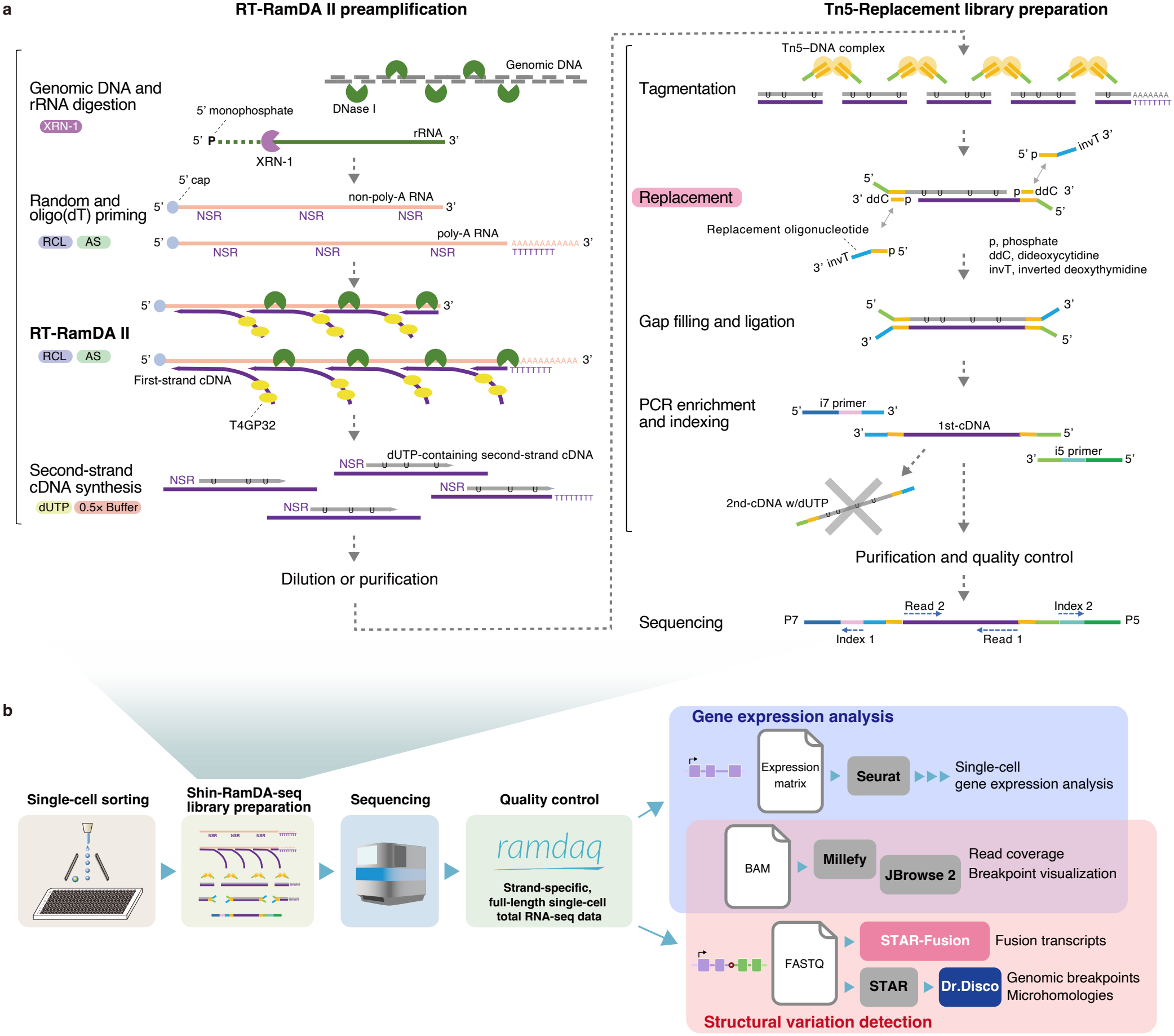
Shin-RamDA-seq workflow overview. **a** Chemistry underlying Shin-RamDA-seq library preparation, comprising RT-RamDA II preamplification and Tn5-Replacement library preparation. During RT-RamDA II preamplification, DNase I digests genomic DNA, and XRN-1 degrades rRNA from the 5′ end. The 1st NSR and oligo(dT) primers subsequently anneal to the RNA, and strand-displacement amplification using RNase H-minus reverse transcriptase initiates from random nicks introduced by DNase I during cDNA synthesis, enabling amplification of the entire transcript. Roche RealTime ready Cell Lysis Buffer (RCL) and ammonium sulfate (AS) suppress cDNA synthesis from residual rRNA, whereas T4 gene 32 protein (T4GP32) promotes strand-displacement amplification and protects amplified cDNA against DNase I. During second-strand synthesis, Klenow Fragment synthesizes dUTP-containing second-strand cDNA. Compared with the previous method, second-strand synthesis is performed using a 0.5× buffer. In the 384-well format, 0.5 μl of the second-strand synthesis product is diluted to 6 μl with tagmentation buffer, enabling direct tagmentation without cDNA purification. By contrast, the 96-well and 8-well formats require cDNA purification using AMPure XP beads after second-strand synthesis because further dilution is not feasible owing to the larger reaction volumes. Tn5-Replacement library preparation comprises Y-shaped adaptor formation and library amplification. After purification or dilution, the second-strand synthesis products are subjected to tagmentation using a Tn5–DNA complex preloaded with the linker oligonucleotides Tn5ME-A and rev-A1block. Following tagmentation, SDS denatures Tn5 transposase, and the replacement oligonucleotide Tn5MErev-BinvT replaces the bottom strand of the linker through thermal strand displacement. The 9-bp gaps generated by tagmentation are filled, and the resulting products are ligated to form Y-shaped libraries. DNA polymerase alpha does not use dUTP-containing second-strand cDNA as a template, resulting in selective amplification of first-strand cDNA. Read 1 corresponds to the antisense strand and Read 2 to the sense strand, thereby preserving strand-specific information. **b** Shin-RamDA-seq workflow from single-cell sorting to gene expression analysis and structural variation detection.

### Shin-RamDA-seq detects fusion transcripts and genomic breakpoints in single cells

Fusion transcript detection is challenging because fusion transcripts can be nearly 10 kb long. Detecting intron–intron junctions in unspliced pre-mRNAs can additionally reveal translocation-associated genomic breakpoints, making coverage of full-length transcripts and intronic sequences crucial (Fig. 2a). We benchmarked fusion detection across sequencing methods and computational tools using nine fusion transcripts identified by bulk RNA-seq in K562 cells, including *BCR–ABL1* and *NUP214–XKR3* (Supplementary Fig. 9). Compared with scFusion^24^ and JAFFA^25^, STAR-Fusion with FusionInspector showed broader detection of the nine fusion transcripts across the evaluated sequencing methods (Supplementary Fig. 9a–c and e).

**Fig. 2.**
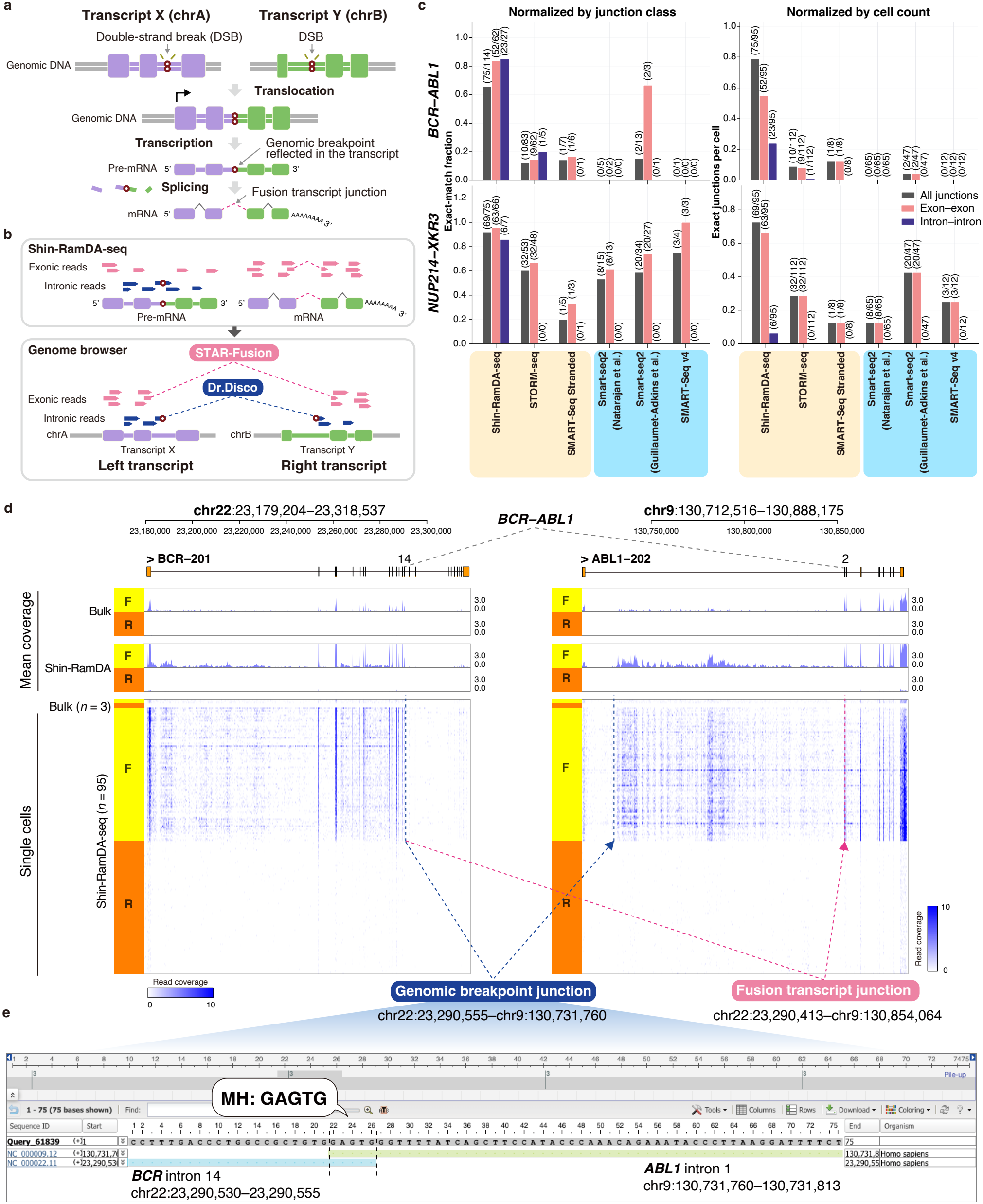
Shin-RamDA-seq exhibits high sensitivity in detecting fusion transcripts and genomic breakpoints. **a** Schematic of fusion transcript formation following a chromosomal translocation. Double-strand breaks (DSBs) and subsequent translocation generate a genomic breakpoint within an intron. The genomic breakpoint is transcribed into pre-mRNA and subsequently removed by splicing, generating an exon–exon fusion transcript junction in the mature mRNA. **b** Workflow for detecting fusion transcripts and genomic breakpoints from Shin-RamDA-seq data. STAR-Fusion was used to detect exon–exon fusion transcript junctions. Although Dr. Disco can detect exon–exon junctions, the present study focused its analysis on junctions involving intronic or intergenic regions to identify genomic breakpoints. **c** Exact matching of Dr. Disco-detected junctions to reference breakpoint-coordinate pairs, including both valid and non-valid calls. Results are shown for *BCR–ABL1* (top) and *NUP214–XKR3* (bottom). All datasets were processed as PE75 and proportionally downsampled such that the median read depth for each method matched the Shin-RamDA-seq median of 1,376,902 reads. The left plots show exact-match fractions for all, exon–exon and intron–intron junctions, whereas the right plots show exact-match detections per analysed cell. Grey, pink and dark-blue bars indicate all, exon–exon and intron–intron junctions, respectively. Parentheses indicate exact matches/total detected junctions in the left plots and exact-match detections/analysed cells in the right plots. Zero indicates no exact match within a detected junction class; NA indicates that the class was not detected. Ochre and light-blue backgrounds indicate total RNA-seq and poly-A-based RNA-seq methods, respectively. **d** Millefy plot of the *BCR* and *ABL1* loci. The pink and blue dashed arrows indicate the fusion transcript junction and genomic breakpoint junction, respectively, with arrowheads indicating junction directionality. F and R indicate reads mapped to the forward and reverse strands, respectively; yellow and orange side bars distinguish these strands, and blue intensity indicates read coverage. Shin-RamDA-seq PE75 data were used (*n* = 95). **e** Alignment of the intron–intron junction read sequence (75 bp) via NCBI BLASTn. An overlap region (MH) of 5 bases, “GAGTG”, was identified at the junction site.

We next compared fusion detection across sequencing methods. The oligo-dT-based methods SMART-Seq v4^26^ and Smart-seq2^27,28^ showed coverage essentially restricted to the terminal exon of the 3′ partner, *ABL1* (Supplementary Fig. 10a), and rarely detected *BCR–ABL1* with any of the exon–exon junction callers tested (Supplementary Fig. 9). This likely reflects the length of the *BCR–ABL1* transcript, which exceeds 8.5 kb^29^ (Supplementary Fig. 10b), resulting in premature termination of cDNA synthesis and/or length-dependent PCR bias. Consistently, oligo-dT-based methods have difficulty detecting transcripts longer than 5 kb^1^. By contrast, the random-priming-based methods Shin-RamDA-seq, STORM-seq, and SMART-Seq Stranded^30^ provided coverage across the *BCR–ABL1* fusion transcript (Supplementary Fig. 10a). Despite this coverage, junction-detection sensitivity differed substantially among the methods. STAR-Fusion detected *BCR–ABL1* in 60.0% (57/95) of Shin-RamDA-seq cells, compared with 10.7% (12/112) of STORM-seq cells, with a similar trend for *NUP214–XKR3* (Supplementary Fig. 9a and e).

To assess the detection of fusion junctions involving intronic regions, we evaluated Dr. Disco^5^ at these fusion loci. Its internal filters, which were optimized for bulk RNA-seq, removed many single-cell junction calls and prevented consistent detection even of *BCR–ABL1*. Including both valid and non-valid calls increased sensitivity to a level comparable to STAR-Fusion with the --max_sensitivity option (Supplementary Fig. 9d and e). We then assessed junction accuracy at single-nucleotide resolution against the reported exon–exon and intron–intron coordinates of *BCR–ABL1* and *NUP214–XKR3* in K562 cells, as annotated in DepMap Public 24Q4 dataset and FusionGDB2 and reported by Shanmuganathan et al^31^. At the *BCR–ABL1* locus, Shin-RamDA-seq showed exact-match fractions of 0.84 for exon–exon junctions and 0.85 for intron–intron junctions, compared with 0.15 and 0.20, respectively, for STORM-seq. At the *NUP214–XKR3* locus, Shin-RamDA-seq similarly showed high exact-match fractions of 0.95 for exon–exon junctions and 0.86 for intron–intron junctions. STORM-seq showed a higher exon–exon exact-match fraction at this locus than at *BCR–ABL1* (0.67 versus 0.15), but no intron–intron junctions were detected. Thus, Shin-RamDA-seq consistently detected both junction classes with high coordinate accuracy across the two fusion loci (Fig. 2c and Supplementary Fig. 10c).

In the comparison using 500 pg of total RNA with synthetic fusion transcripts spiked in, Shin-RamDA-seq and the SMART-Seq Stranded Kit, on which STORM-seq is based, detected similar numbers of spike-in fusions, whereas Shin-RamDA-seq provided better quantitative concordance with the input amounts and detected fewer non-spike-in fusions (Supplementary Fig. 11a–c). Cell-line-specific fusions were also selectively detected in their corresponding cancer cell lines^32–34^, further supporting the detection specificity of Shin-RamDA-seq (Supplementary Fig. 11d). Consistent with the coordinate-level analysis, Millefy visualization^35^ revealed coverage discontinuities in intron 14 of *BCR* and intron 1 of *ABL1* (Fig. 2d). NCBI BLASTn mapped the corresponding intron–intron junction read to chr22:23,290,555–chr9:130,731,760, exactly matching the annotated *BCR–ABL1* genomic breakpoint. The junction also exhibited 5-bp MH (“GAGTG”), consistent with the previously reported breakpoint sequence^36^ (Fig. 2e). Together, these results demonstrate that Shin-RamDA-seq sensitively detects exon–exon and intron–intron fusion junctions. The intron–intron junction reads are consistent with unspliced pre-mRNAs spanning translocation-associated genomic junctions, enabling candidate breakpoint coordinates to be inferred at single-nucleotide resolution from RNA-seq data. Among the full-length single-cell RNA-seq methods and datasets evaluated, Shin-RamDA-seq showed favourable performance across the assessed basic QC metrics in K562 cells (Supplementary Figs. 12 and 13). To minimize false-positive calls and ensure conservative downstream analyses, we used STAR-Fusion with FusionInspector, without the --max_sensitivity option, for exon–exon junctions. For intron–intron and intergenic junctions, we enabled the internal Dr. Disco filtering and retained only calls classified as valid for all subsequent analyses.

### Biological effects of etoposide on K562 cells at the single-cell level

Etoposide, which is known to induce DSBs during transcription and DNA replication by inhibiting TOP2, generates fusion transcripts^12,37^. To explore the potential of Shin-RamDA-seq for detecting *de novo* fusion transcripts, we induced DSBs in K562 cells with etoposide. The comet assay confirmed that etoposide treatment led to DSB formation in a concentration-dependent manner after two days (Fig. 3a and b). Although DSB formation initially reduced cell proliferation, the DSB rate subsequently decreased, and cell proliferation gradually recovered over more than 10 days after etoposide treatment, with variable recovery among the three parallel E60 cultures (Fig. 3b and c). Two cultures, designated E60-A and E60-C according to their original dish identifiers, were sampled for single-cell sorting and Shin-RamDA-seq on Day 2 and separately maintained until Day 22 for subsequent analysis (Fig. 3d). E00-A cells collected on Day 2 were analysed as untreated controls. Consistent with the comet assay results, STAR-Fusion analysis revealed a marked increase in fusion transcript numbers in both Day 2 E60 cultures, which decreased by Day 22 to levels similar to that in E00-A (Fig. 3e).

**Fig. 3.**
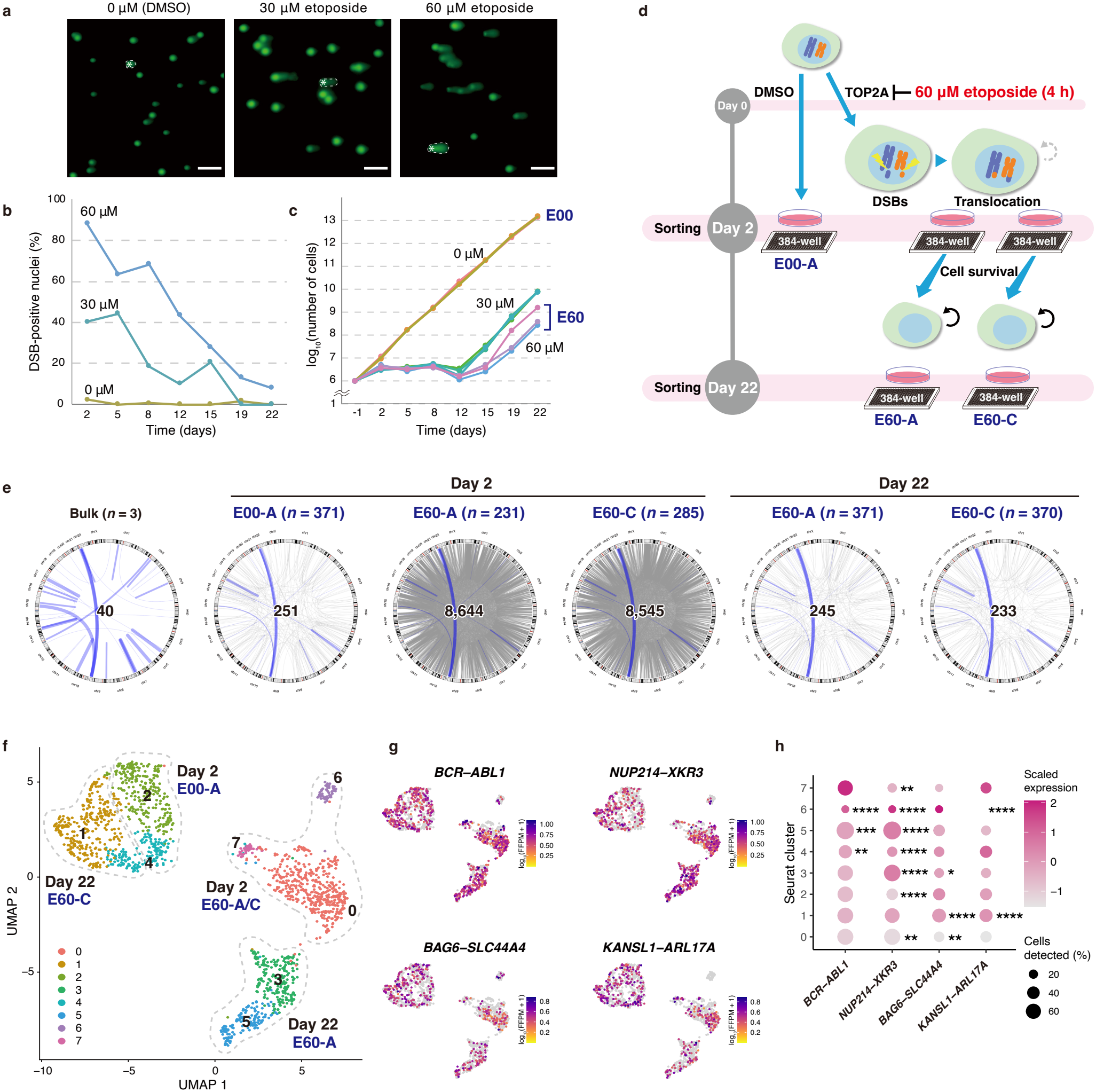
Cell state-dependent variation in fusion transcript expression in K562 cells at the single-cell level. **a** Representative comet assay images 2 days after etoposide treatment. Longer comet tails indicate greater DNA fragmentation caused by double-strand breaks (DSBs). Asterisks indicate nuclei, and dotted outlines indicate comet tails. Scale bar, 100 μm. **b** Percentages of DSB-positive nuclei after treatment with the indicated concentrations of etoposide. Approximately 90% of nuclei were DSB-positive 2 days after treatment with 60 μM etoposide, decreasing to approximately 10% by day 22. **c** Cell proliferation following etoposide treatment, with the time of treatment defined as Day 0. Three parallel cultures per condition were established in the same experimental run. **d** Experimental design for *de novo* fusion transcript detection. Cryopreserved cells collected on Days 2 and 22 and untreated E00-A cells collected on Day 2 were sorted into 384-well plates and analysed by Shin-RamDA-seq. Each Day 22 E60 culture was derived by continued culture of the corresponding Day 2 culture. **e** Circos plot of fusion transcripts detected by STAR-Fusion in each sample. Sample sizes indicate the number of valid cells, and values at the centres indicate the numbers of fusion transcripts detected in at least one cell. Within each plot, link widths are scaled linearly according to the number of cells in which each fusion transcript was detected; link widths are therefore not directly comparable across plots. Blue links indicate fusion transcripts also detected by bulk total RNA-seq. Only the autosomes and chromosome X are shown. **f** Uniform manifold approximation and projection (UMAP) of 1,628 cells generated using Seurat. Colours and numbers indicate Seurat clusters, and dotted outlines indicate condition-enriched cell populations. **g** UMAP feature plots showing the expression levels of four known fusion transcripts detected in K562 cells. Colours indicate log₁₀(FFPM + 1). **h** Dot plot showing cell state-dependent expression of four known fusion transcripts across Seurat clusters. Dot size indicates the percentage of cells in which each fusion transcript was detected, and colour indicates the mean expression scaled across clusters separately for each fusion. For each fusion, cells in each cluster were compared with cells in all remaining clusters using unscaled log₁₀(FFPM + 1)-transformed values and two-sided Mann–Whitney *U* tests with continuity correction. *P* values were adjusted across the eight cluster-wise comparisons separately for each fusion using the Benjamini–Hochberg (BH) method. Asterisks indicate adjusted *P* values: \**P* < 0.05, \*\**P* < 0.01, \*\*\**P* < 0.001, and \*\*\*\**P* < 0.0001.

Gene-expression-based dimensionality reduction and clustering showed that Day 2 E60 cells were predominantly assigned to clusters 0, 6, and 7, forming a distinct group from the other conditions (Fig. 3f). Etoposide treatment is known to induce apoptosis^38^ and cell differentiation^39^ accompanied by G2/M arrest^40^ in leukemia cells. Cell-cycle regression, flow cytometry, and enrichment analyses supported these responses in our data (Supplementary Figs. 14 and 15). Pseudotime analysis suggested a transition from cluster 7, enriched in G1-phase cells, through cluster 0 to cluster 6, enriched in G2/M-phase cells and genes associated with programmed cell death (Supplementary Fig. 15). By Day 22, E60-C cells were predominantly assigned to cluster 1, which, similar to untreated E00-A cells, was enriched for serine-family amino acid biosynthesis, a pathway essential for cancer cell proliferation^41^, suggesting a more proliferative, cancer-associated state. By contrast, E60-A cells were predominantly assigned to clusters 3 and 5, enriched for heme biosynthesis and ribosome biogenesis, respectively (Fig. 3f and Supplementary Fig. 15a, b, and d). The enrichment of erythroid-related heme biosynthetic genes, including *ALAS2*, *FECH*, *HMBS*, *BLVRB*, and *CPOX*, suggested that E60-A contained more cells in an erythroid-like differentiated state. Thus, the two cultures differed in their Day 22 cell-state compositions. We next examined the relationship between fusion transcript expression and cell state. Known fusion transcript expression was visualized using fusion fragments per million (FFPM) values calculated by STAR-Fusion. Fusion transcript expression varied among clusters (Fig. 3g and h and Supplementary Fig. 15g), suggesting that fusion transcript expression depends on cell state. Histone deacetylase inhibitors, including sodium butyrate (NaB), have been reported to induce erythroid differentiation and reduce *BCR–ABL1* expression at both the mRNA and protein levels in CML cell lines, including K562^42,43^. Shin-RamDA-seq analysis of NaB-treated K562 cells showed coordinated upregulation of hemoglobin genes accompanied by significant reductions in fusion transcript expression (Supplementary Fig. 16). Notably, these reductions appeared to primarily reflect decreases in the fractions of fusion-positive cells rather than uniform decreases in expression per fusion-positive cell. Collectively, these results indicate that Shin-RamDA-seq can detect cell-state-dependent variation in fusion transcript expression at single-cell resolution.

### Detection and characterization of de novo fusion transcripts

The STAR-Fusion analysis also revealed a significant number of fusion transcripts in clusters 0, 6, and 7 (Day 2 E60), with some cells in these clusters harboring more than 100 fusion transcripts (Fig. 4a and b). Compared with that in the G1 phase, the number of fusion transcripts in the S and G2/M phases was greater (Fig. 4c). Upon examining the overlap between clusters, we found that cluster 0 contributed to the detection of 16,118 fusion transcripts, with the majority (16,065/16,118) being *de novo* transcripts and specific to this cluster (Fig. 4d). Moreover, most of the detected fusion transcripts were present in only a single cell (Fig. 4d, upper right), with no cluster-specific accumulation observed. Notably, because these fusion transcripts were identified based on exon–exon junctions, the large number detected here likely included read-through and trans-spliced transcripts that were not associated with genomic structural alterations^44,45^.

**Fig. 4.**
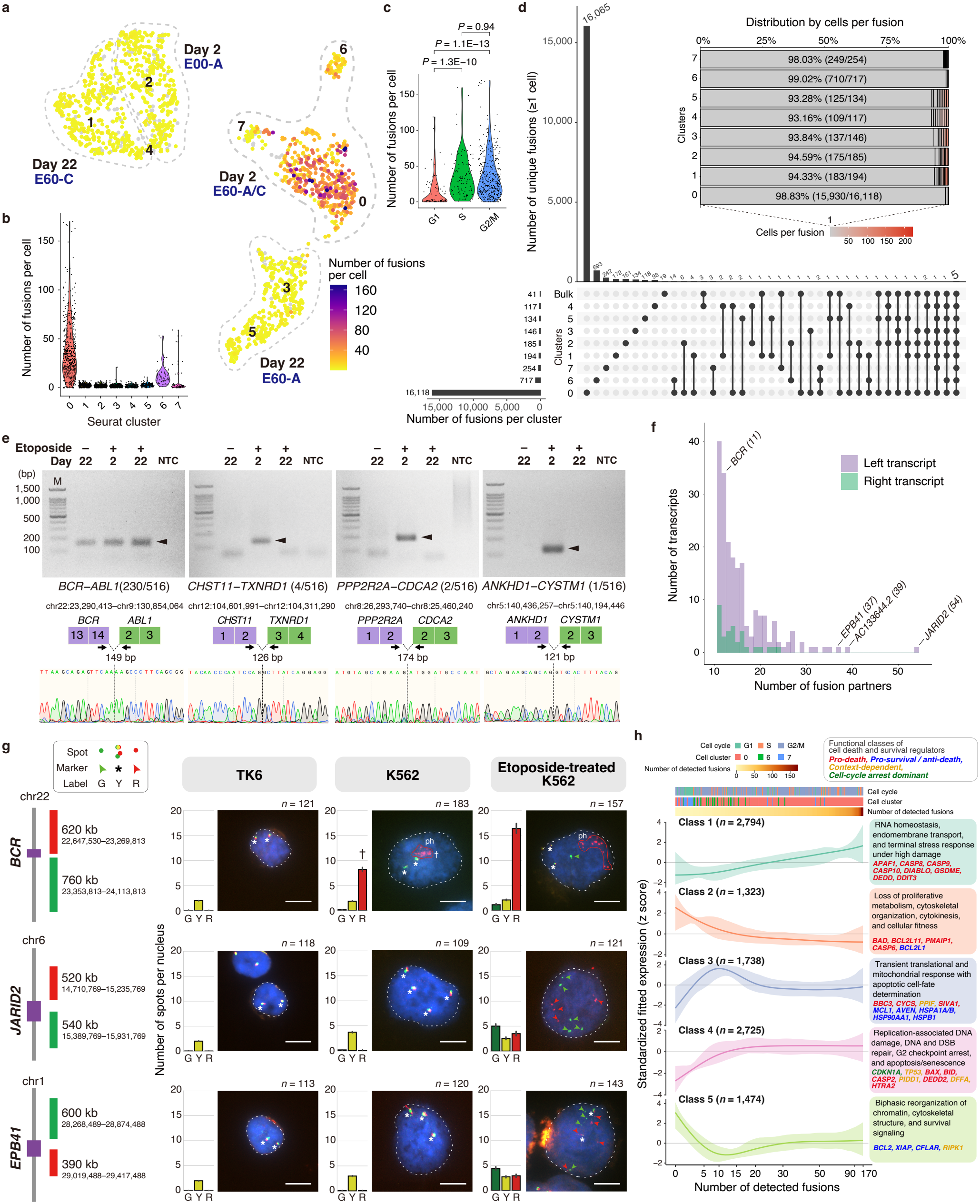
Single-cell resolution detection and characterization of *de novo* fusion transcripts. **a** UMAP of K562 cells coloured by the number of detected fusion transcripts per cell. E00 and E60 indicate 0 and 60 µM etoposide, respectively. **b** Violin plot illustrating the numbers of detected fusion transcripts per cell. **a, b** Cluster 0 contained cells with up to 170 detected fusion transcripts. Under Day 22 E60 conditions, the numbers of detected fusion transcripts were comparable to those in the E00 control (clusters 1, 3, and 5). **c** Numbers of fusion transcripts detected per cell across the G1, S and G2/M phases in clusters 0, 6 and 7. Pairwise comparisons among the cell-cycle phases were performed using two-sided Mann–Whitney *U* tests, followed by BH correction. **d** Overlap of fusion transcripts detected across Seurat clusters and bulk total RNA-seq. The UpSet plot shows the numbers of cluster-specific and shared fusion transcripts; cluster 0 contained 16,065 cluster-specific fusion transcripts. Five fusion transcripts, *BCR–ABL1*, *NUP214–XKR3, BAG6–SLC44A4*, *IMMP2L–DOCK4* and *GSE1–ATXN1-AS1*, were detected in all clusters and in bulk total RNA-seq. **e** RT–PCR and Sanger sequencing validation of exon–exon junctions in selected fusion transcripts. Arrowheads indicate junction-specific RT–PCR products. Values in parentheses indicate the numbers of fusion-positive cells relative to the 516 cells analysed by Shin-RamDA-seq under the day 2 E60 condition. Schematics show the exon structures (square boxes), primer positions (arrows) and expected amplicon sizes. Electropherograms show the validated junction sequences, with dotted lines indicating the junction positions. Water was used as the template for the no-template controls (NTCs). **f** Count of unique partner genes in the left or right transcript in cluster 0. **g** Split-FISH analysis of the *BCR*, *JARID2* and *EPB41* loci in TK6, K562 and etoposide-treated K562 cells. Schematics show the positions and colours of the FISH probes (green: FITC and red: Tex Red). Green and red arrowheads indicate individual probe signals, and asterisks indicate colocalized or adjacent green and red signals, displayed as yellow. Dotted outlines indicate the boundaries of nuclei stained with Hoechst 33342, and “ph” indicates the Philadelphia chromosome. Bar plots show the mean numbers of green, yellow and red signals per nucleus; error bars indicate 95% confidence intervals. Numbers above the images indicate the numbers of nuclei analysed. Tandem amplification upstream of the *BCR* locus resulted in clustered red signals in untreated K562 cells, precluding accurate counting (†). Scale bars, 10 μm. **h** Gene expression associated with ranked fusion counts, modelled using tradeSeq with Slingshot-derived lineage weights. Genes showing significant associations were classified into five expression patterns. Lines indicate the mean standardized fitted expression across genes within each class, and shaded regions indicate the 2.5th–97.5th percentile range across genes within each class at each prediction point along the ranked fusion counts. Functional annotations show representative g:Profiler driver terms enriched in each class. Gene-label colours indicate the functional classification of cell death and survival regulators: pro-death, pro-survival/anti-death, context-dependent, or predominantly associated with cell-cycle arrest.

To assess the reproducibility of selected STAR-Fusion junctions, we examined 12 junctions detected in E00 and/or bulk samples, including *BCR–ABL1*, and 33 junctions detected in Day 2 E60, including *CHST11–TXNRD1* (4/516 cells), *PPP2R2A–CDCA2* (2/516 cells), and *ANKHD1–CYSTM1* (1/516 cells), by RT–PCR using RNA purified from bulk-sorted cells, followed by Sanger sequencing of products of the expected size. All 12 E00/bulk junctions were detected by RT–PCR, and 11 were sequence-confirmed. Of the Day 2 E60 junctions detected in two or more cells, 8 of 9 were detected by RT–PCR and 6 of these 8 were sequence-confirmed; of those detected in only one cell, 11 of 24 were detected by RT–PCR and 5 of these 11 were sequence-confirmed (Fig. 4e, Supplementary Figs. 17 and 18, and Supplementary Table 2). We also evaluated the genomic DNA removal step and confirmed that the risk of genomic DNA contamination in the libraries was low (Supplementary Fig. 19). In addition, analysis of STAR-Fusion read support showed that junctions detected in only one cell had significantly fewer supporting reads than those detected in 11 or more cells, although their distributions overlapped and some had greater read support (Supplementary Fig. 20a). Together, these results support the reproducibility of a subset of the *de novo* junctions in independently prepared cDNA.

We next focused on the left and right transcripts of the fusions. ShinyGO analysis revealed that both left and right fusion-partner transcripts were associated with longer genomic spans and lower GC content than the genomic background and were enriched for genes involved in cell-cycle regulation, intracellular transport and cellular localization (Supplementary Fig. 20b). We also found that the left transcripts had more unique partner transcripts than the right transcripts did (Fig. 4f and Supplementary Fig. 20c). These results suggest that promoter activity might restrict the selectivity of the left transcripts. Notably, the transcription factor *JARID2* and erythrocyte membrane protein *EPB41* fused with certain genes in 10.63% (47/442) and 8.60% (38/442) of cluster 0 cells in Day 2 E60, with 54 and 37 unique fusion partners, respectively (Fig. 4f and Supplementary Fig. 20d). We hypothesized that these recurrent left fusion partners marked genomic loci susceptible to DSB formation.

To confirm this hypothesis, we designed probes upstream and downstream of the first intron of the targeted left transcripts, where the break was presumed to occur, and then performed DNA fluorescence in situ hybridization (FISH) (Fig. 4g). We first examined the locus of the *BCR*, which is the left transcript of the *BCR–ABL1* with a low partner count (11). The negative control lymphoblast line, TK6, presented no split spot. In pseudotriploid K562, the region upstream of the *BCR* forms the Philadelphia chromosome via chromosome 9 and 22 translocations, which are known to be further amplified in tandem^46,47^. Our FISH results replicated previous findings, detecting merged spots derived from two alleles (*: yellow spots) and clusters of single red spots (ph) of the upstream probe. We observed only a slight increase in the number of single green spots in etoposide-treated cells, comparable to that in untreated cells. Conversely, *JARID2* and *EPB41* presented only merged spots in TK6 and untreated K562 cells, whereas single red and green spots were more frequently observed in etoposide-treated K562 cells. These findings suggest the potential for identifying DSB hotspots through left-transcript analysis.

We next examined gene expression associated with the ranks of detected fusion counts using tradeSeq with Slingshot-derived lineage weights. Genes showing significant associations were classified into five expression patterns (Fig. 4h and Supplementary Fig. 21a). Class 1 genes progressively increased with fusion number and were enriched for RNA homeostasis and stress responses, whereas Class 2 genes decreased and were associated with proliferative metabolism and cytokinesis. Class 3 genes showed a peak along the ranked fusion counts and included both pro-death and pro-survival genes, suggesting a mixed cell-fate response. Class 4 genes increased and subsequently plateaued and were enriched for replication-associated DNA damage, DNA repair, G2 checkpoint arrest, apoptosis, and senescence. Class 5 genes showed a biphasic pattern associated with cellular reorganization and survival signalling. Representative genes reproduced these patterns at the single-cell level (Supplementary Fig. 21b). Together, these expression patterns associate detected fusion counts with stress and cell-fate responses.

### Identification of microhomology and transcription associated with candidate breakpoints

Recent studies revealed that MH at genomic breakpoints can predict the mechanism of DSB repair^3,11,48^. To identify MH at single-nucleotide resolution, we examined intronic or intergenic fusion junction reads. We identified 2,747 junctions from the K562 scRNA-seq data in the etoposide series via Dr. Disco^5^, a tool for detection of fusion transcripts and their genomic breakpoints from RNA-seq data (Fig. 2a and Supplementary Table 3), and then subjected the junction reads to NCBI BLASTn. We discovered that *ABLIM1–PRPF40A* and *JARID2*–*chr10:3775158*, both *de novo* junction candidates detected after etoposide treatment, had MHs of 0 bp and 5 bp, respectively (Fig. 5a).

**Fig. 5.**
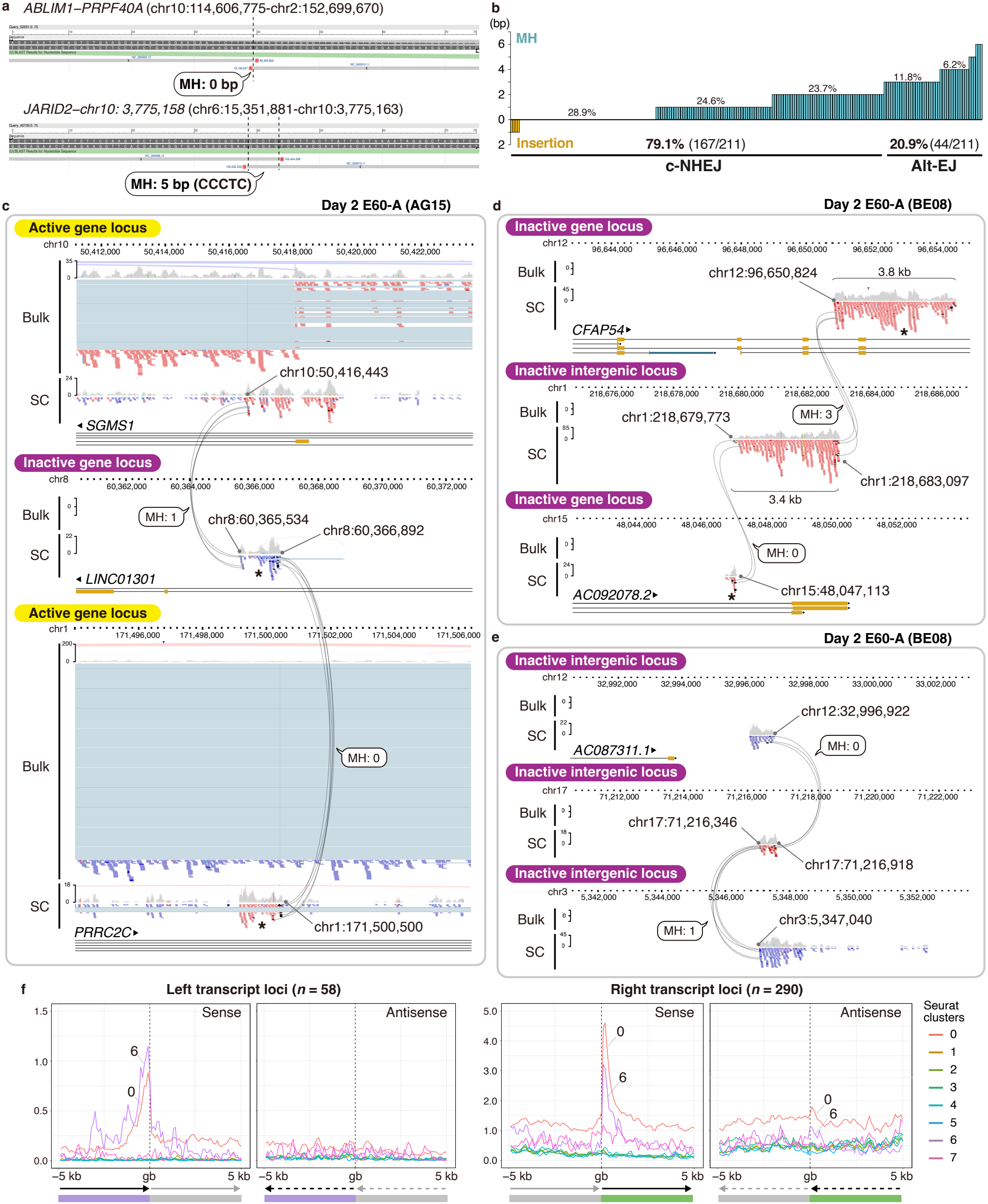
Analysis of microhomology and transcription at candidate fusion junctions. **a** Split-read analysis of candidate fusion junctions. Split-read sequences identified by Dr. Disco were aligned using NCBI BLASTn. No MH was identified at the intron–intron junction of *ABLIM1–PRPF40A*, whereas a 5-bp MH sequence (CCCTC) was identified at the intron–intergenic junction of *JARID2–chr10: 3775158*. **b** Classification of microhomology (MH) and insertion lengths at candidate fusion junctions. Of the 2,747 junctions detected by Dr. Disco, 211 interchromosomal intron–intron, intron–intergenic, intergenic–intron or intergenic–intergenic junctions supported by split reads were classified. **c**–**e** JBrowse 2 breakpoint split views showing fusion-associated transcription at active or inactive gene loci and intergenic regions in individual cells. The upper tracks show untreated bulk total RNA-seq, whereas the lower tracks show AG15 (**c**) and BE08 (**d, e**), two single cells from the day 2 E60-A sample. SC denotes single cell. Black arcs connect split- or paired-read alignments spanning each breakpoint. Blue and red reads indicate the forward and reverse strands, respectively. Arrowheads adjacent to gene names indicate the direction of transcription. Candidate breakpoint coordinates are indicated above the corresponding reads. Numbers following “MH” indicate MH length in base pairs, and asterisks indicate ectopic antisense transcription. **d** The *CFAP54–chr1_218683094* junction was re-detected by qPCR in second-strand cDNA from the original Shin-RamDA-seq plate (Supplementary Fig. 30b). **f** Aggregate read-coverage profiles around candidate genomic breakpoints located in intergenic regions. Reads were aggregated within 5 kb upstream and downstream of each breakpoint, with breakpoints centred at zero (gb, candidate genomic breakpoint; dotted vertical lines). Left and right transcript loci are shown separately for the sense and antisense strands. Each coloured line indicates the mean read coverage for the corresponding Seurat cluster. Solid and dashed arrows indicate the directions of sense and antisense transcription, respectively. Purple and green boxes indicate the left and right transcript loci, respectively, and grey boxes indicate the corresponding unfused genomic regions. n indicates the number of transcript loci included in each analysis.

Our analysis focused on interchromosomal intron–intron, intergenic–intergenic, intron–intergenic, and intergenic–intron junctions (*n* = 218). Of the 218 junctions analysed, MH length could be determined for 211 after excluding seven multimapping junctions. Of these junctions, 79.1% (167/211) contained insertions or 0–2 bp MH, sequence features consistent with c-NHEJ^11^ (Fig. 5b). The longest MH was 6 bp. Unexpectedly, intron–intron junctions involved a greater proportion of transcriptionally inactive loci than exon–exon junctions (Supplementary Fig. 22). To understand why junctions were identified at inactive loci, we examined each locus via JBrowse 2 (v3.5.1)^49^. Remarkably, we found that transcription spanning the junctions at inactive loci occurred exclusively in the regions surrounding the candidate breakpoints (Fig. 5c–e and Supplementary Fig. 23). Such transcripts were also detected as ectopic antisense transcripts at actively transcribed gene loci (*; Fig. 5c and Supplementary Fig. 23). Most transcripts connected two transcriptional regions, while some fused three (Fig. 5c–e). In certain cases, these transcriptional regions extended beyond 3 kb and were observed even in inactive intergenic regions (Fig. 5d, e and Supplementary Fig. 23). Moreover, a considerable fraction of these transcriptional regions were linked via junctions in an inverted orientation (Supplementary Fig. 24a). Inverted junctions comprised nearly half of the interchromosomal events. Separately, two intrachromosomal junctions formed an apparently circular pattern (Supplementary Fig. 24b). Such patterns raise the possibility of transcription from rearranged or extrachromosomal circular DNA (eccDNA)^50^. Together, these findings identify fusion-associated transcription at candidate breakpoint loci, including loci lacking endogenous transcriptional activity.

### Fusion-associated transcription at intergenic loci

To investigate fusion-associated transcription at a larger scale, we separately analysed read accumulation around candidate breakpoints at inactive intergenic loci for left (*n* = 58) and right (*n* = 290) fusion partners. Despite the transcriptionally inactive nature of these intergenic loci, read aggregation was consistently observed on the fusion-associated side of the candidate breakpoint, upstream for left transcripts and downstream for right transcripts. This directional read accumulation was observed specifically in clusters 0 and 6, in which *de novo* fusion transcripts were abundant, consistent with fusion-associated transcription (Fig. 5f and Supplementary Fig. 25). We also examined HCT116 cells, a stable diploid colorectal cancer cell line with wild-type *TP53*^51^. Similar fusion-associated transcription was detected in HCT116 cells, showing that this pattern was also observed in a *TP53*-wild-type cell line (Supplementary Fig. 26). Damage-induced long non-coding RNAs (dilncRNAs) are non-polyadenylated RNAs transcribed bidirectionally around DSBs to recruit repair factors and facilitate DSB repair^52^. The fusion-associated transcripts detected here, termed fusion-specific transcripts, may be related to dilncRNAs or other DSB-associated transcription.

Finally, we examined sequence features surrounding *de novo* intergenic breakpoint candidates. Compared with matched local background regions, the breakpoints tended to contain more CpG islands and LTRs and fewer G-quadruplex motifs and LINEs (Supplementary Fig. 27). The observed LINE and CpG island trends were consistent with a previous study^53^. Although the causal relationship remains unclear, the observed increase in CpG islands around breakpoints would be consistent with a model in which nearby promoters become activated and drive the transcription of fusion-specific transcripts. Unlike previous analyses that used exon–exon junction coordinates as proxies for genomic breakpoints^53^, Shin-RamDA-seq enables local sequence-context analysis using nucleotide-resolution candidate breakpoint coordinates inferred from intronic and intergenic junctions.

### Detection of deletions with enhancer hijacking

We present an example of deletion detection through enhancer region transcription via comprehensive genomic breakpoint analysis. A previous Hi-C–based analysis identified an enhancer-hijacking event involving the *FAM155A–GPC6* locus and targeting *FAM78A*^54^. Within the corresponding hijacked enhancer region, our analysis using Dr. Disco detected a *FAM155A–GPC6* intron–intron junction (chr13:107848625–chr13:93371155). The absence of MH (0 bp) is consistent with c-NHEJ (Fig. 6). A detailed examination of the *FAM155A–GPC6* intron–intron junction in the Millefy plot revealed substantial bidirectional transcriptional region (∼319 kb) in the distal enhancer region defined by DNase-seq peaks. The mapping pattern in the transcribed region did not align with the exon patterns of *GPC6* and *FAM155A*, suggesting that it may be an enhancer RNA rather than a canonical mRNA transcript originating from the *GPC6* or *FAM155A* locus. Interestingly, the expression levels of both the *FAM155A–GPC6* junction region and *FAM78A* were decreased in cluster 6 (Supplementary Fig. 28a). The bidirectional transcriptional activity in the hijacked enhancer region could indicate the enhancer activity of *FAM78A* as an enhancer RNA. Despite the lack of junction detection in Dr. Disco, the read coverage pattern in the Millefy plot and the presence of mate paired reads across the deletion suggest that a somatic deletion truncation site in *ZRANB1* and *CTBP2* was also detected^55^ (Supplementary Fig. 28b). In addition to translocation detection, Shin-RamDA-seq may assist in identifying deletions through transcriptional profiling of enhancer regions and other genomic elements.

**Fig. 6.**
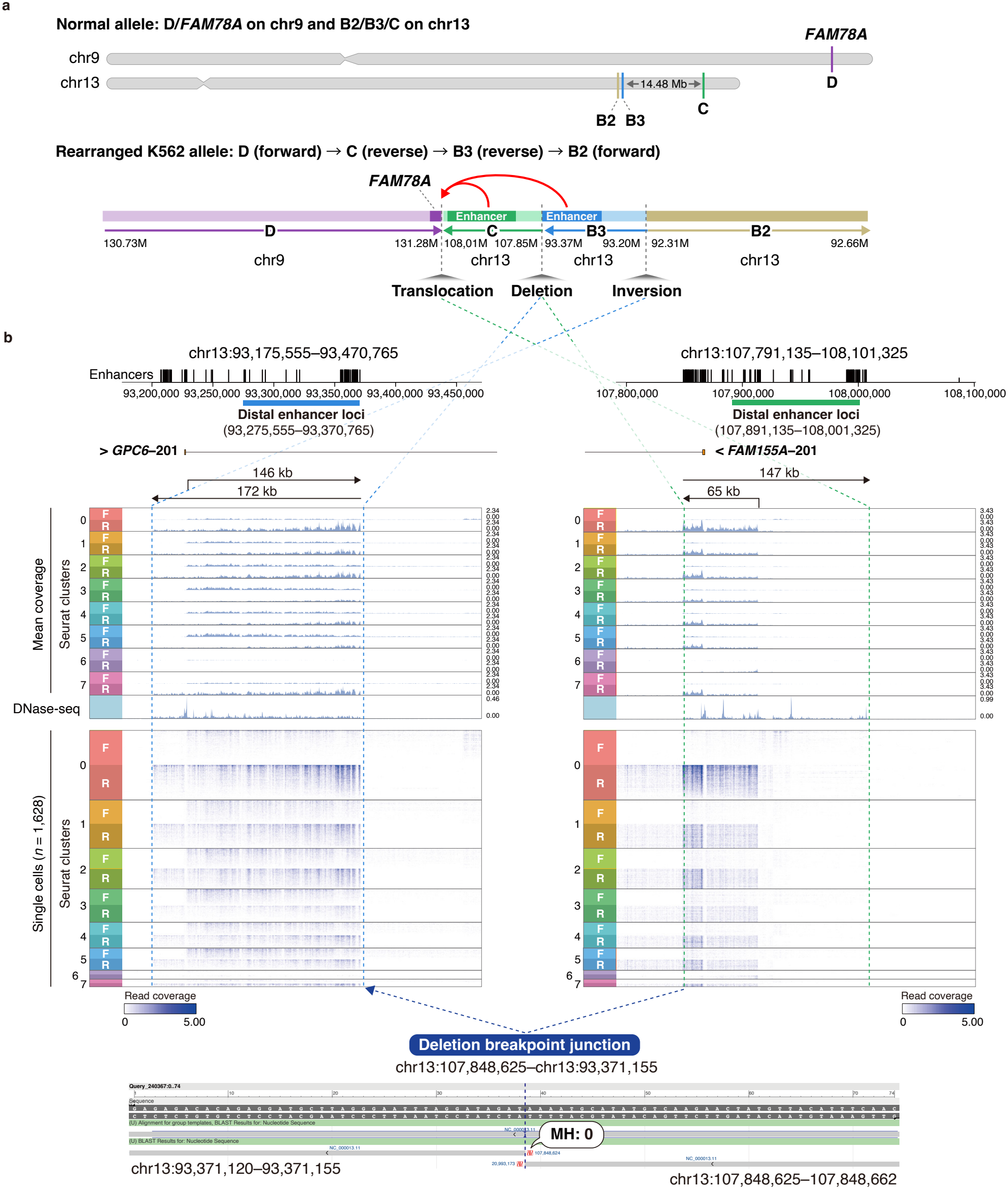
RNA junction detection at a reported deletion in the *FAM78A*-targeting enhancer-hijacking region. **a** Schematic of the normal and rearranged alleles at the *FAM78A*-targeting enhancer-hijacking region in K562 cells, with regions B2, B3, C and D designated according to Wang et al^54^. In the normal genome, *FAM78A* is located on chromosome 9, whereas regions B2, B3 and C are located on chromosome 13, with B3 and C separated by 14.48 Mb. Translocation, an approximately 14.48-Mb deletion and inversion in the rearranged K562 allele juxtapose the distal enhancers in regions B3 and C with *FAM78A*. Red curved arrows indicate the proposed enhancer activity targeting the *FAM78A* promoter. **b** Millefy plots showing bidirectional transcription across approximately 319 kb of the enhancer hijack region. Average strand-specific read coverage for each Seurat cluster is shown above the single-cell heatmaps, with DNase-seq coverage shown below. Enhancers defined by DNase-seq peaks and distal enhancer loci predicted from Hi-C data by Wang et al. are shown above the gene models. The read-mapping patterns did not correspond to the exon structures of *FAM155A* and *GPC6*, suggesting that they may represent transcription from the enhancer-hijacking region rather than expression of these genes. Bidirectional transcription was reduced in cluster 6. Among the structural rearrangements shown in (**a**), Dr. Disco detected an RNA junction corresponding to the approximately 14.48-Mb deletion. The BLASTn alignment shows a split read spanning this deletion breakpoint junction, with no microhomology detected (MH, 0 bp).

### Genomic validation of fusion junctions detected by Shin-RamDA-seq

To determine whether the fusion junctions detected by Shin-RamDA-seq were associated with genomic rearrangements, we performed targeted genomic DNA sequencing using E00-C and E60-B, parallel cultures distinct from those analysed by Shin-RamDA-seq (Supplementary Fig. 29a and b). The three known fusion junctions, *BCR–ABL1*, *NUP214–XKR3*, and *BAG6–SLC44A4*, were detected, and their genomic junction coordinates exactly matched those identified by Shin-RamDA-seq (Supplementary Fig. 29c). The *BCR–ABL1* and *NUP214–XKR3* genomic breakpoints also matched previously reported coordinates^31^, whereas, to our knowledge, the *BAG6–SLC44A4* genomic breakpoint has not been previously reported. None of these junctions was detected in TK6 cells. Notably, single-cell Shin-RamDA-seq detected the *NUP214–XKR3* junction despite a side-specific genomic VAF as low as approximately 0.2 in the bulk cell population (Supplementary Fig. 29d). None of the 212 *de novo* junction candidates yielded a PASS call in targeted genomic DNA sequencing using DNA from the parallel E60-B culture, which was distinct from the E60-A and E60-C discovery cultures. Their genomic origin therefore remains unconfirmed.

We further examined 24 selected *de novo* junction candidates and the three known fusion junctions by qPCR using pre-capture genomic DNA and cDNA generated from RNA simultaneously purified from the same cell aliquots. Only the three known fusion junctions were detected (Supplementary Fig. 30a). We therefore selected three *de novo* junctions at inactive gene or intergenic loci and performed qPCR using second-strand cDNA from the original Shin-RamDA-seq plate. For all three junctions, lower quantification cycle (Cq) values were observed in the same wells in which the corresponding junctions had been detected by Shin-RamDA-seq, whereas the other wells showed background-level values (Supplementary Fig. 30b). These results place the three junctions in second-strand cDNA before tagmentation, while leaving their native RNA origin unresolved.

## Discussion

Shin-RamDA-seq detects fusion junctions at single-nucleotide resolution and relates them to gene expression in individual cells. Genomic DNA sequencing confirmed breakpoint coordinates for three known fusions, including the newly mapped *BAG6–SLC44A4* junction. In etoposide-treated K562 cells, pro-death and pro-survival gene expression varied with detected fusion counts, associating fusion burden with cell-fate-related transcriptional responses.

Shin-RamDA-seq also resolves MH in intron–intron junction reads. Both translocation frequency and MH length vary among tumor types^3^. Together with genomic validation, these sequence features could inform hypotheses about DSB-repair pathway usage and its relevance to cancer evolution and therapeutic targeting^11,56,57^.

Although transcription-based detection is expected to capture fewer structural variants than whole-genome sequencing, it may preferentially identify structurally altered loci that are transcriptionally active and potentially relevant to cellular function. Unexpectedly, Shin-RamDA-seq detected numerous junctions involving transcriptionally inactive intergenic regions. These candidate junctions may reflect DSB-associated transcription, including damage-induced long non-coding RNAs. DSB formation has been reported to generate new chromatin compartments, termed D-compartments, that function as DSB-repair sites^58^. The detection of consecutive junctions involving three genomic regions within a single cell raises the possibility that these junctions formed within a shared DSB-repair compartment, although direct analysis of chromatin architecture is required to test this hypothesis.

Exon–exon junction analysis alone cannot readily distinguish fusion transcripts arising from genomic structural alterations from read-through or trans-splicing events that occur without genomic rearrangement. The combined detection of exon–exon and intronic or intergenic junctions links expressed fusion transcripts to candidate genomic breakpoints, thereby enabling targeted genomic validation. Targeted genomic DNA sequencing confirmed the precise breakpoint coordinates of three known fusions, demonstrating the accuracy of transcript-based breakpoint detection at these loci. Genomic confirmation was not obtained for the 212 *de novo* junction candidates tested in a separate parallel culture, leaving low-frequency events, culture-specific differences and false-positive calls as possible explanations. For three selected *de novo* candidates, detection in second-strand cDNA from the original Shin-RamDA-seq wells provided additional support for their presence before tagmentation. These findings support the utility of Shin-RamDA-seq for identifying candidate junctions for follow-up, while further orthogonal validation is needed to determine their native RNA and genomic origins.

The method also detected signatures relevant to cancer genome architecture, including eccDNA-like junctions and an intron–intron junction at a reported enhancer-hijacking region. Thus, Shin-RamDA-seq provides a framework for integrating structural-variant-associated junctions with gene expression in the same cells. Future multiomics approaches combining Shin-RamDA-seq with Hi-C and epigenetic profiling could reveal the chromatin and regulatory contexts in which structural alterations are transcribed and clarify how breakpoint-associated transcription influences cellular state and fate.

As a 384-well plate-based method, Shin-RamDA-seq provides moderate throughput compared with existing single-cell RNA-sequencing methods. Nevertheless, our semi-automated workflow using contactless and automated liquid handling can generate libraries from four 384-well plates within two days. Further increases in throughput will require full robotic automation or adaptation to scalable droplet- or microfluidic-based formats, as implemented in VASA-seq^23^ and scFAST-seq^59^. The optimized reaction conditions of Shin-RamDA-seq permit the use of N6 random hexamers with acceptable accuracy. Together with reduced reagent costs, this modification may facilitate scalable total-transcriptome analysis across a broader range of organisms.

## Online methods

### Cell sources and culture

5G6GR mouse embryonic stem (mES) cells were cultured as previously reported^1,60^. The human embryonic kidney cell line HEK293T was cultured in G-MEM with L-glutamine medium (Wako) supplemented with 10% FCS, 1× MEM nonessential amino acid solution (Nacarai Tesque), 1mM sodium pyruvate solution (Nacarai Tesque), and 0.1 mM 2-mercaptoethanol at 37°C. Mouse ES and HEK293T cells were kindly provided by Dr. Hitoshi Niwa from the Laboratory for Stem Cell Biology, Institute of Molecular Embryology and Genetics, Kumamoto University. The human chronic myelogenous leukemia cell line K562 was cultured in RPMI 1640 medium (Thermo Fisher Scientific) supplemented with 10% FBS at 37°C. The human colon cancer cell line HCT116, the human breast adenocarcinoma cell line MCF7, the moderately differentiated adenocarcinoma cell line LC-2/ad, and the human lung cancer cell line A549 were cultured in DMEM (Thermo Fisher Scientific) supplemented with 10% FBS at 37°C. K562 (RCB0027), HCT116 (RCB2979), MCF7 (RCB1904), LC-2/ad (RCB0440), and A549 (RCB0098) cells were obtained from RIKEN BRC through the National BioResource Project (MEXT, Japan). The human lymphoblast cell line TK6 (IVGT) (ECACC 13051501) was cultured in RPMI 1640 medium supplemented with 10% FCS, 1.8mM sodium pyruvate solution, and 1% penicillin‒streptomycin at 37°C.

### Etoposide treatment

K562 cells were treated with 0 μM (DMSO control), 30 μM, or 60 μM etoposide (Sigma‒Aldrich) for 4 hours, washed twice with PBS, and then cultured in fresh medium. For each condition, three separate culture dishes, designated Dish A, Dish B, and Dish C, were maintained as parallel cultures within the same experimental run. Cells in each dish were counted and passaged on days 2, 5, 8, 12, 15, 19, and 22 posttreatment in each dish. At each passage, a portion of the cells was cryopreserved for cell sorting, nucleus sample preparation, comet assay, and FISH analysis. HCT116 cells were treated with 0 μM (DMSO) or 50 μM etoposide for 3 hours, washed twice with PBS, and cultured in fresh medium. Cells were counted and passaged on days 2, 5, 8, and 12 post-treatment. On days 2 and 12, aliquots were cryopreserved for single-cell sorting.

### Sodium butyrate (NaB) treatment

Described in the Supplementary Methods.

### Nucleus sample preparation for K562 cells

Described in the Supplementary Methods.

### Flow cytometry analysis and cell sorting

HEK293T and mES cells were dissociated with 1× TrypLE Express (Thermo Fisher Scientific) at 37°C for 3 min. The single-cell suspensions were adjusted to 1 x 10^6 cells/ml and stained with 10 μg/ml Hoechst 33342 (Sigma‒Aldrich) in PBS at 37°C for 15 min to remove the double cells and measure the cell cycle. After staining, the cells were washed in PBS and stained with 1 μg/ml propidium iodide (PI; Sigma‒Aldrich) or 2 drops/ml TO-PRO3 Ready Flow Reagent (Thermo Fisher Scientific) for dead cell removal prior to cell sorting. Cultured K562, MCF7, LC-2/ad and A549 cells were washed twice with PBS and adjusted to 1 x 10×6 cells/ml. The cryopreserved K562 and HCT116 cells were thawed at 37°C, suspended in medium, washed twice with PBS, and adjusted to 1 x 10×6 cells/ml. Before single-cell sorting, cells were stained with 2 drops/ml TO-PRO3 Ready Flow Reagent or 4 drops/ml DRAQ7 DROP & GO (BioStatus). K562 cell nuclei were adjusted to 1 x 10×6 nuclei/ml in the nuclear sample buffer and stained with 10 μg/ml Hoechst 33342. Flow cytometry analysis and cell sorting were performed via the MoFlo Astrios EQ (Beckman Coulter). The data were analysed via FlowJo 8.1 software (FlowJo).

Single cells were collected in 0.1 μl of cell lysis buffer, which was overlaid with 1 μl of Vapor-Lock (Qiagen) to prevent evaporation^61^, in a 384-well LoBind PCR plate (Eppendorf). The K562 etoposide series consisted of one plate per condition, for a total of five plates; the HCT116 etoposide series consisted of one plate per condition, for a total of three plates. One plate each was used for the K562 and HEK293T benchmark series and for the MCF7, LC-2/ad, and A549 datasets. A total of 381 single cells were sorted into each 384-well plate. The remaining three wells (O24, P23, and P24) were left empty during cell sorting and reserved for the addition of 10 pg of Universal Human Reference RNA (UHRR; Agilent Technologies) as positive controls during library preparation. After sorting, the sample plate was immediately sealed with qPCR-sealing foil (Roche) or Optically Clear Heat Seal for PX1 PCR Plate Sealer (Bio-Rad) by heating at 170°C for 2 sec, centrifuged at 10,000 × g for 1 min at 4°C, mixed with ThermoMixer C (Eppendorf) at 2,600 rpm for 1 min at 4°C, and stored at −80°C until library preparation. In this step, do not use the Clear Peelable Seal for the PlateLoc Sealer (Agilent Technologies) under any circumstances, as it is not compatible with storage at −80°C. For bulk cell sorting, 50,000 cells were collected directly into a 1.5 mL tube containing 300 μl of TRIzol-LS (Thermo Fisher Scientific).

### Total RNA extraction

Total RNA was extracted from HEK293T, K562, HCT116, and mES cells via the Direct-zol RNA Microprep Kit (Zymo Research). A Bioanalyzer RNA 6000 Nano Kit (Agilent Technologies) was used for RNA quantification and quality assessment, ensuring that the sample RNA integrity number exceeded 9.0.

### RT‒RamDA II preamplification in a 96-well plate

Purified total RNAs (human brain (Takara Bio), HEK293T, K562, mouse brain (Takara Bio) and mES cells) were diluted to 10 pg/μl in cell lysis buffer (1 U/μl RNasin Plus (Promega), 10% RealTime ready Cell Lysis Buffer (Roche), 0.3% NP-40, and RNase-free water) from a 100ng/μl stock stored at −80°C. For experiments using Seraseq Fusion RNA Mix v4 (SeraCare Life Sciences, Inc.), 500 pg was used as the input for RT–RamDA II. The diluted RNA was dispensed (1 μl) into each well of a 96-well LoBind PCR plate (Eppendorf). The RNA sample was denatured at 70°C for 90sec and then held at 4°C until the next step. To eliminate genomic DNA and rRNA contamination, 1 μl of a genomic DNA and rRNA digestion mix (0.5× PrimeScript Buffer (Takara Bio), 0.2 U/μl of DNase I Amplification Grade (Thermo Fisher Scientific), 0.016 U/μl XRN-1 (NEB), and 3: 250,000 SIRV-Set 4 (including Iso Mix E0, ERCC and long SIRVs) (Lexogen) in RNase-free water) was added to 1 μl of the denatured sample. This mixture was incubated in a C1000 thermal cycler at 30°C for 5min and then held at 4°C. One microliter of RT-RamDA II mix (2.5× PrimeScript Buffer, 0.6 μM oligo(dT)18, 8 μM 1st NSR primers, 100ng/μl of T4 gene 32 protein (NEB), 30 mM ammonium sulfate (Hampton Research), 15% RealTime ready lysis buffer, and 3× PrimeScript enzyme mix (Takara Bio) in RNase-free water) was added to 2 μl of the digested lysates. This mixture was incubated at 25°C for 10min, 30°C for 10min, 37°C for 30min, 50°C for 5min, and 94°C for 5min. The mixtures were then held at 4°C. After RT, 2 μl of a second-strand synthesis mix (2.5× NEBuffer 2 (NEB), 3.125 mM GeneAmp dNTP Blend with dUTP (Thermo Fisher Scientific), 20 μM 2nd NSR primers, and 0.375 U/μl of Klenow Fragment (3′→5′ exo −) (NEB) in RNase-free water) was added to the samples. This mixture was incubated at 16°C for 60min and 80°C for 15min and then maintained at 4°C or stored at −30°C. In all steps, the plate was sealed at 165°C for 1 sec with the Clear Peelable Seal for PlateLoc Sealer and agitated at 2,000 rpm x 1 min at 4°C using the ThermoMixer C after dispensing the reagents. The sequences of human NSR primers were as described by Armour et al.^2^ (Supplementary Table 5).

### RT‒RamDA II preamplification in a 384-well plate

This method was performed with one-tenth of the reaction volume used in the 96-well format. All the reagent mixtures were dispensed into a 384-well PCR plate via a Mantis Liquid Handler with an LV molecular-grade chip (Formulatrix). During the dispensing of reagents, the sample plate was maintained at 4°C using a thermal station (long-side connector) (Agilent Technologies) set on the Mantis. Unless otherwise noted, in all steps, the plate was sealed at 165°C for 1 sec with the Clear Peelable Seal for PlateLoc Sealer and agitated at 2,600 rpm for 1 min at 4°C using the ThermoMixer C after the reagents were dispensed.

For each single-cell sample, 0.1 μl of cell lysis buffer (1 U/μl RNasin Plus, 10% RealTime ready Lysis Buffer, 0.3% NP-40, and RNase-free water) was dispensed into each well of 384-well LoBind PCR plates with 1 μl of Vapor-Lock predispensed in the wells, which served as single-cell collection plates. After dispensing, the collection plates were sealed with qPCR-sealing foil or Optically Clear Heat Seal for PX1 PCR Plate Sealer by heating at 170°C for 2 sec, centrifuged at 3,200 × g for 1 min at 4°C. These collection plates were stored at −80°C until single-cell sorting was performed.

For the total RNA samples (mES cells and UHRR), the indicated amount of purified total RNA (e.g., for the 10 pg condition, the concentration was adjusted to 100 pg/μl) was diluted in cell lysis buffer (1 U/μl RNasin Plus, 10% RealTime ready Lysis Buffer, 0.3% NP-40, and RNase-free water). The diluted RNA was dispensed (0.1 μl) into each well of the 384-well LoBind PCR plate with 1 μl of Vapor-Lock predispensed in the wells.

The single-cell or 10 pg of total RNA sample was denatured at 70°C for 90sec and held at 4°C until the next step. The denatured sample was treated with 0.1 μl of genomic DNA and rRNA digestion mix (0.5× PrimeScript Buffer, 0.2 U/μl of DNase I Amplification Grade, 0.016 U/μl XRN-1, and 3: 25,000 SIRV-Set 4 in RNase-free water), incubated in a C1000 thermal cycler at 30°C for 5min, and held at 4°C until the next step. The amount of SIRV-Set 4 added per well was the same as that used in the 96-well format. Next, 0.1 μl of RT-RamDA II mix (2.5× PrimeScript Buffer, 0.6 μM oligo(dT)18, 8 μM 1st-NSRs, 100ng/μl of T4 gene 32 protein, 30 mM ammonium sulfate, 15% RealTime ready Lysis Buffer, and 3× PrimeScript enzyme mix in RNase-free water) was added to 0.2 μl of the digested lysates. The RT-RamDA II reaction was performed in a volume of only 0.3 μl and incubated at 25°C for 10min, 30°C for 10min, 37°C for 30min, 50°C for 5min, and 94°C for 5 min. The mixtures were then held at 4°C. After RT-RamDA II, 0.2 μl of second-strand synthesis mix (1.25× NEBuffer 2, 2.34 mM GeneAmp dNTP Blend with dUTP, 20 μM 2nd-NSRs, and 0.375U/μl of Klenow Fragment (3′→5′ exo−) in RNase-free water) was added to 0.3 μl of the samples, resulting in a final volume of 0.5 μl. This mixture was incubated at 16°C for 60min, 80°C for 15min, and then maintained at 4°C or stored at −30°C. RamDA (−) was performed by replacing DNase I from the genomic DNA and rRNA digestion mix and T4 gene 32 protein from the RT-RamDA II mix with RNase free water.

### Assembly of the transposome for Tn5-Replacement

A linker oligonucleotide mixture was prepared with 100 μM each of Tn5ME-A and Tn5MErev-A1block, 100 mM RNase-free NaCl (Invitrogen), 80 mM Tris-HCl buffer solution (pH 8.0, Nacalai), and RNase-free water. The mixture, 10 μl in total, was incubated at 95°C for 3min and 90°C for 3min and then cooled from 90°C to 25.5°C at a rate of −0.5°C/30 sec before being maintained at 25°C. In this study, we utilized a hyperactive Tn5 transposase^62^. A purified in-house Tn5, produced by UNITECH, Inc., was diluted to a final concentration of 14.3 μM in storage buffer. The buffer consisted of 50 mM Tris-HCl (pH 7.5, Sigma‒Aldrich), 100 mM NaCl (Invitrogen), 0.1 mM EDTA (Invitrogen), 1 mM DTT (Thermo Fisher Scientific), 50% glycerol for molecular biology (Sigma‒Aldrich), and RNase-free water. The annealed 100 μM Tn5ME-A/Tn5MErev-A1block and the 14.3 μM in-house Tn5 were mixed at a 1:7 ratio. This mixture was then incubated and stirred via ThermoMixer C at 350 rpm for a duration ranging from 30 to 240 min at 23°C. The resulting Tn5-DNA complexes were stored at −30°C. Oligonucleotide sequences are provided in Supplementary Table 5.

### Assembly of the transposome for various Tn5-DNA assessments

Described in the Supplementary Methods.

### Tn5-Replacement library preparation for 96-well plate format

Tn5 replacement was performed by modifying a previously reported method^10,14,15^. We employed Tris acetate-based TMgAc-DMF buffer, as previously reported, for DNA tagmentation^63^. DNA purification was conducted via BiT-Mag96 (Samplatec), and 9 μl of AMPure XP (Beckman Coulter), diluted to 50% bead concentration, was added to 5 μl of the product after second-strand synthesis. To the completely dried AMPure XP beads, 3.75 μl of TMgAc-DMF tagmentation buffer (13.33 mM Tris acetate buffer (pH 7.6), sterile (bioWORLD), 6.67 mM MgCl2 (Invitrogen), 13.33% N,N-dimethyl formamide (Wako), and RNase-free water) was added to elute the double-stranded cDNAs. The assembled Tn5-DNA (Tn5ME-A/rev-A1block) complexes were diluted to 1/400 with dialysis buffer (20 mM HEPES-KOH (pH 7.5) (Nacalai), 100 mM NaCl, RNase-free (Invitrogen), 0.1 mM EDTA (pH 8.0), RNase-free (Invitrogen), 10 mM DTT, 0.1% Triton X-100 for molecular biology (Sigma‒Aldrich), 10% glycerol for molecular biology (Sigma‒Aldrich), and RNase-free water). A total of 1.25 μl of the diluted Tn5-DNA was added to the eluted cDNA and incubated at 55°C for 20 min for tagmentation. Following tagmentation, 1.25 μl of the replacement oligo mixture (0.6 μM Tn5MErev-BinvT, 0.1% sodium dodecyl sulfate solution BioUltra (Sigma‒Aldrich), and RNase-free water) was added to the sample and incubated in a thermal cycler under the following conditions: neutralization at 30°C for 10 min, denaturation at 65°C for 1 min, replacement at 45°C for 10 min, and a decrease in temperature from 45°C to 25°C at a rate of −0.5°C/30 sec, followed by 25°C for 1 min and holding at 4°C. Note: SDS concentrations had to be optimized between 0.1% and 0.2% depending on the tube and plate used. Next, 1.25 μl of the gap fill-in and ligation mixture (0.84 units/μl T4 DNA polymerase (NEB), 2 units/μl *E. coli* DNA ligase (NEB), 1.44 mM KAPA dNTP Mix (Kapa Biosystems), 0.16 mM β-nicotinamide adenine dinucleotide (NEB), and 1.2× NEBuffer r2.1 (NEB) in RNase-free water) was added, and the sample was incubated at 20°C for 15 min, followed by incubation at 75°C for 20 min. PCR enrichment was performed by adding 3 μl of the KAPA PCR polymerase mixture (4.08× KAPA HiFi Buffer Fidelity (Kapa Biosystems), 0.67 mM KAPA dNTP Mix (Kapa Biosystems), 0.0833 U/μl KAPA HiFi HotStart DNA Polymerase (Kapa Biosystems), and RNase-free water) and 2 μl of the premixed custom N7xx and S5xx V2 index adapters (6.25 μM each) to the sample postadapter ligation. The following conditions were used: denaturation at 95°C for 30 sec; 17 cycles of denaturation at 95°C for 10 sec, annealing at 55°C for 30 sec, and extension at 72°C for 30 sec; and a final extension at 72°C for 5 min. After PCR, the sequencing library DNA was purified with a 1.2× volume of AMPure XP beads and eluted with 24 μl of TE buffer. We quantified the samples with MultiNA and mixed them in an equimolar manner to create a pooled library. In all steps, the plate was sealed at 165°C for 1 sec with the Clear Peelable Seal for PlateLoc Sealer and agitated at 2,000 rpm for 2 min at 4°C using the ThermoMixer C after the reagents were dispensed.

### Tn5-Replacement library preparation for 384-well plate format

Following second-strand synthesis, 0.5 μl of the product was diluted with 5.5 μl of TMgAc-DMF buffer (14.55 mM Tris acetate buffer (pH 7.6), sterile, 7.27 mM MgCl₂, and 14.55% N,N-dimethyl formamide, and RNase-free water) using the Bravo automated liquid handling platform equipped with the 384-channel ST-head and filtered 30 μl tips (Agilent).

The Tn5-Replacement library preparation was performed using 1.5 μl of the 6 μl diluted cDNA sample. For qPCR-based quality control, another 1.5 μl of the diluted cDNA was further diluted fivefold by adding 6.0 μl of 0.01% NP-40, and 1.5 μl of the resulting dilution was used as the qPCR input. The remaining 3 μl of diluted cDNA was stored at −30°C as a backup. All subsequent operations were conducted with two-fifths of the reaction volume used in the 96-well format. Unless otherwise noted, reagent mixtures were dispensed using the Mantis with an LV molecular-grade chip. During reagent dispensing, the sample plate was maintained at 4 °C using a thermal station set on the Mantis. In all steps, the plate was sealed at 165°C for 1 sec with the Clear Peelable Seal for PlateLoc Sealer and agitated at 2,600 rpm for 2 min at 4°C using the ThermoMixer C after the reagents were dispensed. Tagmentation was performed by dispensing 0.5 μl of assembled Tn5-DNA (Tn5ME-A/rev-A1block) complexes (diluted 1:300 in dialysis buffer) to the 1.5 μl diluted cDNA sample and incubating at 55 °C for 20 min. Following tagmentation, 0.5 μl of replacement oligo mixture (0.8 μM Tn5MErev-BinvT, 0.125% sodium dodecyl sulfate solution BioUltra, 3.04 mM KAPA dNTP Mix, and RNase-free water) was added and incubated in a thermal cycler under the following conditions: neutralization at 30°C for 10 min, denaturation at 65°C for 1 min, replacement at 45°C for 10 min, and a decrease in temperature from 45°C to 25°C at a rate of − 0.5°C/30 sec, followed by holding at 25°C. Next, 0.5 μl of gap fill-in and ligation mixture (0.6 units/μl T4 DNA polymerase, 1.2 units/μl *E. coli* DNA ligase, 0.16 mM β-nicotinamide adenine dinucleotide, and 1.2× NEBuffer r2.1 in RNase-free water) was added, and the sample was incubated at 37 °C for 15 min, followed by incubation at 75 °C for 20 min. To the ligated samples, 1 μl of KAPA PCR polymerase mixture (4.5× KAPA HiFi Buffer Fidelity, 0.1 units/μl KAPA HiFi HotStart DNA Polymerase) was added. Immediately afterward, 1 μl of premixed custom N7xx and S5xx V2 index adapters (5 μM each) was added to libraries intended for sequencing on the NextSeq 500 platform. For libraries intended for sequencing on the NextSeq 1000 platform, 1 μl of premixed custom unique dual-index adapters (10 μM each) was added instead. Index adapters were added using the Bravo liquid handler equipped with a 384-channel ST head, resulting in a final volume of 5 μl. PCR enrichment was performed under the following conditions: denaturation at 95°C for 30 sec; 14 cycles of denaturation at 95°C for 10 sec, annealing at 55°C for 30 sec, and extension at 72°C for 30 sec; and a final extension at 72°C for 5 min. After PCR enrichment, 1 μl of product per well was collected using the Bravo system and mixed in equal volumes to create a pooled library. A total of 100 μl of the pooled library was purified three times using AMPure XP beads (1.2×, 1.6×, and 1.6×) and eluted in 50 μl of TE buffer. Oligonucleotide sequences are provided in Supplementary Table 5.

### qPCR quality control after second-strand synthesis

Described in the Supplementary Methods.

### Validation of the Y-shaped library construction method via tagmentation

Described in the Supplementary Methods.

### Evaluation of unpurified cDNA usage for Tn5-Replacement

Described in the Supplementary Methods.

### Sequencing library preparation for RamDA-seq and C1-RamDA-seq

Described in the Supplementary Methods.

### Sequencing library preparation for the SMART-Seq Stranded Kit

Described in the Supplementary Methods.

### Sequencing library preparation for bulk total RNA-seq

We prepared bulk-stranded total RNA-seq libraries using purified total RNA from HEK293T, K562 and HCT116 cells with the KAPA RNA HyperPrep Kit with RiboErase (HMR; Kapa Biosystems), according to the manufacturer’s protocol. We used 200 ng of purified total RNA as the input. For library preparation using Seraseq Fusion RNA Mix v4, 100 ng was used as the input. RNA fragmentation was performed at 85°C for 6 min, and library amplification was conducted for 9 PCR cycles for the total RNA samples and 10 PCR cycles for Seraseq Fusion RNA Mix v4. We prepared three technical replicates (*n* = 3) of the sequencing library.

### Library QC and sequencing

We performed QC of the pooled sequencing library DNA via the Bioanalyzer Agilent High-Sensitivity DNA Kit (Agilent Technologies) and the KAPA library quantification kit (Kapa Biosystems). Libraries of pooled single cells or 10 pg of RNA were sequenced via the Illumina NextSeq 500 platform. For the development series, PE 38 sequencing was employed, utilizing 10 pg of total RNA from mES cells and the HEK293T benchmarking series for Shin-RamDA-seq. The C1-RamDA-seq data were subjected to single-read 76 sequencing. PE 76 sequencing was executed for K562 benchmarking, the comparison between the Shin‒RamDA and SMART‒Seq Stranded Kits, and the K562 etoposide series. For K562 benchmarking, Shin-RamDA-seq libraries were prepared in a 384-well plate containing 381 single-cell wells and three positive-control wells, and 95 of the 381 single-cell libraries were selected for PE76 sequencing. The Illumina NextSeq 1000 platform was used to sequence libraries from the HCT116 etoposide series, NaB-treated K562 cells, and Seraseq Fusion RNA Mix v4 at 450 pM using PE111; MCF7, LC-2/ad, and A549 libraries at 450 pM using PE61; and bulk total RNA-seq libraries at 650 pM using PE151.

### Comet assay

We thawed cryopreserved cells in a water bath at 37°C, suspended them in medium, washed them twice with PBS, and adjusted the concentration to 5 x 10×5 cells/ml. We performed the comet assay via the OxiSelect Comet Assay Kit (Cell Biolabs) following the manufacturer’s instructions. We mixed aliquots of 10 μl of cells (totaling 5,000 cells) with 100 μl of OxiSelect Comet Agarose. We collected Vista Green DNA Dye fluorescence images via an Olympus IX83 microscope system (Olympus). We analysed the olive tail moment using CometScore 2.0 (Rex Hoover.com), a free software, as an indicator of DSBs^64^. We calculated the percentage of DSB-positive cells using an olive tail moment > 1 as an indicator of DSB-positive cells.

### RT–PCR and Sanger sequencing validation of fusion transcripts

For reverse transcription, 11 μl of purified bulk total RNA (Day 22 Etoposide (−): 35.98 ng/μl, Day 2 Etoposide (+): 35.08 ng/μl, and Day 22 Etoposide (+): 29.72 ng/μl), 50 μM Oligo-dT primer, and 1 μl of 10 mM dNTP mix (Thermo Fisher Scientific) were combined. The mixture was denatured for 5 min at 65°C. Subsequently, 4 μl of 5× First Strand Buffer (Thermo Fisher Scientific), 1 μl of 0.1 M DTT (Thermo Fisher Scientific), 1 μl of 40 U/μl RNaseOut (Thermo Fisher Scientific), and 1 μl of 200 U/μl SuperScript III (Thermo Fisher Scientific) were added. The solution was reverse transcribed at 55°C for 1 hour and then at 70°C for 15 min. Following reverse transcription, 1 μl of 2 U/μl *E. coli* RNase H (Thermo Fisher Scientific) was added, and the solution was incubated at 37°C for 20 min. We examined 12 constitutively expressed fusion junctions detected in E00 and/or bulk samples and 33 junctions detected in Day 2 E60. For PCR, 1 μl of 10× diluted cDNA, 0.1 μl of 1.25 U/μl MightyAmp DNA Polymerase (Takara Bio), 7.5 μl of 2× MightyAmp Buffer Ver. 2, 0.5 μl of 10 μM forward primer, and 0.5 μl of 10 μM reverse primer were combined. The thermal cycling steps were as follows: denaturation at 98°C for 2 min; 38 or 50 cycles of denaturation at 98°C for 10 sec, annealing at 62°C for 15 sec, and extension at 72°C for 10 sec; and a final extension at 72°C for 20 sec. *BCR–ABL1* was subjected to 38 PCR cycles, and all other junctions were subjected to 50 cycles. PCR products were visualized via electrophoresis. Products showing a band of the expected size were treated by adding 1 µl of ExoSAP-IT (Thermo Fisher Scientific) to the remaining PCR product, followed by incubation at 37°C for 30 min and heat inactivation at 80°C for 15 min. The purified products were subjected to Sanger sequencing by Eurofins Genomics using the corresponding forward or reverse PCR primer. Each sequencing sample contained 5 μl of the purified PCR product and 1 μl of the corresponding 10 μM primer in a final volume of 15 μl. The resulting sequences were examined for the predicted fusion-junction sequences. Oligonucleotide sequences are provided in Supplementary Table 5.

### Fluorescence in situ hybridization (FISH)

The cryopreserved cells were thawed in a water bath at 37°C, resuspended in medium, washed twice with PBS, and adjusted to a concentration of 3 x 10^5 cells/ml in PBS supplemented with 0.1% BSA. Sample slides were prepared by centrifuging 100 μl of the cell suspension for 2 min at 400 rpm via a CytoSpin 4 (Thermo Fisher Scientific). After air drying, the slides were immersed in 100% methanol for 5 min at 25°C to fix the cells. Fixed cells were treated with protease solution (GSP Research, Inc.) for 20 to 30 min at 37°C and washed twice with 2× SSC. Following dehydration with 70% ethanol and 100% ethanol, 6 μl of Split Dual Color (FITC and TexRed) FISH Probe solution (manufactured and designed by GSP Research, Inc.) was added to the sample slide, and denaturation was performed at 75°C for 5 min. After denaturation of the nuclei and probe, hybridization was carried out at 37°C for 20 hours. Posthybridization was performed with 2× SSC containing 0.3% NP-40 at 25°C for 5 min, 72°C for 2 min, and with 2× SSC at 25°C for 5 min. Nuclear staining and mounting were performed via ProLong Glass Antifade Mountant with NucBlue Stain (Hoechst 33342; Thermo Fisher Scientific), and fluorescence imaging was conducted via an IX83 microscope system with a 100x objective lens. The region of the red probe upstream of the *BCR* is part of the Philadelphia chromosome formed by translocation and is known to be tandemly amplified. Hence, in K562 etoposide (−), the red spots were aggregated, making it difficult to accurately count the number of spots.

### RNA sequencing data analysis

Annotation: We used the genome sequences of the GRCh38 primary assembly and the GENCODE gene annotation v37 on the primary assembly sequence regions for the human data and the genome sequences of the GRCm39 primary assembly and the GENCODE gene annotation vM26 on the primary assembly sequence regions for the mouse data.

Ramdaq: We used ramdaq (https://github.com/rikenbit/ramdaq) (version 1.9), a Nextflow-based pipeline for QC and preprocessing of scRNA-seq data, as follows. Adapter and quality trimming of FASTQ files were performed by fastq-mcf **(ea-utils, v1.1.2.779)**. Read QC before and after the trimming step was performed via FastQC **(v0.11.8)**. The trimmed reads were mapped via HISAT2 **(v2.2.0),** and BAM file preprocessing (sorting and indexing) was performed via SAMtools **(v1.10)**. The quantification of gene-level and transcript-level expression was performed via RSEM **(v1.3.3) in transcripts per million** (TPM). bam2wig (**RSeQC, v3.0.1**) was used for converting the BAM files into BigWig files for read coverage analysis. QC of the genome alignment was performed using RSeQC for calculating the read distribution (read_distribution.py) and read strandness (infer_experiment.py) and using ReadCoverage.jl (https://github.com/bioinfo-tsukuba/ReadCoverage.jl) (**v0.1.3**) for calculating gene body coverage. The alignment and quantification of rRNA reads were performed via HISAT2 and SAMtools. The alignment and quantification of the SIRV reads were performed via HISAT2, SAMtools, and RSEM. The percentage of reads mapped to each biotype was quantified via featureCounts (Subread, version 2.0.1).

#### K562 etoposide series

Single-cell samples that met the criteria of having more than 0.5 M reads after fastq-mcf trimming and a genome mapping rate exceeding 50% were selected for downstream analysis. A total of 1,628 cells (Day 2 E00-A: 371, Day 2 E60-A: 231, Day 2 E60-C: 285, Day 22 E60-A: 371, and Day 22 E60-C: 370 cells) were utilized for downstream analysis.

#### HCT116 etoposide series

We used a set of single-cell samples with a minimum of 0.378 M reads after fastq-mcf trimming and a minimum genome mapping rate of 70.8% for downstream analysis. A total of 1,038 cells (Day 2 Eto (−): 366, Day 2 Eto (+): 301, and Day-12-Eto (+): 371 cells) were utilized for downstream analysis.

#### Single-cell samples for K562 benchmarking

Datasets, read preprocessing, quality control and downsampling are described in the Supplementary Methods. Reads were proportionally downsampled using the median read count of Shin-RamDA-seq (1,376,902 reads per cell) as the reference.

For fusion-transcript benchmarking, paired-end reads were further processed using fastq-mcf with a maximum read length of 75 bp and a minimum retained read length of 32 bp. The resulting FASTQ files were used for fusion-transcript detection, as described under “Benchmarking of fusion-transcript detection across single-cell RNA-seq methods” in the Supplementary Methods.

#### The various total RNA samples for comparative analysis with commercially available kits

SMART-Seq Stranded Kit data were trimmed at three bases from the 5′ end of Read 2 with the command ‘fastx_trimmer -f 4’ before downsampling was performed. Shin-RamDA-seq and SMART-Seq Stranded Kit data were downsampled to 4M reads per sample via the command ‘seqkit sample -n 4000000’. These samples were then analysed with ramdaq using ‘--maxReadLength 72’ and ‘--stranded fr-firststrand’.

#### Total RNA samples for Seraseq Fusion RNA Mix v4 benchmarking

SMART-Seq Stranded Kit data were trimmed at three bases from the 5′ end of Read 2 with the command ‘fastx_trimmer -f 4’ before performing downsampling. Bulk total RNA-seq (100 ng), Shin-RamDA-seq (500 pg), and SMART-Seq Stranded Kit (500 pg) data were downsampled to 10M reads per sample via the command ‘seqkit sample -n 10000000’. These samples were then analysed with ramdaq using ‘--maxReadLength 108’ for Shin-RamDA-seq and SMART-Seq Stranded Kit data and ‘--maxReadLength 150’ for bulk total RNA-seq data, together with ‘--stranded fr-firststrand’. Subsequently, STAR-Fusion was performed on FASTQ files processed with fastq-mcf.

#### Single-cell samples for MCF7, LC-2/ad, and A549

The data were analysed with ramdaq using --maxReadLength 60 and --stranded fr-firststrand. Cells with more than 0.5 million reads after fastq-mcf trimming and a genome-mapping rate exceeding 50% were retained, resulting in 354 MCF7, 295 LC-2/ad, and 369 A549 cells. Subsequently, STAR-Fusion was performed on the FASTQ files processed with fastq-mcf.

#### Single-cell samples for K562 NaB treatment

The data were analysed with ramdaq using --maxReadLength 110 and --stranded fr-firststrand. Cells with more than 0.5 million reads after fastq-mcf trimming and a genome-mapping rate exceeding 50% were retained, resulting in 158 untreated [K562 NaB (−)] and 213 NaB-treated [K562 NaB (+)] cells. Subsequently, STAR-Fusion was performed on the FASTQ files processed with fastq-mcf.

### Cell clustering and marker gene detection via Seurat

We utilized Seurat v4.3.0^65^ to perform cell clustering and to obtain cluster marker genes from the K562 scRNA-seq data. The expression count data, as TPM values, were normalized using the natural logarithm (ln) TPM + 1. Dimensionality reduction and clustering were conducted via the top 2,000 variable genes, employing Seurat’s “FindClusters” function with default parameters. The marker genes for each cluster were identified via the default parameters of the “FindMarkers” function (p_val_adj < 0.05, avg_log2FC > 1). To apply the "FindMarkers" function in Seurat v4.3.0, prior execution of the "NormalizeData" function was required owing to the assumption of UMI count usage, which was resolved in Seurat v4.4.0. In this study, to avoid double normalization, we executed the "NormalizeData" function and then reverted the resulting values back to the original ln(TPM + 1) values. Cell-cycle scoring and regression were performed using the “CellCycleScoring” function with default parameters and the canonical S-phase and G2/M-phase gene sets reported by Tirosh et al. ^66^ (Supplementary Table 6). Enrichment analysis of the marker genes for each cluster was performed using g:Profiler, and the GO Biological Process driver terms were used for functional interpretation^67^.

### Millefy

We used Millefy (version 0.1.8) ^35^ to visualize single-cell read coverage in the scRNA-seq data. The read coverage data, which were BigWig files, and the gene annotation data, which were GTF files, were used as inputs for Millefy.

### STAR-Fusion

We used STAR-Fusion (v1.11.1; https://hub.docker.com/r/trinityctat/starfusion/) to identify exon–exon gene fusion junctions^4^. To construct the ‘CTAT Genome Lib’, we used the Perl script ‘prep_genome_lib.pl’ and executed it with ‘GRCh38.primary_assembly.genome.fa’, ‘gencode.v37.primary_assembly.annotation.gtf’, and ‘fusion_lib.Mar2021.dat.gz’ (available at https://github.com/FusionAnnotator/CTAT_HumanFusionLib/releases). Default STAR-Fusion parameters were used with --FusionInspector validate, --examine_coding_effect, and --denovo_reconstruct for candidate validation, coding-effect assessment, and *de novo* reconstruction, respectively. Per-cell finspector.FusionInspector.fusions.tsv files were merged while retaining cell identifiers, and fusion transcripts were classified by the chromosomes, positions, and orientations of both breakpoints.

For the K562 etoposide-treated single-cell sample, cells were analysed via STAR-Fusion with PE75. FFPM values, which reflect fusion transcript expression levels, and the number of detected fusion transcripts per cell were integrated into the Seurat object as metadata. Enrichment analysis was performed with ShinyGO 0.85.1^68^ with the unique set of left and right transcripts detected in cluster 0. Genomic structural visualization of transcript fusions via Circos plots was carried out via shinyCircos^69^. The fusion transcripts detected at the single-cell level were integrated for each condition, and those detected in one or more cells were displayed in the Circos plot. Bulk total RNA-seq without etoposide treatment was performed STAR-Fusion with PE150 (*n* = 3; 19, 26, and 30M reads after fastq-mcf trimming) for the Circos plot. All fusion transcripts detected in the bulk RNA-seq (*n* = 3) were displayed in the Circos plot.

### Dr. Disco

We used Dr. Disco (version 0.18.3) ^5^ to identify fusion junctions and infer candidate genomic breakpoints from the scRNA-seq data. We ran STAR and Dr. Disco on trimmed FASTQ files from individual cells using an in-house Nextflow pipeline as follows:

1. STAR (version 2.7.8a) was run on the FASTQ files with the parameters indicated in the manual of Dr. Disco (https://github.com/yhoogstrate/dr-disco/blob/v0.18.3/README.md) with slight modifications: ‘--chimOutType SeparateSAMold’ to make STAR produce Chimeric.out.sam, ‘--readFilesCommand gunzip -c’ to make STAR accept gzipped FASTQ files, ‘--runThreadN’, and ‘--sjdbOverhang 150’. This produced a chimeric SAM file.
2. SAMtools view subcommand (version 1.16.1) was used with the parameters ‘-b -h -S’ to convert the SAM file into the BAM file.
3. The dr-disco ‘fix’ subcommand was used with the default parameters for fixing the BAM files.
4. The dr-disco ‘detect’ subcommand was used with the default parameters for estimating breakpoints.
5. The dr-disco ‘classify’ subcommand was used for filtering false positives with the ‘--only-valid’ option and using the lists of blacklist regions (blacklist-regions.hg38.bed) and junctions (blacklist-junctions.hg38.txt) (https://github.com/yhoogstrate/dr-disco/tree/master/share).
6. The dr-disco ‘integrate’ subcommand was used for integrating the breakpoint information with the gene annotations in GTF format (GENCODE v37).

As a result, we obtained a list of fusion breakpoint site detection events in any cell, including 2,747 events in K562 cells and 316 events in HCT116 cells. To facilitate interpretation of the strand information of the breakpoints in the output table (‘*.dr-disco.integrated.txt’) of Dr. Disco, we converted them as follows. We annotated ‘A’ and ‘B’ as the donor and acceptor on the basis of the fractions of reads supporting the annotation: if ‘pos-A-donor’/(‘pos-A-donor’ + ‘pos-A-acceptor’) > 0.5, then A is a donor; if ‘pos-B-donor’/(‘pos-B-donor’ + ‘pos-B-acceptor’) > 0.5, then B is a donor; otherwise, the donor is ‘Undetermined’. Accordingly, annotations of chromosomes, positions, and directions of A and B were copied to the annotations of donors and acceptors. Because Dr. Disco reports the donor strand in the reverse orientation of the supporting reads (a convention used for constructing breakpoint graphs), we restored the original strand orientation by inverting the strand of every donor entry in the output table before further annotation. Next, we classified donors and acceptors into four exon–intron types: ‘intergenic’ (located outside any gene body), ‘complex’ (annotated name is not a gene name), ‘exon’ (located within exons), and ‘intron’ (otherwise) on the basis of gene annotations with the indicated priority. Each breakpoint was subsequently annotated on the basis of the pair of donor and acceptor exon–intron types.

### Classification of microhomology

From the 2,747 fusion junctions identified in the K562 scRNA-seq data of the etoposide series, we selected those classified as intron–intron, intron–intergenic, intergenic–intron, or intergenic–intergenic in the exon_intron_type field (470/2747). To focus on interchromosomal junctions, we further filtered them to include only those with a genomic distance value of Inf (218/2747).

For each of the 218 interchromosomal fusion junctions, where both sides were located in intronic or intergenic regions, split reads that spanned both sides of the breakpoint were extracted via the Dr. Disco bam-extract subcommand. These read sequences were first analysed using NCBI BLASTn to identify MH at single-nucleotide resolution. Junctions for which MH-supporting coordinates could not be uniquely determined by BLASTn because of multimapping or other ambiguities were reanalysed using UCSC BLAT. Candidate alignment pairs were required to map to the expected chromosomes and strands, form an adjacent or overlapping junction-spanning structure on the query read, and be supported by primary, supplementary, or mate-read alignments in the Dr. Disco BAM files. When multiple alignments were found on the expected chromosome, the alignment with the highest sequence identity was selected. Supplementary aligned segments of 10 bp or less and junctions for which the alignment overlap defining MH could not be interpreted unambiguously were excluded. MH length was determined using BLASTn coordinates for uniquely resolved junctions and BLAT coordinates otherwise, resulting in 211 evaluable junctions (Supplementary Table 4). The classification of MH at the candidate breakpoints and interpretation of sequence features associated with DSB repair followed the methodologies described in previous studies^3,11,48^. Junctions with insertions or MH lengths of 0–2 bp were classified as consistent with c-NHEJ, whereas those with MH lengths of 3–100 bp were classified as consistent with alt-EJ.

### Construction of fusion gene models

Described in the Supplementary Methods.

### Sample preparation for genomic validation

Described in the Supplementary Methods.

### Custom capture probe design

Described in the Supplementary Methods.

### Targeted genomic DNA sequencing and structural-variant analysis

Described in the Supplementary Methods.

### Junction-specific qPCR primer design

Described in the Supplementary Methods.

### qPCR validation of genomic junctions and fusion transcripts

Described in the Supplementary Methods.

### Read coverage for the full-length transcript (absolute coverage)

Described in the Supplementary Methods.

### Variation in depth of coverage (VDoC)

Described in the Supplementary Methods.

### Preparation of datasets for HEK293T benchmarking

Described in the Supplementary Methods.

### Pseudotime analysis

For pseudotime analysis of single-cell RNA-seq data, we used the K562 scRNA-seq dataset clustered by Seurat in “Cell clustering and marker gene detection via Seurat”. We prepared a subset of the gene expression matrix, which was used as input for Seurat, to include only cells corresponding to clusters 0, 6, and 7. We subsequently used this subset for pseudotime inference with the slingshot package in R (version 2.8.0) ^70^, employing principal component analysis (PCA) for dimensionality reduction.

### Gene expression dynamics associated with detected fusion counts and functional enrichment analysis

A total of 547 cells belonging to Seurat cell clusters 0, 6, and 7 were analysed. Cells were ranked by their detected fusion counts, and these ranks were used as fusion pseudotime. Raw gene expression counts were modelled using negative binomial generalized additive models implemented in tradeSeq (version 1.14.0), with fusion pseudotime and cell–lineage weights derived from Slingshot (version 2.8.0) as inputs. Expression changes were assessed using associationTest, with significance defined as a BH FDR < 0.1.

For genes showing significant expression changes, expression levels were predicted at 50 points along fusion pseudotime. Predicted expression levels were log1p-transformed and z-score standardized across prediction points for each gene. Genes were then grouped into five expression classes using k-means clustering. Solid lines indicate the mean standardized predicted expression within each class, and shaded regions indicate the 2.5th–97.5th percentile range across genes at each prediction point. The *x* axis tick labels indicate detected fusion counts corresponding to the rank-based pseudotime.

Functional enrichment analysis of GO terms and pathways was performed for the genes in each class using g:Profiler via the gprofiler2 R package (version 0.2.3). Multiple testing correction was performed using g:SCS, a correction method developed specifically for g:Profiler, with adjusted *P* < 0.05 considered significant. The functions of each class were summarized based on the enrichment results and the known functions of genes involved in cell death and survival. The indicated genes were classified and colour-coded as pro-death, pro-survival/anti-death, context-dependent, or predominantly associated with cell-cycle arrest. Top annotation bars show cell-cycle phase, Seurat cell cluster, and detected fusion count in the same cell order.

### Analysis of read aggregation around candidate genomic breakpoints

We analysed the read aggregation pattern around candidate genomic breakpoints inferred at transcriptionally inactive intergenic loci as follows.

1. Defining candidate breakpoints at transcriptionally inactive intergenic loci: We selected fusion junction sites detected after etoposide treatment from the 2,747 fusion junctions. First, the breakpoints that met either of the following conditions were excluded: (1) the donor gene and acceptor gene were the same; (2) the donor and acceptor genes were on the same chromosome, and the breakpoint distance was less than or equal to 10,000; (3) the chromosome notation was "."; (4) the breakpoint was detected in the control sample (Day 2 with 0 μM etoposide). As a result, we obtained a unique list of 1,721 candidate breakpoint sites at transcriptionally inactive loci detected after etoposide treatment. We subsequently extracted junction donor/acceptor sites from intergenic regions. We designated the junction donor sites whose “exon_intron_donor” was “intergenic” as “intergenic_donor” and the junction acceptor sites whose “exon_intron_acceptor” was “intergenic” as “intergenic_acceptor”.
2. Creating donor/acceptor BED files by direction: We classified intergenic donor and acceptor sites based on strand direction: Donor sites:
  - Forward strand (+): intergenic_donor_F: 33 sites
  - Reverse strand (−): intergenic_donor_R: 44 sites
  Acceptor sites:
  - Forward strand (+): intergenic_acceptor_F: 165 sites
  - Reverse strand (−): intergenic_acceptor_R: 189 sites
  Each detected fusion site was extended by ± 10 bp to create the BED files.
3. Removing sites within transcriptionally active loci: We extended each fusion site in the BED files from the previous step by ± 5 kb. For each fusion site, single-cell read coverage profiles were visualized using Millefy with GENCODE v37 annotations, while bulk total RNA-seq data were visualized using JBrowse 2. We manually identified and excluded fusion sites as transcriptionally active loci if they met any of the following criteria: (1) read coverage observed around the site in all single-cell and bulk total RNA-seq samples; (2) intergenic in terms of GENCODE annotation but registered as a feature in RefSeq annotation. The final number of DSB sites used for analysis was as follows:
  - ‘intergenic_donor_F’: 20 sites
  - ‘intergenic_donor_R’: 38 sites
  - ‘intergenic_acceptor_F’: 131 sites
  - ‘intergenic_acceptor_R’: 159 sites
4. Defining BigWig Files: From the BAM files generated by HISAT2 in “RNA sequencing data analysis”, we extracted the forward and reverse reads (i.e., reads belonging to the ‘+’ and ‘-’ strands of the genome) and generated ‘forward.bam’ and ‘reverse.bam’ files using BamTools (v2.5.1) ^71^, specifying the ‘-tag’ option as ‘XS:+’ or ‘XS:-’, respectively. These BAM files were converted to BigWig format via RSeQC’s bam2wig.py with normalization options ‘--chromSize GRCh38.primary_assembly.genome.fa.fai’, ‘--skip-multi-hits’, and ‘--wigsum 100000000’.
5. Calculating read coverage with deepTools: We used the ‘computeMatrix reference-point’ command in deepTools (v3.5.1) to calculate read coverage per genome region for forward.bw and reverse.bw files across cells in each cluster. The following options were used: ‘--referencePoint center’, ‘-b 5000’, ‘-a 5000’, ‘--sortRegions no’, ‘--binSize 100’. The genomic regions were specified via the BED files for ‘intergenic_donor_F’, ‘intergenic_donor_R’, ‘intergenic_acceptor_F’, and ‘intergenic_acceptor_R’. For the genomic regions specified by each of the BED files, the read coverages were calculated separately for forward.bw and reverse.bw for each cell.
6. Data processing and visualization in R: The results were imported as matrix data via profileplyr (v1.16.0) in R. For the aggregation plots in Fig. 5f, the following procedures were conducted:
  1. For each individual cell, read coverages at DSB sites were aggregated into 100-bp bins, separately for each predefined category.
  2. The aggregated read coverages were averaged across the cells of each cluster as follows:
    ○ Left transcripts, sense: Forward-donor_F + Reverse-donor_R
    ○ Left transcripts, antisense: Forward-donor_R + Reverse-donor_F
    ○ Right transcripts, sense: Forward-acceptor_F + Reverse-acceptor_R
    ○ Right transcripts, antisense: Forward-acceptor_R + Reverse-acceptor_F
  3. Peaks were visualized via ggplot2 (v3.4.4) in tidyverse (v2.0.0). For the heatmaps in Supplementary Fig. 25, the following procedures were conducted:
    ○ We calculated the summary of sample matrix data for each fusion transcript DSB site (rows) and bin (columns).
    ○ Supplementary Fig. 25a (category-level)
      - Matrix shape: samples (rows) × bins (columns).
      - Each cell contains the sum of peak signals aggregated across all DSB sites within each category.
    ○ Supplementary Fig. 25b (cluster-level)
      - Matrix shape: DSB sites (rows) × bins (columns).
      - Each DSB site contains the sum of peak signals aggregated across all cells within each cluster.
    ○ All matrices were transformed with a pseudocount and natural log: ln(x + 1).
    ○ A heatmap was generated via the R pheatmap package (v1.0.12)

### Analysis of sequence features around candidate de novo genomic breakpoints

Described in the Supplementary Methods.

## Code availability

All custom computer codes used in the generation or processing of the described data are available at https://github.com/rikenbit/shin-ramda-seq-paper.

## Data availability

The data are available at the Gene Expression Omnibus under accession number GSE273057 and GSE304940. For K562 benchmarking, we used the following accession numbers: GSE296406 (STORM-seq), GSE181544 (SMART-Seq Stranded Kit), GSE85534 (Smart-seq2; Guillaumet-Adkins et al.), E-MTAB-7239 (Smart-seq2; Natarajan et al.) and PRJNA413830 (SMART-Seq v4). The DNase-seq data for K562 cells were obtained from the ENCODE Consortium (ENCFF414OGC and ENCFF821KDJ). For HEK293T benchmarking, we used the following accession numbers: GSE176588 (VASA-seq), GSE151334 (Smart-seq-total), GSE53386 (SUPeR-seq), GSE78968 (MATQ-seq), E-MTAB-8735 (Smart-seq3), E-MTAB-11467 (Smart-seq3xpress) and PRJNA816486 (FLASH-Seq). We obtained the FASTQ files for HEK293T sequencing with 10x Genomics Chromium v3.1 chemistry (“1k 1:1 Mixture of Human HEK293T and Mouse NIH3T3 Cells, 3′ LT v3.1”) on the 10x Genomics dataset page (https://www.10xgenomics.com/jp/resources/datasets/1-k-1-1-mixture-of-human-hek-293-t-and-mouse-nih-3-t-3-cells-3-lt-v-3-1-3-1-low-6-0-0). Source Data are provided with this paper.

## Acknowledgements

We thank Yasuyuki Ohkawa (Division of Transcriptomics, Medical Institute of Bioregulation, Kyushu University) for providing the Tn5 plasmid vector. We thank Osamu Ohara and Yong-Woon Han (Laboratory for Integrative Genomics, RIKEN IMS) for providing the Tn5 protein and for their valuable suggestions on the tagmentation method. We thank the members of the Laboratory for Bioinformatics Research, particularly Mariko Yamane, for helping with cell culture and Akihiro Matsushima for managing the IT infrastructure. We also thank Hitoshi Niwa (Laboratory for Stem Cell Biology, Institute of Molecular Embryology and Genetics at Kumamoto University) for providing the mES and HEK293T cells. This work was partially supported by the Japan Science and Technology Agency, CREST Grant Number JPMJCR21N6, Japan. This work was partially supported by the Japan Society for the Promotion of Science (JSPS) KAKENHI Grant Numbers JP18H04049, JP21H05245, JP23H00384, JP19H05544, JP20K20457, JP22K17992, JP22KK0285, JP22KK0125 and JP23H04149. This work was partially supported by the Japan Agency for Medical Research and Development (AMED) under Grant Numbers JP21cm0106474h0002 and JP23fk0210093. This work was partially supported by JST-NBDC DICP JPMJND2402. This work was partially supported by the RIKEN–AIST Joint Research Fund. This work was partially supported by the Stage Transition Project, Aging Program and TRIP-AGIS in RIKEN. This work was partially supported by the Medical Research Center Initiative for High Depth Omics, the Multilayered Stress Diseases, and Nanken-Kyoten, Science Tokyo.

## Contributions

T.H., H.O., K.T., N.A. and I.N. designed and configured the various approaches used in this study. T.H. and M.K. developed the Shin-RamDA-seq experimental workflow. M.K. performed Shin-RamDA-seq library preparation and sequencing. T.H. performed the cell sorting. M.K. performed cell culture and DNA-FISH. T.S. performed the cellular experiments, RT–PCR, and comet assay. M.U. performed C1-RamDA-seq library preparation and sequencing. Y.S. contributed to the production of Tn5 protein synthesis. M.Y., H.O., T.H., T.I., and I.N. analysed the data. T.H., H.O., M.Y., K.T., N.A. and I.N. prepared the figures and wrote the manuscript. All the authors have read and approved the final manuscript.

## Competing interests

T.H., Y.S. and I.N. are named inventors on patent application WO2016052619A1 relating to the RT-RamDA method underlying Shin-RamDA-seq; the application and associated rights are owned by RIKEN. T.H. and I.N. are also named inventors on patent application WO2024157925A1 relating to suppression of rRNA-derived reverse transcription, a potential mechanism discussed but not directly demonstrated in this study. The latter application was filed by RIKEN and Toyobo Co., Ltd. The remaining authors declare no competing interests.

## Corresponding authors

Address correspondence to: Tetsutaro Hayashi; Itoshi Nikaido

