## Supplementary Information for "Shin-RamDA-seq: High-sensitivity stranded total RNA sequencing for identifying genomic structural variations through breakpoint detection at single-base and single-cell resolution"

#### *Supplementary note 1*

##### *Shin-RamDA-seq successfully reduced the number of rRNA-derived reads and provided strand-specific transcriptional information*

The most common method for stranded RNA-seq, employed as a bulk RNA-seq method, combines dUTP incorporation into the second strand with Y-shaped Illumina adapters[1]. However, this method is unsuitable for single-cell RNA sequencing, where multiple samples are processed, owing to the requirement for DNA purification after ligation. Therefore, we explored a method using Tn5 tagmentation, which does not necessitate purification after adapter insertion.

Tn5-A/B tagmentation, used in Nextera XT kits and other products, forms four Tn5-DNA complexes in principle (Supplementary Fig. 1a). Tagmentation results in the formation of four different DNA fragments with a combination of linker sequences (light blue and yellowish green) at both ends. DNA fragments with the same linker at both ends are not amplified via PCR, resulting in a library conversion efficiency of 50%. This method also fails to preserve strand information[2].

Consequently, we considered a method for integrating Y-shaped adaptors directly into Tn5. Initially, we attempted to integrate two types of adaptors: an open-shaped (Y-shaped) adaptor and hairpin-shaped (Hairpin) adaptor. In the Y-shaped method, different linker sequences are added to both the upper and lower strands to form a complex of Y-shaped linker DNA and Tn5. In principle, a DNA fragment with a Y-shaped linker adaptor is formed, but in our test, no library of the desired size was formed, and only dimers were generated. In the Hairpin method, hairpin-shaped linker oligo DNA, similar to Y-shaped linker oligo DNA, is introduced into Tn5 and tagged. dU is inserted into the hairpin structure, and the Y-shaped linker form is formed by removing the dU with the USER enzyme. However, as with the Y-shaped form, a library of the target size could not be obtained.

Next, we investigated the Tn5-Replacement method (Replacement), in which the bottom strand is replaced after tagmentation[3-5]. In the Replacement method, tagmentation uses Tn5-DNA complexes with only one type of linker sequence in the upper strand. After tagmentation, the lower strand is thermally denatured and replaced with a Replacement oligo with a different linker sequence to generate a Y-shaped linker adaptor. In this method, in principle, all DNA fragments with linker sequences inserted at both ends are converted into valid libraries. With this method, we succeeded in constructing a library of the target size (* in Supplementary Fig. 1a). However, the previously reported replacement methods were quite complicated because DNA purification was necessary at each step. We also confirmed that it is possible to use dsDNA synthesized by RT-RamDA as a template for library preparation, even when the common ligation method is used (Supplementary Fig. 1b). However, after the ligation step, DNA purification is necessary to remove free adaptors. This makes processing large numbers of single-cell samples difficult.

To reduce reagent costs and eliminate the DNA purification step, we combined the following conditions: i) buffer conditions that exclude the purification step after second-strand synthesis, ii) an SDS concentration that allows denaturation of Tn5 without inhibiting PCR, and iii) microreaction conditions to reduce the volume of reagents used.

We first examined the buffer concentration to eliminate the DNA purification step after second-strand synthesis. Our previous experience showed that direct tagmentation of products after second-strand synthesis substantially reduced library yield. Suspecting that this reduction was attributable to the salt carried over from the preceding reaction, we examined the effects of the individual components of NEBuffer 2, the buffer used for second-strand synthesis (Supplementary Fig. 1c). NaCl carryover from NEBuffer 2 markedly reduced the tagmentation efficiency. Because components carried over from the RT-RamDA II reaction could also affect tagmentation during actual library preparation, we further tested RT-RamDA II products. The results indicated that by reducing the concentration of NEBuffer 2 during second-strand synthesis to 0.25×, we could prepare the library by tagmentation without the need for a purification step (Supplementary Fig. 1d). In the final 384-well workflow, second-strand synthesis used 0.5× NEBuffer 2, followed by dilution before tagmentation. Next, since PCR enzymes are costly, it was necessary to reduce the amounts of PCR enzymes used to decrease costs. However, reducing the reaction volume relatively increased the concentration of SDS carryover, inhibiting the enzymatic reaction. An insufficient SDS concentration also resulted in inadequate denaturation of Tn5, which hindered library synthesis. Therefore, we investigated the optimal SDS concentration. We found that the optimal SDS concentration unexpectedly varied depending on the tube and plate used, even under the same reaction conditions (Supplementary Fig. 1e). Previous studies have also reported that labware can affect molecular biological reactions, including PCR [6]. This implies that the optimal SDS concentration for each piece of labware used must be determined in advance. To provide a more robust alternative for library preparation, we tested NP-40, which has been reported to neutralize SDS [7]. Addition of NP-40 during the gap-filling and ligation step enabled successful library preparation even with 0.2% SDS (Supplementary Fig. 1f). Thus, NP-40 supplementation may provide a more robust alternative for library preparation. Finally, to dilute the second-strand cDNA and reduce reagent costs, we minimized the volume of the reaction to 1/10 (0.5 µl after the second-strand synthesis and 5 µl after the PCR enrichment) using the Microfluidic Liquid Dispenser, Mantis (Formulatrix), in a 384-well plate. This represents the minimum reaction volume achievable with a plate-based method. In this way, we ultimately achieved a complete purification-free protocol from cell lysate to PCR enrichment using Tn5-Replacement.

We verified whether commercially available Tn5 transposase and tagmentation DNA buffer (Diagenode) could be used in the Tn5 replacement reaction we optimized. Compared with Diagenode’s buffer, the TMgAc-DMF buffer yielded better results under both Tn5 conditions (Supplementary Fig. 1g). We found that SDS requires a higher concentration for Diagenode’s Tn5 than for our in-house Tn5 transposase. We discovered that the Tn5-Replacement method could be used for library preparation even with commercially available Tn5, although further optimization is needed. We further confirmed that the tagmentation method using Tn5-Replacement is effective even in single-cell samples (Supplementary Fig. 1h).

To ascertain whether dUTP and Tn5-Replacement indeed provide strand information, we conducted an experiment where the concentration of dUTP was varied during the synthesis of the second strand. Consequently, we observed that the strand ratio increased in a manner dependent on the concentration of dUTP

(Supplementary Fig. 2a), and we finally used 500 µM dUTP as the definitive condition.

We subsequently modified the RT-RamDA reaction to minimize the contamination of reads derived from rRNA. Using 10 pg of total RNA from mouse ES cells, we unexpectedly discovered that the combination of RT-RamDA and Tn5-Replacement method contaminated more rRNA than did RamDA-seq via Nextera XT (Supplementary Fig. 2b, E). As a result, we employed XRN-1, a 5´ to 3´ exoribonuclease for 5´ monophosphate RNA[8], and found that it degraded rRNA in a sequence-independent manner, thereby reducing the rRNA fraction (Supplementary Fig. 2b, I–P). Moreover, we examined the reaction composition of RT-RamDA and successfully reduced the rRNA ratio to less than 10% by adding ammonium sulfate (AS) and Roche RealTime ready Cell Lysis Buffer (RCL) (Supplementary Fig. 2b, P). Notably, when using human total RNAs and single cells, the rRNA ratio was reduced to below 5% (refer to Supplementary Figs. 3, 6 and 12). It is hypothesized that ammonium sulfate may prevent NSR primer mishybridization[9] and that the heparin in the RCL buffer may contribute to this reduction. Although heparin has been reported to inhibit PCR and reverse transcription[10], rRNAs are inherently more difficult to reverse-transcribe than non-rRNAs because of their complex secondary structures and post-transcriptional modifications[11]. Thus, one possible explanation is that mild inhibition of cDNA synthesis by RCL preferentially suppresses the reverse transcription of rRNAs. We named the improved version of RT-RamDA, which includes the addition of RCL, AS, and XRN-1, RT-RamDA II. Compared with the original RamDA-seq condition, the N6 random hexamer condition with RT-RamDA II also facilitated a reduction in the rRNA rate, suggesting its potential applicability to organisms for which NSR primers were not designed (Supplementary Fig. 2b, L). A reduction in the rRNA rate may increase the number of genes and transcripts detected, the correlation coefficients between the ERCC, and accuracy measures (Supplementary Fig. 2c–e).

To assess the performance of the RT-RamDA II buffer condition, we introduced SIRV-Set 4, which contains equal moles (434 copies per well) of 69 isoforms and 15 long SIRV RNAs (4,027–12,059 nt), into 10 pg of total RNA to examine detection accuracy. The results indicated that the RT-RamDA II buffer enhanced the detection accuracy of SIRV isoforms, particularly for isoforms with a low GC% below 2,500 nt (Supplementary Fig. 2f and g). However, only the shortest SIRV sequence (191 nt) with a low GC% (29.8%), SIRV311, was not effectively detected. Its low GC content may reduce primer-annealing efficiency, whereas its short length may limit the probability of two transposome insertion events required to generate an amplifiable library fragment. Given the reported minimum spacing of approximately 38 bp between transposition events[12], both properties may contribute to the inefficient detection of SIRV311. We then tested the effect of RT-RamDA II amplification via the use of 1–100 pg of total RNA by comparison with a standard reverse transcription reaction (RT-RamDA II (–)). We discovered that RT-RamDA II significantly improved the mapping rate, number of detected transcripts, and library yield, especially in the low-input range (Supplementary Fig. 3a). Notably, RT-RamDA II also significantly increased the stranded percentage, regardless of the input amount. We named this method, which combines RT-RamDA II and Tn5-Replacement, Shin-RamDA-seq. Shin-RamDA-seq showed favourable performance across the QC metrics assessed in the tested purified total RNA samples compared with the SMART-Seq Stranded Kit (Supplementary Fig. 3b). To evaluate its performance in single cells, we tested Shin-RamDA-seq using single cells from four additional human cancer cell lines (HCT116, MCF7, A549, and LC-2/ad), in addition to K562, the primary focus of this study. Across all cell lines, Shin-RamDA-seq consistently achieved approximately 90% or higher mapping rates, below 5% rRNA read fractions, and above 95% strandedness based on the median values, demonstrating its robust performance across diverse cell lines (Supplementary Fig. 3c).

#### ***Supplementary note 2***

##### *Benchmarking using HEK293T cells*

To assess the sequencing precision of Shin-RamDA-seq, we compared it with bulk total RNA-seq and full-length single-cell RNA-seq with stranded information (Smart-seq total v1[13], VASA-plate[14]). These comparisons were conducted via HEK293T single-cell data, aligning the median number of reads per cell for each method to the median value for VASA-plate (690,810 reads) (Supplementary Fig. 4a). The read lengths adhered to the specifications of each method (bulk total RNA-seq PE150, Shin-RamDA-seq PE38, VASA-plate SE75, Smart-seq total v1 SE75). Initially, we compared the number of detected genes and transcripts: Shin-RamDA-seq was not only as sensitive as bulk total RNA-seq but also presented the highest transcripts per million (TPM) correlation coefficient with bulk total RNA-seq (Supplementary Fig. 4b and c). Shin-RamDA-seq demonstrated a high stranding rate and consistent results, even for HEK293T single-cell samples (Supplementary Fig. 4d). Moreover, we compared the number of genes detected in the shallow read range, and Shin-RamDA-seq proved to be as sensitive as bulk total RNA-seq across all read ranges (Supplementary Fig. 4e).

We subsequently classified the noncoding RNAs in the mapped reads. Both Shin-RamDA and VASA-plate exhibited a high percentage of lncRNAs (Supplementary Fig. 4f). Conversely, Shin-RamDA-seq yielded few snoRNAs and miscRNAs. Given that these biotypes include short RNAs such as *RN7SK*, the sensitivity of Shin-RamDA-seq is considered diminished for short RNAs. A comparison of absolute-length read-coverage (absolute coverage) performance, which is crucial for total RNA-seq capability, revealed that Shin-RamDA has the same full-length performance as bulk total RNA-seq (Supplementary Fig. 4g). The reproducibility of coverage, which is essential for accurately capturing gene structure, was also examined. The variability of depth of coverage (VDoC) analysis, which reflects the coefficient of variation of coverage, indicated that Shin-RamDA-seq had the lowest value and the highest reproducibility of coverage (Supplementary Fig. 4h).

In fact, we compared the read coverage of the *MDN1* locus, which has 102 exons, between Shin-RamDA-seq and VASA-plate via visualization via Millefy. Shin-RamDA-seq distinctly detected the exon pattern of *MDN1*, whereas VASA-plate exhibited reduced sensitivity in detecting this pattern (Supplementary Fig. 5a). Furthermore, when we examined the detection rate of exons per individual exon or cell, VASA-plate had a detection rate of approximately 50%. In contrast, Shin-RamDA had a detection rate of nearly 90%, which was equivalent to that of bulk total RNA-seq (Supplementary Fig. 5b and c). In total RNA-seq, particularly when detecting the genomic breakpoints of gene fusions, the sensitivity of intron read detection is crucial. In the read distribution analysis, introns were robustly detected via Shin-RamDA-seq and VASA-plate. At the *CADM1* locus, which undergoes recursive splicing within the first intron, the 5′ splice site manifests as a sawtooth pattern of read coverage[15]. Notably, this sawtooth pattern was detected by Shin-RamDA-seq but not clearly detected by VASA-plate (Supplementary Fig. 5d and e). Among the methods and datasets evaluated, Shin-RamDA-seq showed favourable performance across the assessed metrics in HEK293T single cells (Supplementary Figs. 6 and 7). Notably, for VASA-plate, the lower genome mapping rate might account for the reduced sensitivity (Supplementary Fig. 6a). Furthermore, VASA-plate and Smart-total v1 exhibited greater cell-to-cell variation and a bias toward the 5′ end in terms of relative coverage (Supplementary Fig. 7).

We assessed potential sequence-composition biases across sequencing methods using FastQC. Shin-RamDA-seq showed a unimodal per-sequence GC-content distribution centred at approximately 50%, with limited cell-to-cell variation (Supplementary Figs. 8a and 13a). Sequence-content bias was observed within approximately the first 15 bases of Shin-RamDA-seq reads, consistent with the known insertion-site preference of Tn5 transposase [12]. Similar read-start patterns were observed for other tagmentation-based methods, suggesting that this bias was not specific to the Tn5-Replacement procedure (Supplementary Figs. 8b and 13b). Thus, Shin-RamDA-seq showed the expected Tn5-associated sequence bias near read starts, but no marked additional sequence-composition bias attributable specifically to Tn5-Replacement.

Taken together with the preceding analyses, the results from the evaluated HEK293T datasets support the ability of Shin-RamDA-seq to detect long transcripts and intronic sequences while preserving strand information.

### Supplementary Fig. 1

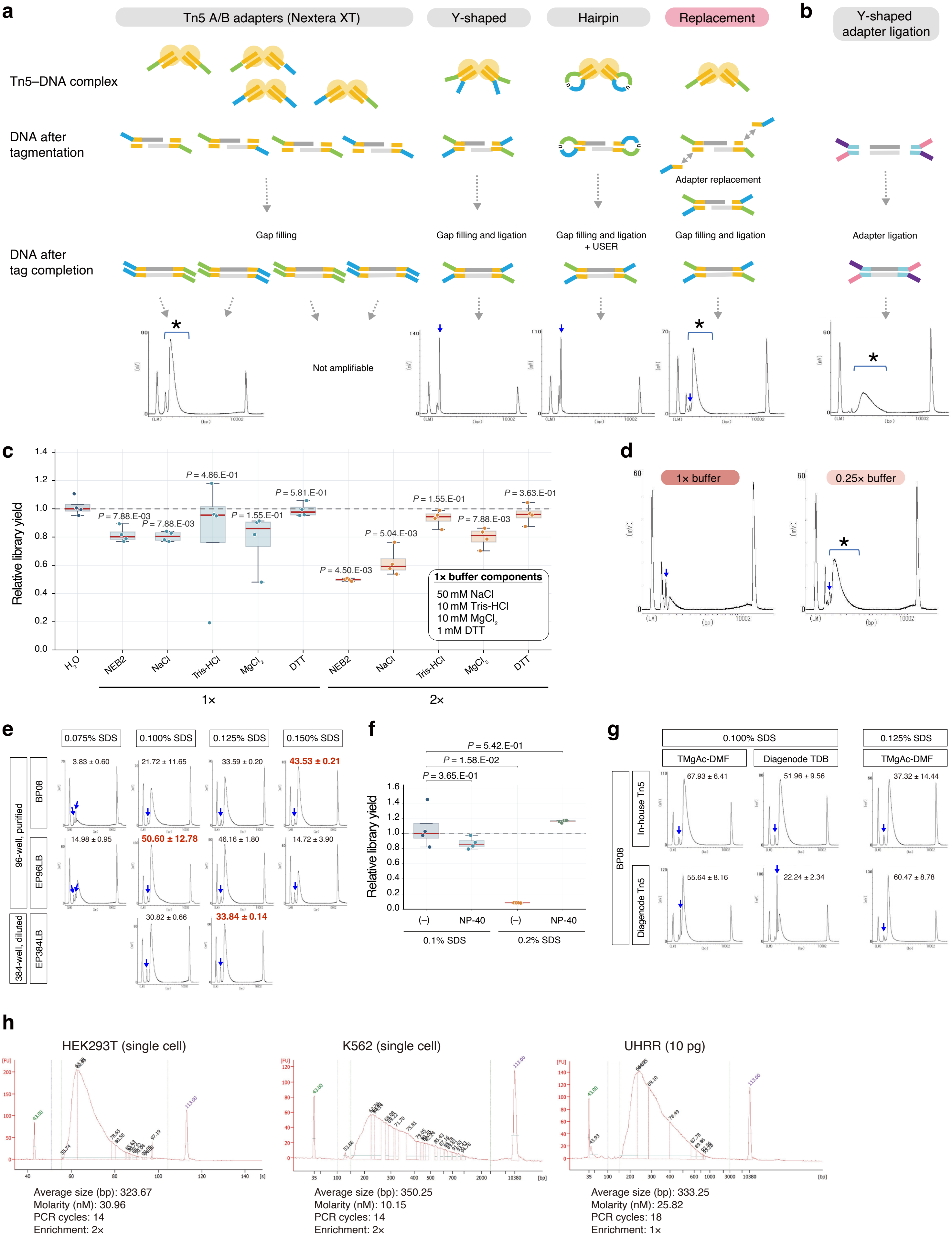

**Supplementary Fig. 1. Development of stranded and purification-free RNA-seq library preparation workflows.**

**a** Evaluation of transposase-based strategies for stranded RNA-seq library preparation using double-stranded cDNA generated by RT-RamDA as the template. Electropherograms obtained using a MultiNA system are shown below the corresponding adapter-tagging schemes. **b** Evaluation of Y-shaped adapter ligation using a ligase-based method with 10 pg of Universal Human Reference RNA (UHRR). **c** Effects of individual components of the second-strand synthesis buffer on Tn5 tagmentation. Mouse genomic DNA (50 pg in 1 µl) was prepared in solutions containing the indicated concentrations of each component and used as the input for tagmentation in one-fifth of the standard Nextera XT reaction volume. Water was used as the control. NEB2 denotes NEBuffer 2; its 1× composition is shown in the box. **d** Optimization of the second-strand synthesis buffer concentration for purification-free library preparation. Unpurified RT-RamDA double-stranded cDNA (1.25 µl) was used directly for Tn5 tagmentation. **a, b, d** Asterisks indicate libraries with the desired fragment-size distribution, and blue arrows indicate adapter dimers. **e** Optimization of the SDS concentration for different reaction vessels. The upper two rows show libraries prepared using the 96-well Tn5-Replacement format, with purification after second-strand synthesis and 16 PCR cycles ($n = 2$ technical reaction replicates). The lower row shows libraries prepared using the 384-well Tn5-Replacement format, with dilution, but without purification, after second-strand synthesis and 17 PCR cycles ($n = 2$ technical reaction replicates). **f** Neutralization of SDS-mediated inhibition of library preparation by NP-40. Libraries were prepared from RT-RamDA double-stranded cDNA corresponding to 10 pg of Universal

Human Reference RNA (UHRR) using the 96-well Tn5-Replacement workflow. Where indicated, NP-40 was added to a final concentration of 0.133% during gap filling and ligation. The condition containing 0.1% SDS without NP-40 was used as the control. **c, f** Library yield (nM) values were normalized to the median yield of the corresponding control group, which was set to 1. Individual points represent technical reaction replicates, and boxes indicate the median and interquartile range. Statistical comparisons were performed using two-sided Welch’s *t*-tests on the original, unnormalized library yield (nM) values. Each additive condition was compared with the control. *P* values were adjusted using the Benjamini–Hochberg (BH) method separately within each panel. **g** Evaluation of commercially available Tn5 transposase and tagmentation buffer using the 96-well Tn5-Replacement format. Libraries were prepared using Diagenode Tn5 transposase with either in-house Tn5 tagmentation buffer or Diagenode tagmentation DNA buffer (TDB), with 17 PCR cycles ($n = 4$ technical reaction replicates). **a, d, e, g** Libraries were prepared from 10 pg of mouse embryonic stem cell total RNA. **e, g** Electropherograms and library yields are shown. Values above the electropherograms indicate the mean library yield ± s.d. in nM; values in bold red type indicate the selected conditions. BP08 denotes the RP, UC, SFGC, Extra Robust, Fits Shell Frame Grids plate (0.2 ml; BIOplastics, K69901); EP96LB denotes the twin.tec PCR Plate 96 LoBind (Eppendorf, 0030129512); and EP384LB denotes the twin.tec PCR Plate 384 LoBind (Eppendorf, 0030129547). The indicated SDS concentrations are those in the replacement oligonucleotide mixture added during Tn5 denaturation. Blue arrows indicate adapter dimers. **h** Fragment-size distributions of Shin-RamDA-seq libraries prepared using the 384-well format.

Representative electropherograms are shown for libraries prepared from single HEK293T cells, single K562 cells and 10 pg of UHRR. For the 384-well workflow, equal volumes of PCR products from 384 wells were pooled before DNA purification. Concentration indicates the fold enrichment during DNA purification.

### Supplementary Fig. 2

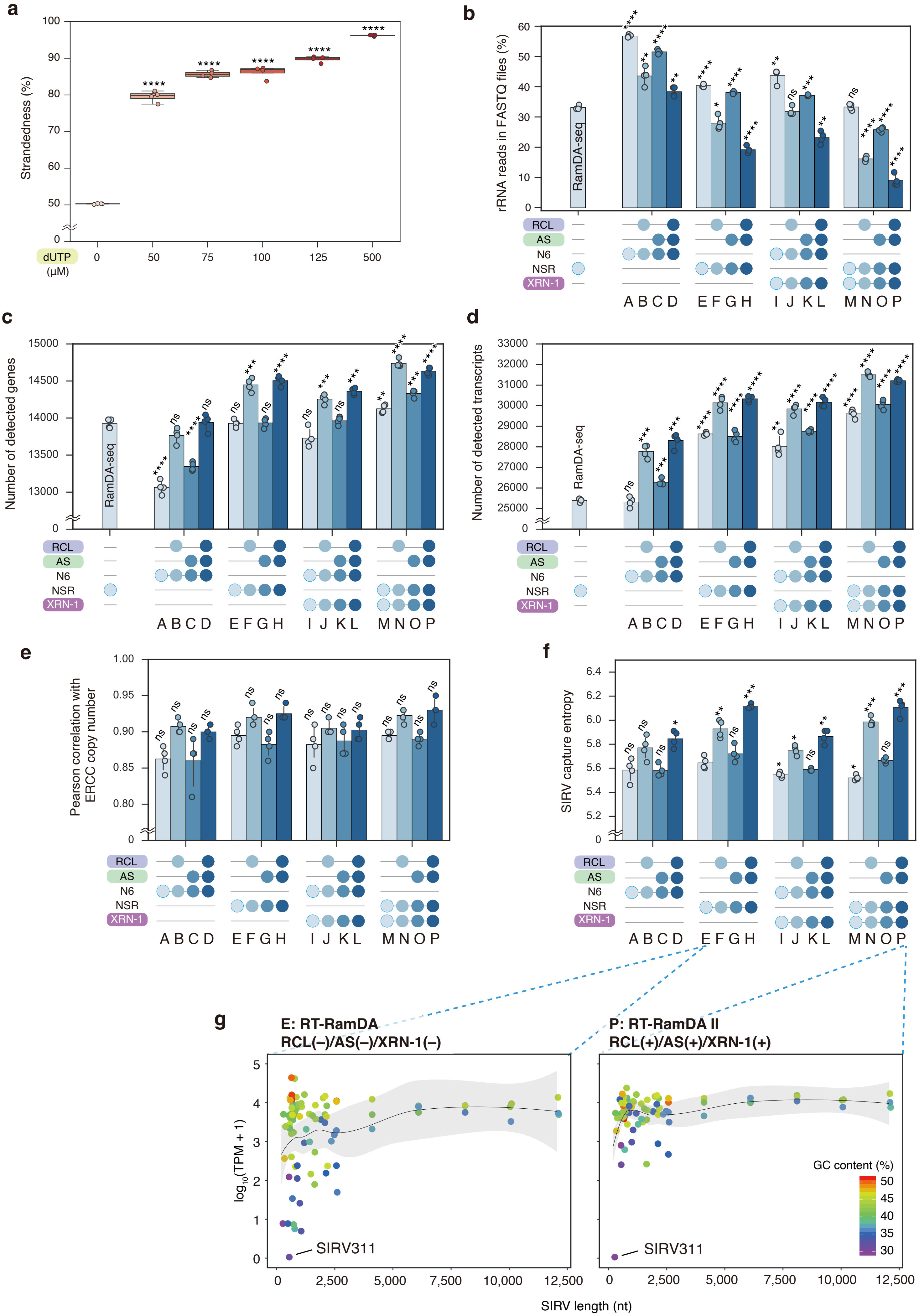

**Supplementary Fig. 2. Evaluation of RT-RamDA II buffer composition.**

**a** Effects of dUTP concentration during second-strand synthesis on library strandedness. The amount of the dNTP mixture containing dUTP (dATP:dCTP:dGTP:dUTP = 1:1:1:2) was adjusted to achieve the indicated dUTP concentrations. For the 0 µM condition, a dNTP mixture containing dTTP (dATP:dCTP:dGTP:dTTP = 1:1:1:1; 250 µM each) was used instead. Libraries were prepared from 10 pg of mouse embryonic stem cell total RNA in a 96-well plate ($n$ = 4 technical reaction replicates). **b–f** Sequencing-based evaluation of additive combinations for RT-RamDA II. Libraries were prepared from 10 pg of mouse embryonic stem cell total RNA using the 384-well format, sequenced with 38-bp paired-end reads and downsampled to 1 million reads per sample ($n$ = 4 technical reaction replicates). Bars show the mean, circles indicate individual technical reaction replicates and error bars indicate 95% confidence intervals. RCL, Roche RealTime ready Cell Lysis Buffer; AS, ammonium sulfate; N6, N6 random hexamers used instead of the 1st and 2nd NSR primers; NSR, 1st and 2nd NSR primers; XRN-1, rRNA digestion with XRN-1. **b** Percentage of rRNA reads in FASTQ files. The original RamDA-seq libraries (left) were prepared using Nextera XT as previously described[1]. **c** Number of detected genes based on RSEM transcript-per-million (TPM) values (TPM > 0). **d** Number of detected transcripts based on RSEM TPM values (TPM > 0). **e** Pearson correlation coefficients between the TPM values of detected ERCC transcripts and the corresponding input ERCC copy numbers after $\log_{10}$ transformation. **f** SIRV capture entropy. Higher values indicate more uniform detection across SIRV isoforms. The theoretical maximum entropy is 6.392317, corresponding to equal detection probabilities for the 84 isoforms in SIRV-Set 4. **a–f**

Statistical comparisons were performed using two-sided Welch’s *t*-tests. Each condition was compared with the 0µM condition in a, the RamDA-seq condition in **b–d** or condition E in (**e**) and (**f**). *P* values were adjusted using the BH method separately within each panel. *P* values are indicated as follows: ns, $P \geq 0.05$; *$P < 0.05$; **$P < 0.01$; ***$P < 0.001$; and ****$P < 0.0001$. In (**a**), the centre line and lower and upper bounds of each box indicate the median and first and third quartiles, respectively. Whiskers extend to the smallest and largest values within 1.5 × the interquartile range from the first and third quartiles, respectively. **g** Detection of SIRV-Set 4 transcripts under the RT-RamDA condition (condition E, left) and the RT-RamDA II condition (condition P, right). Conditions E and P correspond to the reaction compositions indicated in (**f**). Each SIRV transcript, comprising 69 isoforms and 15 long SIRVs, was added at 434 copies to 10 pg of mouse embryonic stem cell total RNA before library preparation ($n = 4$ technical reaction replicates). Points are coloured by GC content. The black line shows a locally estimated scatterplot smoothing (LOESS) curve, and the grey shaded area indicates the confidence interval.

### Supplementary Fig. 3

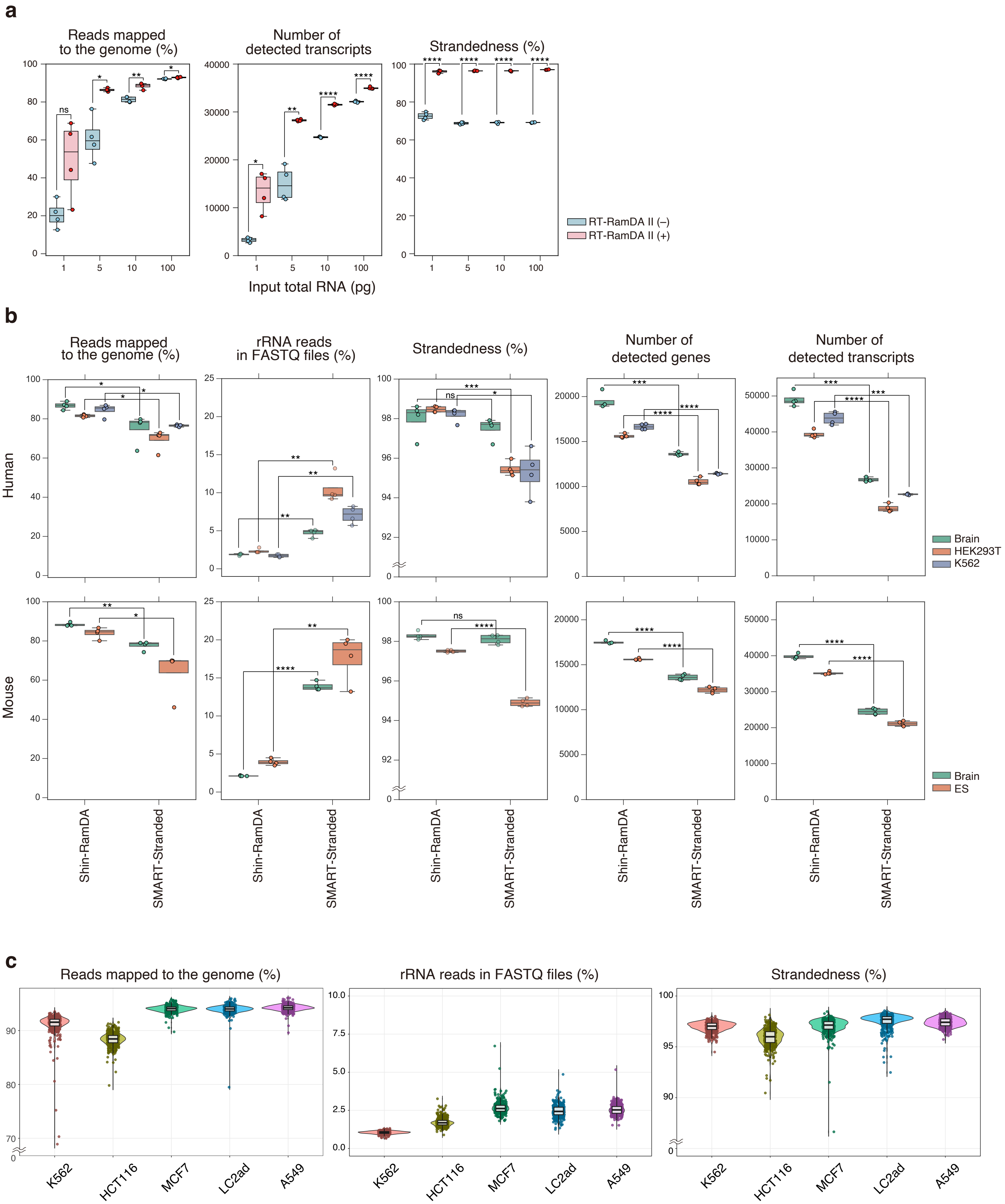

#### Supplementary Fig. 3. Performance of Shin-RamDA-seq across RNA input amounts, RNA sources and human cancer cell lines.

**a** Comparison of RT-RamDA II with standard reverse transcription across inputs of 1–100 pg of mouse embryonic stem cell total RNA. RT-RamDA II (+) includes DNase I and T4 gene 32 protein, whereas RT-RamDA II (–) omits these components ($n = 4$ technical reaction replicates per condition). Sequence data were downsampled to 1 million reads per sample. **b** Comparison of Shin-RamDA-seq (96-well format; $n = 4$ technical reaction replicates per RNA source) and the SMART-Seq Stranded Kit ($n = 4$ technical reaction replicates per RNA source) using 10 pg of total RNA from human brain, HEK293T cells, K562 cells, mouse brain or mouse embryonic stem cells. Sequence data were downsampled to 4 million reads per sample. **a, b** Boxes show the median and interquartile range. Whiskers extend to the smallest and largest values within 1.5 × the interquartile range from the first and third quartiles, respectively. Statistical comparisons were performed using two-sided Welch’s *t*-tests. In (**a**), RT-RamDA II (+) was compared with RT-RamDA II (–) at each RNA input amount. In (**b**), Shin-RamDA-seq was compared with SMART-Seq Stranded within each species–RNA combination. $P$ values were adjusted using the BH method separately across RNA input amounts for each QC metric or, for the species–RNA comparisons, separately within the human and mouse. $P$ values are indicated as follows: ns, $P \geq 0.05$; *$P < 0.05$; **$P < 0.01$; ***$P < 0.001$; and ****$P < 0.0001$. **c** Quality-control metrics for single-cell Shin-RamDA-seq libraries from five human cancer cell lines: K562 ($n = 371$ cells), HCT116 ($n = 366$ cells), MCF7 ($n = 354$ cells), LC-2/ad ($n = 295$ cells) and A549 ($n = 369$ cells). Violin plots show the distributions of the percentage of reads mapped to the genome (left), the percentage of rRNA reads in FASTQ files (middle) and library strandedness (right). Embedded box plots show the median and interquartile range; whiskers extend to the smallest and largest values within 1.5 × the interquartile range from the first and third quartiles, respectively. Points represent individual cells.

### Supplementary Fig. 4

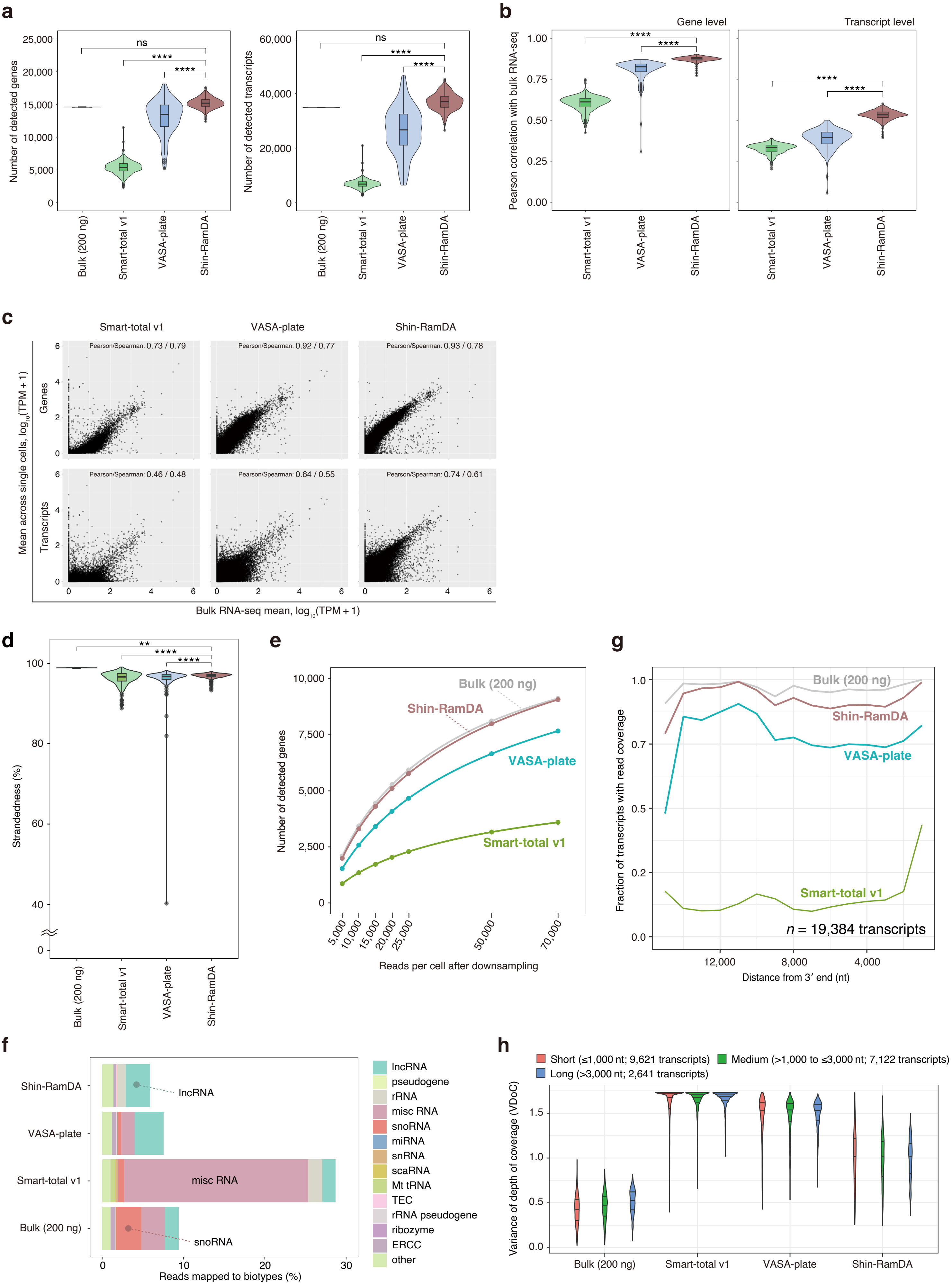

**Supplementary Fig. 4. Benchmarking stranded total RNA sequencing methods using single HEK293T cells.**

**a** Number of genes detected (left) and transcripts (right) per cell (TPM > 0). The bulk data used as a control: bulk total RNA-seq (Bulk (200 ng); $n = 3$). The single-cell data: Smart-seq total v1[13] (Smart-total v1; $n = 260$), VASA-plate[14] ($n = 170$), and Shin-RamDA-seq (Shin-RamDA; $n = 376$). Sequence data were downsampled to 690,810 reads per library, corresponding to the median sequencing depth of the VASA-plate libraries. **b** Pearson correlation coefficients between gene-level (left) or transcript-level (right) expression profiles from individual cells and the corresponding mean expression profile from bulk total RNA-seq. **c** Correlations between the mean expression profiles across single cells and the mean bulk total RNA-seq expression profile. Gene-level and transcript-level comparisons are shown in the upper and lower rows, respectively. **d** Library strandedness for bulk total RNA-seq and the three single-cell total RNA-seq methods. **e** Numbers of detected genes after stepwise downsampling to 5,000, 10,000, 15,000, 20,000, 25,000, 50,000 and 70,000 reads per cell. **a, e** For downsampling, raw sequencing reads were used for bulk total RNA-seq, Shin-RamDA-seq and VASA-plate, whereas reads after A-tail trimming were used for Smart-seq total v1. **f** Percentage of reads mapped to the indicated GENCODE biotypes, excluding protein-coding transcripts. **g** Read coverage at different absolute distances from the 3′ end of transcripts. The $x$ axis indicates the absolute distance from the transcript 3′ end, and the $y$ axis indicates the fraction of transcripts with read coverage. The analysis included transcripts with coverage of at least 0.8 in the bulk total RNA-seq dataset and lengths of at least 200nt ($n = 19,384$ transcripts). **h** Variance of depth of coverage

(VDoC) analysis. For each transcript, VDoC was calculated from the coefficient of variation in read depth across exonic bases with a mean read depth greater than 0. The analysis used the same transcript set as in (**g**), VDoC was calculated for a random selection of 3 cells (or samples) for each method, and this was repeated 10 times. Lower VDoC values indicate more uniform read coverage. Transcripts were categorized as short ($\leq 1,000$nt; $n = 9,621$ transcripts), medium ($>1,000$ and $\leq 3,000$nt; $n = 7,122$ transcripts) or long ($>3,000$nt; $n = 2,641$ transcripts). **a, b, d** Within each plot, Shin-RamDA-seq was compared with each of the other displayed methods using two-sided Mann–Whitney $U$ tests. $P$ values were adjusted using the BH false-discovery rate procedure separately across these comparisons within each plot. $P$ values are indicated as follows: ns, $P \geq 0.05$; *$P < 0.05$; **$P < 0.01$; ***$P < 0.001$; and ****$P < 0.0001$. **a, b, d, h** Box plots show the median and interquartile range. Whiskers extend to the smallest and largest values within 1.5×the interquartile range from the first and third quartiles, respectively.

### Supplementary Fig. 5

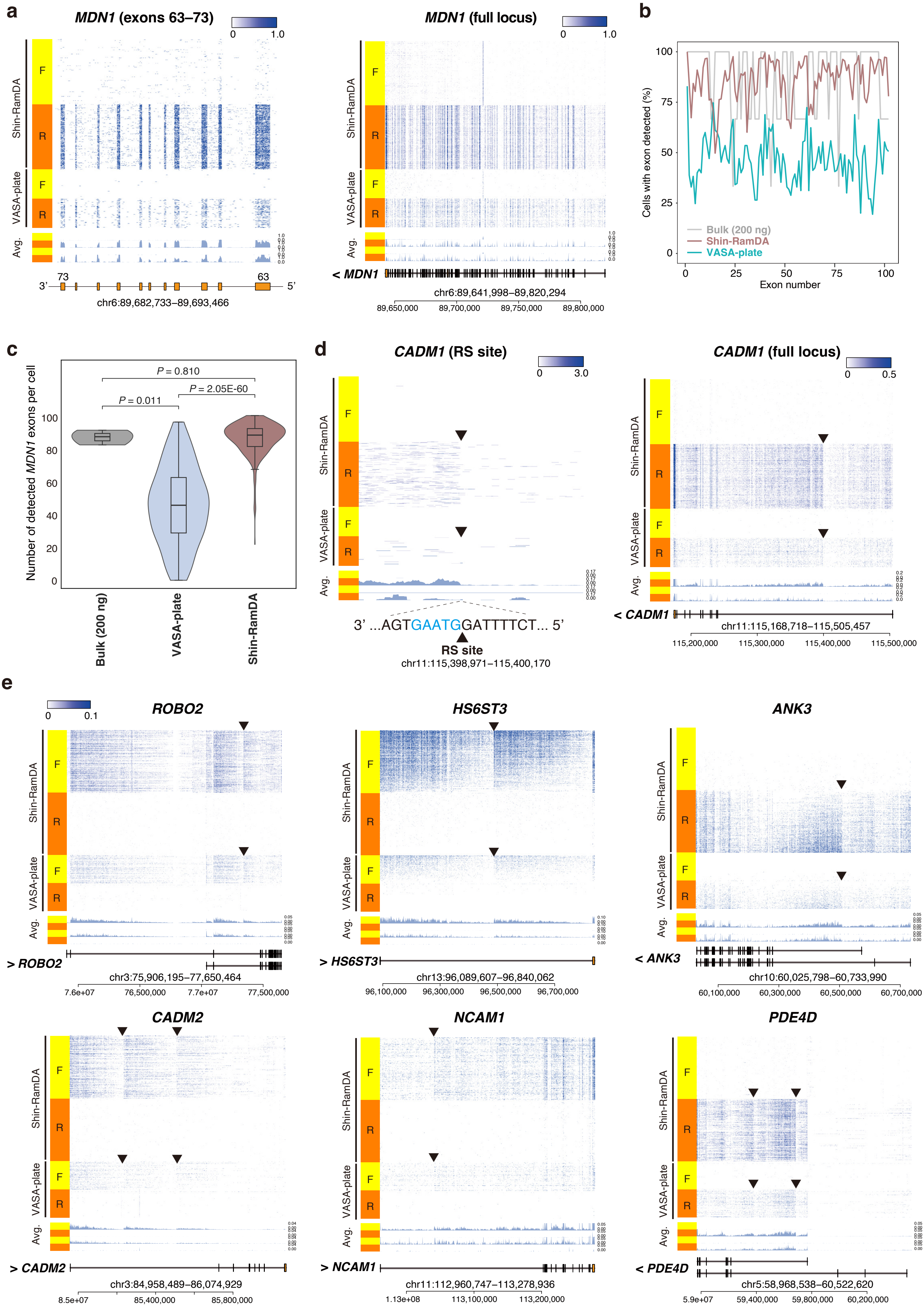

**Supplementary Fig. 5. Millefy analysis of exon and intron read-coverage patterns in single HEK293T cells.**

**a** Read coverage across the long *MDN1* transcript (18,485 nt) as an assessment of full-length transcript detection. Millefy plots show read coverage across *MDN1* exons 63–73 (left) and the full *MDN1* locus (right). The upper heatmaps show read coverage in individual cells, and the coverage tracks below show the average coverage across cells for each method. Shin-RamDA provides a clear exon structure, whereas VASA-plate provides an indistinct structure with cell-to-cell variation. **b** Percentage of cells in which each of the 102 *MDN1* exons was detected. An exon was considered detected in a cell when its coverage was greater than 0. **c** Number of *MDN1* exons detected per cell. All three pairwise comparisons were performed using two-sided Mann–Whitney *U* tests. *P* values were adjusted using the BH false-discovery rate procedure across the three pairwise comparisons. *P* values are shown above the comparison bars. Violin plots show the distributions, and embedded box plots indicate the median and interquartile range. Whiskers extend to the smallest and largest values within 1.5× the interquartile range from the first and third quartiles, respectively. **d** Read coverage around a recursive splicing (RS) site in intron 1 of *CADM1* (left) and across the full *CADM1* locus (right). The RS site is indicated by a black arrowhead, and the associated 5′ splice-site motif is highlighted in blue. Millefy plots show read coverage in individual cells and average coverage across cells for each method. The genomic sequence and coordinates surrounding the RS site are shown below the left plot. Shin-RamDA displays read accumulation (sawtooth pattern) downstream, separated by RS sites. In contrast, VASA-plate has few reads mapped to it. **e** Read-coverage patterns across six genes containing previously reported RS sites: *ROBO2*, *HS6ST3*, *ANK3*, *CADM2*, *NCAM1* and *PDE4D*. Genes were selected from the RS-site list reported by Sibley et al.[15] **a, d, e** Gene models and genomic coordinates are shown below the coverage tracks. F and R indicate reads mapped to the forward and reverse strands, respectively. **d, e** Black arrowheads indicate RS sites.

### Supplementary Fig. 6

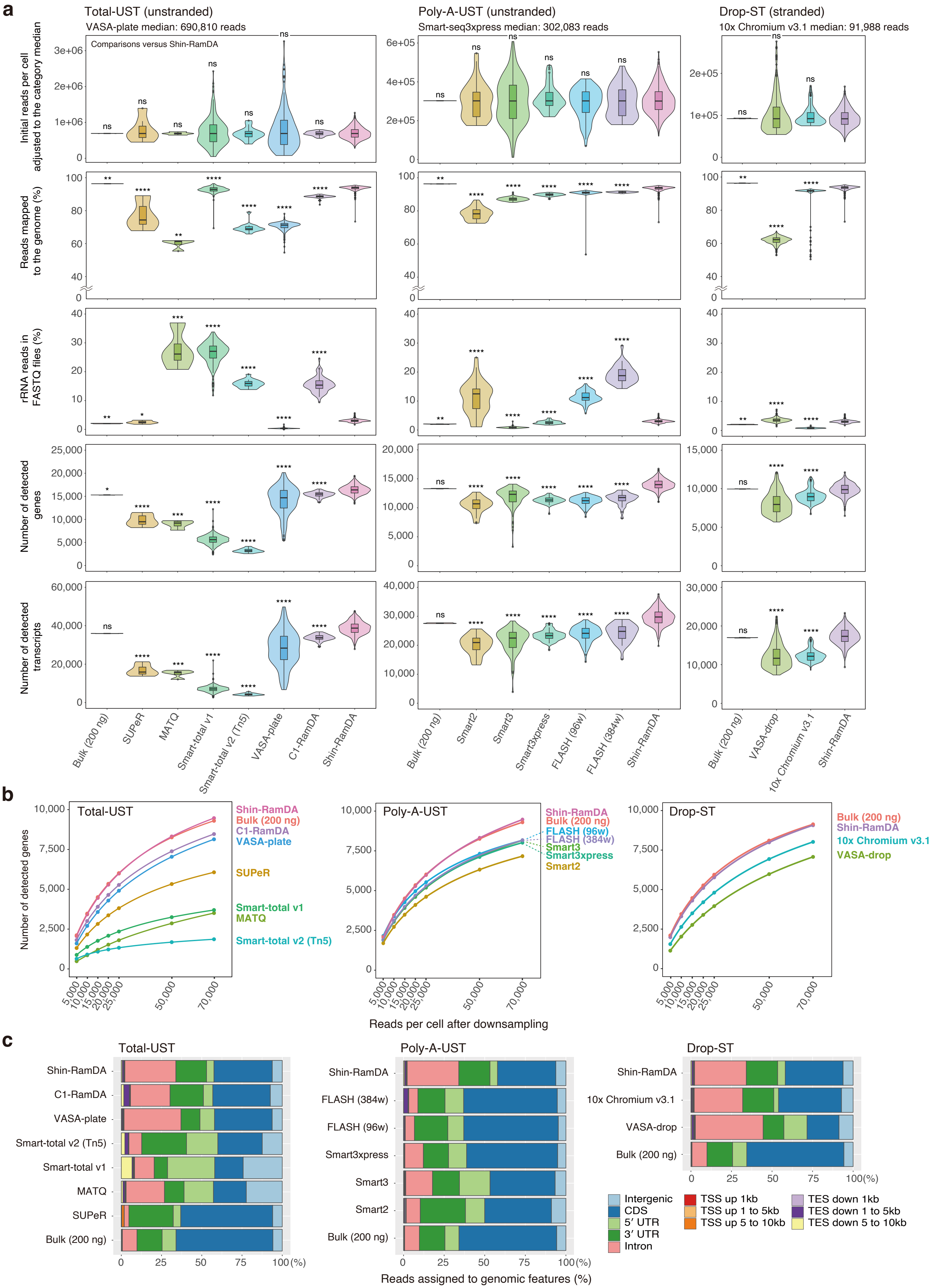

**Supplementary Fig. 6. Benchmarking full-length scRNA-seq methods using single HEK293T cells.**

**a** Comparison of QC metrics across single-cell RNA-sequencing methods. Methods were grouped into three categories. For total RNA-sequencing methods analysed without strand information (Total-UST), the datasets comprised SUPeR-seq[16] (SUPeR; $n = 7$), MATQ-seq[17] (MATQ; $n = 4$), Smart-total v1 ($n = 260$), Smart-seq-total v2 with Tn5-based library preparation[13] (Smart-total v2 (Tn5); $n = 15$), VASA-plate ($n = 170$), C1-RamDA-seq (C1-RamDA; $n = 62$), and Shin-RamDA ($n = 376$). Stranded datasets were analysed without strand information for this comparison. Sequence data were downsampled to 690,810 reads per cell, corresponding to the median sequencing depth of the VASA-plate dataset. For poly-A-based RNA-sequencing methods analysed without strand information (Poly-A-UST), the datasets comprised Smart-seq2[18] (Smart2; $n = 35$), Smart-seq3[19] (Smart3; $n = 117$), Smart-seq3xpress[20] (Smart3xpress; $n = 63$), FLASH-seq in the 96-well format[21] (FLASH (96w); $n = 85$), FLASH-seq in the 384-well format[21] (FLASH (384w); $n = 32$), and Shin-RamDA ($n = 376$). Sequence data were downsampled to 302,083 reads per cell, corresponding to the median sequencing depth of the Smart-seq3xpress dataset. For stranded droplet-based methods (Drop-ST), the datasets comprised VASA-drop[14] ($n = 396$), 10x Chromium v3.1 (3′ end sequencing; $n = 129$), and Shin-RamDA ($n = 376$). Sequence data were downsampled to 91,988 reads per cell, corresponding to the median sequencing depth of the 10x Chromium v3.1 dataset. Bulk total RNA-seq libraries prepared from 200ng of total RNA (Bulk (200 ng); $n = 3$) were included as a reference in each category. The number of detected genes and transcripts per cell was determined using TPM values greater than 0. Violin plots show the distributions, and embedded box plots indicate the median and interquartile range. Whiskers extend to the smallest and largest values within 1.5×the interquartile range from the first and third quartiles, respectively. Within each plot, Shin-RamDA-seq was compared with each of the other displayed methods using two-sided Mann–Whitney $U$ tests. $P$ values were adjusted using the BH false-discovery rate procedure separately across these comparisons within each plot. $P$ values are indicated as follows: ns, $P \geq 0.05$; *$P < 0.05$; **$P < 0.01$; ***$P < 0.001$; and ****$P < 0.0001$. **b** Mean numbers of detected genes after stepwise downsampling of the initial reads. Downsampling was performed at 5,000, 10,000, 15,000, 20,000, 25,000, 50,000 and 70,000 reads per cell. **c** Distributions of reads across genomic features for each method. Bars show the percentages of reads assigned to intergenic regions, coding sequences (CDS), 5′ and 3′ untranslated regions (UTRs), introns, transcription start site (TSS)-proximal regions and transcription end site (TES)-proximal regions.

### Supplementary Fig. 7

**a**

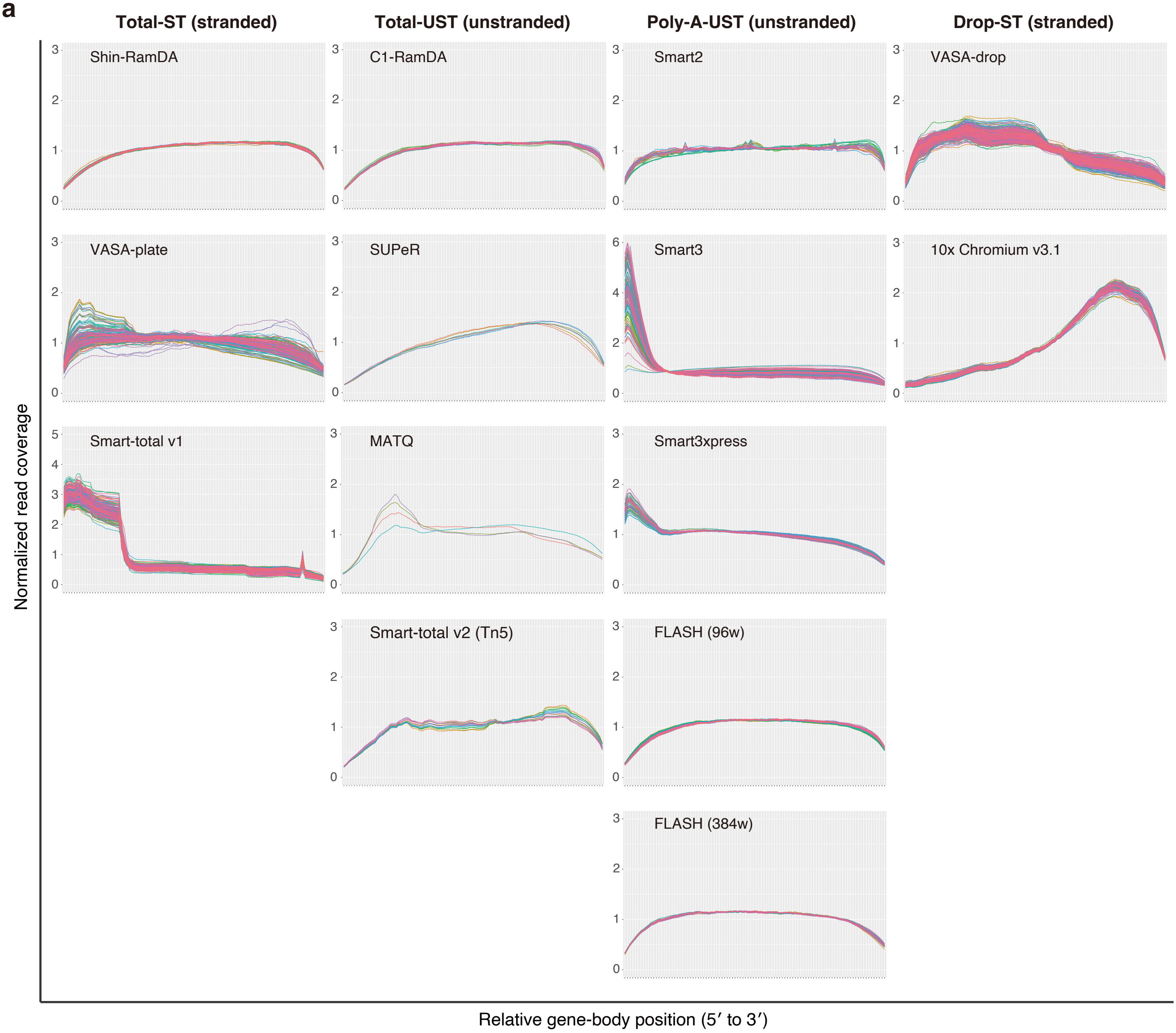


**b**

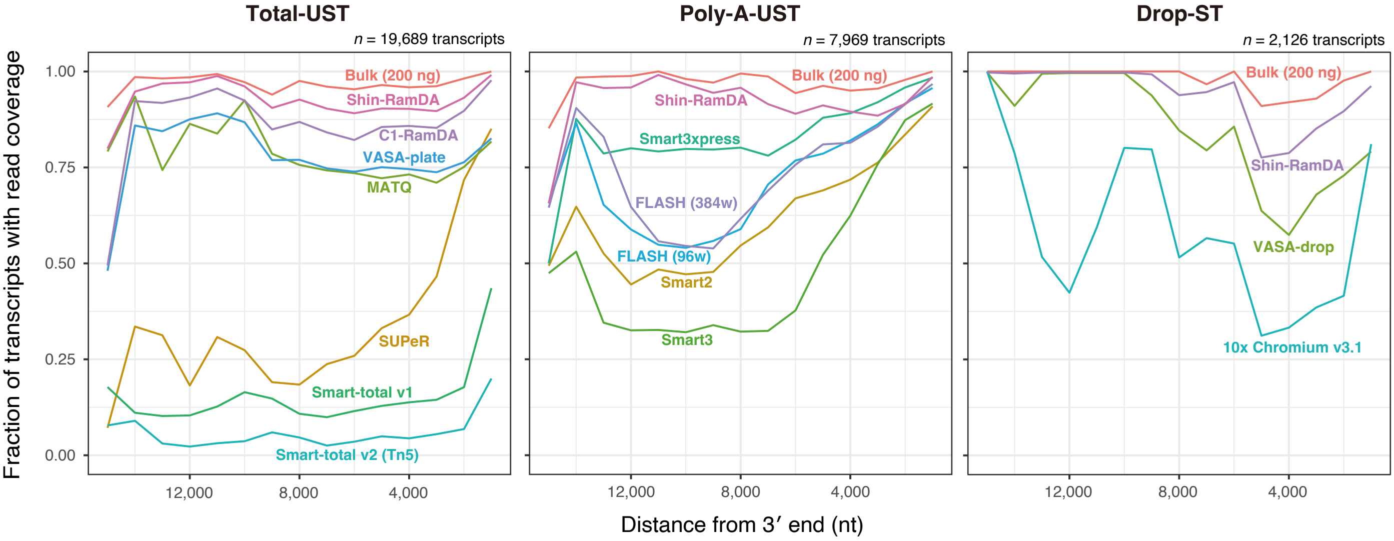

**Supplementary Fig. 7. Comparison of gene-body coverage across full-length single-cell RNA-sequencing methods.**

**a** Relative gene-body coverage in individual HEK293T cells for each method. The $x$ axis represents the relative position along the gene body from the 5′ to the 3′ end, and the $y$ axis represents normalized read coverage. Each line represents an individual cell. The categories and downsampling depths were the same as those used in Supplementary Fig. 6. **b** Read coverage at different absolute distances from the 3′ end of transcripts. The $x$ axis represents the absolute distance from the transcript 3′ end, and the $y$ axis represents the fraction of transcripts with read coverage. The analysis included 19,689 transcripts for Total-UST, 7,969 transcripts for Poly-A-UST and 2,126 transcripts for Drop-ST.

### Supplementary Fig. 8

**a**

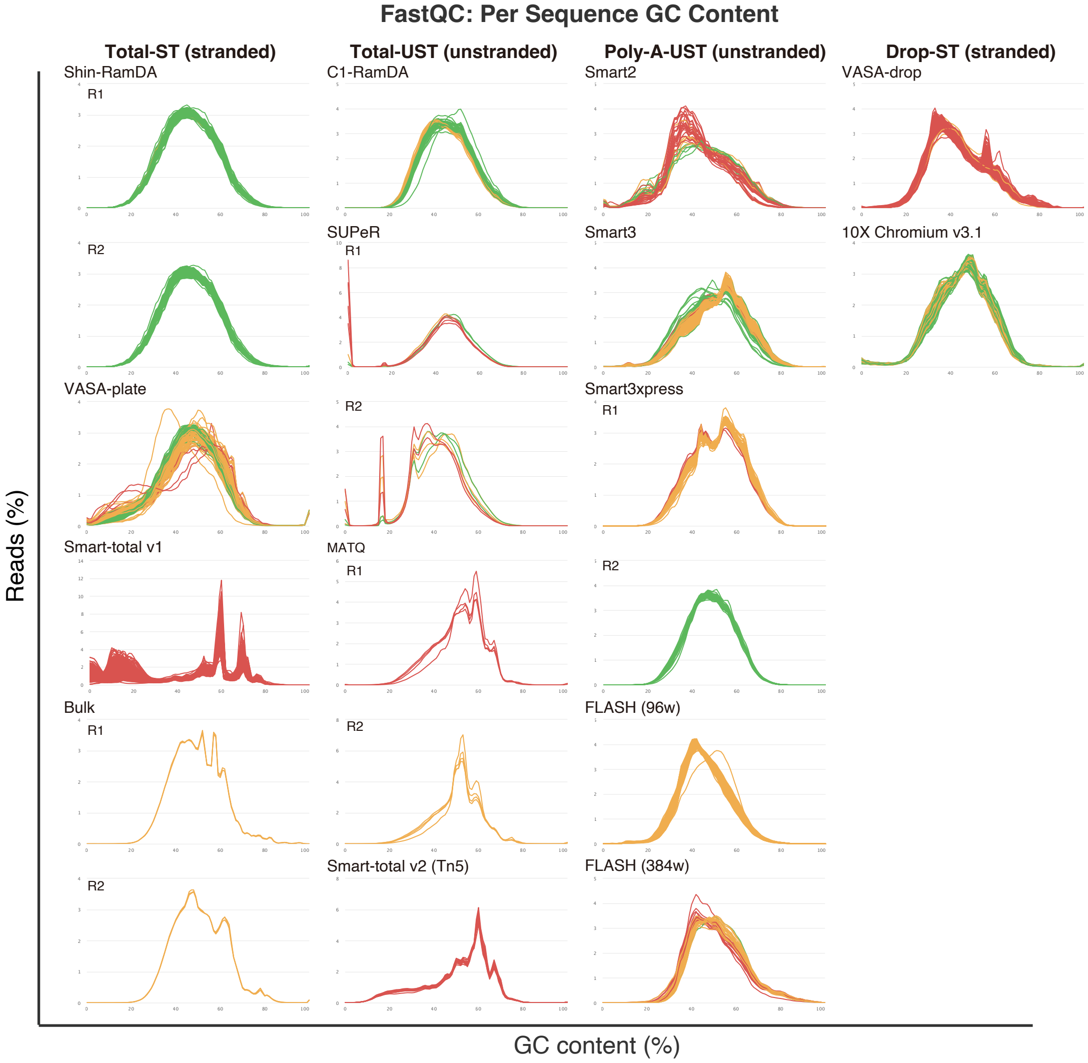


**b**

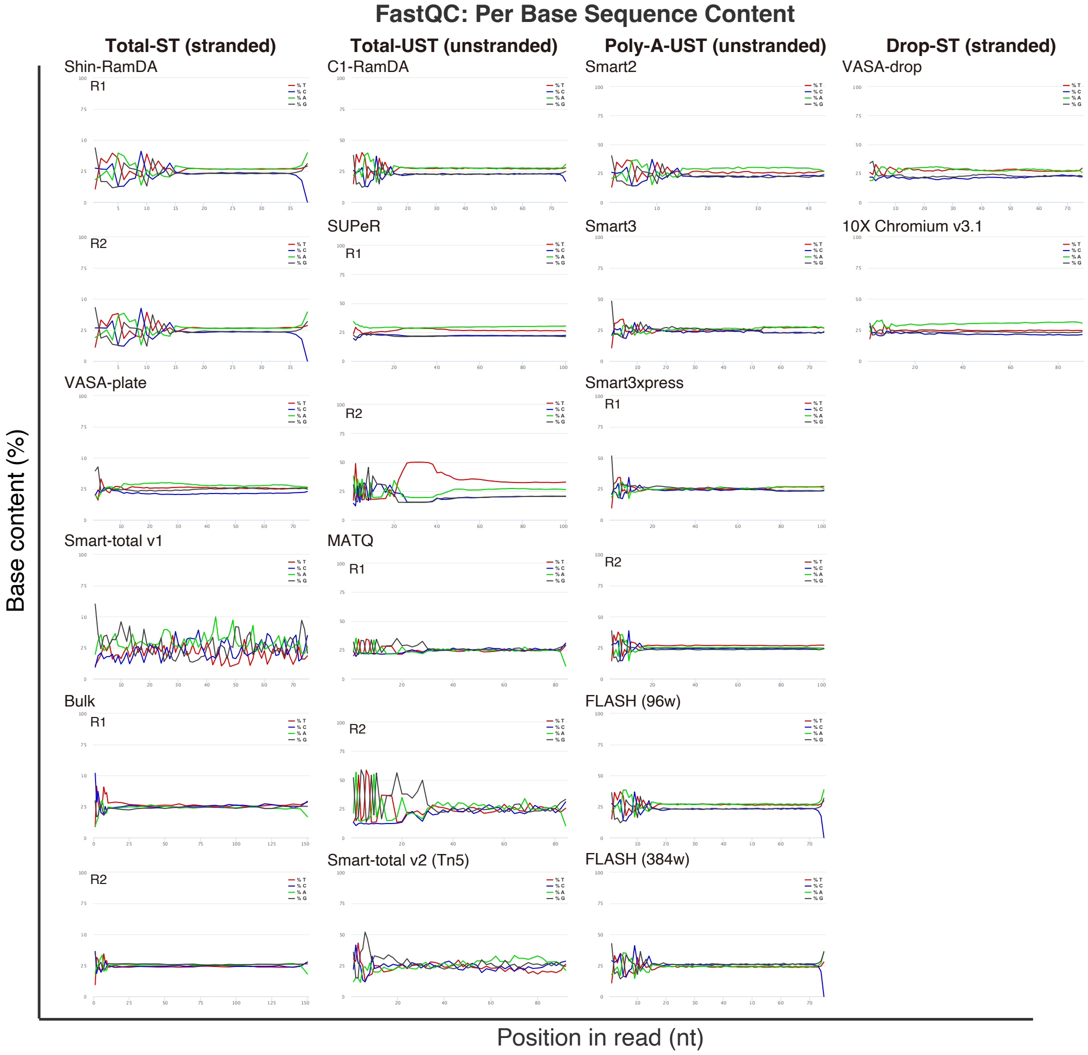

#### Supplementary Fig. 8

**FastQC profiles of sequence composition across single-cell RNA-sequencing methods.**

**a** Per-sequence GC-content distributions for the indicated RNA-sequencing methods, grouped as stranded total RNA sequencing (Total-ST), unstranded total RNA sequencing (Total-UST), unstranded poly-A-based RNA sequencing (Poly-A-UST) and stranded droplet-based RNA sequencing (Drop-ST). Each line represents an individual FASTQ file. Read 1 (R1) and Read 2 (R2) are shown separately where paired-end sequencing data were available. The $x$ axis indicates the GC content of each read, and the $y$ axis indicates the percentage of reads. **b** Per-base sequence content for the same datasets. Lines indicate the percentages of A, C, G and T bases at each position along the reads. R1 and R2 are shown separately where applicable. The $x$ axis indicates the position within the read, and the $y$ axis indicates the percentage of reads containing each base. **a, b** FastQC was performed using FASTQ files after adapter removal and quality trimming with fastq-mcf.

### Supplementary Fig. 9

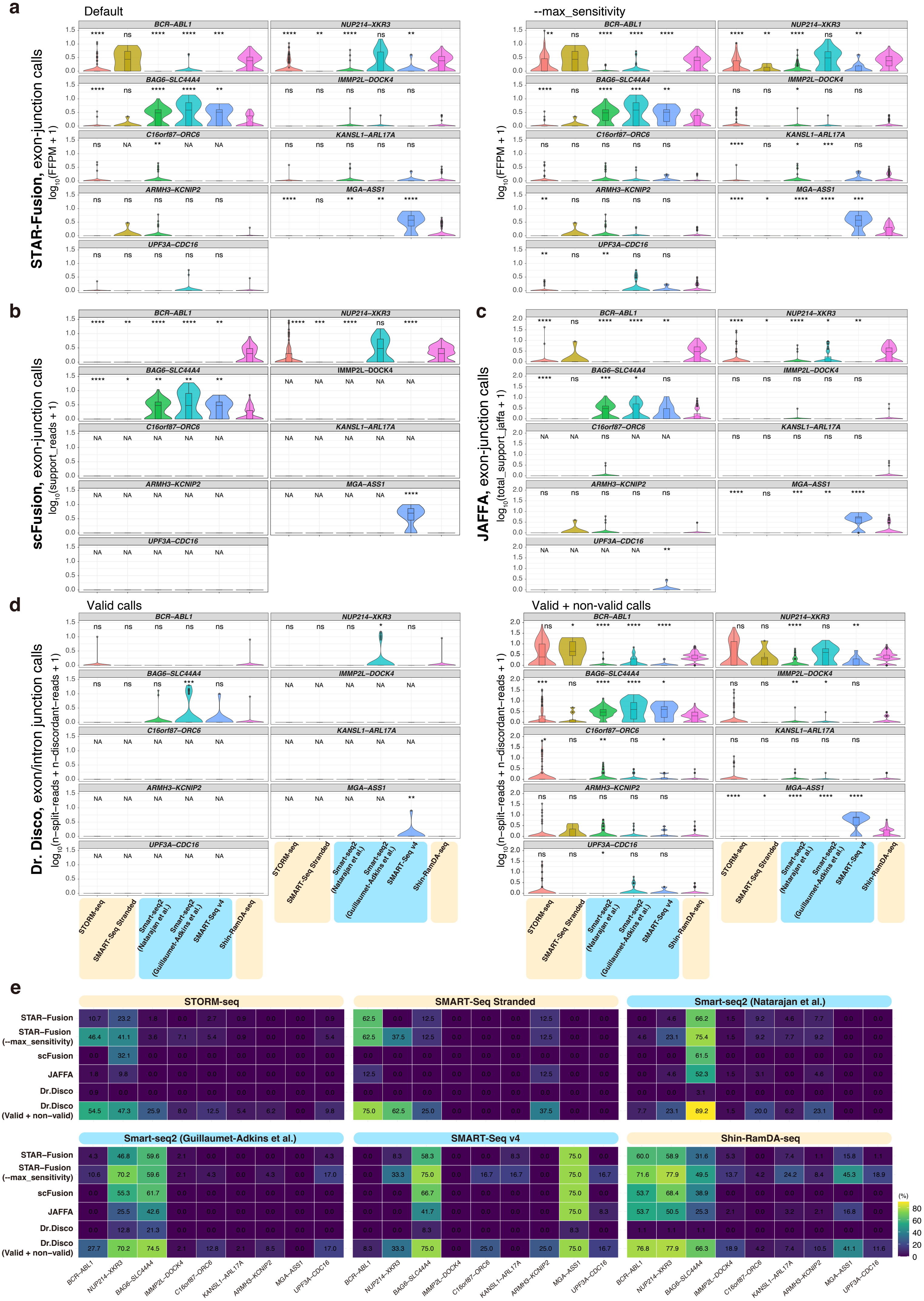

### Supplementary Fig. 9

#### Benchmarking fusion-transcript detection across single-cell RNA-sequencing methods using K562 cells.

Nine fusion transcripts detected in bulk total RNA-seq were evaluated: *BCR–ABL1*, *NUP214–XKR3*, *BAG6–SLC44A4*, *IMMP2L–DOCK4*, *C16orf87–ORC6*, *KANSL1–ARL17A*, *ARMH3–KCNIP2*, *MGA–ASS1* and *UPF3A–CDC16*. The single-cell RNA-seq datasets comprised STORM-seq ($n = 112$ cells), SMART-Seq Stranded ($n = 8$ cells), Smart-seq2 from Natarajan et al. ($n = 65$ cells), Smart-seq2 from Guillaumet-Adkins et al. ($n = 47$ cells), SMART-Seq v4 ($n = 12$ cells) and Shin-RamDA-seq ($n = 95$ cells). All datasets were processed as PE75 and proportionally downsampled such that the median read depth for each method matched the Shin-RamDA-seq median of 1,376,902 reads. **a** Fusion-transcript abundance estimated using STAR-Fusion with the default settings (left) or the --max_sensitivity option (right). Values are shown as $\log_{10}$(FFPM+1). **b** Fusion-supporting reads detected using scFusion with relaxed filtering settings. Values are shown as $\log_{10}$(support_reads + 1). **c** Fusion-supporting reads detected using JAFFA. Values are shown as $\log_{10}$(total_support_jaffa+1). **d** Fusion-supporting reads detected using Dr. Disco. Results are shown for valid calls only (left) and for valid plus non-valid calls (right). Both analyses included exon–exon, intron–intron, exon–intron and intron–exon fusion patterns. Values are shown as $\log_{10}$(n-split-reads+n-discordant-reads+1). **a–d** Violin plots show the distributions across cells, and embedded box plots indicate the median and interquartile range. Whiskers extend to the smallest and largest values within 1.5×the interquartile range from the first and third quartiles, respectively. For each fusion and fusion-detection tool, Shin-RamDA-seq was compared with each of the other five sequencing methods using two-sided Mann–Whitney $U$ tests with continuity correction. $P$ values were adjusted using the BH false-discovery rate procedure separately across the five prespecified comparisons within each fusion. $P$ values are indicated as follows: ns, $P \geq 0.05$; *$P < 0.05$; **$P < 0.01$; ***$P < 0.001$; and ****$P < 0.0001$. NA indicates that the test could not be performed because all observations in the compared groups were 0. **e** Fusion-transcript detection rates for each combination of sequencing method, fusion-detection tool and fusion transcript. The detection rate was calculated as the number of cells in which a fusion was detected, defined as having a supporting-read count greater than 0, divided by the total number of analysed cells. Values within the heatmap cells indicate detection rates as percentages. Pale-yellow headers indicate total RNA-seq methods, and light-blue headers indicate poly-A-based RNA-seq methods.

### Supplementary Fig. 10

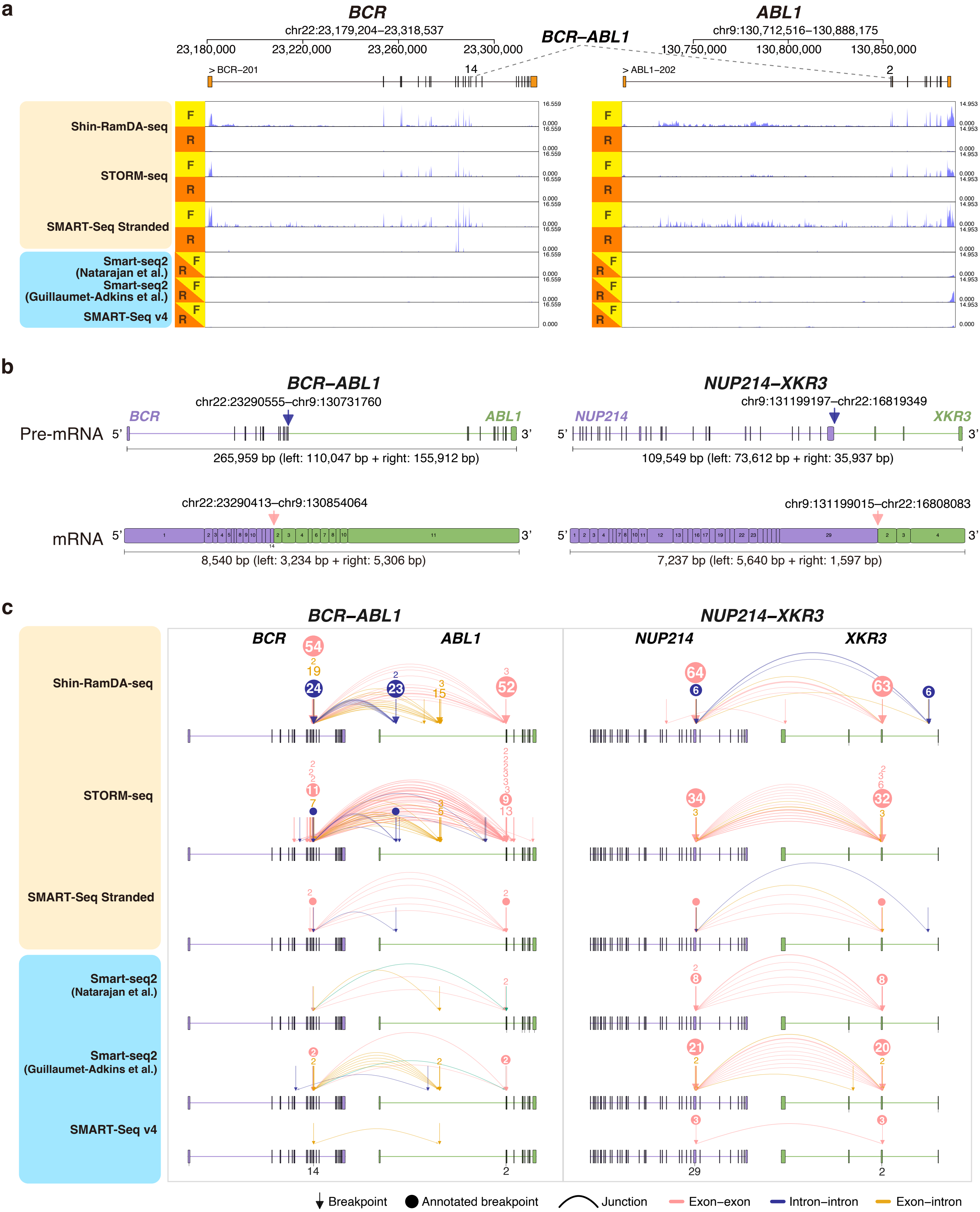

### Supplementary Fig. 10

#### Single-nucleotide-resolution visualization and validation of *BCR–ABL1* and *NUP214–XKR3* fusion junctions in K562 cells.

**a** Mean read coverage across the *BCR* and *ABL1* loci for *BCR–ABL1* and across the *NUP214* and *XKR3* loci for *NUP214–XKR3*. Mean coverage tracks generated using Millefy are shown for Shin-RamDA-seq, STORM-seq, SMART-Seq Stranded, Smart-seq2 from Natarajan et al., Smart-seq2 from Guillaumet-Adkins et al. and SMART-Seq v4. Forward (F) and reverse (R) strand coverage is shown separately for the stranded methods and as a single combined track for the unstranded Smart-seq2 and SMART-Seq v4 datasets. Gene models and genomic coordinates are shown above the coverage tracks. Dashed lines connect the exons forming the annotated fusion junctions. **b** Reference pre-mRNA and mature mRNA models of *BCR–ABL1* (left) and *NUP214–XKR3* (right), used to visualize the detected junctions in c. Transcript IDs were selected based on bulk total RNA-seq read-mapping patterns, and the junction coordinates were obtained from the DepMap Public 24Q4 dataset and previously reported breakpoint coordinates, as detailed in Methods. Arrowheads indicate the reference intron–intron breakpoints in the pre-mRNA models and exon–exon junctions in the mature mRNA models. The mature *BCR–ABL1* model contains the e14a2 junction between *BCR* exon 14 and *ABL1* exon 2. **c** Dr. Disco junctions detected from combined valid and non-valid calls and visualized on the pre-mRNA models shown in (**b**). Each arc represents a detected donor–acceptor junction-coordinate pair. Arc width and arrowhead size are scaled according to the numbers of records supporting the corresponding junction and breakpoint, respectively. Junction classes were assigned after excluding regions annotated as exonic exclusively in retained-intron transcripts, as described in Methods. Consequently, the affected *BCR–ABL1* junction was classified as intron–intron rather than exon–intron. Circles indicate breakpoints exactly matching the reference coordinates shown in (**b**). **a, c** Pale-yellow backgrounds indicate total RNA-seq methods, and light-blue backgrounds indicate poly-A-based RNA-seq methods.

### Supplementary Fig. 11

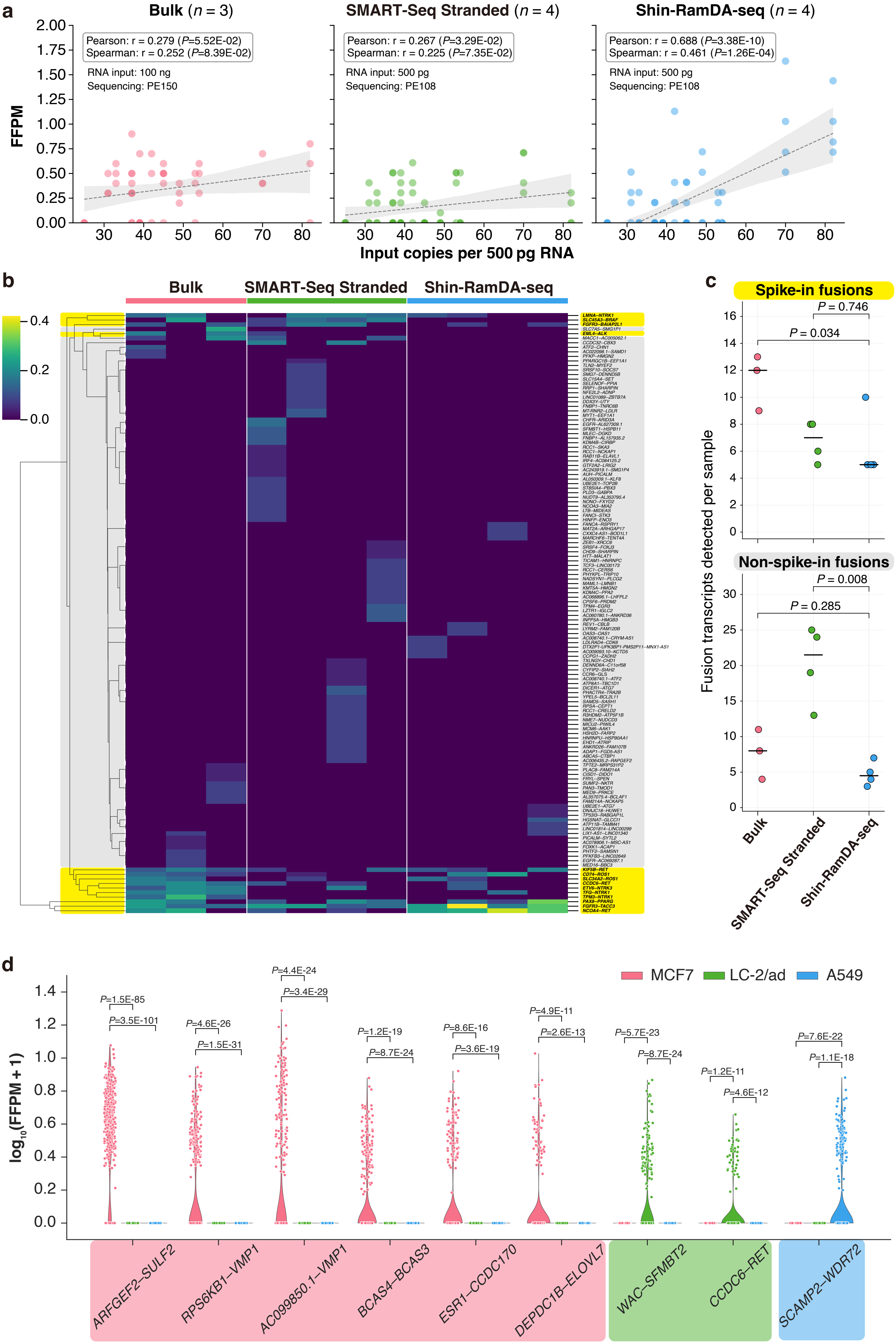

### Supplementary Fig. 11

#### Evaluation of fusion-transcript detection and quantification using reference RNA and cancer cell lines.

**a–c** Fusion-transcript detection was evaluated using Seraseq Fusion RNA Mix v4 (SeraCare Life Sciences, Inc.). Sixteen spike-in fusion transcripts were analysed after excluding sequence variants and exon-skipping events. **a** Relationship between the estimated input copy number and detected fusion abundance. The estimated input ranged from 25 to 82 copies per 500 pg of RNA, based on the fusion concentrations measured by the manufacturer using droplet digital PCR and the measured RNA concentration reported in the batch-specific Certificate of Analysis. Bulk total RNA-seq was analysed at 100 ng input ($n = 3$), whereas SMART-Seq Stranded and Shin-RamDA-seq were analysed at 500 pg input ($n = 4$ per method). Values are shown as FFPM. Dashed lines indicate linear regression fits, and shaded areas indicate 95% confidence intervals. Pearson correlation coefficients ($r$), Spearman rank-correlation coefficients ($\rho$) and the corresponding two-sided $P$ values are shown. **b** Detection profiles of all fusion transcripts identified in bulk total RNA-seq, SMART-Seq Stranded and Shin-RamDA-seq libraries. Values are shown as $\log_{10}(\text{FFPM}+1)$. Fusion transcripts were hierarchically clustered. Yellow and grey row labels indicate spike-in and non-spike-in fusion transcripts, respectively. **c** Numbers of spike-in fusion transcripts (top) and non-spike-in fusion transcripts (bottom) detected per sample. Points represent individual libraries, and horizontal lines indicate the group medians. SMART-Seq Stranded and Shin-RamDA-seq were compared using two-sided Welch’s $t$-tests. Unadjusted two-sided $P$ values are shown. **d** Data-driven detection of cell-line-associated fusion transcripts in single-cell Shin-RamDA-seq data from MCF7 ($n$ = 354 cells), LC-2/ad ($n$ = 295 cells) and A549 ($n$ = 369 cells). Fusion transcripts were selected independently within each cell-line group using a detection threshold of at least 10% of cells. Values are shown as $\log_{10}$(FFPM+1), and cells in which a fusion was not detected were included at 0. Violin plots show the distributions, points represent individual cells and horizontal lines indicate the group medians. Pink, green and blue indicate fusion transcripts previously reported in MCF7[22], LC-2/ad[23] and A549[24] cells, respectively. Pairwise comparisons among the three cell lines were performed using two-sided Mann–Whitney $U$ tests. $P$ values were adjusted using the BH false-discovery rate procedure across all 27 pairwise comparisons.

### Supplementary Fig. 12

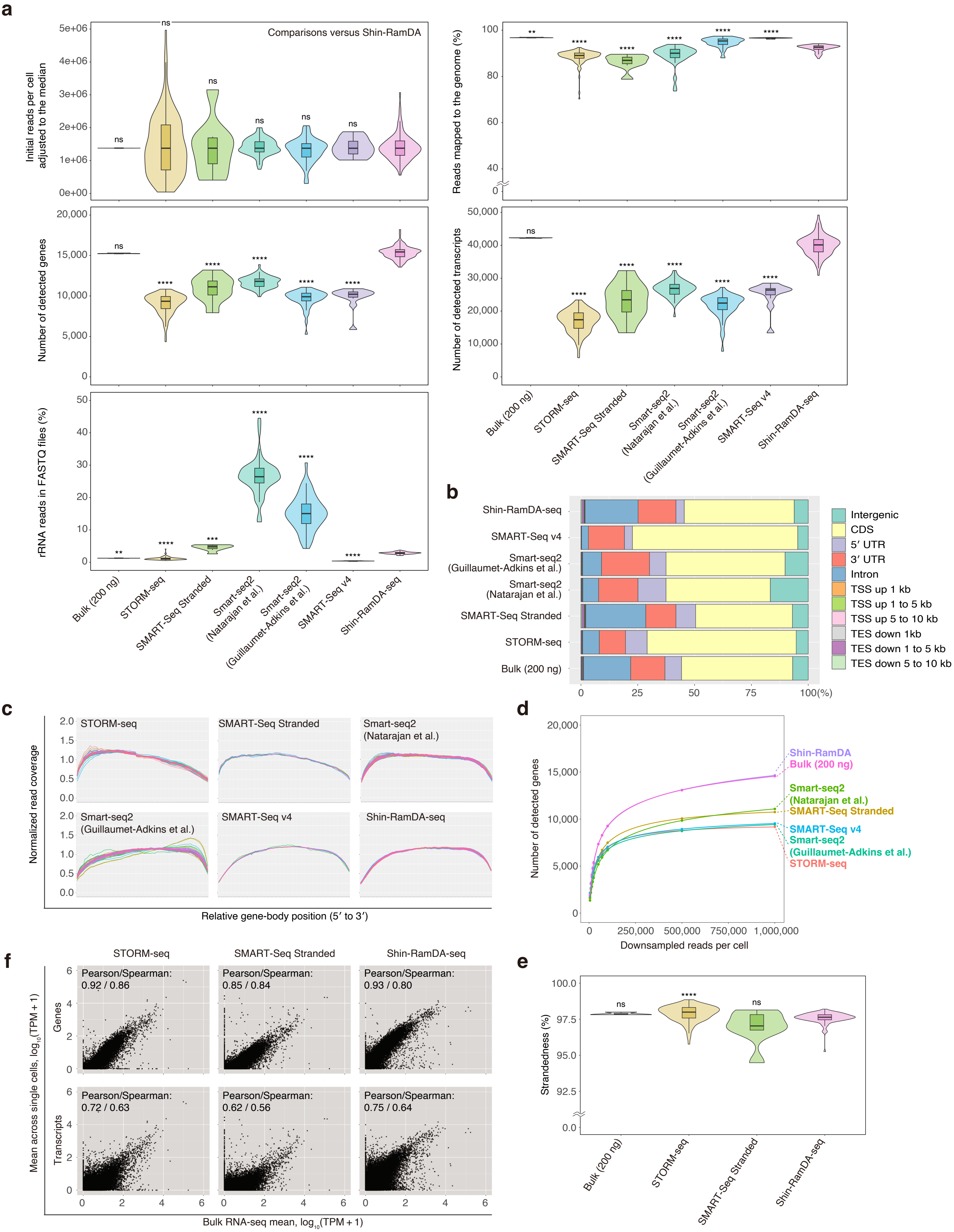

### Supplementary Fig. 12

#### Benchmarking of the full-length stranded RNA-seq method using K562 single cells.

**a** Comparison of quality-control metrics among bulk total RNA-seq and six single-cell RNA-seq datasets: STORM-seq ($n = 112$ cells), SMART-Seq Stranded ($n = 8$ cells), Smart-seq2 from Natarajan et al. ($n = 65$ cells), Smart-seq2 from Guillaumet-Adkins et al. ($n = 47$ cells), SMART-Seq v4 ($n = 12$ cells) and Shin-RamDA-seq ($n = 95$ cells). Bulk total RNA-seq libraries prepared from 200 ng of total RNA (Bulk (200 ng); $n = 3$ samples) were included as a reference. The plots show the number of initial reads adjusted to the median sequencing depth of Shin-RamDA-seq, the percentage of reads mapped to the genome, the numbers of detected genes and transcripts, and the percentage of reads mapped to rRNAs. **b** Distributions of reads across genomic features for each method. **c** Relative gene-body coverage in individual K562 cells for each single-cell RNA-seq method. Each line represents an individual cell. **d** Mean numbers of detected genes after stepwise downsampling of sequencing reads. **e** Library strandedness for bulk total RNA-seq, STORM-seq, SMART-Seq Stranded and Shin-RamDA-seq. **f** Correlations between the mean expression profiles across single cells and the mean bulk total RNA-seq expression profile. Gene-level and transcript-level comparisons are shown in the upper and lower rows, respectively. Expression values are shown as $\log_{10}(\mathrm{TPM}+1)$. Pearson and Spearman correlation coefficients are indicated in each plot. **a, e** Within each plot, Shin-RamDA-seq was compared with each of the other displayed groups using two-sided Mann–Whitney $U$ tests with continuity correction. $P$ values were adjusted using the BH false-discovery rate procedure separately across these prespecified comparisons within each plot. *P* values are indicated as follows: ns, $P \geq 0.05$; $*P < 0.05$; $**P < 0.01$; $***P < 0.001$; and $****P < 0.0001$. Violin plots show the distributions, and embedded box plots indicate the median and interquartile range. Whiskers extend to the smallest and largest values within 1.5×the interquartile range from the first and third quartiles, respectively.

### Supplementary Fig. 13

**a**

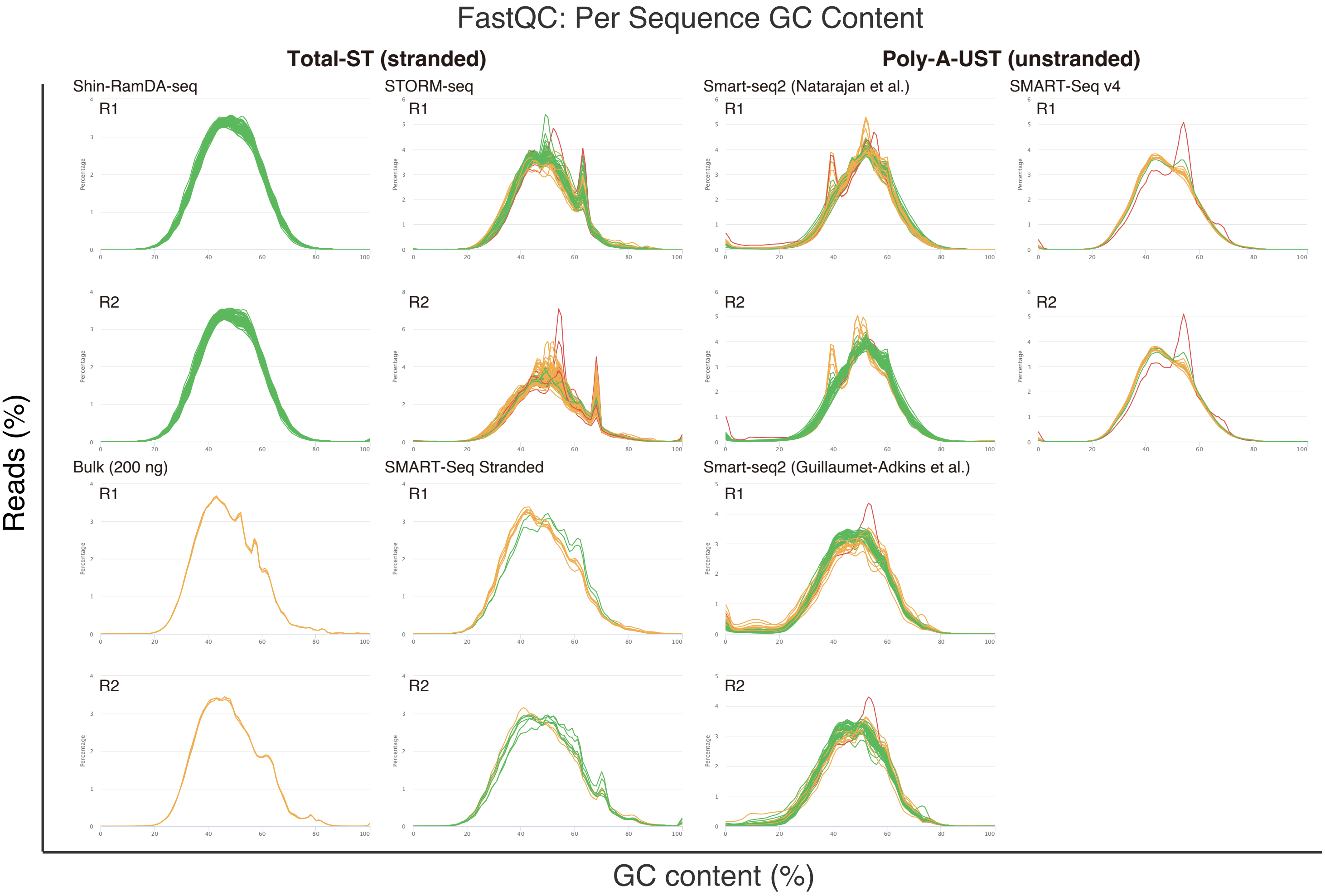



**b**

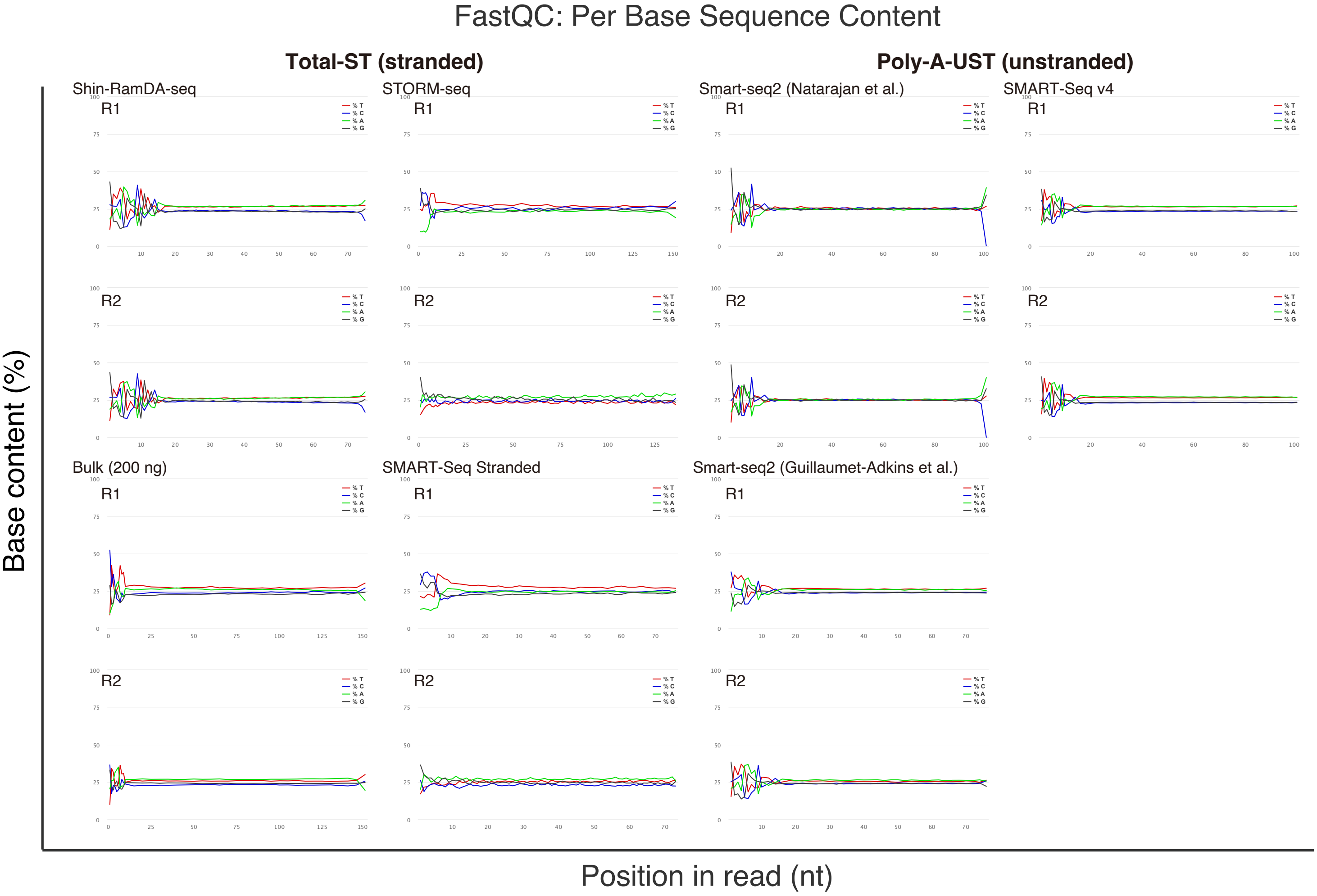

### Supplementary Fig. 13

#### FastQC profiles of sequence composition across RNA-sequencing methods using K562 cells.

**a** Per-sequence GC-content distributions for the indicated RNA-sequencing methods, grouped as stranded total RNA sequencing (Total-ST) and unstranded poly-A-based RNA sequencing (Poly-A-UST). The Total-ST datasets comprised Shin-RamDA-seq, STORM-seq, SMART-Seq Stranded and bulk total RNA-seq, whereas the Poly-A-UST datasets comprised Smart-seq2 from Natarajan et al., Smart-seq2 from Guillaumet-Adkins et al. and SMART-Seq v4. Each line represents an individual library. Read 1 (R1) and Read 2 (R2) are shown separately. The $x$ axis indicates the GC content of each read, and the $y$ axis indicates the percentage of reads. **b** Per-base sequence content for the same datasets. Lines indicate the percentages of A, C, G and T bases at each position along the reads. R1 and R2 are shown separately. The $x$ axis indicates the position within the read, and the $y$ axis indicates the percentage of each base. **a, b** FastQC was performed using FASTQ files after adapter removal and quality trimming with fastq-mcf.

### Supplementary Fig. 14

**a**

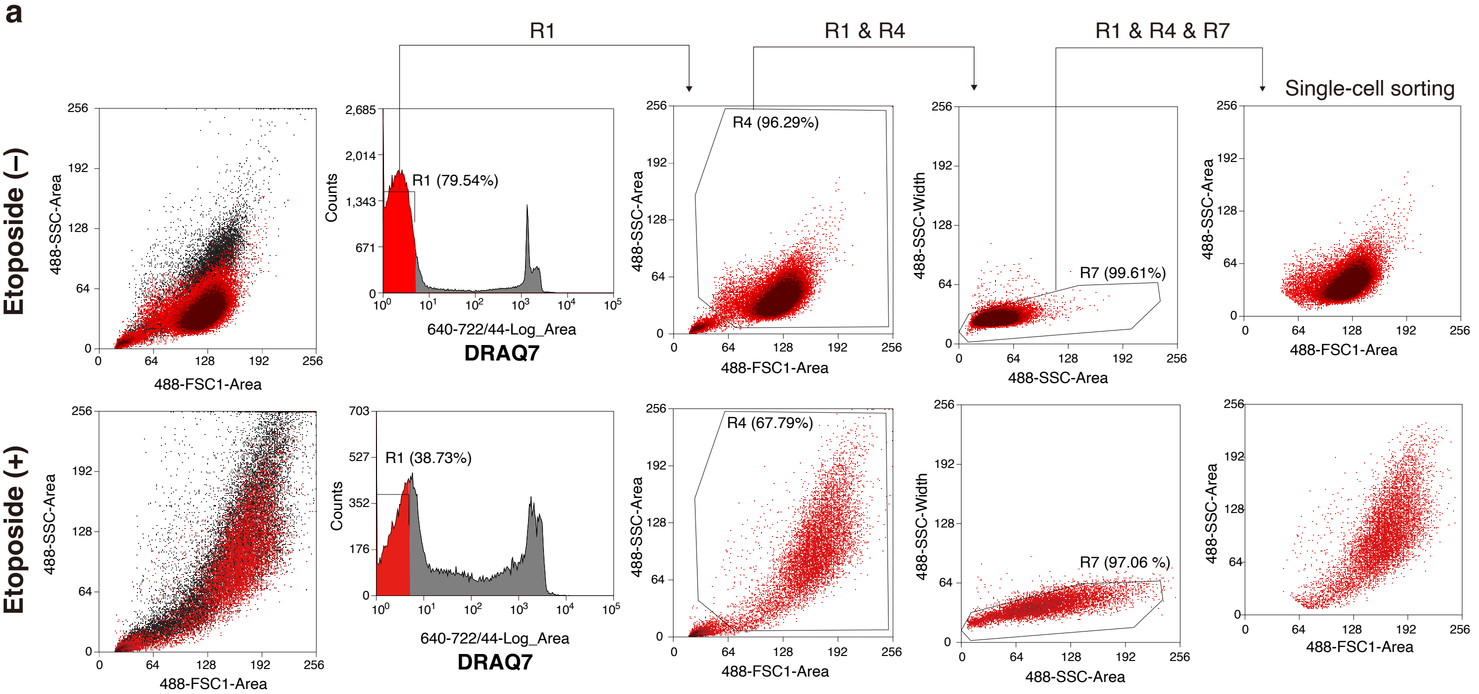



**b**

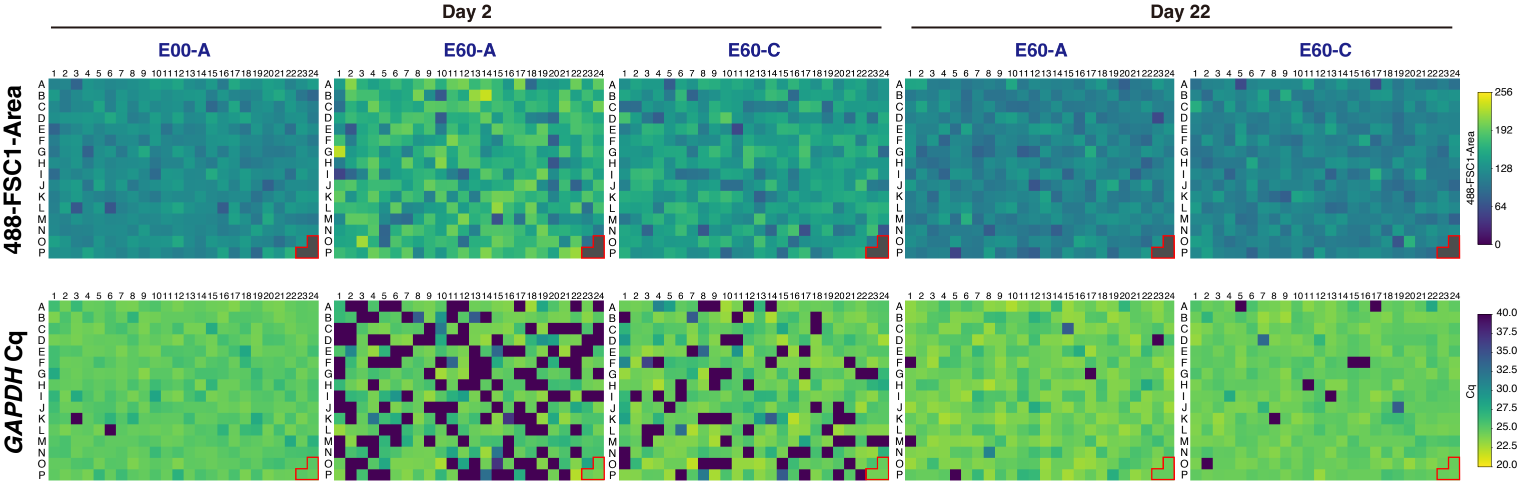



**c**

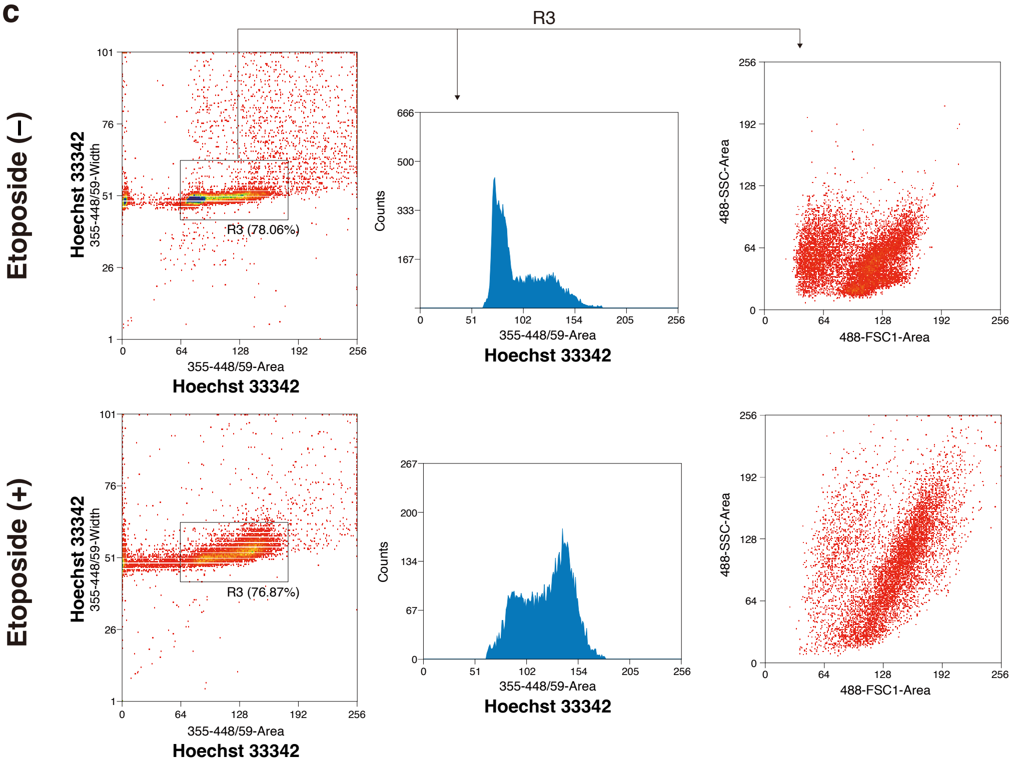

### Supplementary Fig. 14

#### Flow cytometric phenotyping and plate-level quality assessment of etoposide-treated K562 cells.

**a** Live-cell flow cytometric analysis and single-cell sorting. The upper panels show untreated cells [etoposide (–)], and the lower panels show cells treated with 60 µM etoposide for 4 h [etoposide (+)]. Samples were collected 2 days after etoposide treatment. R1 indicates the DRAQ7-negative live-cell gate, R4 indicates the debris-exclusion gate, and R7 indicates the singlet gate defined on the basis of SSC-Area and SSC-Width. Single cells were sorted using the combined R1, R4, and R7 gates. Etoposide-treated cells showed increased forward and side scatter compared with untreated cells. **b** Plate-level quality assessment of the 384-well plates used for Shin-RamDA-seq. The upper heatmaps show the 488-FSC1-Area values recorded by index sorting for individual wells; values were rescaled to a range of 0–256 to match the scale used in (**a**). The lower heatmaps show quantification cycle (Cq) values for *GAPDH* measured by qPCR after second-strand cDNA synthesis. The Day 2 E60 plates contained a relatively high proportion of *GAPDH* qPCR-negative wells, coinciding with higher 488-FSC1-Area values. The larger size of the Day 2 E60 cells may have reduced the efficiency of single-cell sorting. Red outlines indicate wells O24, P23 and P24, which contained 10 pg of Universal Human Reference RNA as positive controls and were empty during cell sorting. **c** Flow cytometric analysis of isolated nuclei. The upper panels show untreated cells [etoposide (–)], and the lower panels show etoposide-treated cells [etoposide (+)]. Nuclei were stained with Hoechst 33342 to assess DNA content. R3 indicates the singlet-nucleus gate defined on the basis of Hoechst 33342-Area and Hoechst

33342-Width. The Hoechst 33342-Area distributions were consistent with G2/M accumulation in etoposide-treated cells. Etoposide-treated samples also showed increased forward and side scatter in the nuclear analysis.

### Supplementary Fig. 15

**a**

| Cluster | Driver term (term ID) | Adjusted *P* value | Intersection genes |
|---|---|---|---|
| 0 | cytoskeleton organization (GO:0007010) | 2.49E-06 | AQP1, S100A10, HMCN1, AIF1, HEPACAM2, EPB42, CCR7, CTNNA2, PACSIN1, DRC7, KIF20A, SDC4, ESPN, NES, MYO1A, CORO6, MYOM1, MYO3B, SYNPO, DOCK2, MYO5B, APOE, TUBB3, MDK, IQGAP3, ADD2, TUBA1A, FAM110A, TUBB2A, TUBB2B, SPTAN1, GSN, TTN, RGCC, BMERB1, CCDC88B, EPB41L1, MTSS1, CRYAB, TNXB, TUBA4A, NEK2, ARAP3, CARMIL2, KIT, PPL, ASPM, MSRB1, TESK2, FHDC1, PLXNA3, PAK6, CSRP2, EMP2, RAB13, ITGB3, PRICKLE1, BIN1, LRP1, CGN, OBSCN, INPP5J, ARHGEF16, TACC3, KIF18A, NRP1, TF, NECTIN2, TUBG2, ESAM, NCKAP1L, STIL, CCNB2, AURKA, PALM, KIF23, CDK1, P2RX7, SDCBP, CLIP2, MARCKSL1, PCLO, INCENP, CENPE, TLE6, TAOK2, NDEL1, MYO1F, ANLN, PTK2B, PLEKHH2, EPB41L4A, S1PR1, HYDIN, NDC80, SPAG5, BFSP1, RACGAP1, KIFC1, KRT19, SORBS1, CDC42BPG, ARPC4-TTLL3, INSRR, NUSAP1, ADPRHL1, PHACTR1, DAPK3 |
| 1 | serine family amino acid biosynthetic process (GO:0009070) | 9.21E-08 | PHGDH, PSAT1, CTH, SHMT2, CBS |
| 2 | carboxylic acid metabolic process (GO:0019752) | 5.35E-04 | TRIB3, ALDH1L2, STAR, ACSL1, PSAT1, PHGDH, ASNS, MTHFD2, PCK2, GPT2, TPK1, SESN2, CTH, IDH1 |
| 3 | porphyrin-containing compound metabolic process (GO:0006778) | 2.86E-04 | ALAS2, FECH, HMBS, SPTA1, BLVRB, CPOX |
| 4 | amino acid metabolic process (GO:0006520) | 4.96E-04 | SLC7A11, GPT2, PSAT1, ASNS, PHGDH, CTH, WARS1 |
| 5 | ribosome biogenesis (GO:0042254) | 3.17E-14 | RRP9, NOP16, RPP40, FDXACB1, RRS1, PAK1IP1, UTP20, WDR3, URB2, EBNA1BP2, GRWD1, MYBBP1A, TFB2M, PPAN, NOL6, LTV1, MRTO4, PNO1 |
| 6 | regulation of programmed cell death (GO:0043067) | 7.38E-05 | HSPA1B, GADD45B, HSPA1A, SGK1, TNFAIP3, SNAI1, GADD45G, PHLDA2, IRF7, TNFSF9, ZFP36, IER3, HYPK, ID3, HSP90AA1, NR4A1, EFNA1, CDKN2D, KLF4, CITED2, OPN3, IL2RB, NQO1, TIMP1, HSPB1, CDKN1A, CFL1, CCNL1, MLLT11, LAPTM5, MSX1, KRT18, RPL10, GNAI2, ACTB, DEDD2 |
| 7 | regulation of protein polymerization (GO:0032271) | 6.89E-03 | MAPT, LMOD1, INPP5J, SPTAN1, CAMSAP2, MET, NUMA1, ADD1, TENM1, AMBRA1, ARHGAP18, FER, SSH1, ADD3, SLAIN2, TWF1, BAIAP2, SPTBN1, FCHSD1, CLASP1, PINK1, TOGARAM1 |

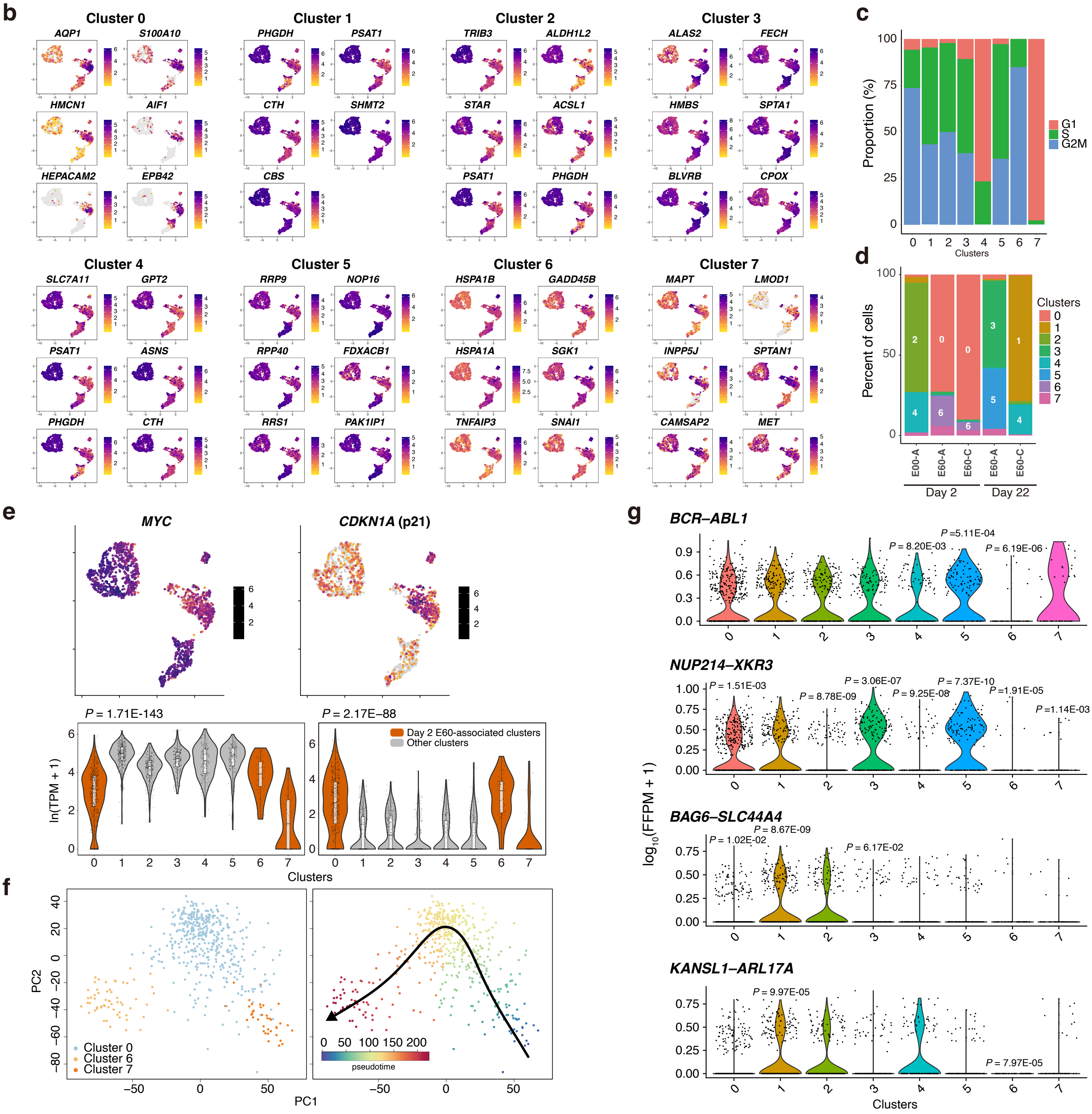

### Supplementary Fig. 15

#### Transcriptional dynamics of cluster marker genes and known fusion transcripts.

**a** Representative Gene Ontology biological process terms for each Seurat cluster, identified using g:Profiler. The table shows the driver term, adjusted *P* value and intersection genes for each cluster. **b** Feature plots showing up to six intersection genes for each cluster. Genes were selected in descending order of average log2 fold change from among the intersection genes associated with the corresponding driver term in (**a**). **c** Cell-cycle distribution in each cluster, determined using Seurat cell-cycle scoring. Most cells in clusters 0 and 6 were assigned to the G2/M phase. **d** Cluster composition in each experimental condition. Cluster numbers are indicated for the predominant cell populations. E60-A cells contained a higher proportion of cluster 6 cells than E60-C cells on day 2. **e** Expression of the apoptosis-associated genes *MYC* and *CDKN1A* (p21) across Seurat clusters. Feature plots are shown above and violin plots below. Orange indicates damage-associated clusters 0, 6 and 7, and grey indicates the remaining clusters 1–5. Cells in clusters 0, 6 and 7 were pooled and compared with cells in clusters 1–5 using two-sided Mann–Whitney *U* tests. *P* values were adjusted across the two genes using the BH method. *MYC* expression was lower in clusters 0 and 7, whereas *CDKN1A* expression was higher in clusters 0 and 6. Etoposide promotes p21 via downregulation of *c-Myc* and induces apoptosis in K562 cells[25]. **f** Lineage inference for cells in clusters 0, 6 and 7 using Slingshot. The left panel shows the clusters in principal component analysis space, and the right panel shows inferred pseudotime and the lineage trajectory. The inferred trajectory progressed through clusters 7, 0 and 6. **g** Expression of known fusion transcripts across Seurat clusters. Fusion expression is shown as log10(FFPM + 1). For each fusion, cells in each cluster were compared with cells in all remaining clusters using two-sided Mann–Whitney *U* tests. *P* values were adjusted across the eight cluster-wise comparisons separately for each fusion using the BH method. Only *P* values below 0.05 are indicated. The data are the same as those shown in Fig. 3h.

### Supplementary Fig. 16

**a**

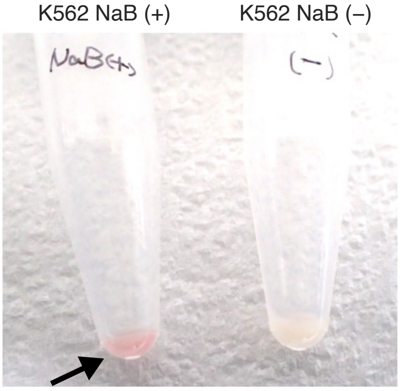


**b**

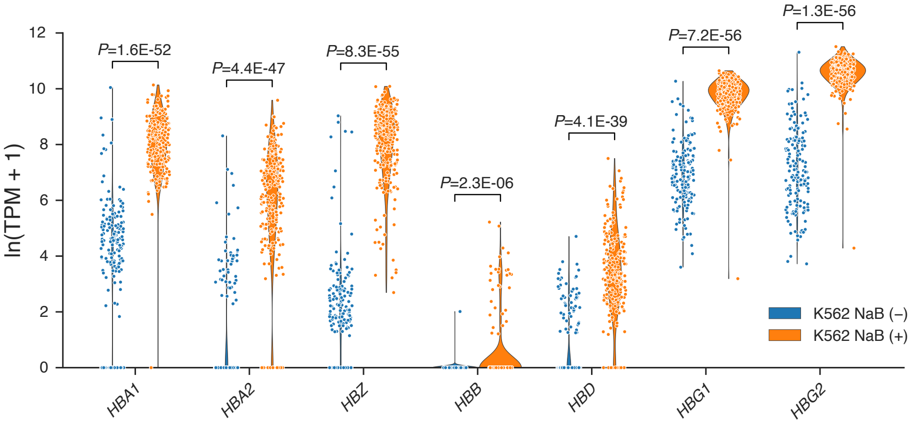


**c**

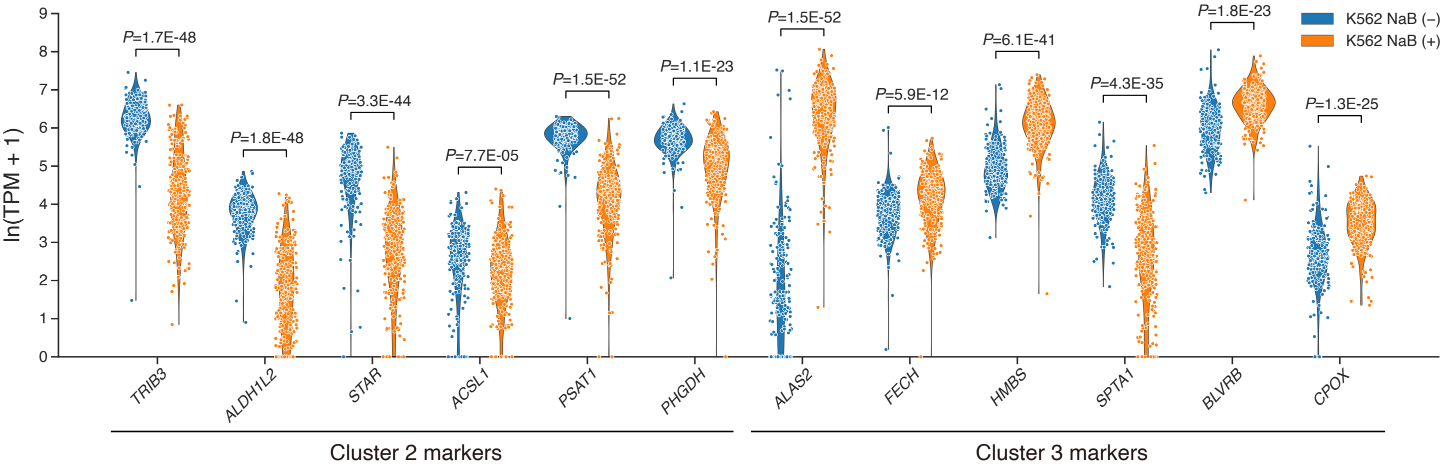


**d**

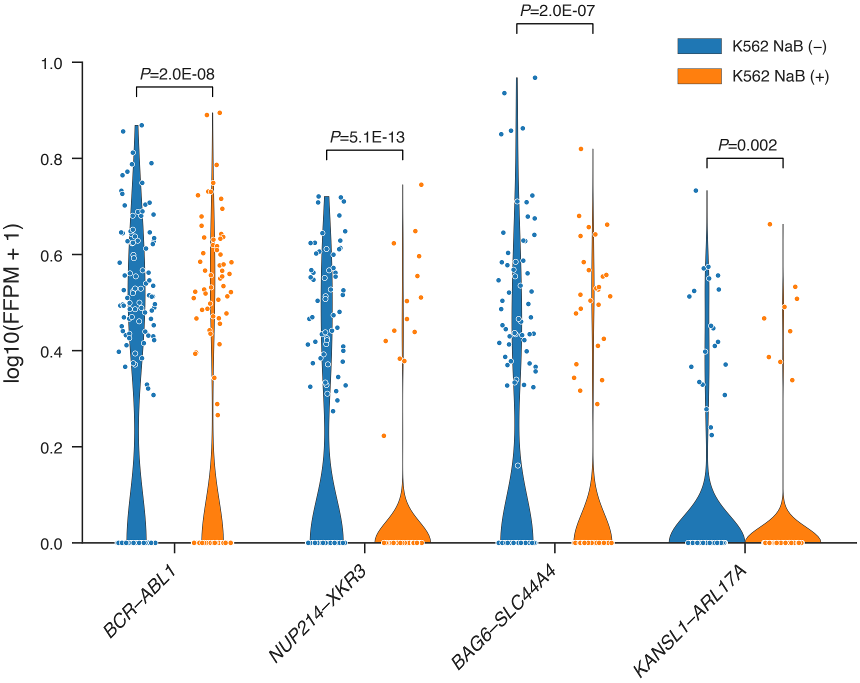


| Fusion | K562 NaB(–) | K562 NaB(+) |
| --- | --- | --- |
| *BCR–ABL1* | 92 / 158 (58.2%) | 56 / 213 (26.3%) |
| *NUP214–XKR3* | 60 / 158 (38.0%) | 14 / 213 (6.6%) |
| *BAG6–SLC44A4* | 56 / 158 (35.4%) | 26 / 213 (12.2%) |
| *KANSL1–ARL17A* | 21 / 158 (13.3%) | 9 / 213 (4.2%) |

### Supplementary Fig. 16

#### Erythroid differentiation alters the expression of known fusion transcripts in K562 cells.

**a** Cell pellets collected 4 days after treatment with or without sodium butyrate (NaB). The pink appearance of the NaB-treated cell pellet (arrow) is consistent with erythroid differentiation. **b** Expression of hemoglobin genes in untreated [K562 NaB (–)] and NaB-treated [K562 NaB (+)] cells. Expression levels are shown as ln(TPM + 1). **c** Expression of marker genes for clusters 2 and 3 in untreated and NaB-treated cells. Cluster 2 markers are shown on the left and cluster 3 markers on the right. Expression levels are shown as ln(TPM + 1). In (**b**) and (**c**), the distributions show individual cells and violin plots. Differences between untreated and NaB-treated cells were assessed using two-sided Mann–Whitney $U$ tests. $P$ values were adjusted across the genes analysed within each panel using the BH method. **d** Expression of known fusion transcripts in untreated and NaB-treated cells. Fusion expression is shown as log10(FFPM + 1). Differences between untreated and NaB-treated cells were assessed using two-sided Mann–Whitney $U$ tests. $P$ values were adjusted across the four fusion transcripts using the BH method. The table indicates the number and percentage of cells in which each fusion transcript was detected. Denominators indicate the total numbers of cells analysed in the corresponding conditions. NaB treatment altered fusion transcript expression and reduced the proportions of cells in which the four fusion transcripts were detected.

### Supplementary Fig. 17

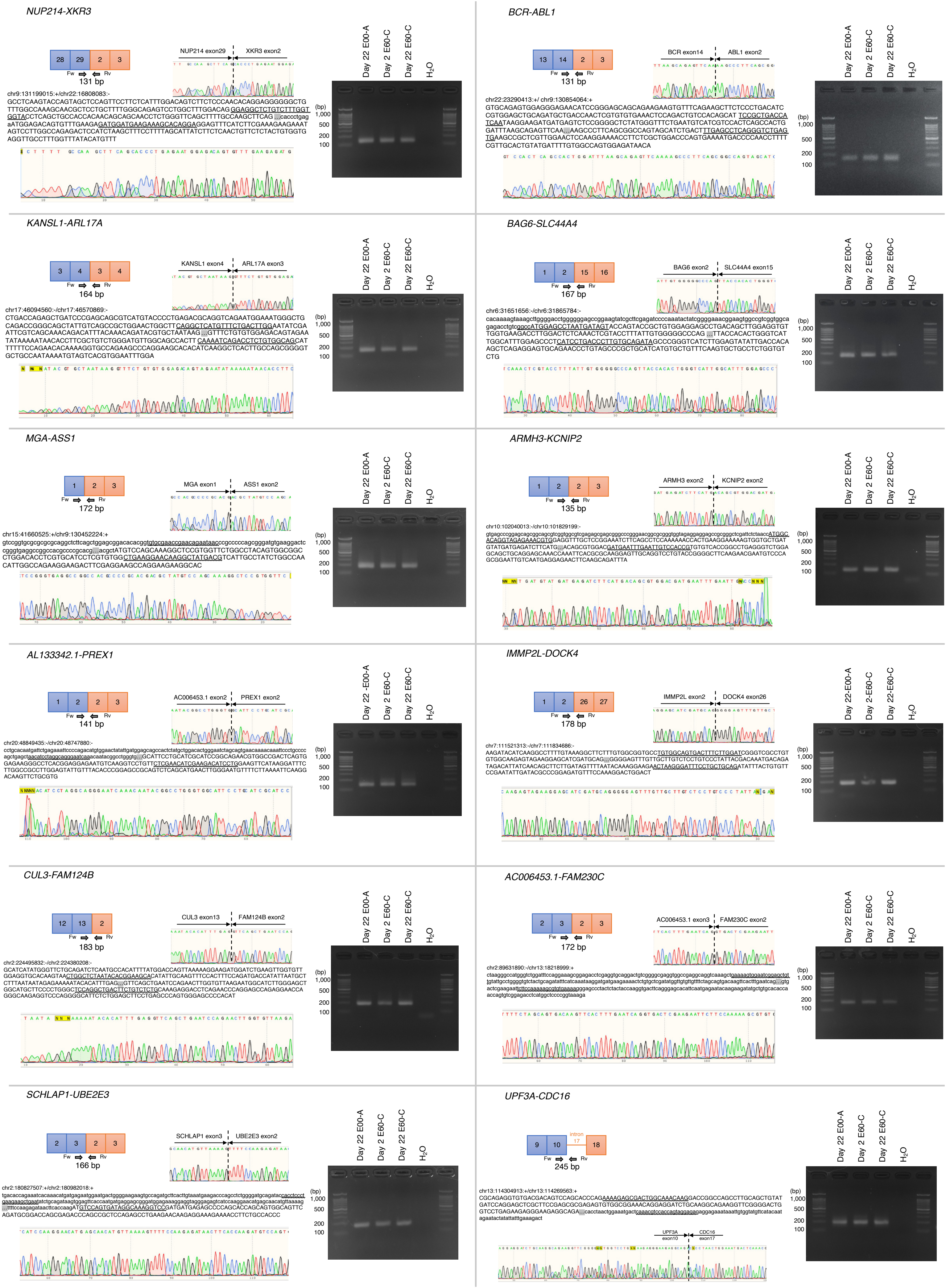

### Supplementary Fig. 17

#### RT–PCR gel images and Sanger sequencing validation of fusion junctions detected in bulk and/or E00 samples.

Raw RT–PCR gel images and, where available, the corresponding Sanger sequencing results are shown for selected fusion junctions detected in bulk and/or E00 samples, including those presented in Fig. 4e. Schematics show the exon structures (coloured boxes), primer positions (arrows) and expected amplicon sizes for each fusion junction. Electropherograms show the sequences spanning the fusion junctions, with dotted lines indicating the junction positions. In the displayed sequences, wavy underlines indicate primer-binding sites, and grey-shaded ellipses mark the fusion junction sites. The RT–PCR gel images show the indicated Day 22 E00, Day 2 E60 and Day 22 E60 samples, together with water as a no-template control ($H_2O$). A complete list of the fusion junctions examined, together with the outcomes of RT–PCR amplification and Sanger sequencing validation, is provided in Supplementary Table 2.

### Supplementary Fig. 18

#### *CHST11-TXNRD1*

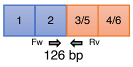


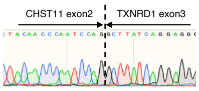


chr12:104601991:+ chr12:104311290:+
GCCAGCGCTGCTGGAAGTGATGAGGATGAACAGAATCTGCCGGATGGTGCTGGCCACTTGCTTGGGAT
CCTTTATCCTGGTCATCTTCTATTTCCAAAGTATGTTGCACCCAGTCATGCGGAGG AATCCCTTTGGTGT
GGACATCTGCTGCCGGAAGGGGTCCCGAAGCCCCCTGCAGGAACTCTACAACCCAATCCAG…GCTTAT
CAGGAGGGCAGACTTCAAAAGCTACTAAAAATGAACGGCCCTGAAGATCTTCCCAAGTCCTATGACTAT
GACCTTATCATCATTGGAGGTGGCTCAGGAGGTCTGGCAGCTGCTAAGGAGGCAGCCCAATATGGCAA
GAAGGTGATGGTCCTGGACTTTGTCACTCCCACCCC

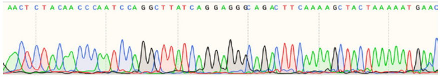


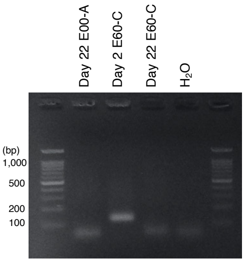


#### *AC073529.1-MID1_01*

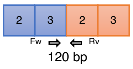


chrX:11055936:-/chrX:10567603:-
TGCCCATAACTTCGGTGGTGGAGATCCAAAAGTGAACAAGACAGTGTTCTGGCTGCTAAATTCTTCTTAACTGGTTATGC
CTGGAGACCTTCACTTGGTTCTGTGCCAGCACTGCCCATGAACTTCATAGACTGTGATCTTTGCTAAGGCCTAAATGAAT
GAAGGTGCAGGACCGGAAGCAGAAGACAGAAAGTGGAGACCAGATGTTTGAAGCTGGGTAAAGGCAGGGATGGAGCA
GGAACCGAGGAACAAACCTTGGAACTAG…atagctgatcagcttccttgggttttgctgatgacacaagagagctttgcctgaagATGGAAACACT
GGAGTCAGAACTGACCTGCCCTATTTGTCTGGAGCTCTTTGAGGACCCTCTTCTACTGCCCTGCGCACACAGCCTCTGC
TTCAACTGCGCCCACCGCATCCTAGTATCACACTGTGCCACCAACGAGTCTGTGGAGTCCATCA

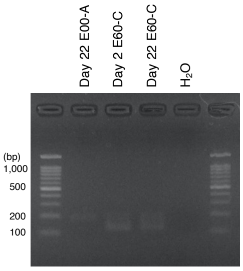


#### *CDC14A-TRMT13_02*

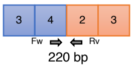


chr1:100390824:+/chr1:100136882:+
tgaccccgaagccgcctccgccttcggcgcctgctgcctccctcggccaggcttgttgttcgggactgtgagcttcctggctcctgggcagtggggaagcccccgggggcgag
tgacttcagctggccacgacccagccctcccccgtgcgtatctcgcttaagATGGCAGCGGAGTCAGGGGAACTAATCGGGGCTTGTGAGTTC
ATGAAAGATCGGTTATATTTTGCTACTTTAAGGAATAGACCAAAAAGCACAGTAAATACCCACTATTTCTCCATCGATGA
GGAGCTGGTCTATGAAAATTTCTATGCAGATTTTGGACCGCTGAACTTGGCAATGGTGTACAGATATTGCTGCAAACTA
AACAAGAAACTAAAATCATACAGTTTGTCAAGAAAGAAAATAGTGCACTACACCTGTTTTGACCAACGGAAAAGAGCAAA
TGCAGCATTTTTGATAGGTGCCTATGCA…GAAGAAGATGCTCGGAAAAGAATCCTGTGTCCTTTAGATCCAAAACACAC
AGTATATGAAGATCAACTAGCAAAGCATTTGAAAAAATGTAACTCAAGAGAGAAACCAAAACCTGATTTCTATATTCAAG
ATATTAATGCAGGCTTAAGAGATGA

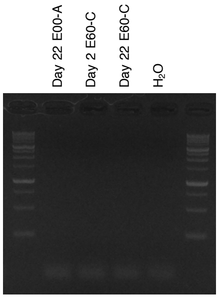


#### *WAC-RAB18_01*

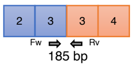


chr10:28535757:+/chr10:27526828:+
CTTAAGTATTCATCGAAGAGTCACCCCAGTAGCGGTGATCACAGACATGAAAAGATGCGAGACGCCGGAGATCCTTCA
CCACCAAATAAAATGTTGCGGAGATCTGATAGTCCTGAAAACAAATACAGTGACAGCACAGGTCACAGTAAGGCCAAAA
ATGTGCATACTCACAGAGTTAGAGAGAGGGATGGTG…GTGTTGACTTTAAGGTGAAAACAATTTCAGTGGATGGAAAT
AAGGCTAAACTTGCAATATGGGTTACTTTGCATCAGCAGACTGCAAACTTTTTCTTAAAGAGCCAGATAGGAAATAGTC
CAATCCTGAAGTGGGCCATGTGGCAATACGATACTGCTGGTCAAGAGAGGTTTAGAACATTAA

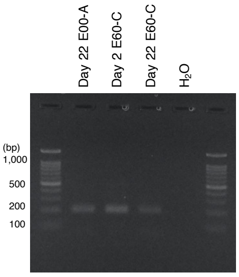


#### *PPP1CB-BABAM2_01*

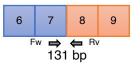


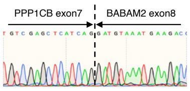


chr2:28788809:+/chr2:28129271:+
CTGATGTCCCTGATACAGGTTTGCTCTGTGATTTGCTATGGTCTGATCCAGATAAGGATGTGCAAGGCTGGGGAGAAAA
TGATCGTGGTGTTTCCTTTACTTTTGGAGCTGATGTAGTCAGTAAATTTCTGAATCGTCATGATTTAGATTTGATTTGTCG
AGCTCATCAG…GATGTAAATGAAGACCCTGGAGAAGATGTGGCCCTCCTCTCTGTTAGTTTTGAGGACACTGAAGCCA
CCCAGGTGTACCCCAAGCTGTACTTGTCACCTCGAATTGAGCATGCACTTGGAGGCTCCTCAGCTCTTCATATCCCAGC
TTTTCCAGGAGGAGGATGTCT

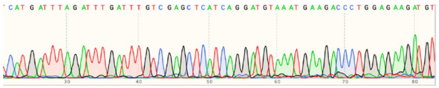


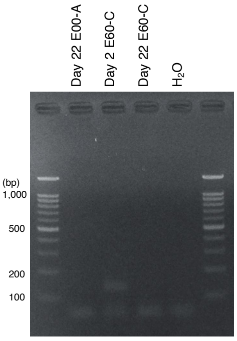


#### *PPP2R2A-CDCA2 _02*

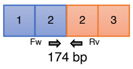


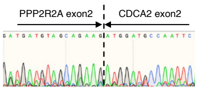


chr8:26293740:+/chr8:25460240:+
gagttcaggaagcggagaccccgaggaacccagcagggtcaccatttgcagcgcaacATGGCAGGAGCTGGAGGAGGGAATGATATTCAGTG
GTGTTTTTCTCAGGTGAAAGGAGCAGTAGATGATGATGTAGCAGAAG…ATGGATGCCAATTCAAAAGACAAGCCCCCT
GAAACCAAGGAGTCTGCAATGAATAATGCTGGAAATGCCTCTTTCATTTTGGGAACTGGGAAGATTGTGACTCCTCAGA
AGCATGCCGAATTACCTCCTAATCCTTGCACACCAGATACTTTTAAATCACCTTTGAACTTTTCCACAGTAACCGTAGAG
CAATTGGGAATTACACCTGAAAGCTTTGTTAGGAACTCTGCAGGAA

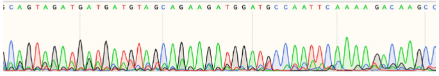


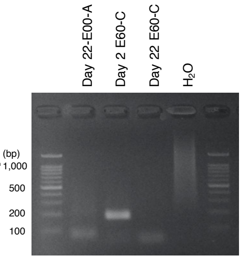


#### *ERBIN-PPWD1_01*

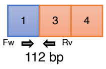


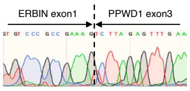


chr5:65926806:+/chr5:65567513:+
tgcaaaactcgagaccaggaagccagcccgcaccccaacccccaccaaagccacctactcttcttctgtgggaggccagtccacatccgctctcacccgagagagatattc
agctggatccaaagtgactgatgaagggaaggaaatcatgtcaagcgaagccttgaaaaagctgccctgagacggtgtcccgccgaaag…TCTTAGAGTTTGA
AAGAGTCTATCTTGATAATCTCCCCAGTGCATCCATGTATGAGCGCAGTTACATGCATAGAGATGTTATCACCCATGTGGT
ATGCACCAAAACAGATTTTATTATTACTGCCAGTCATGATGGACATGTCAAGTTCTGGAAAAAAATAGAAGAGGGAATTG
AA

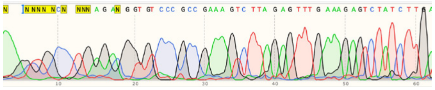


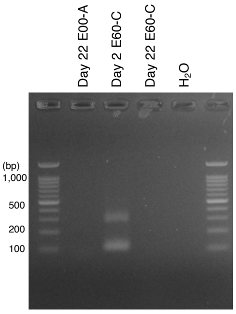


#### *RIPOR3-PTPN1_01*

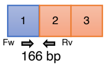


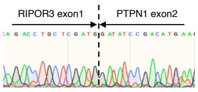


chr20:50691126:-/chr20:50561363:+
agtcccggctgcattatcagagcccggcagggcaccggcctccctgcaccagaaggaagactcggggcgcagcaggtcctcaaggcgatcttcccagagagcgggacc
agcggctggtggccagtgtggatggaatttgcagagccctagctcgagtccgggagtcccgggccagatgggagcagacgcttgctggcggcaatagggaaagtgaggca
gctgcaaggagggcggcgggactgcactcgagtgtccagacctgctcgATG…GATATCCGACATGAAGCCAGTGACTTCCCATGTAGAGTGG
CCAAGCTTCCTAAGAACAAAAACCGAAATAGGTACAGAGACGTCAGTCCCTTTGACCATAGTCGGATTAAACTACATCAA
GAAGATAATGACTATATCAACGCTAGTTTGATAAAAATGGAAGAAGCCCAAAGGAGTTACATTCTTACCCAGGGCCCTTT
GCCTAACACATGCGGT

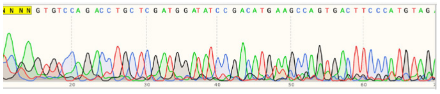


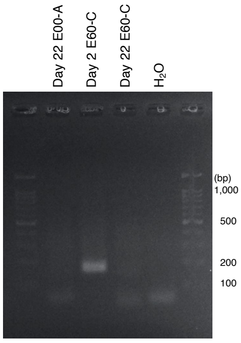


#### *ANKHD1-CYSTM1_02*

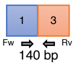


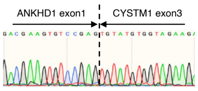


chr5:140402273:+/chr5:140243305:+
GAGGCTCTTTGGGGAGGCCGGGCCAGCGTCGGGAGTCGGCAGCAGCGGCGGCGGCGGCAGCGGCAGCGGTACGG
GCGGAGGGGACGCGGCGCTGGATTTCAAGTTGGCGGCTGCCGTGCTGAGGACCGGGGGTGGAGGTGGTGCCTCTG
GCAGTGACGAGGACGAAGTGTCCGAG…TGTATGTGGTAGAAGACCAAAGAAGAGATGAGCTAGGACCATCCACCTGC
CTCACAGCCTGCTGGACGGCTCTCTGTTGCTGCTGTCTCTGGGACATGCTCACCTGAccagaccagcccagccgtcctgtcctgcca
gctctgctgccacctctgacaggtgtgcctgcccccatctcttctgattgctgttaacaaatgactagctttgcacagacacctctaccttcagcactatgggattctagattaatgg
gggttgctactgtttaattcagtg

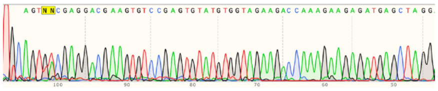


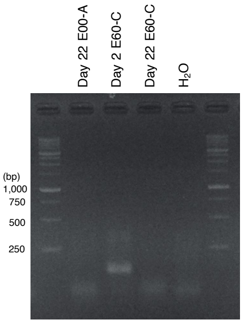


#### *ARHGAP21-PRTFDC1_02*

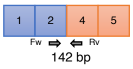


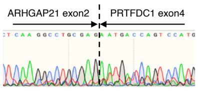


chr10:24721837:-/chr10:24872063:-
ggcattccccgccacgtccaatgtggactccaaaggatttgtcccttctttgtcatttgaaatgaaATGATGGCCACGCGTCGGACTGGTCTGTCTGAGG
GAGATGGTGACAAGCTCAAGGCCTGCGAG…AATGACCAGTCCATGGGTGAGATGCAGATAATCGGAGGCGATGATC
TTTCAACGCTGGCTGGAAAGAATGTTCTCATTGTTGAGGATGTTGTCGGAACTGGGAGGACCATGAAAGCACTACTCA
GCAATATAGAGAAATACAAGCCCAACATGA

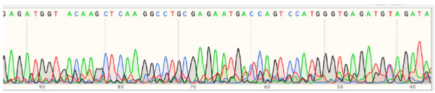


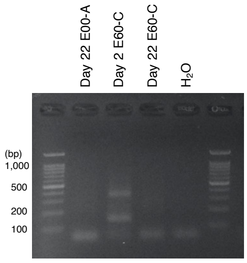


#### *ARHGAP21-PRTFDC1_03*

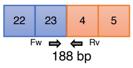


chr10:24594950:-/chr10:24872063:-
TCGTAAAGAAGATCCTCTAGATCGTCTGAAAACATTAAAAAGACTAATTCACGATTTGCCTGAACATCATTATGAAACACTTA
AGTTCCTTTCAGCTCATCTGAAGACAGTGGCAGAAAATTCAGAAAAAAATAAG…AATGACCAGTCCATGGGTGAGATGCA
GATAATCGGAGGCGATGATCTTTCAACGCTGGCTGGAAAGAATGTTCTCATTGTTGAGGATGTTGTCGGAACTGGGAGG
ACCATGAAAGCACTACTCAGCAATATAGAGAAATACAAGCCC

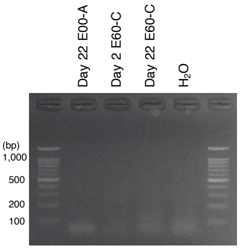


#### *VMP1-CLTC_02*

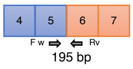


chr17:59738947:+/chr17:59655854:+
TTTTGTATGCCTACTGGATAGGCTTAGGAATTTTGTCTTCTGTTGGGCTTGGAACAGGGCTGCACACCTTTCTGCTTTAT
CTG…ATCAGTGAAAAGCATGATGTGGTGTTCTTGATAACCAAGTATGGTTATATCCACCTCTATGATCTTGAGACTGGTA
CCTGCATCTACATGAATAGAATCAGTGGAGAAACAATTTTTGTTACTGCACCTCATGAAGCCACAGCTGGAATAATTGGA
GTAAACAGAAAGGGACAAGTTCTGTCAGTGTGTGTGGAAGAAGAAAACATAATTCCTTACATCACCAATGTTCTACAAAA
TCCTGATTTGGCTCTGAGAATGGCTGTACGTAATAACTTAGCCGGTGCTGAAGAACT

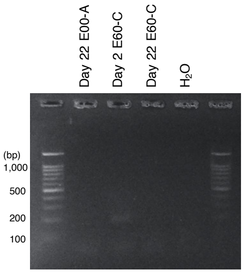

### Supplementary Fig. 18

#### *VMP1-CLTC_03*

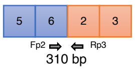


chr17:59765138:+/chr17:59644276:+
TATAGCCTCAGTTACATTAGCTGCTTATGAATGCAATTCAGTTAATTTTCCCGAACCACCCTATCCTGATCAGATTATTTGTCC
AGATGAAGAGGGCACTGAAGGAACCATTTCTTTGTGGAGTATCATCTCAAAAGTTAGGATTGAAGCCTGCATGTGG...CTC
CAGAACCTGGGTATCAACCCAGCAAACATTGGCTTCAGTACCCTGACTATGGAGTCTGACAAATTCATCTGCATTAGAGA
AAAAGTAGGAGAGCAGGCCCAGGTGGTAATCATTGATATGAATGACCCAAGTAATCCAATTCGAAGACCAATTTCAGCA
GACAGCGCCATCATGAATCCAGCTAGCAAAGTAATTGCACTGAAAGCTGGGAAA

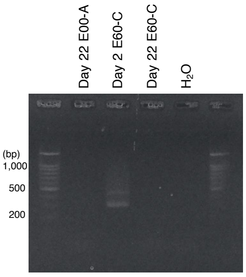


#### *ERBIN-PPWD1_02*

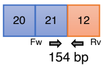


chr5:66054951:+/chr5:65587253:+
GACCTCAGAGTGCTCGACCCTCTATTAATGAAATACCAGAGAGAACTATGTCAGTTAGTGATTTCAATTATTCACGGACT
AGTCCTTCAAAAAGACCAAATGCAAGGGTTGGTTCTGAGCATTCTTTATTAGATCCTCCAGGAAAAAGTAAAGTTCCTCG
TGACTGGAGAGAACAAGTACTTCGACATATTGAAGCCAAAAAGTTAGAAAAG...CCTTGGCTTGATAATAAGCATACAGT
ATTTGGACGAGTGACTAAAGGAATGGAAGTTGTACAGAGGATCTCCAACGTCAAAGTCAATCCCAAAACAGATAAGCCC
TATGAGGATGTCAGCATCATAAATATTACTGTCAAGTAAaataagatttgttttaatgt

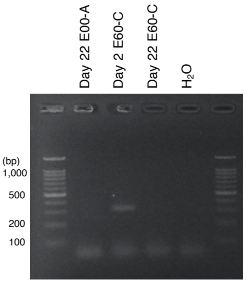


#### *HP1BP3-EIF4G3_02*

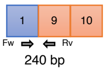


chr1:20787195:-/chr1:20981227:-
gcgggacgcgggcgccaggaccggccgaacgcagag...TTTTTCCAGAGGCCTCAAATACAGCCTCCTAGAGCTACCATCCCGAACAG
CAGTCCTTCCATTCGTCCTGGTGCACAGACACCCACTGCAGTGTACCAGGCTAATCAGCACATCATGATGGTTAACCAT
CTGCCCATGCCGTACCCAGTGCCCCAGGGGCCTCAGTACTGTATACCACAGTACCGTCATAGTGGCCCTCCTTATGTTG
GGCCCC

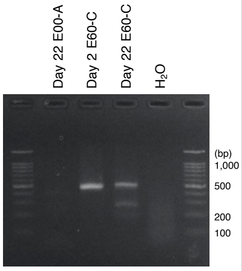


#### *HP1BP3-EIF4G3_03*

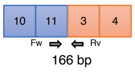


chr1:20747544:-/chr1:21089213:-
GGTGGATGGAACAGATCTCTGGGAAAGGGTTCAGTGGCACCTTCCAGCTCTGTTTTCCCTATTATCCCAG...aattcctaga
ggacctgtgcaacaacctcttgaggatcgaatcttcactcccgctgtctcagcagtctacagcacggtaacacaagtggcaagacagccgggaacccctaccccatcccctt
attcagcacatgaaataaacaaggggcatccaaatcttgcggcaacgcccccgggaca

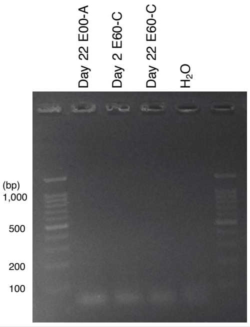


#### *RIPOR3-PTPN1_02*

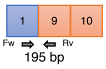


chr20:50691126:-/chr20:50581265:+
gcaccagaaggaagactcggggcgcagcaggtcctcaaggcgatcttcccagagagcgggaccagcggctggtggccagtgtggatggaatttgcagagccctagctcga
gtccgggagtcccgggccagatgggagcagacgcttgctggcggcaatagggaaagtgaggcagctgcaaggagggcggcgggactgcactcgagtgtccagacctgctc
gATG...CATGAGTCAAGACACTGAAGTTAGAAGTCGGGTCGTGGGGGGAAGTCTTCGAGGTGCCCAGGCTGCCTCCCCA
GCCAAAGGGGAGCCGTCACTGCCCGAGAAGGACGAGGACCATGCACTGAGTTACTGGAAGCCCTTCCTGGTCAACATG
TGCGTGGCTACGGTCCTCACGGCCGGCGCTTACCTCTGCTACAGGTTCCTGTTCAACAGCAACACATAGcctgaccctcctcca
ctccacctccacccactgtccgcctctgcccgcagagcccacg

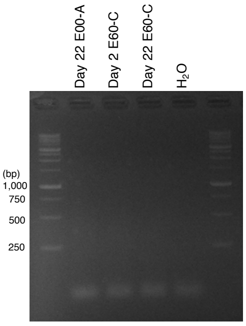


#### *LTBP1-TTC27_02*

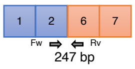


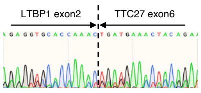


chr2:32948945:+/chr2:32664303:+
AGCAGCTGCAGGGGGTCAATGTCTGTGGAGGGCGGTGCTGTCATGGCTGGAGTAAGGCCCCTGGCTCCCAGAGGTG
CACCAAAC...TGATGAAACTACAGAATCTGTTTGTAGATGATTCAGGTCGATATTTGGCTATTCAATTCCATCTGGAATGT
GCATATGTGTTTTTATATTATTATGAGTACAGAAAAGCAAAAGATCAGTTGGATATTGCTAAGGACATCAGCCAATTACAA
ATTGATTTGACAGGTGCTTTGGGAAAAAGAACACGGTTCCAGGAAAATTATGTGGCACAACTGATTCTAGATGTAAGAAG
GGAAGG

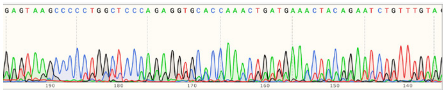


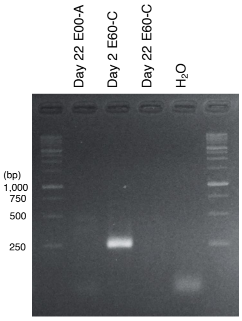


#### *LTBP1-TTC27_03*

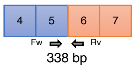


chr2:33134960:+/chr2:32664303:+
CTGGCCGCATCAAGGTGGTCTTTACTCCGAGCATCTGTAAAGTGACCTGCACCAAGGGCAGCTGTCAGAACAGCTGTG
AGAAGGGGAACACCACCACTCTCATTAGTGAGAATGGTCATGCTGCCGACACCCTGACGGCCACGAACTTCCGAGTGG
...TGATGAAACTACAGAATCTGTTTGTAGATGATTCAGGTCGATATTTGGCTATTCAATTCCATCTGGAATGTGCATATGT
GTTTTTATATTATTATGAGTACAGAAAAGCAAAAGATCAGTTGGATATTGCTAAGGACATCAGCCAATTACAAATTGATTT
GACAGGTGCTTTGGGAAAAAGAACACGGTTCCAGGAAAATTATGTGGCACA

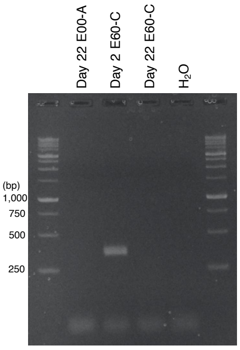


#### *MART3-CTNNA1_02*

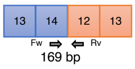


chr5:139319501:+/chr5:138917742:+
GTATAAAAGAATAAAGAAACCTGAAGGAAAGCCAGATCAGAAGTTTGATCAAAAGCAAGAGCTTGGACGTGTGATACATC
TCAGCAATTTGCCGCATTCTGGCTATTCTGATAGTGCTGTTCTCAAGCTTGCTGAGCCTTATGGGAAAATAAAGAATTAC
ATATTGATGAGGATGAAAAGTCAG...GTTATTAATGCTGCACTGGCTTTAGCAGCAAAACCACAGAGTAAACTGGCCCAA
GAGAACATGGATCTTTTTAAAGAACAATGGGAAAAACAAGTCCGTGTTCTCACAGATGCTGTCGATGACATTACTTCCATT
GATGACTTCTTGGCTGTCTCAGAGAATCACATTTTGGAAGATGTGAACAAATGTGTCATTGCTCTCCAAGAGAAGGATGT
GGATGGCCTGGACCGCACAGCTGGTGCAATTCGAGGCCGGGCAGCCCGGGTCATTCACGTAGTCACCTCAGAGATGG
ACAACTATGAGCCAGGAGTCTACACA

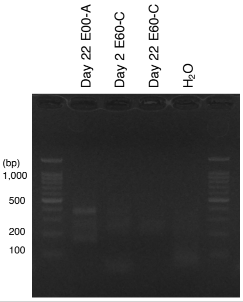


#### *ADAMTS3-ANKRD17_02*

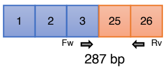


chr4:72548478:-/chr4:73102547:-
AACCAGGAAGTGCTACGTATAGAATCCGGAGAACAGAGCCTTTGCAGACTAACTGTGCTTATGTTGGTGACATCGTGGA
CATTCCAGGAACCTCTGTTGCCATCAGCAACTGTGATGGTCTG...TTAAGGGAAGAAAGTCGGAGGCTGGCTTTGGCTG
CGAAAAGAGAAAAAAGAAAAGAGAAGAGAAGGAAGAAAAAGGAAGAACAAAGAAGGAAACTAGAAGAAATTGAAGCCA
AAAATAAAGAGAACTTTGAACTCCAAGCTGCTCAAGAAAAAGAAAAGCTTAAAGTTGAAGATGAGCCTGAAGTCTTGACA
GAACCTCCAAGTGCCACAACCACTACTACCATAGGTATATCTGCAACCTGGACAACTTTGGC

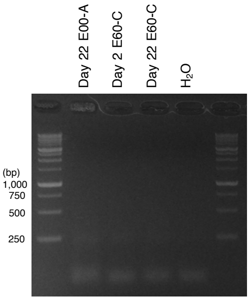


#### *WAC-RAB18_02*

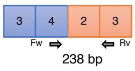


chr10:28590832:+/chr10:27509875:+
ATTCTGCAGATGACTGGTCTGAGCATATTAGCTCTTCTGGGAAAAAGTACTACTACAATTGTCGAACAGAAGTTTCACAA
TGGGAAAAACCAAAAGAGTGGCTTGAAAGAGAACAGAGACAAAAAGAAGCAAACAAGATGGCAGTCAACAGCTTCCCA
AAAGATAGGGATTACAGAAGAGAGGTGATGCAAGCAACAGCCACTAGTGGGTTTGCCAGTGGAA...CCTGCTCTTGAG
GTTCACAGATGATACGTTTGATCCAGAACTTGCAGCAACAATAGGTGTTGACTTTAAGGTGAAAACAATTTCAGTGGAT
GGAAATAAGGCTAAACTTGCAATATGGGTTACTTTGCATCAGCAGACTGCAAACTTTTTCTTAAAGAGCCAGATAGGAA
ATAGTCCAATCCTGAAGTGGGCCATGTGGCAATACGATACTGCTGGTCAAGAGAGGTTTAGAACATTAACTCCCAGCT
ATTATAGAGGTGCACAGGGTGTTATATTAGTT

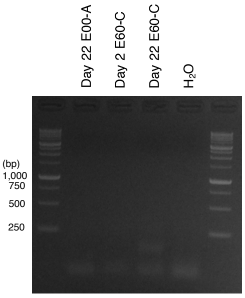


#### *PPP1CB-BABAM2_02*

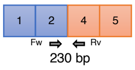


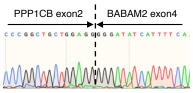


chr2:28752176:+/chr2:27987993:+
gaacgccgagccgtcgccgcagcctccgccgccgagaagcccttgttcccgctgctgggaaggagagtctgtgccgacaagATGGCGGACGGGGAGCTGA
ACGTGGACAGCCTCATCACCCGGCTGCTGGAGG...GGGATATCATTTTCAATGCCCAATACCCAGAACTGCCTCCCGA
TTTTATCTTTGGAGAAGATGCTGAATTCCTGCCAGACCCCTCAGCTTTGCAGAATCTTGCCTCCTGGAATCCTTCAAATC
CTGAATGTCTCTTACTTGTGGTGAAGGAACTTGTGCAACAATATCACCAATTCCAATGTAGCCGCCTCCGGGAGAGCTC
CCGCCTCA

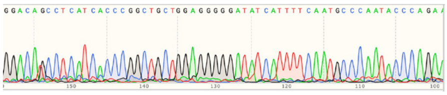


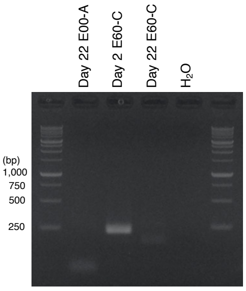


#### *ZDHHC14-ARID1B*

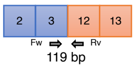


chr6:157593146:+/chr6:157174008:+
GTTCTTCTTTGTGATGGGGACCCTGCTCCGCACCAGCTTCAGCGACCCCGGAGTCCTCCCACGAGCCACGCCTGATGA
AGCCGCCGATCTGGAAAGGCAAATAGATATCGCAAACGGCACCAGTTCAGGGGGGTACCGCCCGCCTCCCAGAACCA
AAGAAGTCATCATCAATGGCCAGACCGTGAAACTTAAATACTGTTTCACCTGCAAGATTTTCCGGCCCCCTCGCGCCTC
CCATTGCAGCCTTTGTGATAACTGCGTAG...CATCTGTGGGTCTTGCAGATATGATGTCTCCTGGTGAATCCAAACTGCC
CCTGCCTCTCAAAGCAGACGGCAAAGAAGAAGGCACTCCACAGCCCGAGAGCAAGTCAAAGAAGTCCAGCTCCTCCAC
CACTACTGGGGAGAAGATCACGAAGGTGTACGAGCTGGGGAATGAGCCAGAGAGAAAGCTCTGGGTCGACCGATACC
TCACCTTCATGGAAGAGAGAGGCTCTCCTGTCTCAAGTCTGCCTGCCGTGGGCAAGAAGCCCCTGGACCTGTTCCGAC
TCTACGTCTGCGTCAAAGAGATCGGGGGTTTGGCCC

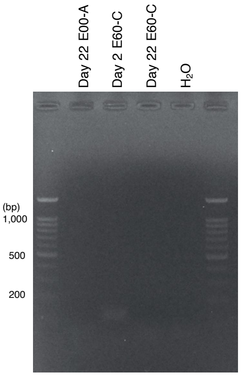

### Supplementary Fig. 18

#### *ARHGAP21-PRTFDC1_01*

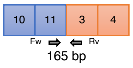


chr10:24619473:-/chr10:24937367:-
TTGGCAGTAAATGACCAGGAGACCGGGTCAGACACTACCTGCTGGCTGCCCAATGATGCACGTCGAGAGGTCCACATAA
AAAGAATGGAGGAAAGAAAAGCCTCGAGTACCAGTCCGCCTGGCGATTCTTTGGCTTCCATCCCATTTATAG...AATTGAG
CGGCTGGCCAAGGATATTATGAAAGACATAGGATATAGTGACATCATGGTCCTGTGTGTGCTTAAAGGAGGTTACAAATTC
TGTGCTGATCTCGTAGAACACCTTAAGAACATCAGCCGAAATTC

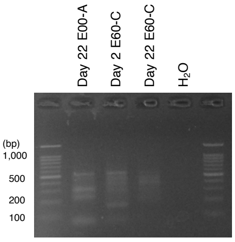


#### *PPP2R2A-CDCA2_01*

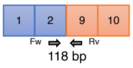


chr8:26293740:+/chr8:25483399:+
gagttcaggaagcggagaccccgaggaacccagcagggtcaccatttgcagcgcaacATGGCAGGAGCTGGAGGAGGGAATGATATTCAGTGG
TGTTTTTCTCAGGTGAAAGGAGCAGTAGATGATGATGTAGCAGAAG...GAACACTGTAACAACCTCTATGATGATGATGG
GACTCATCCGAGCTTAATCTCAAATCTCCCAAACTGTTGCAAAGAGAAAGAAGCAGAAGATGAAGAAAATTTTGAAGCA
CCTGCCTTTCTAAATATGAGGAAGAGGAAGAGAGTTACTTTTGGAGAGGACTTAAGCCCGGAAGTGTTTGATGAATCTT
TGCCAGCAAATACTCCATTGCGTAAAGGAGGAACACCTGTTTGTAAA

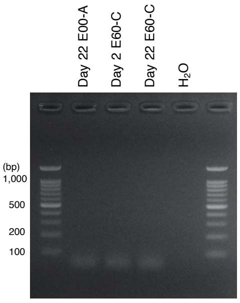


#### *VMP1-CLTC_01*

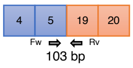


chr17:59738947:+/chr17:59680912:+
GCTTATAGCTACGTATTATGTTGAAGGAGTGCATCAACAGTATGTGCAACGTATAGAGAAACAGTTTCTTTTGTATGCCTA
CTGGATAGGCTTAGGAATTTTGTCTTCTGTTGGGCTTGGAACAGGGCTGCACACCTTTCTGCTTTATCTG...GTTGTACA
AACAGCTTTGTCTGAGACTCAGGACCCTGAAGAAGTGTCAGTAACTGTAAAGGCTTTCATGACTGCAGACCTTCCTAAT
GAACTCATTGAACTGCTGGAGAAAATTGTCCTTGATAACTCTGTATTCAGTGAACACAGGAATCTGCAAAACCTCCTTAT
CCTCACTGCAATTAAGGCTGACCGTACACGTGTTATG

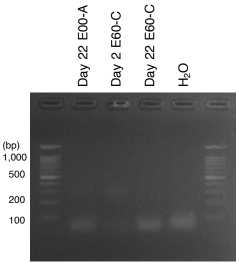


#### *HP1BP3-EIF4G3_01*

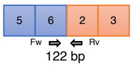


chr1:20770930:-/chr1:21111383:-
ACTGAGGCCATTAAGGCATGCTTCCAGAAGAGTGGTGCATCAGTGGTTGCTATTCGAAAATACATCATCCATAAGTATCCT
TCTCTGGAGCTGGAGAGAAGGGGTTATCTCCTTAAACAAGCACTGAAAAGAGAATTAAATAGAGGAGTCATCAAACAG...c
aatcccacagagtattgatgaggaaactgaagtttggagcgatcacatcattttcccaagaattcctagaggacctgtgcaacaacctct

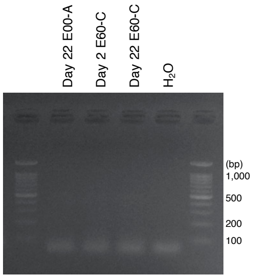


#### *ANKHD1-CYSTM1_01*

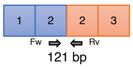


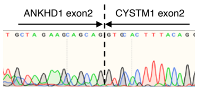


chr5:140436257:+/chr5:140194446:+
GTGGAGGTGGTGCCTCTGGCAGTGACGAGGACGAAGTGTCCGAGGTTGAATCATTTATTTTGGACCAAGAAGATCTGG
ATAACCCAGTGCTTAAAACAACATCAGAGATATTCTTATCAAGTACTGCAGAAGGAGCAGACTTACGCACTGTGGATCCAG
AGACACAGGCACGACTAGAAGCATTGCTAGAAGCAGCAG...gtgcactttacaggtccccgATGAACCAAGAGAACCCTCCACCAT
ATCCAGGCCCTGGTCCAACGGCCCCATACCCACCTTATCCACCACAACCAATGGGTCCAGGACCTATGGGGGGACCCT
ACCCACCTCCTCAAGGGTACCCCTACCAAGGATACCCACAGTACGGCTGGCAG

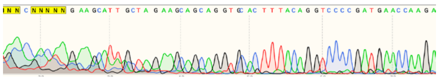


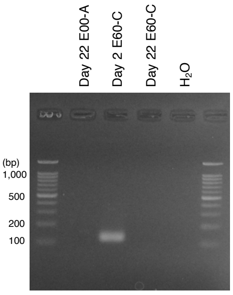


#### *LTBP1-TTC27_01*

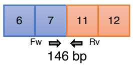


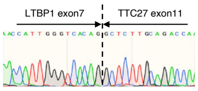


chr2:33188851:+/chr2:32733828:+
TCCCAAGTCTCGTACCAAGGGCTTCCTGTCCAGAAGACCCAGACCATACATTCCACATACTCCCACCAGCAGGTCATTCC
TCACGTCTACCCCGTGGCTGCTAAGACACAGCTTGGCCGGTGCTTCCAGGAAACCATTGGGTCACAG...GCTCTTGCAG
ACCAATTTGAAGATAAAACTACATCTGTATTGGAACGCCTGAAGATTTTCTATTGCTGTCAAGTACCACCTCACTGGGCCA
TTCAGCGCCAACTTGCAAGTTTGCTCTTTGAGTTGGGATGTACCAGTTCAGCCCTTCAGATATTTGAAAAGCTAGAAATG
TGGGAAGATG

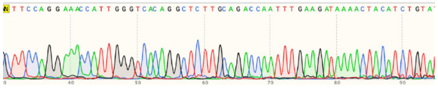


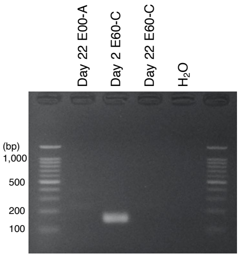


#### *MART3-CTNNA1_01*

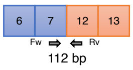


chr5:139308327:+/chr5:138917742:+
TATGACAGAATGGATTATGAAGATGACAGATTAAGAGATGGAGAAAGGTGTAGGGATGATTCTTTTTTTGGTGAGACCTC
GCATAACTATCATAAATTTGACAGTGAGTATGAGAGAATGGGACGTGGTCCTGGCCCCTTACAAGAGAGATCTCTCTTTG
AGAAAAAGAGAGGCGCTCCTCCAAGTAGCAATATTGAAGACTTCCATGGACTCTTACCGAAGGGTTATCCCCATCTGTGC
TCTATATGTGATTTGCCAGTTCATTCTAATAAG...GTTATTAATGCTGCACTGGCTTTAGCAGCAAAACCACAGAGTAAACT
GGCCCAAGAGAACATGGATCTTTTTAAAGAACAATGGGAAAAACAAGTCCGTGTTCTCACAGATGCTGTCGATGACATT
ACTTCCATTGATGACTTCTTGGCTGTCTCAGAGAATCACATTTTGGAAGATGTGAACAAATGTGTCATTGCTCTCCAAGA
GAAGGATGTGGATGGCCTGGAC

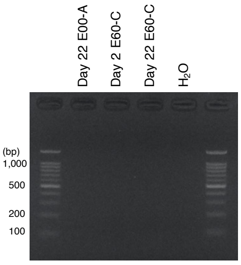


#### *ADAMTS3-ANKRD17_01*

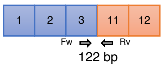


chr4:72548478:-/chr4:73144832:-
AGACATCTCTGGTGCCTGGGAATATAACCGATCCCATTAACAACCATCAACCAGGAAGTGCTACGTATAGAATCCGGAGA
ACAGAGCCTTTGCAGACTAACTGTGCTTATGTTGGTGACATCGTGGACATTCCAGGAACCTCTGTTGCCATCAGCAACTG
TGATGGTCTG...GAACATGAATCTGAAGGTGGAAGAACTCCTTTAATGAAAGCTGCAAGAGCTGGTCATGTTTGTACTGTT
CAGTTCTTAATTAGTAAAGGAGCGAATGTGAATAGAACCACAGCTAATAATGACCATACTGTACTGTCCCTGGCTTGTGC
AGGGGGTCATCTGGCAGTGGTGGA

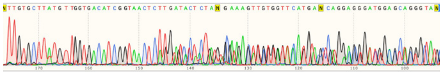


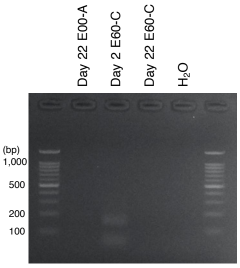


#### *CDC14A-TRMT13_01*

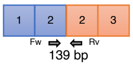


chr1:100353852:+/chr1:100136882:+
tgaccccgaagccgcctccgccttcggcgcctgctgcctccctcggccaggcttgttgttcgggactgtgagcttcctggctcctgggcagtggggaagcccccgggggcgagt
gacttcagctggccacgacccagccctcccccgtgcgtatctcgcttaagATGGCAGCGGAGTCAGGGGAACTAATCGGGGCTTGTGAGTTCAT
GAAAGATCGGTTATATTTTGCTACTTTAAGGAATAGACCAAAAAGCACAGTAAATACCCACTATTTCTCCATCGATGAGGAG
CTGGTCTATGAAAA...GAAGAAGATGCTCGGAAAAGAATCCTGTGTCCTTTAGATCCAAAACACACAGTATATGAAGATCA
ACTAGCAAAGCATTTGAAAAAATGTAACTCAAGAGAGAAACCAAAACCTGATTTCTATATTCAAGATATTAATGCAGGCTT
AAGA

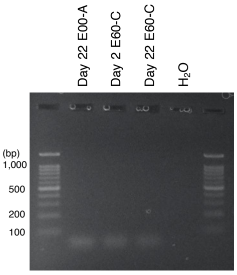

### Supplementary Fig. 18

#### RT–PCR gel images and Sanger sequencing validation of *de novo* fusion junctions detected in Day 2 E60 cells.

Raw RT–PCR gel images and, where available, the corresponding Sanger sequencing results are shown for selected *de novo* fusion junctions detected by Shin-RamDA-seq in Day 2 E60 cells, including those presented in Fig. 4e. Schematics show the exon structures (coloured boxes), primer positions (arrows) and expected amplicon sizes for each fusion junction. Electropherograms show the sequences spanning the fusion junctions, with dotted lines indicating the junction positions. In the displayed sequences, wavy underlines indicate primer-binding sites, and grey-shaded ellipses mark the fusion junction sites. The RT–PCR gel images show the indicated Day 22 E00, Day 2 E60 and Day 22 E60 samples, together with water as a no-template control ($H_2O$). A complete list of the fusion junctions examined, together with the outcomes of RT–PCR amplification and Sanger sequencing validation, is provided in Supplementary Table 2.

### Supplementary Fig. 19

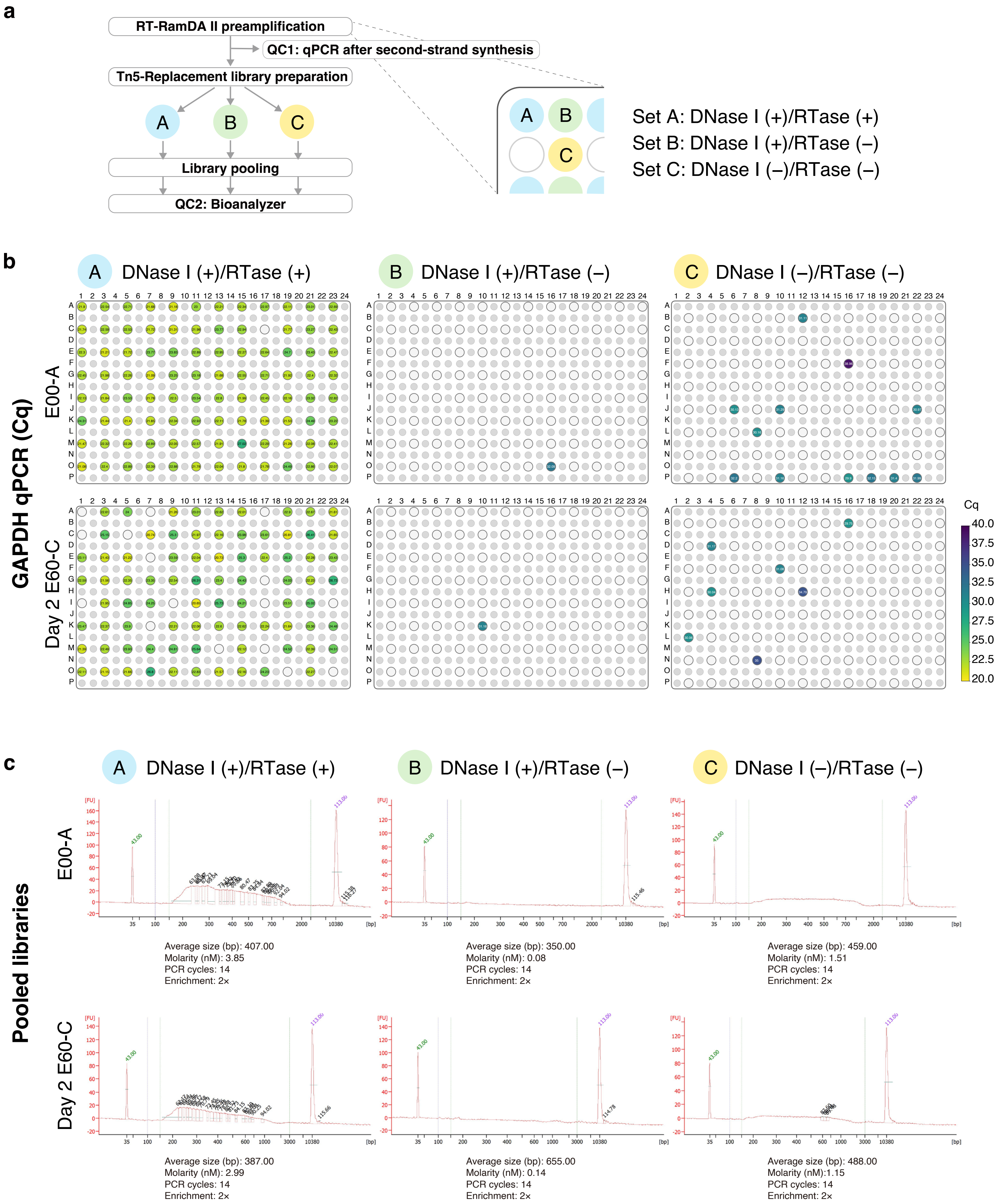

### Supplementary Fig. 19

#### Evaluation of genomic DNA carryover during Shin-RamDA-seq library preparation.

**a** Experimental design for evaluating genomic DNA carryover during Shin-RamDA-seq library preparation. Single K562 E00 and Day 2 E60-C cells were sorted into cell-lysis plates and processed as three sets occupying different well positions within the same plate: the standard condition containing DNase I and reverse transcriptase [set A, DNase I (+)/RTase (+)]; a reverse transcriptase-negative condition containing DNase I [set B, DNase I (+)/RTase (–)]; and a condition lacking both DNase I and reverse transcriptase [set C, DNase I (–)/RTase (–)]. Sets A, B and C contained 96, 95 and 95 analysed wells, respectively. Wells O24, P23 and P24, reserved for positive controls, were excluded from the analysis. QC1 was performed by qPCR after RT-RamDA II and second-strand cDNA synthesis. The samples were subsequently subjected to Tn5-Replacement library preparation, pooled separately by sample and experimental set, and analysed using a Bioanalyzer as QC2. **b** Plate maps showing the *GAPDH* qPCR results obtained at QC1 for E00 and Day 2 E60-C cells under sets A–C. The *GAPDH* primers were designed within a single exon and therefore detect both cDNA and genomic DNA. Colours indicate the Cq value for each analysed well according to the colour scale shown. Greyed-out wells were not included in the analysis. Set B, in which genomic DNA was digested by DNase I and reverse transcriptase was omitted, showed almost no positive qPCR signals. By contrast, positive signals were detected in a subset of set C wells, in which both DNase I and reverse transcriptase were omitted, consistent with the detection of residual genomic DNA. **c** Bioanalyzer electropherograms of the pooled Tn5-

Replacement libraries obtained at QC2 from E00 and Day 2 E60-C cells under sets A–C. No appreciable library products were detected in set B, whereas low levels of library products were detected in set C, indicating that residual genomic DNA can contribute to library generation when DNase I digestion is omitted. Together, the QC1 and QC2 results indicate that the genomic DNA digestion step effectively minimizes genomic DNA carryover into Shin-RamDA-seq libraries. The average library size, molarity, number of PCR cycles and sample dilution used for each analysis are indicated below the corresponding electropherogram.

### Supplementary Fig. 20

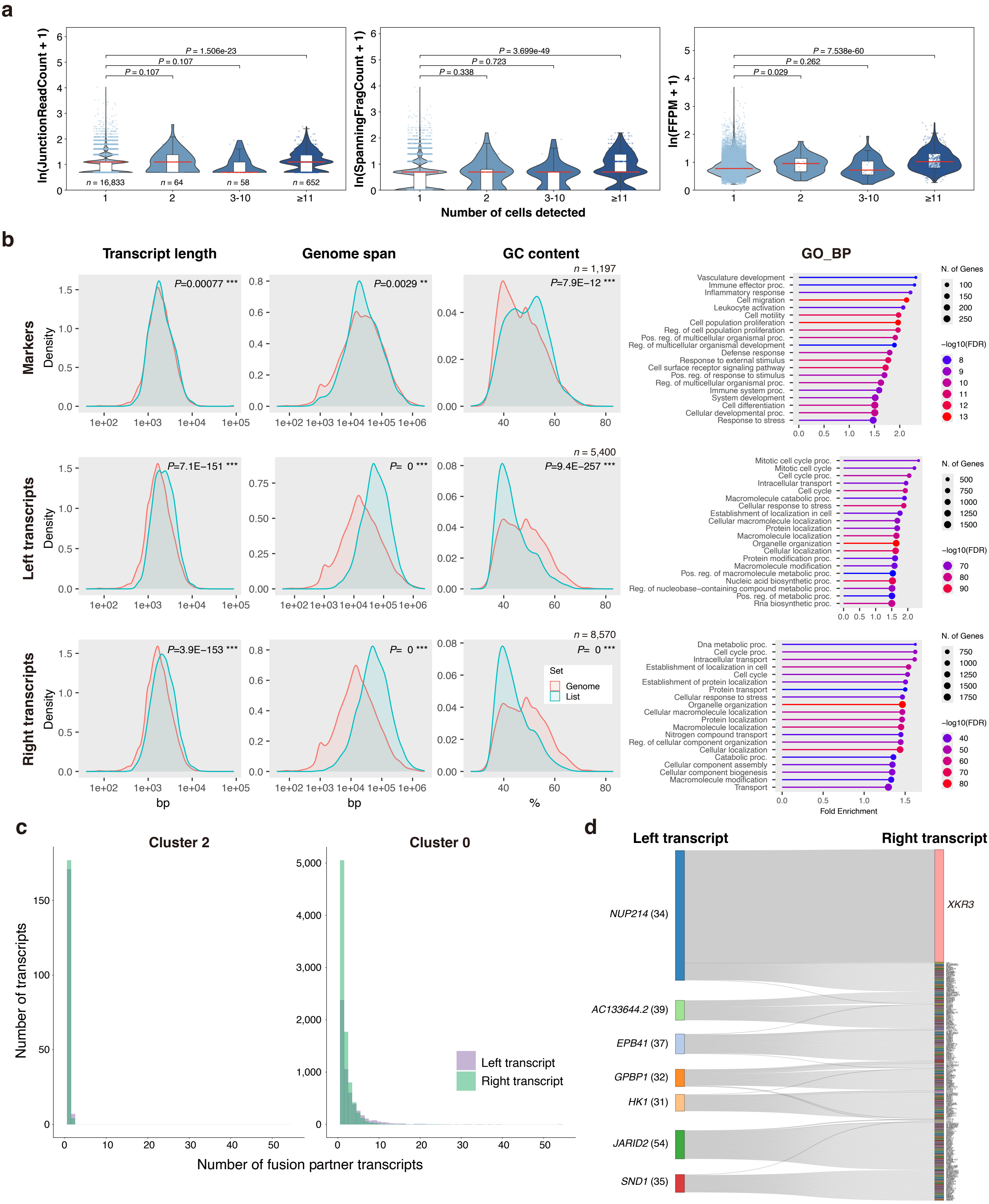

### Supplementary Fig. 20

#### Characteristics of fusion transcripts in cluster 0 detected by STAR-Fusion.

**a** STAR-Fusion read support and expression estimates for fusion junctions detected in cluster 0, grouped according to the number of cells in which each junction was detected: 1, 2, 3–10 or ≥11 cells. Plots show log-transformed junction read counts [ln(JunctionReadCount + 1)], spanning fragment counts [ln(SpanningFragCount + 1)] and fusion fragments per million total reads [ln(FFPM + 1)]. Each point represents a fusion-junction record, and red horizontal lines indicate medians. The numbers below the distributions indicate the numbers of observations in each bin. The ≥11-cell bin comprised five known fusion transcripts: *NUP214–XKR3*, *BCR–ABL1*, *KANSL1–ARL17A*, *BAG6–SLC44A4* and *MGA–ASS1*. The 1-cell bin was compared separately with each of the other bins using two-sided Mann–Whitney $U$ tests. For each read-support or expression metric, $P$ values were adjusted across the three pairwise comparisons using the BH method. $P$ values are shown. **b** Characteristics and functional enrichment of marker genes and the left and right partner transcripts of fusion junctions detected in cluster 0. Density plots show transcript length, genomic span and GC content. Genes included in each analysed list are shown in blue, and the remaining genes in the reference genome are shown in red. $P$ values were calculated using two-sided Student’s $t$-tests. The right panels show Gene Ontology biological process terms identified by ShinyGO. Dot size indicates the number of genes, dot colour indicates –log10(FDR), and the horizontal axis indicates fold enrichment. **c** Distributions of the numbers of fusion partner transcripts in clusters 2 and 0. Left and right partner transcripts are shown separately. The cluster 0 panel covers the full range of partner counts corresponding to the data shown in Fig. 4f. **d** Sankey diagram showing left partner transcripts associated with more than 30 right partner transcripts in cluster 0. The number of partner transcripts is indicated in parentheses after each left transcript. Grey link widths represent the numbers of cells in which the corresponding fusion junctions were detected.

### Supplementary Fig. 21

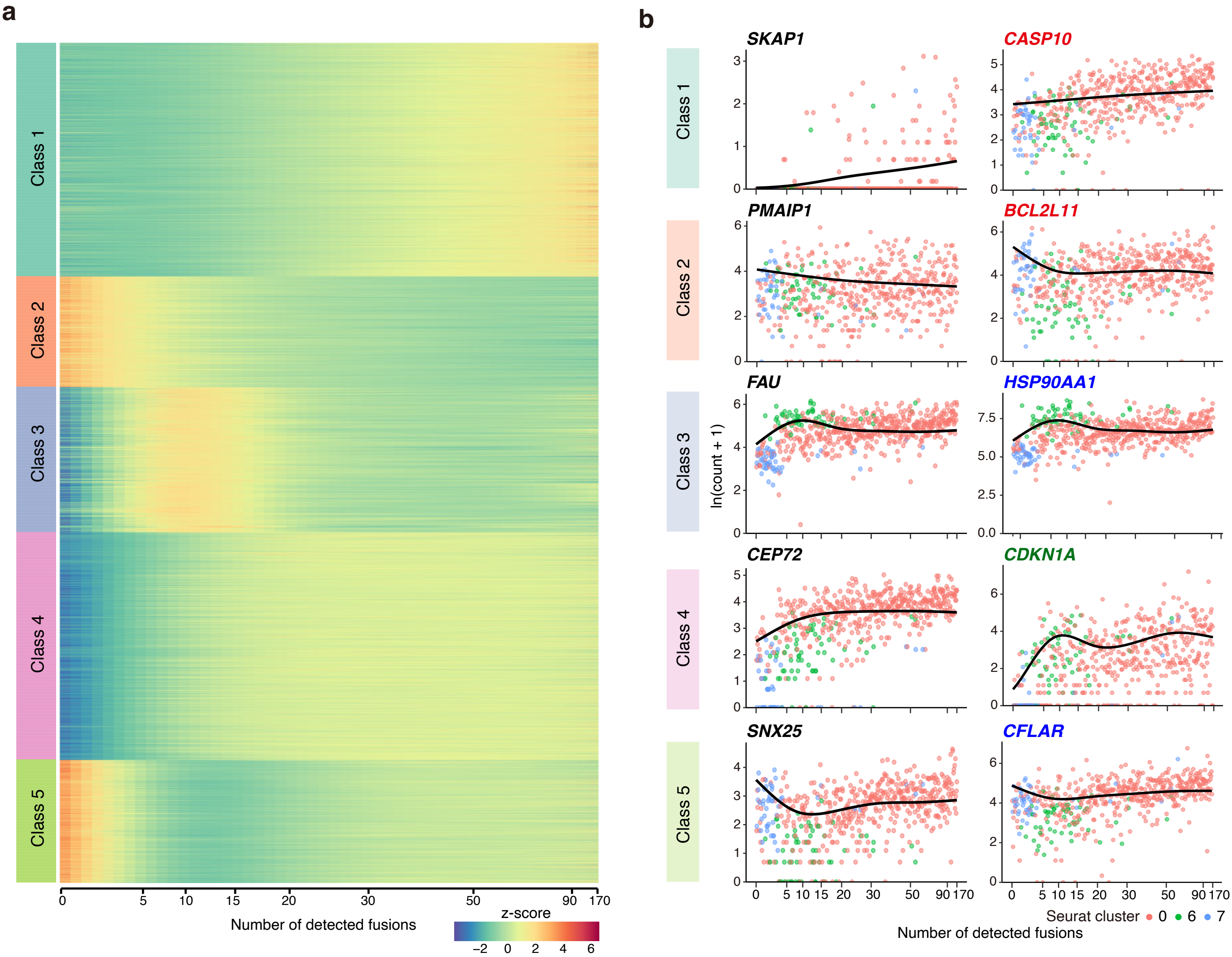

### Supplementary Fig. 21

#### Gene expression dynamics associated with the number of detected fusions.

**a** Expanded gene-level representation of the five expression patterns summarized in Fig. 4h. The heatmap shows standardized expression profiles fitted along ranks of detected fusion counts using Slingshot-derived lineage weights. Genes were classified into five patterns and ordered within each class according to their fitted profiles. Columns represent the number of detected fusions, and colours indicate gene-wise standardized fitted expression values (z-scores). **b** Representative genes from the five expression classes shown in (**a**) and Fig. 4h. Representative genes were selected based on their inclusion in the g:Profiler driver terms enriched in the corresponding classes. Points indicate expression in individual cells and are coloured by Seurat cluster assignment: cluster 0, salmon; cluster 6, green; and cluster 7, blue. Black lines indicate expression profiles fitted along ranks of detected fusion counts using Slingshot-derived lineage weights. Expression is shown as $\ln(\text{count} + 1)$, and the horizontal axis indicates the number of detected fusions. Gene-label colours indicate the functional classification of cell death and survival regulators defined in Fig. 4h: red, pro-death; blue, pro-survival/anti-death; orange, context-dependent; and green, predominantly associated with cell-cycle arrest. Gene names shown in black were not assigned to these categories.

### Supplementary Fig. 22

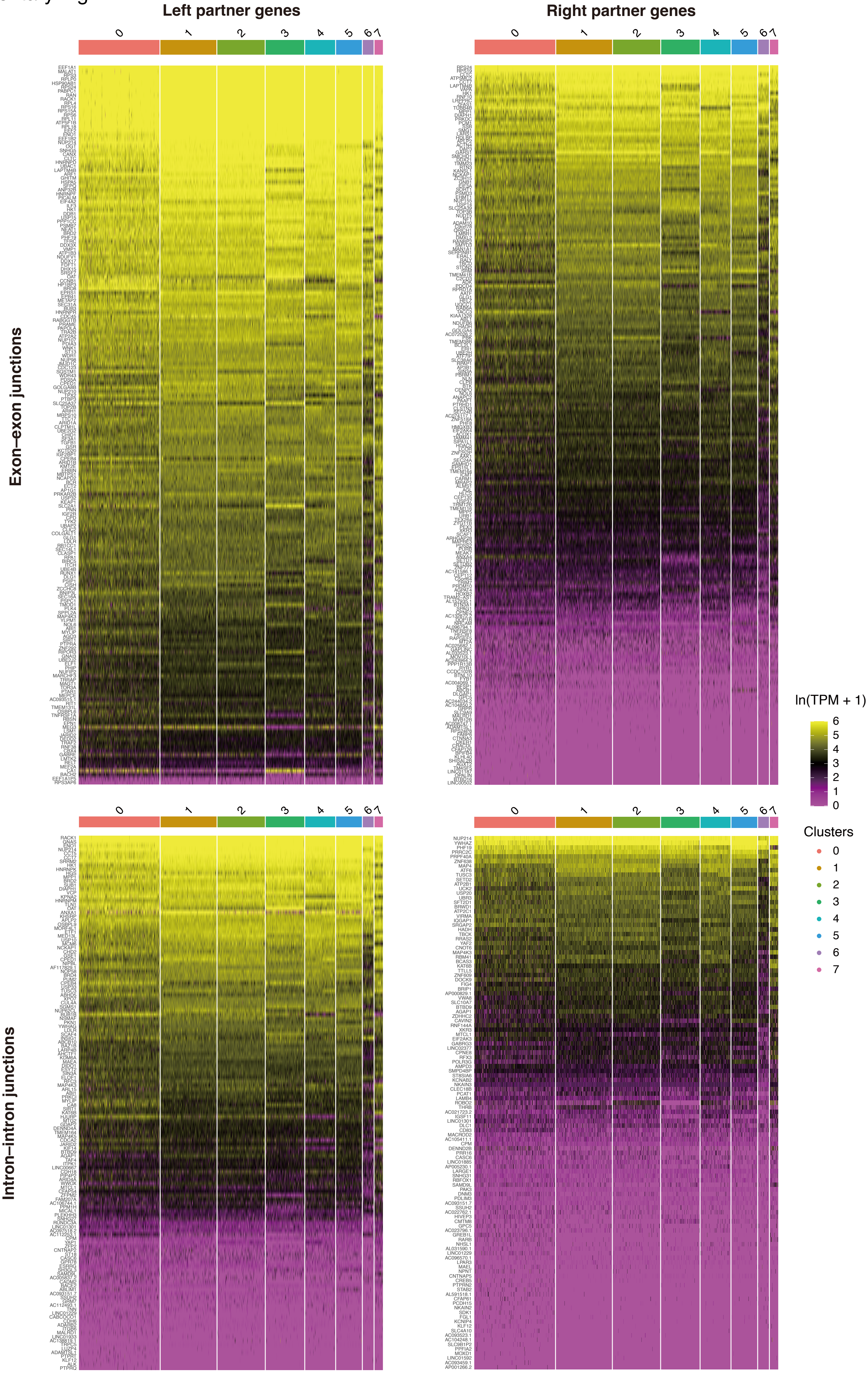

### Supplementary Fig. 22

#### Expression of genes at the left and right fusion-partner loci

Heatmaps showing the expression of genes at the left and right fusion-partner loci identified by Dr. Disco. Exon–exon and intron–intron junctions are shown in the upper and lower panels, respectively. Rows represent fusion-partner genes, and columns represent individual cells grouped by Seurat cluster. Within each heatmap, genes were ordered by their mean expression across all cells, with highly expressed genes shown at the top. Purple indicates putatively inactive loci with zero expression, whereas yellow indicates highly expressed loci. Putatively inactive loci appeared more prevalent among genes associated with intron–intron junctions than among those associated with exon–exon junctions and were also more prevalent for right partner genes than for left partner genes.

### Supplementary Fig. 23

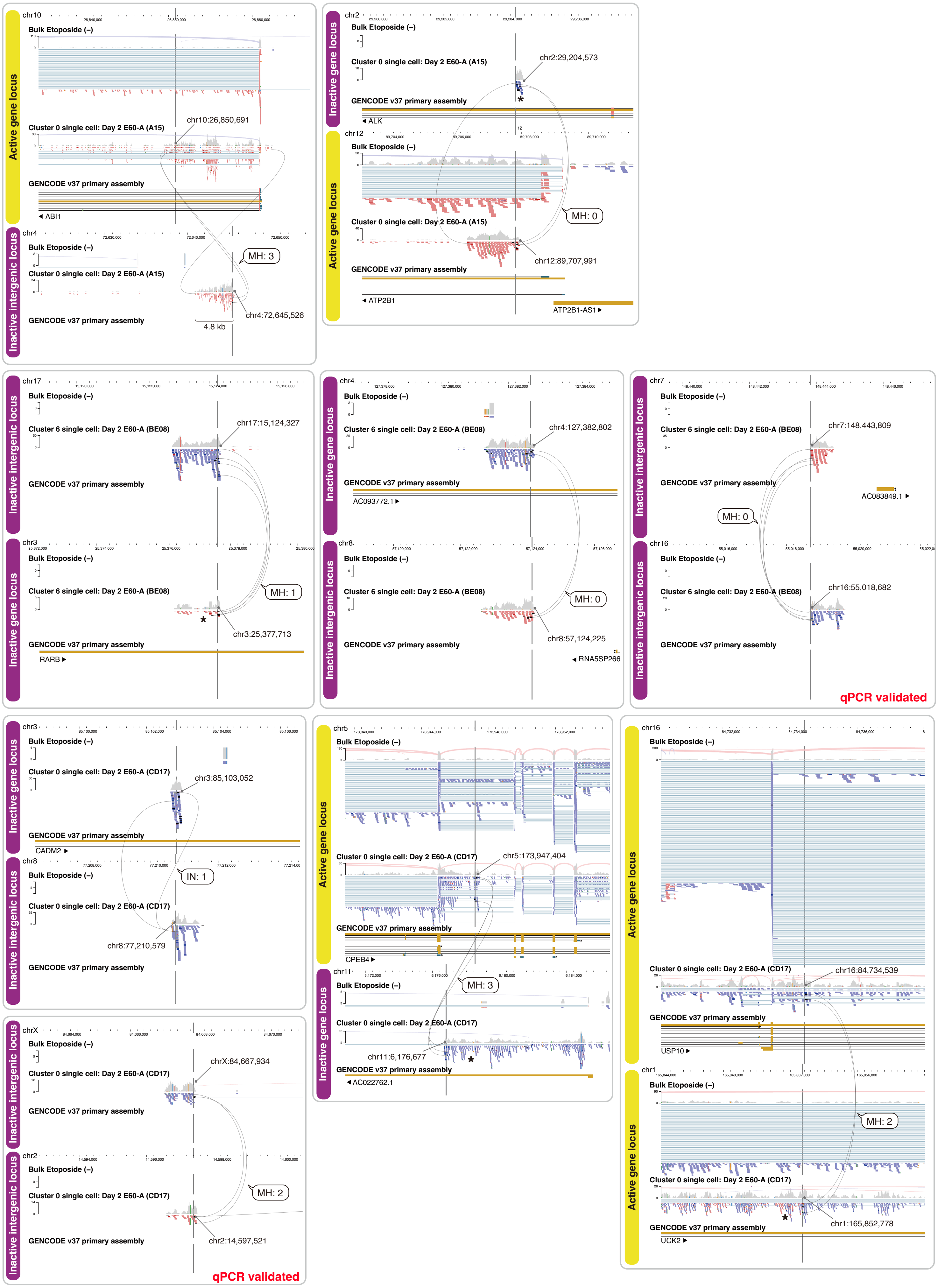

### Supplementary Fig. 23

#### Read mappings of fusion-specific transcripts at breakpoint loci identified by Dr. Disco in intronic and intergenic regions.

Read mappings of fusion-specific transcripts at intronic and intergenic regions were visualized via the breakpoint split view in JBrowse 2. For each breakpoint, the upper track shows untreated bulk total RNA-seq data, whereas the lower track shows data from the indicated Day 2 E60 single cell. Arcs connect split or paired-read mappings at the breakpoint. Blue and red reads indicate the forward and reverse strands, respectively. Arrowheads adjacent to gene names indicate the direction of transcription. Yellow and purple side labels indicate active gene loci and inactive or intergenic loci, respectively. Numbers following “MH” and “IN” indicate MH and insertion lengths in base pairs, respectively, and asterisks indicate ectopic antisense transcription. The chr7:148,443,809–chr16:55,018,682 and chrX:84,667,934–chr2:14,597,521 junctions, labelled “qPCR validated” in red, were redetected by qPCR using second-strand cDNA from the corresponding Shin-RamDA-seq plates (Supplementary Fig. 30b).

Supplementary Fig. 24

**a**

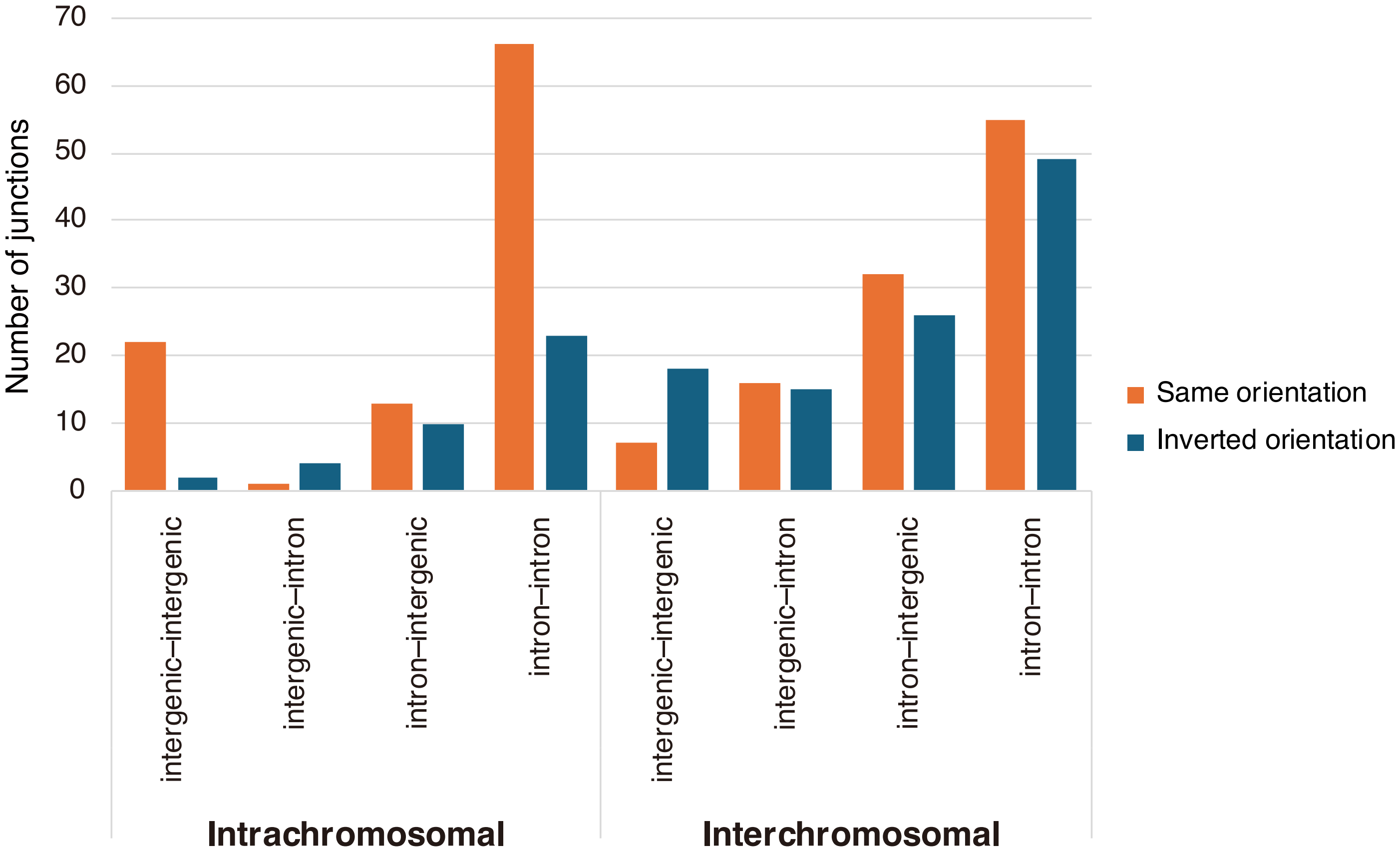


**b**

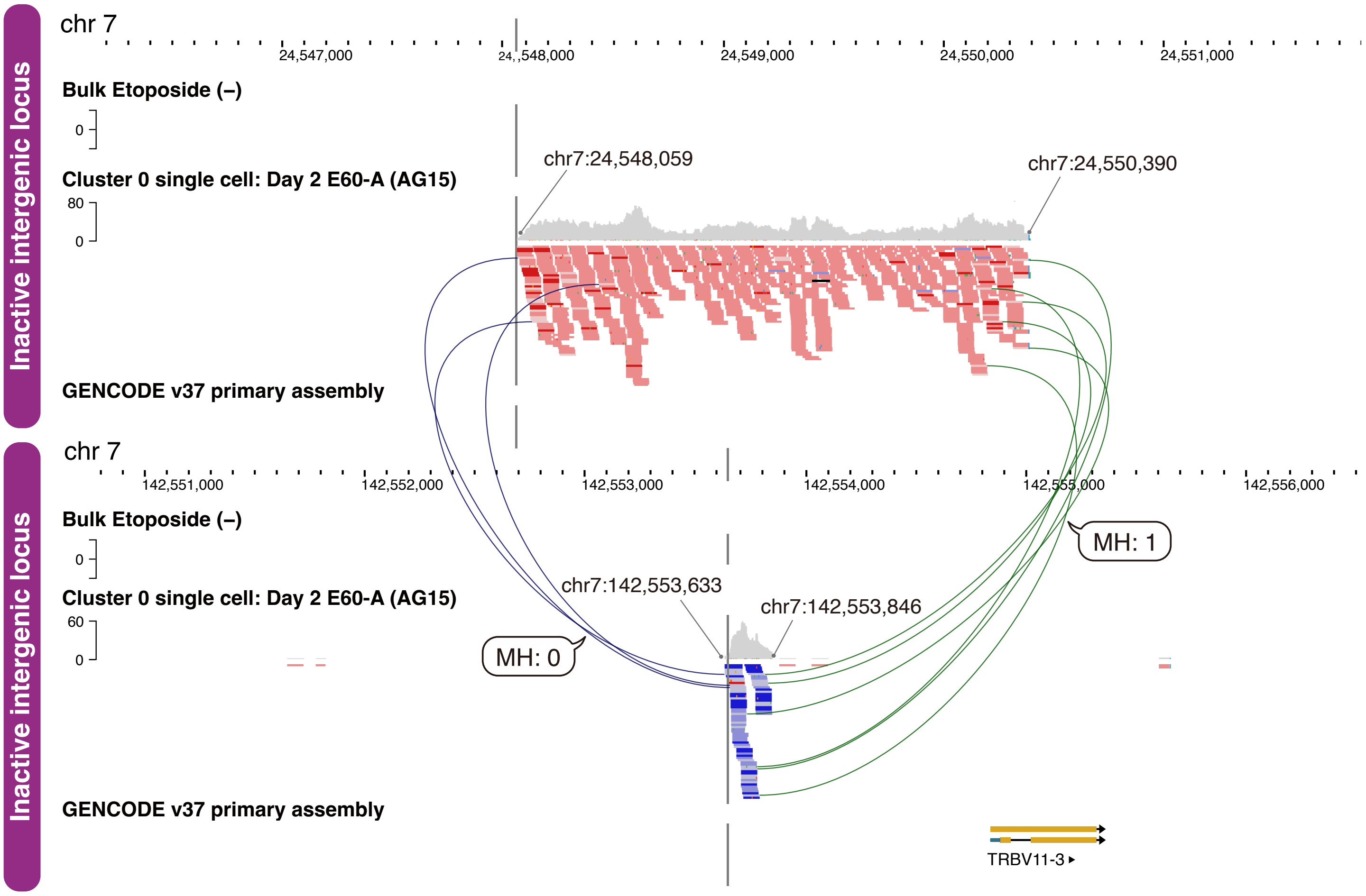

### Supplementary Fig. 24

#### Detection of inverted junctions and a candidate circular transcript.

**a** Numbers of same-orientation and inverted-orientation junctions in the intergenic–intergenic, intergenic–intron, intron–intergenic and intron–intron categories. To minimize potential confounding by *de novo* splice sites, intrachromosomal junctions occurring within the same locus or between loci separated by less than 10 kb were excluded. Of the 141 intrachromosomal junctions, 134 were detected in etoposide-treated cells. All 218 interchromosomal junctions were detected exclusively in etoposide-treated cells. Inverted-orientation junctions accounted for a higher proportion of interchromosomal junctions than of intrachromosomal junctions. **b** JBrowse 2 visualization of a candidate circular transcript inferred from two intrachromosomal junctions detected in a Day 2 E60 cluster 0 cell. The inferred circular transcript had a total length of 2,545 bp. The junction between chr7:24,548,059 and chr7:142,553,633 had an MH length of 0 bp, whereas the junction between chr7:24,550,390 and chr7:142,553,846 had an MH length of 1 bp. Arcs connect split or paired-read mappings supporting the junctions. Blue and red reads indicate the forward and reverse strands, respectively.

### Supplementary Fig. 25

**a**

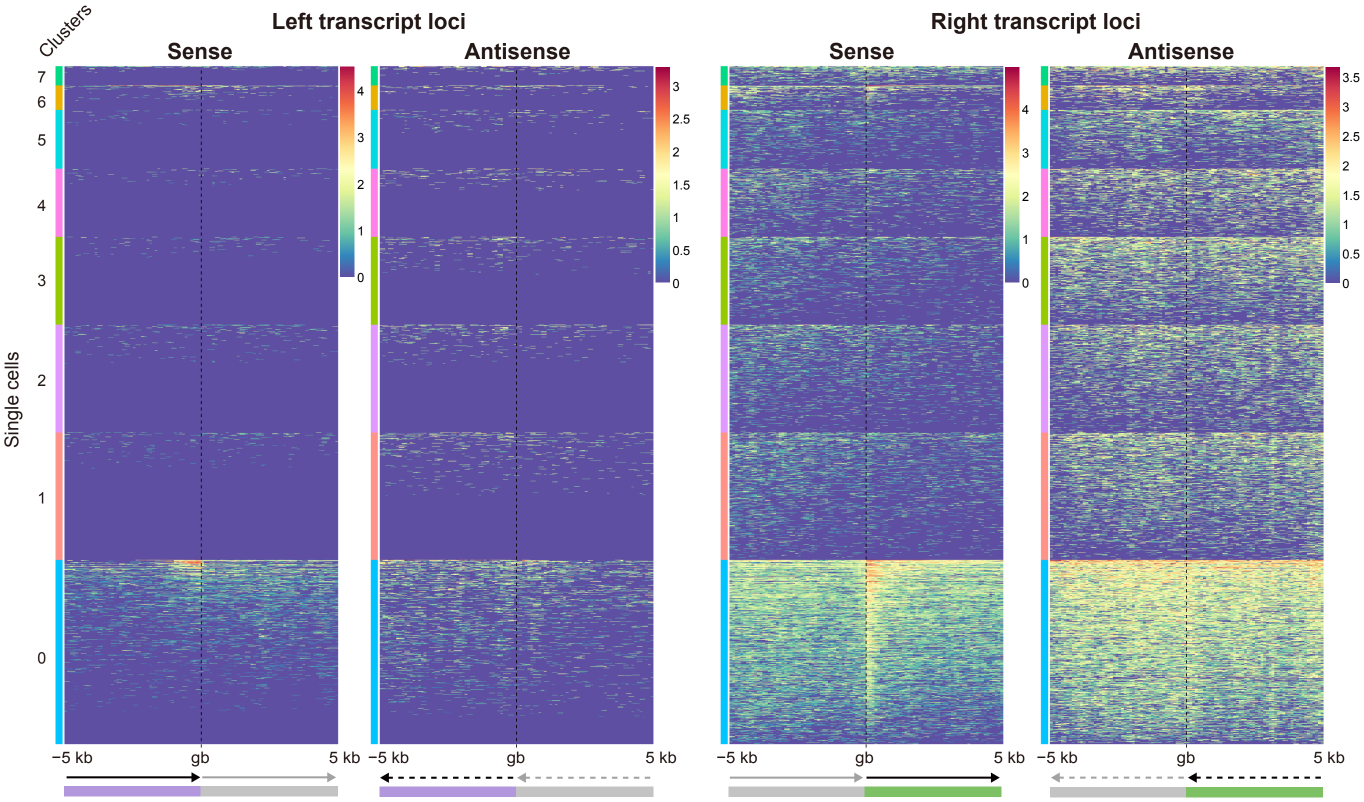


**b**

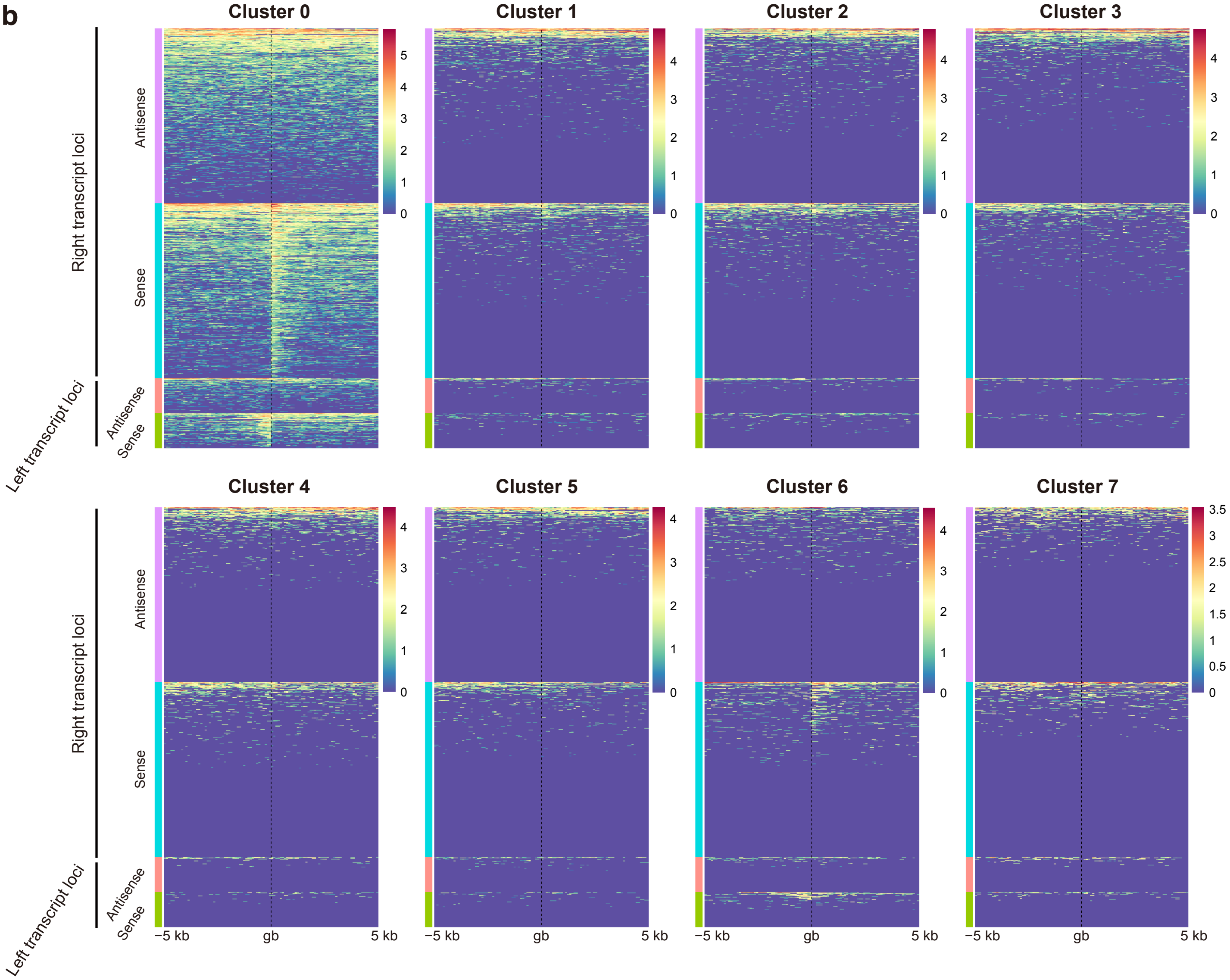

### Supplementary Fig. 25

#### Read coverage surrounding candidate intergenic breakpoints inferred from RNA-seq.

**a** Heatmaps showing mapped-read coverage within 5 kb upstream and downstream of intergenic candidate genomic breakpoints, aggregated across all breakpoints for each individual cell. Cells are grouped by Seurat cluster, as indicated by the coloured side bars. Left and right transcript loci are shown separately for the sense and antisense strands. Central dotted lines indicate the candidate genomic breakpoints (gb). The coloured bars below the heatmaps represent the left (purple) and right (green) transcript loci, whereas grey bars represent the corresponding unfused genomic regions. Solid and dashed arrows indicate the directions of sense and antisense transcription, respectively.

**b** Heatmaps showing mapped-read coverage within 5 kb upstream and downstream of each intergenic candidate genomic breakpoint, aggregated across all cells within each Seurat cluster. Rows represent individual candidate genomic breakpoints and are grouped according to the left or right transcript locus and the sense or antisense strand, as indicated by the coloured side bars. Central dotted lines indicate the candidate genomic breakpoints. **a, b** Colours indicate the natural-log-transformed mapped-read counts according to the scale shown for each heatmap. The same dataset is shown in Fig. 5f.

### Supplementary Fig. 26

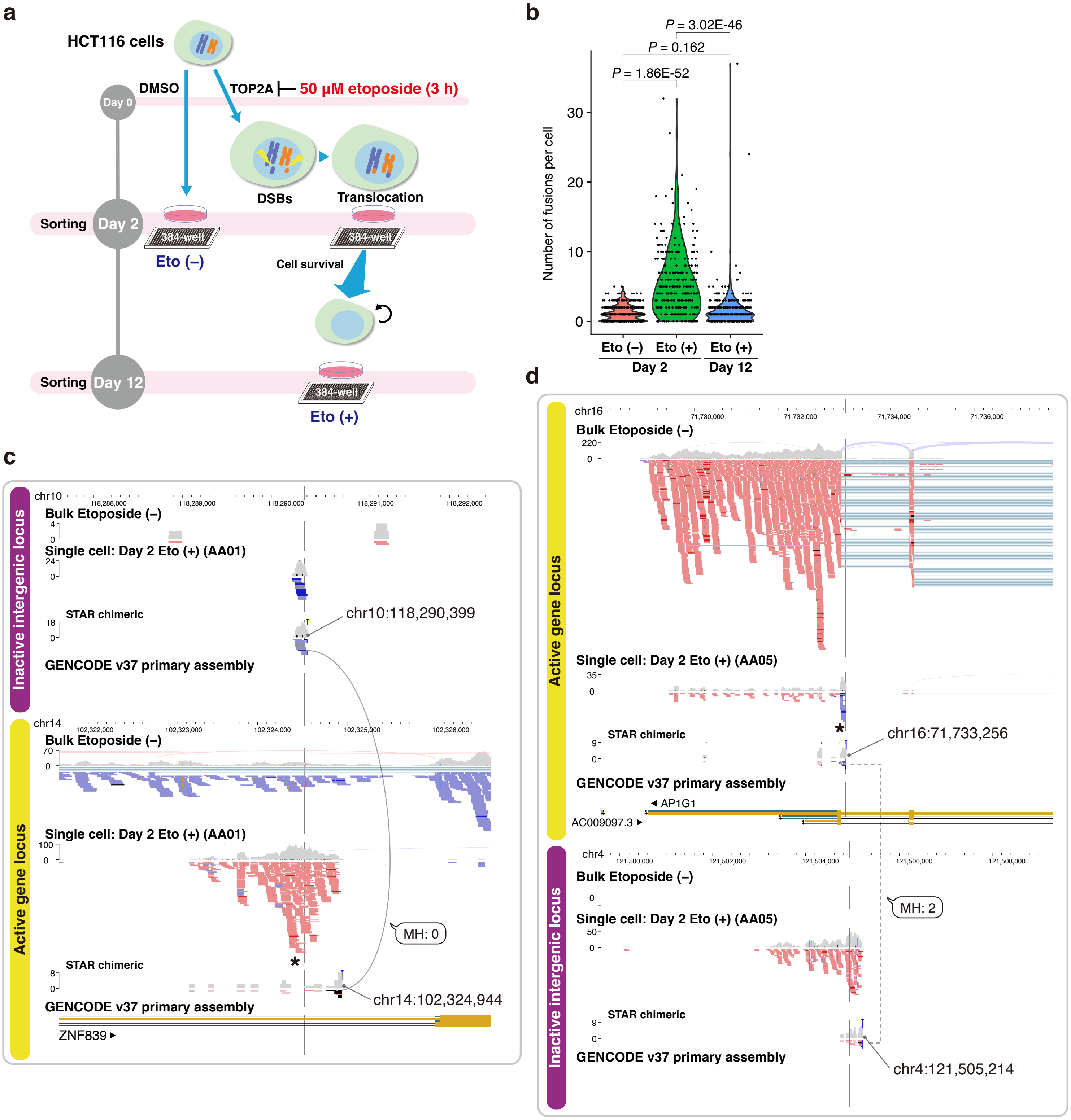

### Supplementary Fig. 26

#### Detection of etoposide-induced fusion transcripts in HCT116 cells.

**a** Experimental design for *de novo* fusion transcript detection in HCT116 cells. Cells were treated with 50 µM etoposide for 3 hours to induce DSBs[Eto (+)], whereas control cells were treated with DMSO [Eto (–)]. Cells were collected and cryopreserved 2 days after DMSO or etoposide treatment and 12 days after etoposide treatment. Single cells were sorted into 384-well plates and analysed using Shin-RamDA-seq with 111-cycle paired-end sequencing. **b** Numbers of fusion transcripts detected per cell using STAR-Fusion in Day 2 Eto (–) ($n = 366$), Day 2 Eto (+) ($n = 301$) and Day 12 Eto (+) ($n = 371$) cells. Points represent individual cells. Differences among conditions were assessed using pairwise two-sided Mann–Whitney $U$ tests. $P$ values were adjusted across the three pairwise comparisons using the BH method. The number of fusion transcripts was higher in Day 2 Eto (+) cells than in Day 2 Eto (–) cells, whereas the number in Day 12 Eto (+) cells did not differ significantly from that in Day 2 Eto (–) cells. **c, d** Read mappings of fusion-specific transcripts at breakpoint loci identified by Dr. Disco in intronic and intergenic regions, visualized using the breakpoint split view in JBrowse 2. For each breakpoint, the upper track shows untreated bulk total RNA-seq data, whereas the lower tracks show data from the indicated Day 2 Eto (+) single cell. Blue and red reads indicate the forward and reverse strands, respectively. Arrowheads adjacent to gene names indicate the direction of transcription. Yellow and purple side labels indicate active gene loci and inactive intergenic loci, respectively. Numbers following “MH” indicate MH length in base pairs, and asterisks indicate ectopic antisense transcription. As in K562 cells, junction-spanning transcripts were detected at loci with little or no signal in untreated bulk RNA-seq. **c** STAR chimeric BAM files from the same single cell were used to visualize arcs connecting split or paired-read mappings in JBrowse 2; the other tracks were generated from HISAT2 BAM files. **d** Arcs were not displayed from the STAR chimeric BAM files, although split-read mappings at both breakpoint loci were confirmed in JBrowse 2, as indicated by the dotted connectors.

### Supplementary Fig. 27

**a**

**Conditional logistic regression of sequence features at K562 DSB candidate sites**

| Sequence feature | Presence | | | | | | Element count | | | | | |
|---|---|---|---|---|---|---|---|---|---|---|---|---|
| | **±5-kb region** | | | **±500-bp region** | | | **±5-kb region** | | | **±500-bp region** | | |
| | OR | $P$ | Holm $P$ | OR | $P$ | Holm $P$ | OR | $P$ | Holm $P$ | OR | $P$ | Holm $P$ |
| **G-quadruplex** | 0.924 | 0.703 | 1 | 0.689 | 0.034 | 0.376 | 1.01 | 0.438 | 1 | 0.767 | 0.016 | 0.207 |
| **Z-DNA** | 0.885 | 0.398 | 1 | 0.636 | 0.06 | 0.596 | 0.959 | 0.279 | 1 | 0.685 | 0.021 | 0.246 |
| **Cruciform** | 0.985 | 0.921 | 1 | 1.08 | 0.817 | 1 | 1.03 | 0.74 | 1 | 1.01 | 0.971 | 1 |
| **Slipped DNA** | 1.08 | 0.679 | 1 | 0.888 | 0.531 | 1 | 1.05 | 0.151 | 1 | 1.1 | 0.407 | 1 |
| **LINE** | 1.24 | 0.644 | 1 | 0.633 | 0.001 | 0.013 | 0.981 | 0.364 | 1 | 0.875 | 0.077 | 0.766 |
| **SINE** | 0.928 | 0.846 | 1 | 0.926 | 0.605 | 1 | 0.997 | 0.914 | 1 | 0.876 | 0.133 | 1 |
| **LTR** | 1.41 | 0.095 | 1 | 1.49 | 0.0097 | 0.117 | 1.05 | 0.078 | 0.856 | 1.23 | 0.021 | 0.246 |
| **DNA** | 0.903 | 0.498 | 1 | 1.05 | 0.801 | 1 | 0.974 | 0.479 | 1 | 0.99 | 0.945 | 1 |
| **Simple repeat** | 1.23 | 0.301 | 1 | 0.96 | 0.804 | 1 | 1.07 | 0.054 | 0.648 | 0.988 | 0.919 | 1 |
| **Low complexity** | 1.25 | 0.159 | 1 | 0.937 | 0.857 | 1 | 1.14 | 0.191 | 1 | 0.903 | 0.77 | 1 |
| **Satellite** | NE | 0.083 | 0.994 | NE | 0.368 | 1 | 0.772 | 0.561 | 1 | NE | 0.368 | 1 |
| **SVA** | 0.572 | 0.296 | 1 | 2 | 0.627 | 1 | 0.563 | 0.255 | 1 | 2 | 0.627 | 1 |
| **CpG island** | 2.11 | 0.021 | 0.272 | 1.17 | 0.777 | 1 | 1.58 | 0.035 | 0.453 | 0.928 | 0.875 | 1 |

**b**

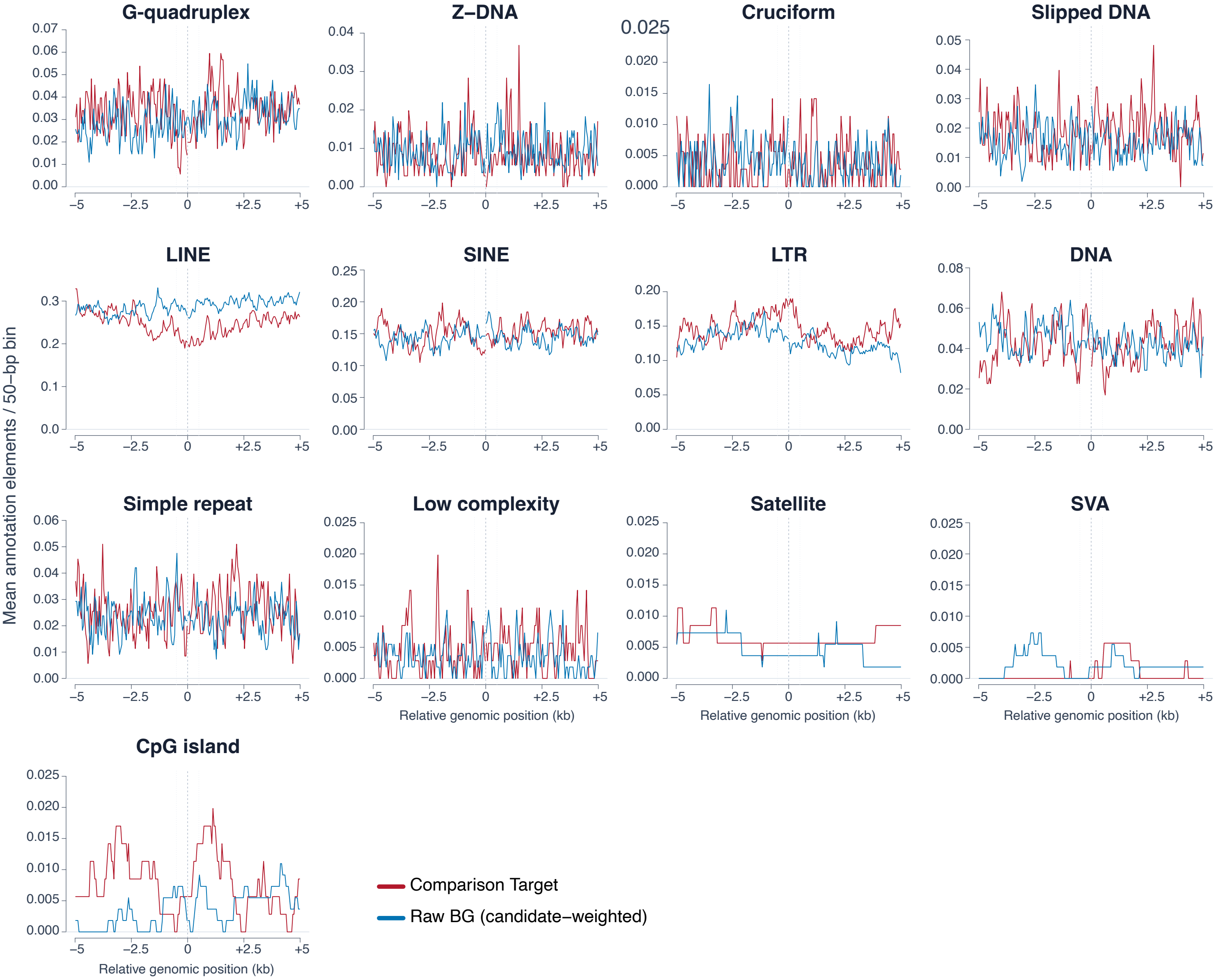

### Supplementary Fig. 27

#### Distribution of sequence features around *de novo* genomic breakpoint candidates.

Thirteen sequence features were evaluated at 353 *de novo* intergenic genomic breakpoint candidate sites (Targets) and nearby background regions (BGs). These comprised four putative non-B DNA-forming motifs (G-quadruplex, Z-DNA, cruciform and slipped DNA); eight RepeatMasker-derived categories [long interspersed nuclear elements (LINE), short interspersed nuclear elements (SINE), long terminal repeat retrotransposons (LTR), DNA transposons (DNA), simple repeats, low-complexity sequences, satellite repeats and SINE–VNTR–Alu (SVA) retrotransposons]; and CpG islands. VNTR, variable-number tandem repeat. **a** Conditional logistic regression analysis of feature presence and element count within the ±5-kb and ±500-bp regions centred on each breakpoint, excluding the central 1-bp anchor. OR, odds ratio; Holm $P$, Holm-adjusted $P$ value; NE, not estimable. **b** Position-resolved element-count profiles within ±5 kb of each breakpoint. The region was divided into 200 bins of 50 bp, excluding the central 1-bp anchor. Red and blue lines indicate Comparison Targets (353 sites) and raw candidate-weighted BGs (547 candidates), respectively. The vertical axis indicates the mean number of annotation elements per 50-bp bin.

### Supplementary Fig. 28

**a**

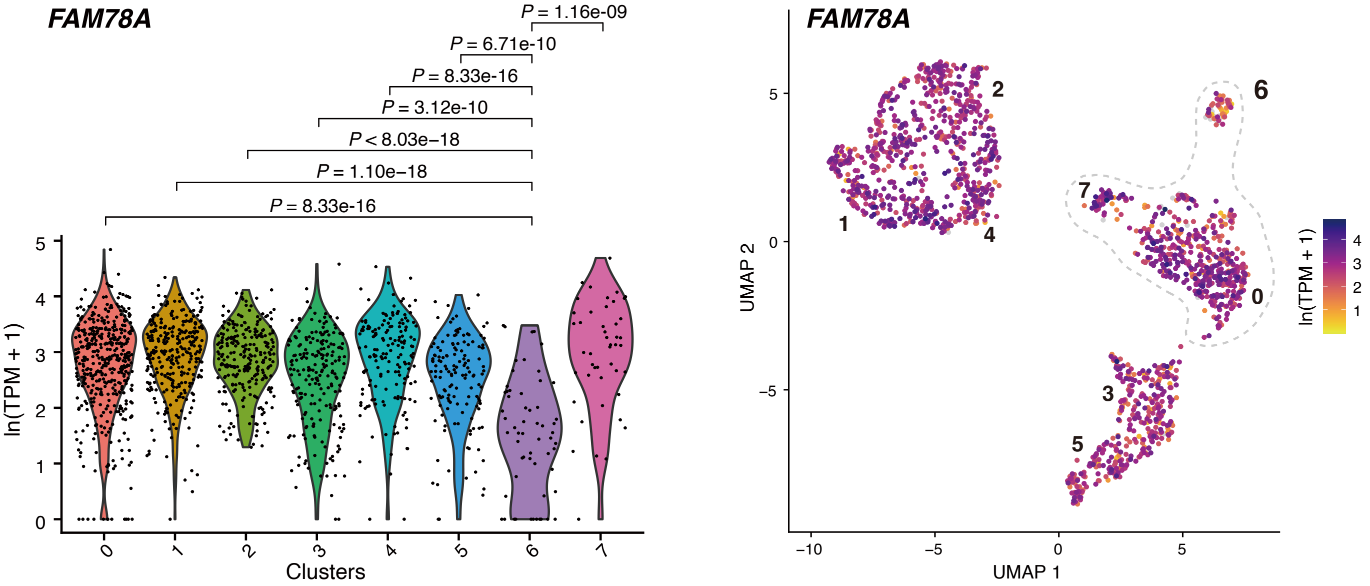


**b**

**chr10:124,868,084-125,175,587**
**A somatic deletion truncating *ZRANB1* and *CTBP2***

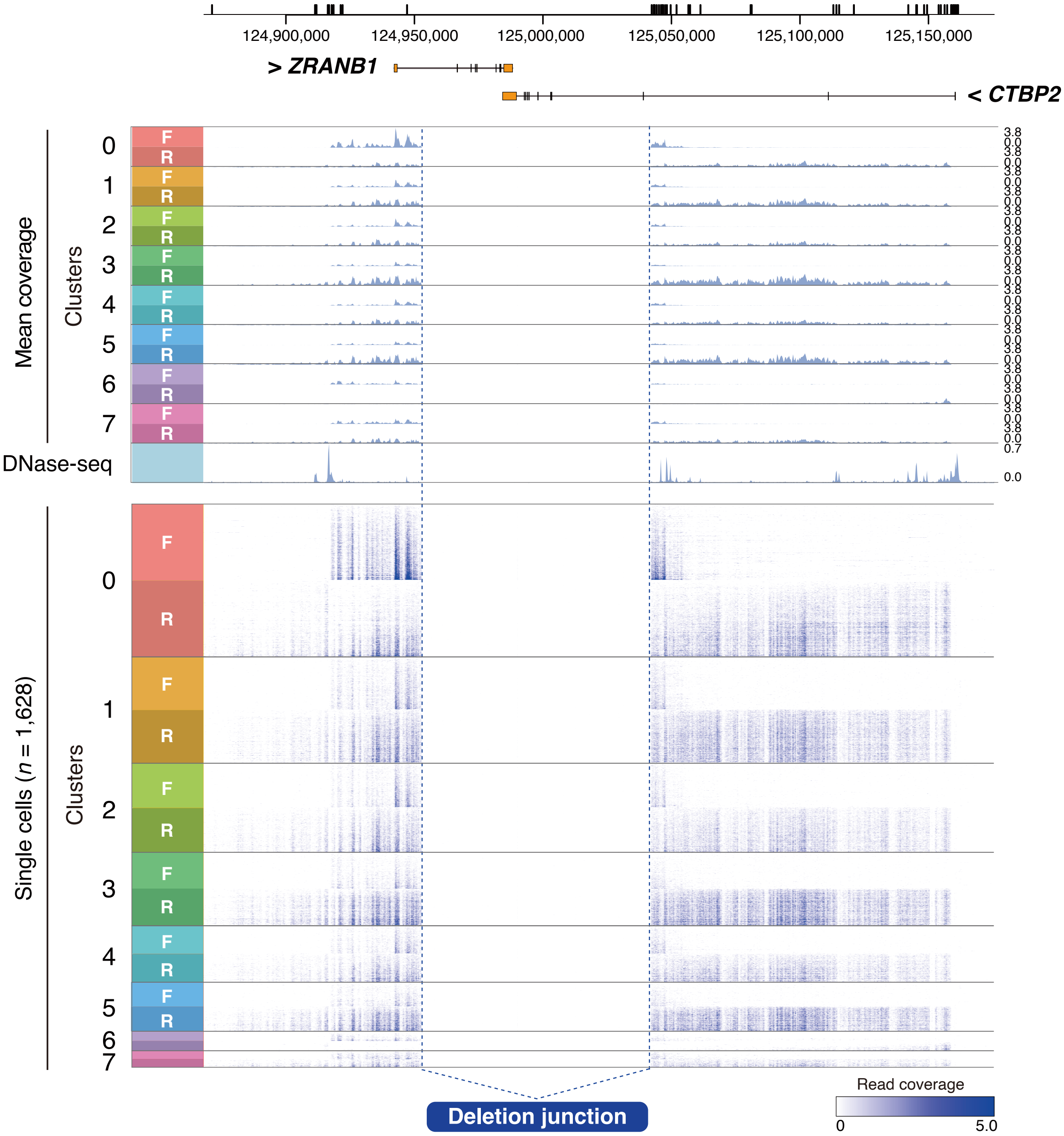

### Supplementary Fig. 28

#### Expression at a reported enhancer-hijacking locus and evidence for a known somatic deletion.

**a** Expression of *FAM78A*, a putative target of enhancer hijacking, across Seurat clusters. The violin plot shows ln(TPM+1)-transformed expression values, and the UMAP plot shows expression in individual cells. Cluster 6 was compared separately with each of the other clusters using two-sided Mann–Whitney $U$ tests. $P$ values were adjusted across the seven pairwise comparisons using the BH method. *FAM78A* expression was specifically reduced in cell death-associated cluster 6. The detected *FAM155A–GPC6* intron–intron junction overlapped a reported enhancer-hijacking region targeting *FAM78A*[26], and *FAM155A* and *FAM78A* were coordinately repressed in cluster 6. Both genes were also among the top ten genes essential for K562 cells in the Broad DepMap 23Q4 CRISPRi dataset[27]. These observations are consistent with transcriptional coordination among these loci but do not directly establish enhancer activity. **b** Millefy visualization of a previously reported somatic deletion truncating *ZRANB1* and *CTBP2* in K562 cells[28]. Forward-strand (F) and reverse-strand (R) coverage tracks are shown separately. The upper tracks show mean read coverage across cells within each Seurat cluster, together with DNase-seq data, whereas the lower tracks show read mappings in individual cells grouped by cluster. Although the deletion breakpoints were not detected by Dr. Disco, DNase-seq peaks near the transcription start sites of *ZRANB1* and *CTBP2* coincided with bidirectional transcription extending towards the deleted region. These transcriptional patterns did not correspond to the canonical exon structures of either gene and terminated abruptly at the deletion boundaries. Together with mate-paired reads spanning the deletion, these observations supported the presence of the deletion.

### Supplementary Fig. 29

**a**

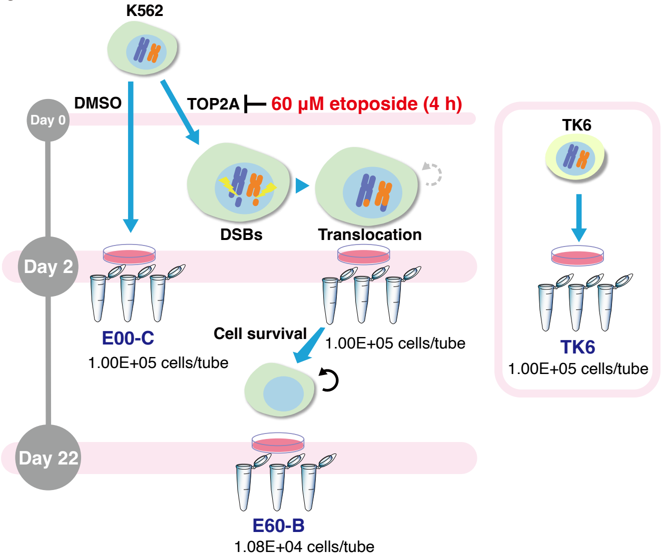


**b**

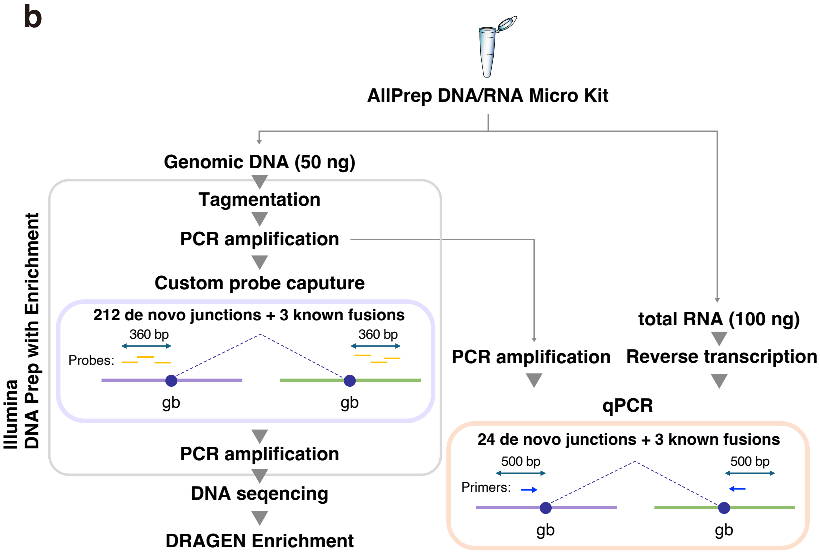


**c**

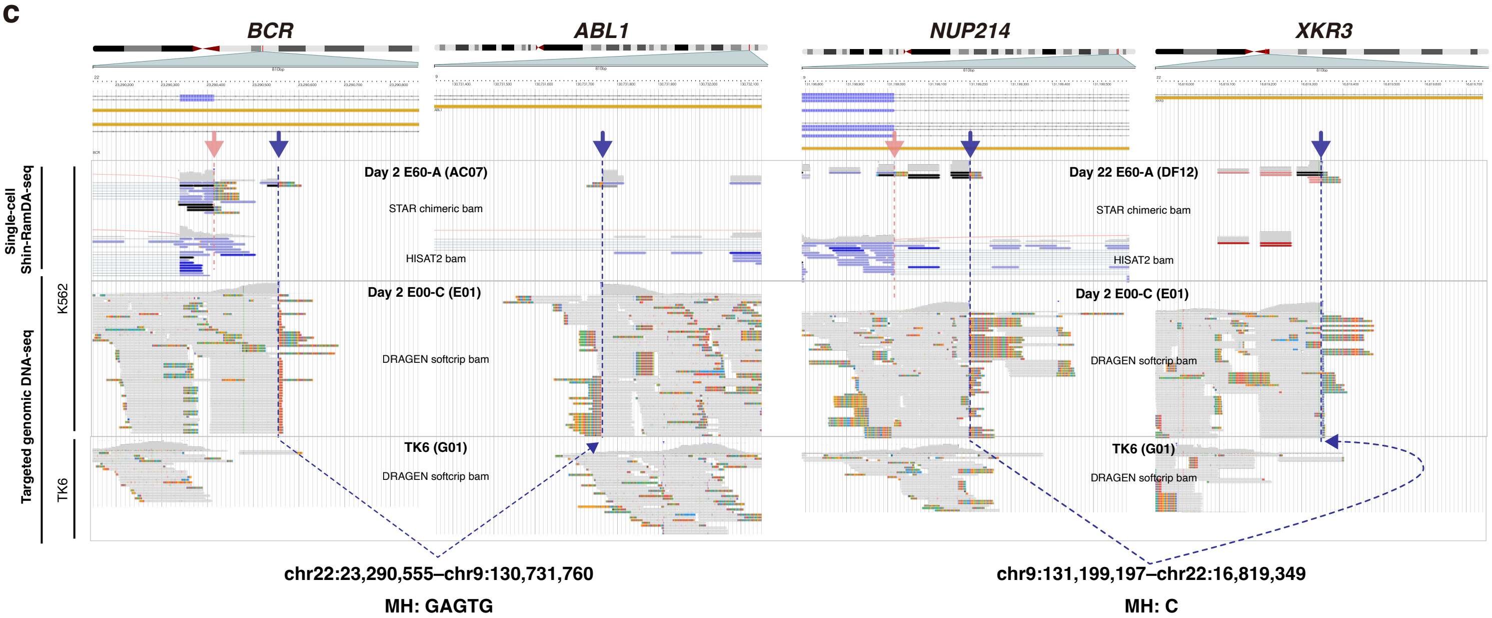


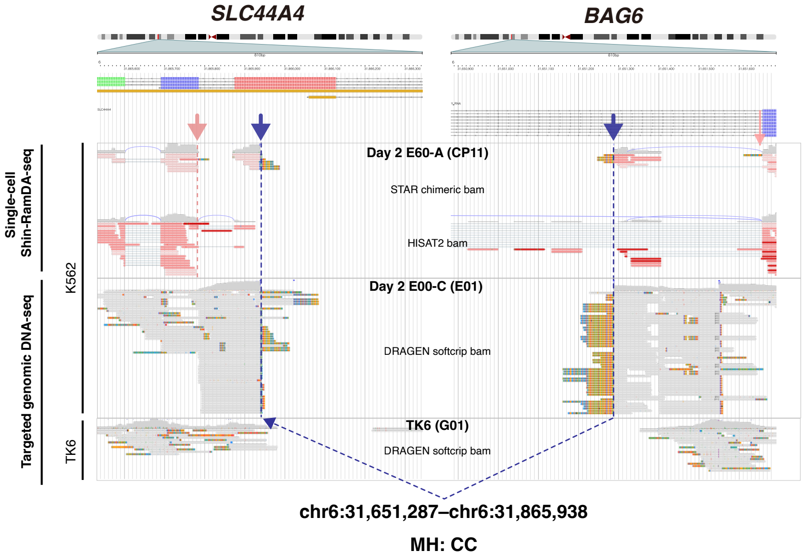


**d**

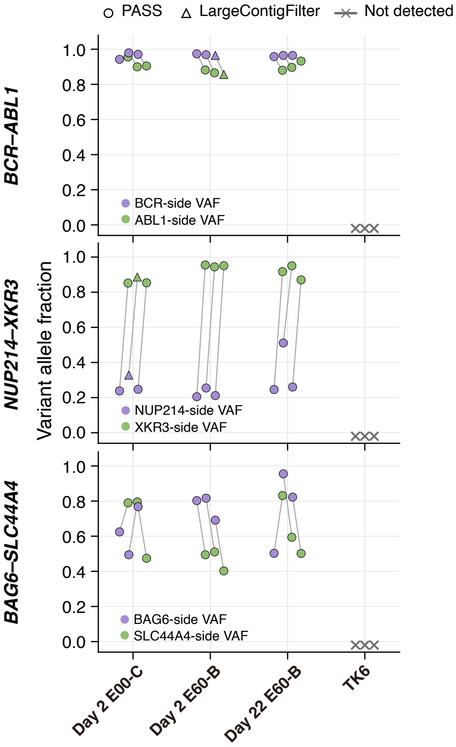

### Supplementary Fig. 29

#### Targeted DNA sequencing of known genomic junctions and *de novo* junction candidates identified by Shin-RamDA-seq.

**a** Experimental design and sample preparation. Cryopreserved K562 cells from separate parallel culture dishes, E00-C and E60-B, were used for validation. E60-B cells were collected on Days 2 and 22 after treatment with 60 µM etoposide for 4h. Cells from each dish were distributed into three tubes before cell lysis and simultaneous DNA/RNA purification; thus, the tubes contained distinct cell aliquots from the same dish rather than aliquots of identical purified DNA and RNA. E60-B was distinct from the E60-A and E60-C cultures analysed by Shin-RamDA-seq. TK6 cells were processed in parallel as a negative control. **b** Workflow for targeted genomic DNA sequencing and qPCR validation. Custom probe capture targeted 212 *de novo* junctions detected by Dr. Disco and three known fusion junctions. Genomic DNA and reverse-transcribed total RNA were also analysed by breakpoint-spanning qPCR for 24 selected *de novo* junctions and the three known fusion junctions. *GAPDH* was used as a positive control. gb, genomic breakpoint.

**c** JBrowse 2 visualizations of the *BCR–ABL1*, *NUP214–XKR3* and *BAG6–SLC44A4* fusion junctions. Shin-RamDA-seq read mappings from representative single cells are shown together with targeted genomic DNA-sequencing results from K562 Day 2 E00-C and TK6 cells. Pink arrows indicate transcript exon–exon junctions, whereas dark-blue arrows indicate the corresponding genomic breakpoints; both were identified by Dr. Disco analysis of the Shin-RamDA-seq data. Dashed blue connectors link the paired genomic breakpoints forming each genomic junction. MH sequences at the genomic junctions are shown below each visualization. **d** Variant allele fractions (VAFs) of the three known genomic fusion junctions determined by targeted genomic DNA sequencing. Side-specific VAFs were calculated independently from reads supporting each side of each genomic junction. Points represent three distinct cell aliquots from each dish, with paired side-specific VAFs connected by grey lines. Circles indicate variants passing the applied filters, triangles indicate variants assigned the LargeContigFilter flag and crosses indicate junctions that were not detected (ND). None of the three junctions was detected in TK6 cells.

### Supplementary Fig. 30

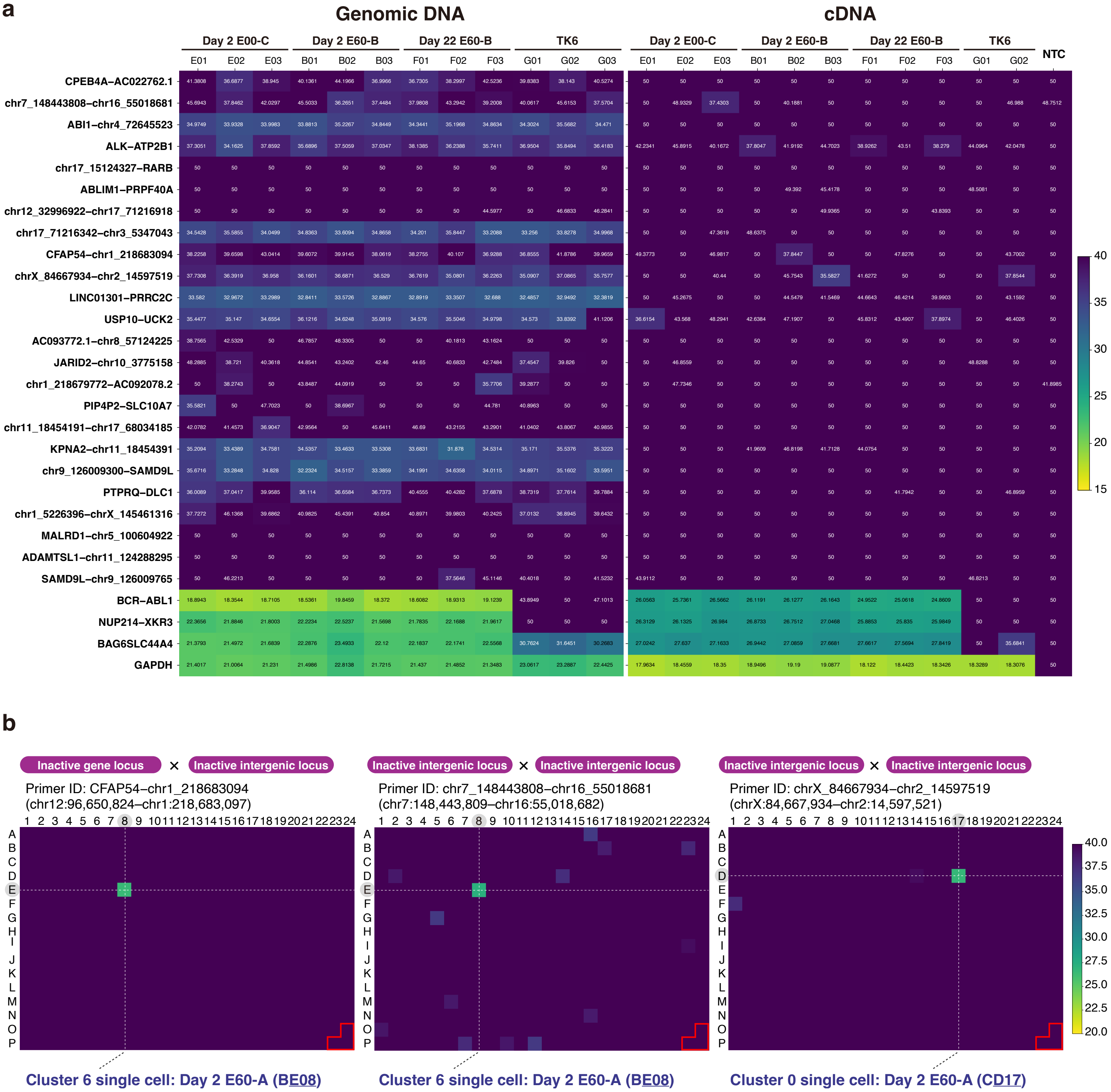



**Genomic DNA**

| | Day 2 E00-C | | | Day 2 E60-B | | | Day 22 E60-B | | | TK6 | | |
|---|---|---|---|---|---|---|---|---|---|---|---|---|
| | E01 | E02 | E03 | B01 | B02 | B03 | F01 | F02 | F03 | G01 | G02 | G03 |
| CPEB4A–AC022762.1 | 41.3808 | 36.6877 | 38.945 | 40.1361 | 44.1966 | 36.9966 | 36.7305 | 38.2997 | 42.5236 | 39.8383 | 38.143 | 40.5274 |
| chr7_148443808–chr16_55018681 | 45.6943 | 37.8462 | 42.0297 | 45.5033 | 36.2651 | 37.4484 | 37.9808 | 43.2942 | 39.2008 | 40.0617 | 45.6153 | 37.5704 |
| ABI1–chr4_72645523 | 34.9749 | 33.9328 | 33.9983 | 33.8813 | 35.2267 | 34.8449 | 34.3441 | 35.1968 | 34.8634 | 34.3024 | 35.5682 | 34.471 |
| ALK–ATP2B1 | 37.3051 | 34.1625 | 37.8592 | 35.6896 | 37.5059 | 37.0347 | 38.1385 | 36.2388 | 35.7411 | 36.9504 | 35.8494 | 36.4183 |
| chr17_15124327–RARB | 50 | 50 | 50 | 50 | 50 | 50 | 50 | 50 | 50 | 50 | 50 | 50 |
| ABLIM1–PRPF40A | 50 | 50 | 50 | 50 | 50 | 50 | 50 | 50 | 50 | 50 | 50 | 50 |
| chr12_32996922–chr17_71216918 | 50 | 50 | 50 | 50 | 50 | 50 | 50 | 50 | 44.5977 | 50 | 46.6833 | 46.2841 |
| chr17_71216342–chr3_5347043 | 34.5428 | 35.5855 | 34.0499 | 34.8363 | 33.6094 | 34.8658 | 34.201 | 35.8447 | 33.2088 | 33.256 | 33.8278 | 34.9968 |
| CFAP54–chr1_218683094 | 38.2258 | 39.6598 | 43.0414 | 39.6072 | 39.9145 | 38.0619 | 38.2755 | 40.107 | 36.9288 | 36.8555 | 41.8786 | 39.9659 |
| chrX_84667934–chr2_14597519 | 37.7308 | 36.3919 | 36.958 | 36.1601 | 36.6871 | 36.529 | 36.7619 | 35.0801 | 36.2263 | 35.0907 | 37.0865 | 35.7577 |
| LINC01301–PRRC2C | 33.582 | 32.9672 | 33.2989 | 32.8411 | 33.5726 | 32.8867 | 32.8919 | 33.3507 | 32.688 | 32.4857 | 32.9492 | 32.3819 |
| USP10–UCK2 | 35.4477 | 35.147 | 34.6554 | 36.1216 | 34.6248 | 35.0819 | 34.576 | 35.5046 | 34.9798 | 34.573 | 33.8392 | 41.1206 |
| AC093772.1–chr8_57124225 | 38.7565 | 42.5329 | 50 | 46.7857 | 48.3305 | 50 | 50 | 40.1813 | 43.1624 | 50 | 50 | 50 |
| JARID2–chr10_3775158 | 48.2885 | 38.721 | 40.3618 | 44.8541 | 43.2402 | 42.46 | 44.65 | 40.6833 | 42.7484 | 37.4547 | 39.826 | 50 |
| chr1_218679772–AC092078.2 | 50 | 38.2743 | 50 | 43.8487 | 44.0919 | 50 | 50 | 50 | 35.7706 | 39.2877 | 50 | 50 |
| PIP4P2–SLC10A7 | 35.5821 | 50 | 47.7023 | 50 | 38.6967 | 50 | 50 | 50 | 44.781 | 40.8963 | 50 | 50 |
| chr11_18454191–chr17_68034185 | 42.0782 | 41.4573 | 36.9047 | 42.9564 | 50 | 45.6411 | 46.69 | 43.2155 | 43.2901 | 41.0402 | 43.8067 | 40.9855 |
| KPNA2–chr11_18454391 | 35.2094 | 33.4389 | 34.7581 | 34.5357 | 33.4633 | 33.5308 | 33.6831 | 31.878 | 34.5314 | 35.171 | 35.5376 | 35.3223 |
| chr9_126009300–SAMD9L | 35.6716 | 33.2848 | 34.828 | 32.2324 | 34.5157 | 33.3859 | 34.1991 | 34.6358 | 34.0115 | 34.8971 | 35.1602 | 33.5951 |
| PTPRQ–DLC1 | 36.0089 | 37.0417 | 39.9585 | 36.114 | 36.6584 | 36.7373 | 40.4555 | 40.4282 | 37.6878 | 38.7319 | 37.7614 | 39.7884 |
| chr1_5226396–chrX_145461316 | 37.7272 | 46.1368 | 39.6862 | 40.9825 | 45.4391 | 40.854 | 40.8971 | 39.9803 | 40.2425 | 37.0132 | 36.8945 | 39.6432 |
| MALRD1–chr5_100604922 | 50 | 50 | 50 | 50 | 50 | 50 | 50 | 50 | 50 | 50 | 50 | 50 |
| ADAMTSL1–chr11_124288295 | 50 | 50 | 50 | 50 | 50 | 50 | 50 | 50 | 50 | 50 | 50 | 50 |
| SAMD9L–chr9_126009765 | 50 | 46.2213 | 50 | 50 | 50 | 50 | 50 | 37.5646 | 45.1146 | 40.4018 | 50 | 41.5232 |
| BCR–ABL1 | 18.8943 | 18.3544 | 18.7105 | 18.5361 | 19.8459 | 18.372 | 18.6082 | 18.9313 | 19.1239 | 43.8949 | 50 | 47.1013 |
| NUP214–XKR3 | 22.3656 | 21.8846 | 21.8003 | 22.2234 | 22.5237 | 21.5698 | 21.7835 | 22.1688 | 21.9617 | 50 | 50 | 50 |
| BAG6SLC44A4 | 21.3793 | 21.4972 | 21.6839 | 22.2876 | 23.4933 | 22.12 | 22.1837 | 22.1741 | 22.5568 | 30.7624 | 31.6451 | 30.2683 |
| GAPDH | 21.4017 | 21.0064 | 21.231 | 21.4986 | 22.8138 | 21.7215 | 21.437 | 21.4852 | 21.3483 | 23.0617 | 23.2887 | 22.4425 |

**cDNA**

| | Day 2 E00-C | | | Day 2 E60-B | | | Day 22 E60-B | | | TK6 | | NTC |
|---|---|---|---|---|---|---|---|---|---|---|---|---|
| | E01 | E02 | E03 | B01 | B02 | B03 | F01 | F02 | F03 | G01 | G02 | |
| CPEB4A–AC022762.1 | 50 | 50 | 50 | 50 | 50 | 50 | 50 | 50 | 50 | 50 | 50 | 50 |
| chr7_148443808–chr16_55018681 | 50 | 48.9329 | 37.4303 | 50 | 40.1881 | 50 | 50 | 50 | 50 | 50 | 46.988 | 48.7512 |
| ABI1–chr4_72645523 | 50 | 50 | 50 | 50 | 50 | 50 | 50 | 50 | 50 | 50 | 50 | 50 |
| ALK–ATP2B1 | 42.2341 | 45.8915 | 40.1672 | 37.8047 | 41.9192 | 44.7023 | 38.9262 | 43.51 | 38.279 | 44.0964 | 42.0478 | 50 |
| chr17_15124327–RARB | 50 | 50 | 50 | 50 | 50 | 50 | 50 | 50 | 50 | 50 | 50 | 50 |
| ABLIM1–PRPF40A | 50 | 50 | 50 | 50 | 49.392 | 45.4178 | 50 | 50 | 50 | 48.5081 | 50 | 50 |
| chr12_32996922–chr17_71216918 | 50 | 50 | 50 | 50 | 50 | 49.9365 | 50 | 50 | 43.8393 | 50 | 50 | 50 |
| chr17_71216342–chr3_5347043 | 50 | 50 | 47.3619 | 48.6375 | 50 | 50 | 50 | 50 | 50 | 50 | 50 | 50 |
| CFAP54–chr1_218683094 | 49.3773 | 50 | 46.9817 | 50 | 37.8447 | 50 | 50 | 47.8276 | 50 | 50 | 43.7002 | 50 |
| chrX_84667934–chr2_14597519 | 50 | 50 | 40.44 | 50 | 45.7543 | 35.5827 | 41.6272 | 50 | 50 | 50 | 37.8544 | 50 |
| LINC01301–PRRC2C | 50 | 45.2675 | 50 | 50 | 44.5479 | 41.5469 | 44.6643 | 46.4214 | 39.9903 | 50 | 43.1592 | 50 |
| USP10–UCK2 | 36.6154 | 43.568 | 48.2941 | 42.6384 | 47.1907 | 50 | 45.8312 | 43.4907 | 37.8974 | 50 | 46.4026 | 50 |
| AC093772.1–chr8_57124225 | 50 | 50 | 50 | 50 | 50 | 50 | 50 | 50 | 50 | 50 | 50 | 50 |
| JARID2–chr10_3775158 | 50 | 46.8559 | 50 | 50 | 50 | 50 | 50 | 50 | 50 | 48.8288 | 50 | 50 |
| chr1_218679772–AC092078.2 | 50 | 47.7346 | 50 | 50 | 50 | 50 | 50 | 50 | 50 | 50 | 50 | 41.8985 |
| PIP4P2–SLC10A7 | 50 | 50 | 50 | 50 | 50 | 50 | 50 | 50 | 50 | 50 | 50 | 50 |
| chr11_18454191–chr17_68034185 | 50 | 50 | 50 | 50 | 50 | 50 | 50 | 50 | 50 | 50 | 50 | 50 |
| KPNA2–chr11_18454391 | 50 | 50 | 50 | 41.9609 | 46.8198 | 41.7128 | 44.0754 | 50 | 50 | 50 | 50 | 50 |
| chr9_126009300–SAMD9L | 50 | 50 | 50 | 50 | 50 | 50 | 50 | 50 | 50 | 50 | 50 | 50 |
| PTPRQ–DLC1 | 50 | 50 | 50 | 50 | 50 | 50 | 50 | 41.7942 | 50 | 50 | 46.8959 | 50 |
| chr1_5226396–chrX_145461316 | 50 | 50 | 50 | 50 | 50 | 50 | 50 | 50 | 50 | 50 | 50 | 50 |
| MALRD1–chr5_100604922 | 50 | 50 | 50 | 50 | 50 | 50 | 50 | 50 | 50 | 50 | 50 | 50 |
| ADAMTSL1–chr11_124288295 | 50 | 50 | 50 | 50 | 50 | 50 | 50 | 50 | 50 | 50 | 50 | 50 |
| SAMD9L–chr9_126009765 | 43.9112 | 50 | 50 | 50 | 50 | 50 | 50 | 50 | 50 | 46.8213 | 50 | 50 |
| BCR–ABL1 | 26.0563 | 25.7361 | 26.5662 | 26.1191 | 26.1277 | 26.1643 | 24.9522 | 25.0618 | 24.8609 | 50 | 50 | 50 |
| NUP214–XKR3 | 26.3129 | 26.1325 | 26.984 | 26.8733 | 26.7512 | 27.0468 | 25.8853 | 25.835 | 25.9849 | 50 | 50 | 50 |
| BAG6SLC44A4 | 27.0242 | 27.637 | 27.1633 | 26.9442 | 27.0859 | 27.6681 | 27.6617 | 27.5694 | 27.8419 | 50 | 35.6841 | 50 |
| GAPDH | 17.9634 | 18.4559 | 18.35 | 18.9496 | 19.19 | 19.0877 | 18.122 | 18.4423 | 18.3426 | 18.3289 | 18.3076 | 50 |

### Supplementary Fig. 30

#### qPCR validation of genomic and transcript junctions detected by Shin-RamDA-seq.

**a** qPCR analysis of genomic DNA and cDNA from three distinct cell aliquots of K562 Day 2 E00-C, Day 2 E60-B and Day 22 E60-B samples and TK6 negative-control cells. Rows indicate the Primer IDs of breakpoint-spanning qPCR assays targeting 24 selected *de novo* junctions and three known fusion junctions; *GAPDH* was included as a positive-control assay. The three known fusion junctions and *GAPDH* showed consistently lower Cq values, confirming assay performance, whereas the selected *de novo* junctions showed Cq values comparable to background levels in genomic DNA and cDNA. NTC, no-template control. **b** qPCR validation of three *de novo* junctions using second-strand cDNA from the 384-well plates used for Shin-RamDA-seq. The assays targeted *CFAP54–chr1_218683094* (chr12:96,650,824–chr1:218,683,097), *chr7_148443808–chr16_55018681* (chr7:148,443,809–chr16:55,018,682) and *chrX_84667934–chr2_14597519* (chrX:84,667,934–chr2:14,597,521). The validated junctions are shown in Fig. 5d and Supplementary Fig. 23 (labelled “qPCR validated”). Dotted horizontal and vertical lines identify the wells in which the corresponding junctions were detected by Shin-RamDA-seq, and red outlines indicate positive-control wells. For all three junctions, qPCR amplification was detected in the same wells as in the Shin-RamDA-seq data and was absent from the remaining wells, consistent with the sequencing results. These results confirm the presence of these junctions in second-strand cDNA before tagmentation. **a, b** Colours indicate Cq values for individual wells. A Cq value of 50 represents no detectable amplification within 50 cycles.

**Supplementary Table 1.** Fusion transcript abundance matrix (FFPM) generated by STAR-Fusion with FusionInspector validation.

**Supplementary Table 2.** Results of RT–PCR and Sanger sequencing validation of selected fusion junctions.

**Supplementary Table 3.** Candidate fusion breakpoints identified by Dr. Disco.

**Supplementary Table 4.** Microhomology analysis of candidate interchromosomal fusion junctions.

**Supplementary Table 5.** Oligonucleotide sequences for Tn5-Replacement, human NSR priming, V2 indexing, qPCR and RT–PCR.

**Supplementary Table 6.** Canonical S-phase and G2/M-phase gene sets used for cell-cycle scoring in Seurat.

**Supplementary Table 7.** Genomic target regions used for capture probe design.

**Supplementary Table 8.** Targeted genomic DNA sequencing results for known fusion junctions and *de novo* junction candidates in K562 cells.

### Supplementary methods

#### *Sodium butyrate (NaB) treatment*

K562 cells were cultured for 4 days with 1 mM sodium butyrate (NaB; FUJIFILM Wako Pure Chemical Corporation), prepared by diluting a 1 M stock solution in PBS 1:1,000 in culture medium. Untreated control cells received no NaB or PBS. Single cells were then sorted into 384-well plates for Shin-RamDA-seq analysis.

#### *Nucleus sample preparation for K562 cells*

The cryopreserved K562 cells were thawed at 37°C, suspended in medium, and washed twice with nuclear sample buffer (1% BSA (Thermo Fisher Scientific) and 1 U/µl RNase inhibitor (Toyobo) in PBS). The cells were then resuspended in cooled nuclear lysis buffer (10 mM Tris-HCl (pH 7.4) (Sigma-Aldrich), 10 mM NaCl (Thermo Fisher Scientific), 3 mM MgCl2 (Thermo Fisher Scientific), 0.1% NP-40 (Sigma-Aldrich), 1 mM DTT (Sigma-Aldrich), and 1 U/µl RNase inhibitor (Toyobo) in RNase-free water (Thermo Fisher Scientific)), aspirated by pipetting 10 times, and incubated on ice for 5 min. The lysis buffer was replaced with nuclear sample buffer by centrifugation at 300 × g for 5 min and a subsequent 5-min incubation on ice. The cells were then aspirated by pipetting 10 times and washed twice with nuclear sample buffer.

#### *qPCR quality control after second-strand synthesis*

Each 5-µl qPCR reaction contained 1.5 µl of the diluted second-strand cDNA, 0.03 µl each of 100 µM forward and reverse primers, 0.94 µl of 0.01% NP-40, and 2.5 µl of 2× QuantiTect SYBR Green PCR Master Mix. Reactions were performed with an initial activation step at 95°C for 15 min, followed by 45 or 50 cycles of 95°C for 15 s and 60°C for 1 min. *GAPDH* was amplified for 45 cycles, whereas the *de novo* junctions *CFAP54–chr1:218683094*, *chr7:148443808–chr16:55018681*, and *chrX:84667934–chr2:14597519* were amplified for 50 cycles. Melting-curve analysis was performed at 95°C for 15 s, 60°C for 15 s, and 95°C for 15 s.

##### *Assembly of the transposome for various Tn5-DNA assessments*

The following combinations of linker oligonucleotides were annealed: **Tn5-A/B**: Tn5ME-A/Tn5MErev and Tn5ME-B/Tn5MErev; **Tn5-Y-Shape**: Tn5ME-A/Tn5MErev-Bs1; **Tn5-Hairpin**: Tn5ME-Hairpin; and **Tn5-Replacement**: Tn5ME-A/Tn5MErev-A1block. A 10 µl mixture of linker oligonucleotides (each at a concentration of 100 µM), 50 mM RNase-free NaCl, 40 mM Tris-HCl buffer solution (pH 8.0), and RNase-free water was prepared. This mixture was incubated at 95°C for 3 min and 70°C for 3 min and then cooled from 70 to 25.5°C at a rate of −0.5°C/30 sec before being maintained at 25°C.

The annealed oligonucleotides (100 µM) and in-house Tn5 (14.3 µM) were mixed at a 1:7 ratio, except Tn5-A/B, where the A:B:Tn5 ratio was 1:1:14. This mixture was then incubated and stirred using the ThermoMixer C at 350 rpm for 30 min at 23°C. The resulting Tn5-DNA complexes were stored at −30°C.

##### *Validation of the Y-shaped library construction method via tagmentation*

Tagmentation was performed by modifying the methods of previous reports[2,29]. An input of 100 pg of mES cell total RNA was used to produce double-stranded cDNA via RT-RamDA. For DNA purification after second-strand synthesis, cDNA was eluted in 12.5 µl of RNase-free water, of which 1.25 µl (equivalent to 10 pg total RNA) was used for tagmentation studies.

##### ***Tagmentation***

In 8-well tubes (BIOplastics), 2.5 µl of TMgAc-DMF buffer (20 mM Tris acetate buffer (pH 7.6), sterile, 10 mM MgCl2, 20% N,N-dimethylformamide) was added to 1.25 µl of ds cDNA solution. Each assembled Tn5-DNA was diluted 1/80 with dialysis buffer, and 1.25 µl was added. Tagmentation was performed at 55°C for 10 min. After tagmentation, 1.25 µl of 0.15% SDS was added, and the mixture was neutralized at 25°C for 5 min. **Tn5-A/B (Nextera XT mimicked)**: To the neutralized sample, 7.5 µl of RNase-free water was added, resulting in a total volume of 13.75 µl, of which 5.5 µl was used for PCR enrichment. **Tn5-Y-shaped** and **Tn5-Hairpin**: To the neutralized sample, 1.25 µl of End Repair mix (0.35 µl of End Repair & A-Tailing Buffer (KAPA Hyper Prep Kit; Kapa Biosystems), 0.15 µl of End Repair & A-Tailing Enzyme Mix (KAPA Hyper Prep Kit), and RNase-free water) was added. The 9 bp gap created by tagmentation was filled at 20°C for 30 min and 65°C for 30 min. Next, 6.25 µl of Ligation mix (1.5 µl of Ligation buffer (KAPA Hyper Prep kit), 0.5 µl of DNA Ligase (KAPA Hyper Prep kit), and RNase-free water) was added, and ligation was performed at 20°C for 15 min. Of the 13.75 µl obtained after ligation, 5.5 µl was used for PCR enrichment.

##### ***PCR enrichment***

**Tn5-A/B**: PCR enrichment was conducted by adding 2.5 µl of PCR mix (3.6X KAPA HiFi Buffer Fidelity, 1.2 mM KAPA dNTP Mix, 0.08 U/µl KAPA HiFi HotStart DNA Polymerase, and RNase-free water) and 2 µl of premixed custom N7xx and S5xx index adapters (5 µM each) to 5.5 µl of ligation products. The following conditions were used: 37°C for 15 min, gap-filling at 72°C for 3 min, denaturation at 95°C for 30 sec; 16 cycles of denaturation at 95°C for 10 sec; annealing at 55°C for 30 sec; extension at 72°C for 30 sec; and a final extension at 72°C for 5 min. **Tn5-Y-shaped**: PCR enrichment was performed similarly to Tn5-A/B, but the gap-filling step was excluded. **Tn5-Hairpin**: PCR enrichment was performed with 0.08 U/µl of Thermolabile USER II Enzyme (NEB) added in place of water in the PCR mixture mentioned above. The gap-filling step was excluded as in Tn5-Y-shaped. The USER II enzyme cleaves the dUTP in the hairpin adapter to form a Y-shaped structure at 37°C for a 15 min step under thermal conditions. **Tn5-Replacement**: Library preparation was performed using 10 pg of mES cell total RNA as input, cDNA preparation was performed via RT-RamDA, and Tn5-Replacement library preparation was performed in the 96-well plate format described above. PCR was performed with 16 cycles.

##### ***Y-shaped adapter ligation method***

Library preparation was performed via the GenNext Shin-RamDA-seq Single Cell Stranded Kit (Toyobo) with 10 pg of UHRR as input according to the manufacturer’s instructions. PCR was performed with 19 cycles.

##### *Evaluation of unpurified cDNA usage for Tn5-Replacement*

**Validation of second-strand synthesis buffer:** cDNA was synthesized under RT-RamDA conditions. A modified second-strand synthesis mix (2 µl) was used for the second-strand synthesis, which included 2.5× or 0.625× NEBuffer 2, 1.875 mM dNTPs mix (Takara Bio), 20 µM 2nd NSR primers, and 0.375 U/µl of Klenow Fragment (3′ → 5′ exo-) in RNase-free water. From the 5 µl of the second-strand synthesis product, 1.25 µl was directly used as input for the Tn5-Replacement method of tagmentation without any purification. PCR was performed with 16 cycles.

**Validation of dUTP concentration in second-strand synthesis:** For the cDNA synthesized by RT-RamDA, a modified second-strand synthesis mix (2 µl) was added. This mix included 0.625× NEBuffer 2, 0.31, 0.47, 0.63, or 0.78 mM GeneAmp dNTP Blend with dUTP, 20 µM 2nd NSR primers, and 0.375 U/µl of Klenow Fragment (3′ → 5′ exo-) in RNase-free water. From the 5 µl of the second-strand synthesis product, 1.25 µl was directly used as input for the Tn5-Replacement method of tagmentation without any purification. PCR was performed with 17 cycles.

##### *Sequencing library preparation for RamDA-seq and C1-RamDA-seq*

We performed RamDA-seq with 10 pg of total RNA from mES cells and single-cell C1-RamDA-seq of HEK293T cells, following previously reported protocols[30]. For library preparation via Nextera XT, we conducted 16 PCR cycles for RamDA-seq and 15 PCR cycles for C1-RamDA-seq. After purification with 1.2× AMPureXP, we quantified the samples with MultiNA and mixed them in an equimolar manner to create a pooled library. Dead and doublet cells were excluded from the pooled library by imaging analysis. For a detailed C1-RamDA-seq protocol, please refer to the following site: https://www.standardbio.com/products/software/script-hub/scripts-single-cell-genomics/protocol-details_c1-ramda-seq

##### ***Sequencing library preparation for the SMART-Seq Stranded Kit***

We prepared amplified cDNA from 10 pg of total RNA (sourced from human brain (Takara Bio), HEK293T, K562, mouse brain (Takara Bio), and mES cells) using the SMART-Seq Stranded Kit (Clontech) according to the manufacturer’s instructions. For experiments using Seraseq Fusion RNA Mix v4, 500 pg was used as the input. All reactions were conducted at a quarter of the volume recommended in the manual. For the input template, we added 1 µl of 10 pg/µl total RNA with a 3:250,000 ratio of SIRV-Set 4 in RNase-free water to 2.25 µl of the Shearing Master Mix. We then incubated the mixture at 85°C for 6 min to fragment the RNA. The first PCR was performed with 10 cycles, and the second PCR, following ZapR treatment, was performed with 13 cycles for the total RNA samples and 10 cycles for Seraseq Fusion RNA Mix v4.

##### ***Construction of fusion gene models***

Pre-mRNA and mature mRNA models of *BCR–ABL1* and *NUP214–XKR3* were constructed for visualization of junctions within the fusion gene loci in Supplementary Fig. 10c; the resulting models are shown in Supplementary Fig. 10b.

Transcript IDs were selected based on read-mapping patterns in bulk total RNA-seq. The *BCR–ABL1* models were based on *BCR*-201 and *ABL1*-202, with the terminal exon replaced by exon 11 from *ABL1*-201 based on the bulk total RNA-seq coverage pattern. The *NUP214–XKR3* models were based on *NUP214*-201 and *XKR3*-201. The exon–exon junction coordinates used for the mature mRNA models were obtained from the DepMap Public 24Q4 dataset for ACH-000551 and Shanmuganathan et al[31] and were confirmed to coincide with exon boundaries in the selected transcript models. The intron–intron junction coordinates used for the pre-mRNA models were obtained from Shanmuganathan et al[31]. The resulting mature *BCR–ABL1* transcript model contained the e14a2 junction between *BCR* exon 14 and *ABL1* exon 2 and had a predicted length of approximately 8.5 kb, consistent with previous reports[32,33].

Before classifying and visualizing the Dr. Disco junctions in Supplementary Fig. 10c, regions annotated as exonic only in retained-intron transcripts were excluded from the exon annotations. Breakpoints within these regions were consequently classified as intronic. The excluded regions and their corresponding transcript and exon identifiers are provided in the Source Data. In the Shin-RamDA-seq data, the exon–exon junction with the highest summed STAR-Fusion FFPM and the highest-supported Dr. Disco exon–exon and intron–intron junctions among the combined valid and non-valid calls exactly matched the corresponding junction coordinates in the constructed models.

##### ***Sample preparation for genomic validation***

Cryopreserved K562 cells from independently prepared E00-C and E60-B dishes were used for genomic validation. The E00-C dish was distinct from the E00 dish used for Shin-RamDA-seq. Similarly, the E60-B dish was distinct from the E60-A and E60-C dishes used for Shin-RamDA-seq. E60-B cells were collected 2 and 22 days after treatment with 60µM etoposide for 4h. TK6 cells were processed in parallel as a negative control. For each sample, cells from the same dish were distributed into three tubes before cell lysis, with approximately $1 \times 10^5$ cells per tube, except for Day 22 E60-B, for which $1.08 \times 10^4$ cells were used per tube. The replicate tubes therefore contained distinct cell aliquots from the same dish and were not generated by dividing identical purified DNA or RNA. Genomic DNA and total RNA were simultaneously purified from each cell aliquot using the AllPrep DNA/RNA Micro Kit (Qiagen) according to the manufacturer’s instructions. After elution, DNA and RNA concentrations and purity were assessed using a NanoDrop One spectrophotometer (Thermo Fisher Scientific). All genomic DNA samples had A260/A280 ratios of at least 1.761, and all RNA samples had A260/A280 ratios of at least 1.892.

##### *Custom capture probe design*

Custom capture probes were designed using the Custom Enrichment Panel v2 workflow in Illumina DesignStudio. The initial targets comprised three known fusion junctions with genomic breakpoints identified by Dr. Disco, *BCR–ABL1*, *NUP214–XKR3*, and *BAG6–SLC44A4*, and 218 *de novo* junctions. The latter were selected from 2,747 Dr. Disco calls by retaining junctions classified as intron–intron, intron–

intergenic, intergenic–intron, or intergenic–intergenic in the exon_intron_type field (470/2,747) and then restricting them to interchromosomal junctions with a genomic_distance value of Inf (218/2,747). The *de novo* junctions were assigned identification numbers in descending order of the Dr. Disco score. For each junction, the probe-design regions comprised 360 bp upstream of the left genomic breakpoint and 360 bp downstream of the right genomic breakpoint, accounting for junction orientation (Supplementary Table 7). Probes were designed using a DesiredProbeTiling setting of 0.75×, generating approximately three 120-bp probes per 360-bp target region. After excluding targets on alternative contigs, including GL000221.1, and removing duplicated targets, 212 *de novo* junctions were retained in the final panel.

##### ***Targeted genomic DNA sequencing and structural-variant analysis***

For targeted genomic DNA sequencing, 50 ng of purified genomic DNA was used to prepare libraries with the Illumina DNA Prep with Enrichment kit (Illumina) at half the manufacturer-recommended reaction volume. Library preparation and custom probe capture were performed according to the manufacturer’s protocol, except that probe hybridization was performed at 58 °C and post-capture PCR amplification was performed for 16 cycles. The enriched libraries were purified after PCR, and their fragment-size distributions were assessed using an Agilent Bioanalyzer. The libraries had a mean fragment size of 403.67 bp, which was suitable relative to the nominal library and insert sizes of approximately 350 bp and 210 bp, respectively. The pooled libraries were sequenced at 1,000 pM on an

Illumina NextSeq 1000 platform using a P1 300-cycle kit with PE159 sequencing. Sequencing data were analysed using DRAGEN Enrichment v4.5.4002 (Illumina). Human (*Homo sapiens* [1000 Genomes] hg38 v6 Pangenome) was selected as the reference, and the Targets Export.bed file downloaded from DesignStudio was used as the target-region file. The pipeline was configured for mapping/alignment and variant calling, with VCF and gVCF output enabled, 120-bp base padding for variant calling, duplicate marking enabled, and variant annotation enabled. All structural-variant records in the DRAGEN VCF files were parsed, and reciprocal BND records linked by MATEID were consolidated into single physical SV events. Each event was matched to a predefined pair of left and right breakpoint intervals using a 120-bp margin on both sides of each interval and allowing reciprocal endpoint assignment. Matches were classified as forward or reverse according to endpoint assignment, and reciprocal record-level matches were consolidated into single physical events. FILTER status, paired-read, split-read, and variant-fragment support, breakend-specific VAFs, SOMATICSCORE, HOMLEN, HOMSEQ, and breakpoint-uncertainty metrics were retained (Supplementary Table 8). Final MH-inclusive junction coordinates were determined by aligning the assembled contig sequence reported in the VCF to the reference genome using UCSC BLAT and examining the two contig-alignment segments and the microhomologous sequence at their junction. Soft-clipped read mappings in the DRAGEN BAM files were visualized using JBrowse 2. Side-specific VAFs were calculated independently from reads supporting each side of the genomic junction.

##### ***Junction-specific qPCR primer design***

Junction-specific qPCR primers were designed for 24 *de novo* junctions and three known fusion junctions. The 24 *de novo* junctions comprised 15 junctions presented in this study and nine highly ranked Dr. Disco junctions. For each junction, 500-bp genomic sequences upstream and downstream of the junction were extracted from the GRCh38 primary assembly according to breakpoint orientation and concatenated in the 5′-to-3′ orientation. Primer pairs were designed using Primer3[34] with primer lengths of 15–25 nucleotides, melting temperatures of 59–61°C, a maximum melting-temperature difference of 1°C, and a preferred amplicon length of 80–120 bp. When no suitable pair was identified, amplicon lengths of 60–150 bp were permitted. Each predicted amplicon was required to span the junction. Candidate pairs were ranked according to the Primer3 pair penalty, amplicon length, 3′-terminal nucleotide composition, and predicted hairpin and primer-dimer formation. Up to five top-ranked primer pairs were retained for each junction. Primer specificity was evaluated using the command-line version of MFEprimer[35] against the GRCh38 primary assembly and GENCODE v37 transcript sequences. Predicted products of 50–500 bp were searched, and primer pairs producing genomic or transcript-derived products of 60–150 bp were flagged for potential nonspecific amplification. Among the five candidate primer pairs retained for each junction, the highest-ranked Primer3 pair without an MFEprimer flag was selected for experimental validation. Primer sequences are provided in Supplementary Table 5. *GAPDH* primers targeting a single exon were used as positive controls, allowing amplification from both genomic DNA and cDNA templates.

##### ***qPCR validation of genomic junctions and fusion transcripts***

Before custom probe capture, a portion of the amplified genomic DNA was retained for qPCR analysis. In parallel, 100 ng of total RNA was reverse-transcribed using the PrimeScript RT Reagent Kit (Perfect Real Time; Takara Bio) with random and oligo(dT) primers. Reverse transcription was performed according to the manufacturer’s instructions, except that the reaction was incubated at 25 °C for 10 min, 30 °C for 10 min, 37 °C for 30 min, 50 °C for 5 min, and 94 °C for 5 min. The resulting cDNA was diluted 15-fold, and 1.5 µl of the diluted cDNA was used for each qPCR reaction. For genomic DNA validation, 3.75 µl of the pre-capture library was amplified in a 12.5-µl reaction containing 2.5 µl of 5× KAPA HiFi Fidelity Buffer, 0.375 µl of 10 mM KAPA dNTP Mix, 0.25 µl of KAPA HiFi HotStart DNA Polymerase (1 U/µl), 3.125 µl of RNase-free water, and 2.5 µl of the sample-specific Illumina unique dual-index primer mix. Amplification was performed at 98 °C for 3 min, followed by 10 cycles of 98 °C for 20 s, 60 °C for 30 s, and 72 °C for 1 min, with a final extension at 72 °C for 3 min. The amplified products were diluted ninefold, and 1.5 µl of the diluted product was used for each qPCR reaction.

Genomic DNA and cDNA were analysed using junction-spanning qPCR assays for the 24 *de novo* junctions and three known fusion junctions. qPCR reaction compositions and thermal conditions were as described above under “qPCR quality control after second-strand synthesis,” except that all junction assays were performed for 50 cycles.

##### ***Preparation of datasets for HEK293T benchmarking***

We prepared both bulk total RNA-seq and single-cell RNA-seq datasets of HEK293T cells for benchmarking as described below. Briefly, we (1) categorized the scRNA-seq methods, (2) demultiplexed and trimmed the FASTQ files (demultiplexing and trimming), (3) filtered the samples/cells, and (4) downsampled the reads in the trimmed FASTQ files for each method category and ran ramdaq on the downsampled FASTQ files for data analysis. In parallel, we also performed stepwise downsampling of the reads in the trimmed FASTQ files and ran ramdaq on the stepwise series of the downsampled FASTQ files for data analysis.

##### ***Categorization of scRNA-seq methods***

Considering the differences in the characteristics of each RNA-seq method, we classified the RNA-seq methods into the following four categories and compared the methods within each category: (1) stranded total RNA-seq (total-ST), (2) unstranded total RNA-seq (total-UST), (3) unstranded poly-A RNA-seq (poly-A-UST), and (4) droplet-based stranded RNA-seq (drop-ST).

The total-ST category (Supplementary Fig. 4) consists of the following data:

- Shin-RamDA-seq (ST): $n = 376$ (381), PE38; library preparation and sequencing were performed in this study.
- Smart-seq-total v1: Isakova et al (2021) [13], GSE151334, $n = 260$ (260), SE75, NovaSeq 6000, SRP265084.
- VASA-plate: Salmen et al (2022) [14], GSE176588, $n = 170$ (192), SE75 (Read 2 only), NextSeq 500, SRR14783059

The total-UST category (Supplementary Figs. 6 and 7) consists of the following data:

- Shin-RamDA-seq (UST), $n$ = 376, PE38
- C1-RamDA-seq, $n$ = 62 (96), SE75
- SUPeR-seq, Fan et al (2015) [16], GSE53386, $n$ = 7 (7), PE100, HiSeq 2000, SRP034543
- MATQ-seq, Sheng et al (2017) [17], GSE78968, $n$ = 4 (20), PE100, NextSeq 500, SRP071245
- Smart-seq-total v1(UST), Isakova et al (2021) [13], GSE151334, $n$ = 260 (260), SE75, NovaSeq 6000, SRP265084
- Smart-seq-total v2_Tn5, Isakova et al (2021) [13], GSE151334, $n$ = 15, SE112, Nextseq 500, SRP265084. These 15 Tn5-prepared cells were selected from the 312 cells that passed QC across the v2 dataset (389 cells before QC).
- VASA-plate (UST), Salmen et al (2022) [14], GSE176588, $n$ = 170 (384), SE75(Read 2 only), NextSeq 500, SRR14783059

The poly-A-UST category (Supplementary Figs. 6 and 7) consists of the following data:

- Shin-RamDA-seq (UST), $n$ = 376, PE38
- Smart-seq2, Picelli et al (2013) [18], GSE49321, $n$ = 35 (35), SE45, HiSeq 2000, SRP028301
- Smart-seq3, Hagemann-Jensen et al (2020) [19], E-MTAB-8735, $n$ = 117 (117), SE75, NextSeq 500

- Smart-seq3xpress, Hagemann-Jensen et al (2022) [20], E-MTAB-11467, $n$ = 63 (63), PE100, NextSeq 500
- FLASH-Seq 96-well, Hahaut et al (2022) [21], PRJNA816486, $n$ = 85 (94), SE90, NextSeq 500
- FLASH-Seq 384-well, Hahaut et al (2022) [21], PRJNA816486, $n$ = 32 (32), SE90, NextSeq 500

The drop-ST category Supplementary Figs. 6 and 7) consists of the following data:

- Shin-RamDA-seq (ST), $n$ = 376, PE38
- VASA-drop, Salmen et al (2022) [14], GSE176588, $n$ = 396 (147456→937), SE75(Read 1 only), NovaSeq 6000, SRR14783060
- 10X Chromium v3.1, 10x Genomics Datasets (LT), $n$ = 129 (13445→176), SE90, NovaSeq 6000

Note that ‘n’ indicates the number of cells after the cell filtering step, and the numbers in parentheses indicate the cell numbers before the cell filtering step (as described in “Filtering of samples/cells”). For VASA-drop and 10X Chromium v3.1, the numbers in parentheses indicate the total number of cells and the number of human cells after the removal of mouse cells.

#### Datasets used for K562 benchmarking

For benchmarking in K562 cells, we compared Shin-RamDA-seq with five publicly available scRNA-seq datasets. FASTQ files were demultiplexed for the revised STORM-seq dataset and trimmed as required for each method. Low-quality cells were excluded from the revised STORM-seq dataset, and reads were downsampled to normalize sequencing depth across datasets. In parallel, stepwise downsampling was performed to evaluate gene detection sensitivity at different sequencing depths. The resulting FASTQ files were analysed using ramdaq. Library strandedness was specified separately for each dataset during read mapping.

The scRNA-seq datasets used for K562 benchmarking were as follows:

- Shin-RamDA-seq (ST): $n = 95$, PE76, NextSeq 500; library preparation and sequencing were performed in this study.
- STORM-seq (ST): Johnson et al., GSE296406, SRR33445235, $n = 112$ (118 before filtering), PE151, NovaSeq 6000.
- SMART-Seq Stranded Kit (ST): Johnson et al., SRP331263, $n = 8$, PE76, NextSeq 500.
- Smart-seq2 (UST): Natarajan et al., SRP132313, $n = 65$, PE100, HiSeq 4000.
- Smart-seq2 (UST): Guillaumet-Adkins et al., SRP081477, $n = 47$, PE76, HiSeq 2000.
- SMART-Seq v4 (UST): Abdelmoez et al., PRJNA413830, $n = 12$, PE100, HiSeq 2500.

##### ***Demultiplexing and trimming of FASTQ files***

We performed demultiplexing and trimming of FASTQ files for each scRNA-seq dataset as necessary. We used flexbar (version 3.5.0) (https://github.com/seqan/flexbar/wiki/Options) for demultiplexing and cutadapt (v4.1) (https://cutadapt.readthedocs.io/en/stable/guide.html) with Python (version

3.10.5) for read trimming. The specific parameters used for each dataset are as follows:

**HEK293T datasets**

- Total-ST category
  - Smart-seq-total v1:
    - Trimming: ‘-a AAAAAAAAAA -a TTTTTTTTTT -m 18’ to trim A-tails (>= 10 bp) from the 3′ end of the reads.
  - VASA-plate (NextSeq 500 samples)
    - Demultiplexing: ‘--barcode-match 3 --barcode-mismatch -5 --barcode-gap -5 --barcode-keep --barcode-unassigned --barcode-trim-end ANY’.
- Total-UST category
  - MATQ-seq
    - Trimming: ‘ -g ^GTGAGTGATGGTTGAGGTAGTGTGGAGNNNNNNNNNNNNNN -e 2’ to trim primer sequences and 14 bases to remove the amplicon index bases and the extra bases produced by dC-tailing (Ref: https://www.nature.com/articles/nmeth.4145).
  - Smart-seq-total v1
    - Trimming: ‘-a AAAAAAAAAA -a TTTTTTTTTT -m 18’ to trim A-tails (>= 10 bp) from the 3′ end of the reads.
  - Smart-seq-total v2 (Tn5)

        - Only Read 2 data were used because Read 1 is usually a mix of (1) reads containing a UMI followed by a stretch of Ts (~70%) and (2) gene body reads corresponding to tagmented molecules (~30%) (Ref: https://github.com/aisakova/smart-seq-total/blob/master/README.md).
        - Trimming: ‘ -a AAAAAAAAAA -a TTTTTTTTTT -m 18’ to trim A-tails (>= 10 bp) from the 3′ end of Read 2.
    - VASA-plate (NextSeq 500)
        - Read 1 starts with a 6-nt long UFI/UMI, followed by an 8-nt long cell-specific barcode. Read 2 contains the 5′ end of the sense strand of the transcript-derived sequences.
        - Demultiplexing: ‘--barcode-match 3 --barcode-mismatch -5 --barcode-gap -5 --barcode-keep --barcode-unassigned --barcode-trim-end ANY’.
- Poly-A-UST category
    - Smart-seq2
        - No demultiplexing or trimming was performed.
    - Smart-seq3
        - Preprocessing of reads: Each read has an 8-mer cell barcode placed in both Index 1 and Index 2. Prior to demultiplexing, we aligned the directions of Index 1 and Index 2 for each read and concatenated them to form a 16-mer cell barcode as follows: (1) Using seqkit (v0.12.0),

we converted Index 2 and Read1 into their reverse complements. (2) We concatenated Index 1 sequences and the reverse complement of Index 2 via vsearch (v2.22.1). (3) We then concatenated the concatenated index sequences with the reverse complement of Read 1 via vsearch (v2.22.1).

    - Demultiplexing: ‘--barcode-keep --barcode-unassigned’
    - Trimming: ‘--cut 16 -g ^ATTGCGCAATGNNNNNNNNGGG -e 2’ to remove the barcode (16mer) + Tag|UMI-5′ + GGG (ATTGCGCAATG[8 bp UMI]rGrGrG) at the 5′ end of the reads.
- Smart-seq3xpress
    - In contrast to other Smart-seq3-based methods, where the index sequences are required to be concatenated with reads prior to demultiplexing, the files for Index 1 and Index 2 were not found in public databases, whereas only FASTQ files for Read 1 (100 bases) and Read 2 (120 bases, with the last 20 bases being a barcode) were publicly available. Instead, to demultiplex the Smart-seq3xpress data, we used the ‘TSOs_RT_v7’ file, which consisted of the reads concatenated with Index 1 (containing an 8mer cell barcode) and Index 2 (containing an 8mer cell barcode) on the 5′ end, from

https://www.ebi.ac.uk/biostudies/arrayexpress/studies/E-MTAB-11467/sdrf.

    - Demultiplexing: ‘--barcode-keep --barcode-unassigned --barcode-trim-end RTAIL’
    - Trimming: ‘-g ^ATTGCGCAATGNNNNNNNNWWGGG -e 2’ for Read 1 data to remove the tag (UMI-5′ + WWGGG (ATTGCGCAATGNNNNNNNNWWrGrGrG)) on Read 1, and ‘--cut -20’ for Read 2 data to remove the barcodes on the 3′ end of Read 2.
  - FLASH-Seq
    - No demultiplexing or trimming was performed.
- Drop-ST category
  - VASA-drop (NovaSeq 6000)
    - According to the FASTQ files downloaded from the NCBI Sequence Read Archive, Read 1 contains the 5′ end of the sense strand of the transcript-derived sequences. Read 2 starts with a 6-bp UFI, followed by 8-bp cell barcode 1 and 8-bp cell barcode 2[14]. The barcode sequence information was obtained from gel_barcode2_list.txt published on the inDrops github repository (https://github.com/indrops/indrops/tree/master/ref/barcode_lists), where the forward and reverse complement sequences correspond to the barcode 1 and 2

sequences, respectively (for details of the inDrops library v3 whitelist, see https://github.com/indrops/indrops/blob/cc9dae6fdf10521d7feff09bc098a45a71a3d9df/README.md and https://github.com/indrops/indrops/issues/32). Because the VASA-drop data were derived from two-step split-and-pool barcoding, we performed two-step demultiplexing procedures. First, demultiplexing was performed on the basis of barcode 1, and then each of the demultiplexed FASTQ files was further demultiplexed on the basis of barcode 2.

        - Demultiplexing: ‘--barcode-match 5 --barcode-mismatch -5 --barcode-gap -5 --barcode-keep --barcode-unassigned --barcode-trim-end ANY’
    - 10X Chromium v3.1
        - Demultiplexing: ‘--barcode-keep --barcode-unassigned’

#### K562 datasets

- STORM-seq
    - Demultiplexing was performed using demux_merged_storm.py provided by Johnson et al., together with the corresponding sample metadata. The first 16 bases of Read 1 and the first 30 bases of Read 2 were removed using cutadapt (u 16 -U 30).
- SMART-Seq Stranded Kit
    - The first 3 bases of Read 2 were removed using cutadapt (U 3).

- Smart-seq2 from Natarajan et al., Smart-seq2 from Guillaumet-Adkins et al., SMART-Seq v4
  - No demultiplexing or trimming was performed.

##### *Filtering of samples/cells in bulk and single-cell RNA-seq datasets*

For each dataset analysed in our study, we executed the ramdaq tool as in “RNA-sequencing data analysis” with the fastq-mcf parameters ‘skew=4’ (sKew percentage-less-than causing cycle removal) and ‘quality=30’ (quality threshold causing base removal). We also set the parameters tailored to the specific characteristics of each dataset (each RNA-seq method) as follows:

**HEK293T datasets**

- Total-ST:
  - Shin-RamDA: ‘--stranded fr-firststrand --minReadLength 32’
  - Smart-seq-total v1: ‘--single_end --minReadLength 32 --maxReadLength 75 --stranded fr-secondstrand’
  - VASA-seq (NextSeq 500 samples): ‘--single_end --stranded fr-secondstrand --minReadLength 32 --maxReadLength 75’
  - HEK293T bulk total RNA-seq: ‘--stranded fr-firststrand --maxReadLength 150’
- Total-UST:
  - Shin-RamDA: ‘--minReadLength 32’
  - C1 RamDA-seq: ‘--single_end --minReadLength 32 --maxReadLength 75’
  - SUPeR-seq: ‘--minReadLength 32 --maxReadLength 100’

  - MATQ-seq: ‘--minReadLength 32 --maxReadLength 100’
  - Smart-seq-total v1: ‘--single_end --minReadLength 32 --maxReadLength 75’
  - Smart-seq-total v2(Tn5): ‘--single_end --minReadLength 32 --maxReadLength 112’
  - VASA-seq (NextSeq 500 samples): ‘--single_end --minReadLength 32 --maxReadLength 75’
  - HEK293T bulk total RNA-seq: ‘--maxReadLength 150’
- Poly-A-UST:
  - Shin-RamDA: ‘--minReadLength 32’
  - Smart-seq2: ‘--single_end --minReadLength 32 --maxReadLength 45’
  - Smart-seq3: ‘--single_end --minReadLength 32 --maxReadLength 75’
  - Smart-seq3xpress: ‘--minReadLength 32 --maxReadLength 100’
  - FLASH-Seq
    - 96-well: ‘--single_end --minReadLength 32 --maxReadLength 90’
    - 384-well: ‘--single_end --minReadLength 32 --maxReadLength 90’
  - HEK293T bulk total RNA-seq: ‘--maxReadLength 150’
- Drop-ST:
  - Shin-RamDA: ‘--stranded fr-firststrand --minReadLength 32’

    - VASA-drop (NovaSeq 6000): ‘--single_end --stranded fr-secondstrand --minReadLength 32 --maxReadLength 75’
    - 10XChromium v3.1: ‘--single_end --stranded fr-secondstrand --minReadLength 32 --maxReadLength 90’
    - HEK293T bulk total RNA-seq: ‘--stranded fr-firststrand --maxReadLength 150’

**K562 datasets**

- Shin-RamDA: ‘-stranded fr-firststrand --minReadLength 32 --maxReadLength 75’
- STORM-seq: ‘-stranded fr-firststrand --minReadLength 32 --maxReadLength 151’
- SMART-Seq Stranded Kit: ‘-stranded fr-firststrand --minReadLength 32 --maxReadLength 76’
- Smart-seq2 from Natarajan et al.: ‘-minReadLength 32 --maxReadLength 100’
- Smart-seq2 from Guillaumet-Adkins et al.: ‘-minReadLength 32 --maxReadLength 76’
- SMART-Seq v4: ‘-minReadLength 32 --maxReadLength 100’
- K562 bulk total RNA-seq: ‘-stranded fr-firststrand --maxReadLength 150’

After running ramdaq as described above, we conducted QC on all samples (cells). Specifically, to filter out low quality cells, we removed any samples (cells) that had initial total reads (after demultiplexing and trimming) ≤ 75,000, or a genome mapping rate of ≤ 50%.

For the VASA-drop (NovaSeq 6000) and 10x Chromium datasets used for HEK293T benchmarking in the drop-ST category, which contained both human and mouse cells, we performed the following procedures to isolate human cells prior to cell filtering:

1. We adjusted the output counts from ‘featureCounts’ for TPM normalization.
2. We employed the R package ‘umap’ (version 0.2.10.0) with the settings ‘local_connectivity=1.0’, ‘n_neighbors=20’, and ‘min_dist=0.1’ to perform dimensionality reduction.
3. On the UMAP plot, we obtained two cell clusters, visually identified one cluster with a high human genome mapping rate, and designated it as the human cell cluster.
4. The cells in the human cell clusters were subjected to the cell filtering step.

##### ***Downsampling of input reads and preprocessing using ramdaq***

To equalize the input read counts across different methods for each category, we used seqkit (v2.3.1) to downsample reads from the FASTQ files after demultiplexing and trimming (see “Demultiplexing and trimming of FASTQ files”) of the filtered samples/cells (see “Filtering of samples/cells in bulk and single-cell RNA-seq datasets”). For each method within a category, we calculated the median read count across all the filtered samples/cells. The downsampling proportion was subsequently determined by dividing the smallest median read count within the category by the median read count of each method. This downsampling proportion was then set to the parameter of the proportion option (-p) in seqkit. The specific proportions set for each method are detailed below (NA: not applicable):

**HEK293T datasets**

- Total-ST category
  - Shin-RamDA-seq: ‘-p 0.586388812’
  - Smart-seq-total v1: ’-p 0.3275359’
  - VASA-plate (NextSeq 500 samples): NA
  - HEK293T bulk total RNA-seq (executed per FASTQ file): ‘-p 0.0288, 0.0278, 0.0313’
- Total-UST Category
  - Shin-RamDA-seq: ‘-p 0.586388812’
  - C1-RamDA-seq: ‘-p 0.185016455’
  - SUPeR-seq: ‘-p 0.097637581’
  - MATQ-seq: ‘-p 0.070325422’
  - Smart-seq-total v1: ’-p 0.3275359’
  - Smart-seq-total v2 (Tn5): ’-p 0.07488798’
  - VASA-plate (NextSeq 500 samples): NA
  - HEK293T bulk total RNA-seq (executed per sample): ‘-p 0.0288, 0.0278, 0.0313’
- Poly-A-UST Category
  - Shin-RamDA-seq: ‘-p 0.256420856’
  - Smart-seq2: ‘-p 0.010162157’
  - Smart-seq3: ‘-p 0.142271058’

    - Smart-seq3xpress: NA
    - FLASH-Seq:
        - 96-well: ‘-p 0.192598227’
        - 384-well: ‘-p 0.497323914’
    - HEK293T bulk total RNA-seq (executed per FASTQ file): -p 0.0126, 0.0122, 0.0137
- Drop-ST Category
    - Shin-RamDA-seq: ‘-p 0.078083313’
    - VASA-drop (NovaSeq 6000 samples): ‘-p 0.724600236’
    - 10X Chromium v3.1: NA
    - HEK293T bulk total RNA-seq (executed per sample): ‘-p 0.0046, 0.0045, 0.0050’

#### K562 datasets

For K562 benchmarking, we used the median read count of Shin-RamDA-seq (1,376,902 reads per cell) as the reference. The downsampling proportion for each method was calculated by dividing this reference value by the median read count of the filtered cells for that method. The following proportions were applied using seqkit (-p; NA: not applicable):

- Shin-RamDA-seq: NA
- STORM-seq: ‘-p 0.3784071’
- SMART-Seq Stranded Kit: ‘-p 0.4410692’
- Smart-seq2 from Natarajan et al.: ‘-p 0.1820765’
- Smart-seq2 from Guillaumet-Adkins et al.: ‘-p 0.2975812’

- SMART-Seq v4: ‘-p 0.6360386’
- K562 bulk total RNA-seq (executed per sample): ‘-p 0.08166837, 0.05086198, 0.06008962’

For the downsampled FASTQ files, we performed preprocessing steps such as genome mapping and quantification of gene expression using ramdaq as described in “Filtering of samples/cells in bulk and single-cell RNA-seq datasets.” This process generated outputs, including a mapping QC report, gene expression matrices, BAM files, and BigWig files.

##### ***Stepwise downsampling of input reads and calculation of the number of detected genes***

For Supplementary Fig. 4e (HEK293T) and Supplementary Fig. 12d (K562), we investigated the relationships between the number of input reads and the number of detected genes for each bulk and scRNA-seq method. We used seqkit (v2.3.1) with the ‘-n’ option to downsample reads from each dataset’s FASTQ files to target read counts at 5K, 10K, 15K, 20K, 25K, 50K, and 70K per sample/cell for HEK293T, with additional read counts of 100K, 500K, and 1M for K562. For this stepwise downsampling step, we used the FASTQ files after demultiplexing and trimming (see “Demultiplexing and trimming of FASTQ files”) for the filtered samples/cells (see “Filtering of samples/cells in bulk and single-cell RNA-seq datasets”). For each downsampled FASTQ file, we performed read trimming via fastq-mcf with ‘skew=4’ (sKew percentage-less-than causing cycle removal) and ‘quality=30’ (quality threshold causing base removal). Subsequently, read QC was conducted via

FastQC. The number of genes detected per sample/cell was calculated via RSEM (v1.3.3) by counting genes with TPM > 0.

##### ***Calculation of correlation coefficients with bulk total RNA-seq data***

For each scRNA-seq method in the total ST category (Shin-RamDA-seq, Smart-seq-total v1 and VASA-plate), we utilized the HEK293T dataset to calculate the correlation coefficients of gene expression levels with those obtained from bulk total RNA-seq. To generate the violin plot in Supplementary Fig. 4b, we calculated the Pearson correlation coefficients between $\log_{10}(\mathrm{TPM} + 1)$ for each cell from each method and the average $\log_{10}(\mathrm{TPM} + 1)$ from bulk total RNA-seq data ($n = 3$). For the scatter plot in Supplementary Fig. 4c, we first computed the average $\log_{10}(\mathrm{TPM} + 1)$ of the bulk total RNA-seq data ($n = 3$) and then calculated the average $\log_{10}(\mathrm{TPM} + 1)$ across cells for each scRNA-seq method. We subsequently determined the Pearson and Spearman correlation coefficients between the $\log_{10}(\mathrm{TPM} + 1)$ values of each scRNA-seq method and bulk total RNA-seq.

For the K562 dataset (Supplementary Fig. 12f), we performed the same analysis using Shin-RamDA-seq, STORM-seq, and SMART-Seq Stranded Kit, but only for the scatter plots. The average $\log_{10}(\mathrm{TPM} + 1)$ values were calculated across bulk total RNA-seq samples ($n = 3$) and across cells for each scRNA-seq method. Pearson and Spearman correlation coefficients were calculated separately for gene- and transcript-level expression.

##### ***Read coverage for the full-length transcript (absolute coverage)***

The evaluation of read coverage for the full-length transcript (absolute coverage) is well suited for assessing the uniformity of nucleic acid amplification efficiency across the length of transcripts.

The analysis was conducted via a pipeline written in Nextflow, which is composed of in-house bash, Rust, and R scripts. For each set of genes and each scRNA-seq method, the following calculations were performed:

1. For each cell, read coverage at single-base resolution was calculated per transcript via BigWig files as input, with the genomic intervals of the transcripts defined in the BED12 files.
2. The distance from the 3′ end of the transcript was binned in 1,000 bp increments, with regions exceeding 15,000 nt aggregated into a single bin.
3. For the gene set, absolute coverage for each cell was calculated across the transcripts. Specifically, the proportion of transcripts within the gene set that had at least one read in each bin was computed.
4. The absolute coverage was then averaged across cells.

When calculating single-base resolution read coverage, the genomic intervals of the transcripts were defined via BED12 files, and read coverage was prepared in BigWig format, with separate consideration of the strand orientation of the transcripts. This distinction ensured that the calculation of absolute read coverage included transcripts from both strands, thereby enhancing the accuracy of the coverage assessment across the genomic intervals of the transcripts within the gene set.

We defined a set of transcripts with sufficient read coverage in bulk samples on the basis of coverage across the entire length of the transcript. Specifically, we used downsampled BigWig files from bulk total RNA-seq of HEK293T cells ($n = 3$) to establish this transcript set as transcripts that were at least 200 bases long and had more than 80% of their bases covered by reads. For datasets including drop-ST, poly-A-UST, total-ST, and total-UST, we utilized transcripts from genes identified as either protein-coding or lncRNA in terms of biotype.

##### *Variation in depth of coverage (VDoC)*

In the assessment of read coverage, it is crucial not only to evaluate the uniformity of the average profile of read coverage but also to minimize the variability of read coverage across cells. To quantify the intercellular variability in read coverage, we introduced a metric called the variation in depth of coverage (VDoC).

VDoC is calculated for each transcript across a cohort of samples as follows: (1) For each base, the average depth and standard deviation (SD) of depth are computed, where depth is defined as the number of reads. (2) For each base, the coefficient of variation (CV) of depth is calculated. (3) For bases where the average depth is greater than zero, the CV of depth is averaged to determine the VDoC.

This methodological approach ensures a robust analysis of read depth variability, providing a valuable metric for comparing the consistency of sequencing depth across different cellular samples within a study.

##### *Benchmarking of fusion-transcript detection across single-cell RNA-seq methods*

#### Benchmark datasets and read preprocessing

To compare fusion-transcript detection performance, we used six single-cell RNA-seq datasets from K562 cells: Shin-RamDA-seq (95 cells), STORM-seq (112 cells), SMART-Seq Stranded Kit (8 cells), Smart-seq2 (Natarajan et al., 65 cells), Smart-seq2 (Guillaumet-Adkins et al., 47 cells), and SMART-Seq v4 (12 cells), comprising 339 cells in total. Demultiplexing, trimming, and low-quality cell filtering were performed as required for each dataset, as described above.

To minimize the effects of differences in sequencing depth, we downsampled reads using the median read count of Shin-RamDA-seq (1,376,902 reads per cell) as the reference. The downsampling proportion for each dataset was calculated by dividing this reference value by the median read count of the filtered cells in that dataset. Downsampling was performed using the sample -p option of seqkit (v2.3.1). To standardize read length, paired-end reads were further processed using fastq-mcf, with a maximum read length of 75 bp and a minimum retained read length of 32 bp. The resulting FASTQ files were used for fusion-transcript detection with STAR-Fusion, Dr. Disco, scFusion, and JAFFA.

#### Fusion detection tools

We used four tools for fusion-transcript detection: STAR-Fusion, Dr. Disco, scFusion, and JAFFA.

STAR-Fusion (v1.11.1) was run using two parameter settings: the standard settings described in the STAR-Fusion section of the main Methods and the same settings with the additional `--max_sensitivity` option. The `--FusionInspector validate`, `--examine_coding_effect`, and `--denovo_reconstruct` options were used in both settings.

Dr. Disco (v0.18.3) was run using the standard settings with the `--only-valid` option, as described in the Dr. Disco section of the main Methods, and an additional setting without the `--only-valid` option, retaining both valid and non-valid fusion candidates. We also performed an analysis restricted to candidates with at least one breakpoint located within an intron on either the donor or acceptor side.

scFusion (v2.0.3) was run using a pipeline comprising STAR-based read mapping, fusion candidate detection, artifact scoring, and filtering. For benchmarking, we used results obtained with relaxed filtering settings. Specifically, the *P* value (FDR) cutoff was set to 0.10, the artifact score cutoff was set to 0.90, and the lncRNA-based filter was disabled. All other filtering steps were retained.

JAFFA (v2.4) was run in hybrid mode (`JAFFA_hybrid.groovy`) using GRCh38 and GENCODE v37 as the reference genome and gene annotation, respectively. To prevent parsing errors caused by slashes (`/`) in gene names being interpreted as comment characters, we modified the `comment.char` argument of `read.table()` in `make_final_table.R` from `"/"` to `""`. From the resulting fusion candidates, we retained those classified as HighConfidence or MediumConfidence and supported by spanning reads or spanning pairs, defined as `spanning_reads > 0` or `spanning_pairs > 0`.

#### Benchmark evaluation

To evaluate fusion-transcript detection performance, we selected nine K562-associated gene fusions as references: *BCR–ABL1*, *NUP214–XKR3*, *BAG6–SLC44A4*, *IMMP2L–DOCK4*, *C16orf87–ORC6*, *KANSL1–ARL17A*, *ARMH3–KCNIP2*, *MGA–ASS1*, and *UPF3A–CDC16*. We evaluated STAR-Fusion under the default and `--max_sensitivity` settings, scFusion with relaxed filtering settings, JAFFA using

HighConfidence or MediumConfidence candidates, and Dr. Disco under the standard (valid-only) and valid-plus-non-valid conditions. Fusion calls from each tool were matched to the reference gene pairs, and detection status and supporting evidence were summarized for each cell. For Dr. Disco, only gene pairs matching the reference orientation were considered in stranded libraries, whereas gene pairs in the reverse orientation were also included for unstranded libraries.

Fusion support was quantified using FFPM values from FusionInspector output for STAR-Fusion, the sum of split reads and discordant reads per cell for scFusion, the sum of spanning reads and spanning pairs for JAFFA, and the sum of `n-split-reads` and `n-discordant-reads` for Dr. Disco. When multiple candidates corresponding to the same fusion gene pair were detected in a single cell, the maximum support value was retained.

A value of zero was assigned to undetected fusion gene pairs. For scFusion and Dr. Disco, the total number of analysed cells recorded in the scFusion summary was used as the denominator, and cells absent from the output were added as zero-valued entries. Support values for all analysed cells, including those with no detected fusion, were transformed using `log10(value + 1)` and visualized as violin plots.

##### ***Analysis of sequence features around candidate de novo genomic breakpoints***

We initially selected 428 intergenic junction sites that passed the initial filtering criteria as candidate Target sites. For each Target, two local background regions (BGs) were generated at offsets of −50 kb and +50 kb from its central coordinate, yielding 856 candidate BGs before filtering. BG candidates whose analysis windows overlapped those of any of the original 428 Target sites were excluded. We further required that at least 95% of the bases within each analysis window were valid and excluded BGs whose central coordinates were located within gene bodies. Among the original 428 Target sites, 75, 159, and 194 Target sites had zero, one, and two valid BGs, respectively, yielding 547 valid BG candidates in total. Only the 353 Target sites with one or two valid BGs were included in the matched statistical analysis.

Thirteen sequence features, comprising four putative non-B DNA-forming motifs, eight RepeatMasker-derived categories, and CpG islands, were evaluated at K562 DSB candidate sites and nearby background regions. The human GRCh38 primary assembly was used as the reference genome, and analyses were restricted to chr1–22 and chrX. Gene bodies were defined using the GENCODE v37 gene annotation for the primary assembly. For the non-B DNA motifs, G4 annotations predicted using pqsfinder 2.26.0 with a minimum score of 52 were used, and hg38 annotations from Non-B DB were used for Z-DNA, cruciform, and slipped DNA. For the RepeatMasker-derived categories, the UCSC Genome Browser hg38 rmsk table was used to select seven repClass categories (LINE, SINE, LTR, DNA, Simple_repeat, Low_complexity, and Satellite) and records with repFamily equal to SVA. For CpG islands, annotations based on a repeat-masked reference sequence were obtained from the UCSC Genome Browser hg38 cpgIslandExt table.

For the position-resolved analysis, the ±5-kb region centred on each breakpoint was divided into 200 bins of 50 bp, excluding the central 1-bp anchor. For each bin, the number of distinct annotation elements overlapping the bin by at least 1 bp was counted and averaged across sites. Feature enrichment was evaluated within the ±5-kb and ±500-bp regions centred on each breakpoint, excluding the central 1-bp anchor. Presence was encoded as 1 if a feature was present and 0 otherwise, whereas element count was defined as the number of distinct overlapping annotation elements. Univariable conditional logistic regression stratified by source site was performed by matching each Target with one or two background regions. *P* values were calculated using one-degree-of-freedom likelihood ratio tests based on the conditional likelihood, with a chi-square approximation. Multiple testing was corrected using the Holm method within four testing families defined by the combinations of Presence or Element count and the ±5-kb or ±500-bp region, with 13 comparisons per family. An OR was reported as not estimable when differences in feature values between the Target and BGs within strata were observed in only one direction and no finite maximum likelihood estimate could be obtained.
